# Distorted Phosphate Groups in Boltz-2 Predictions: A Benchmark of Four Co-Folding Models on Kinase-Rich Phosphoprotein Crystal Structures

**DOI:** 10.64898/2026.11.30.770179

**Authors:** Mahdi Soultana, Olamide Isreal Odesanya, Mervin Gaitho, Gabriel Richman

## Abstract

In the top-ranked sample, Boltz-2 predicted a distorted phosphate group at 60 of 93 phosphosites, versus 2 (Chai-1), 2 (Protenix-v1) and 0 (OpenFold3) sites and 3 crystal groups. The benchmark had 63 chains predicted alone (93 phosphosites; 13 sequence clusters at 30% identity; 52 kinase chains), from X-ray structures released after 1 June 2023. A group was distorted if a P–O bond or O–P–O angle lay outside fixed ranges. The geometry analysis, including the seeded and steered runs, was post hoc. With a fixed seed, Boltz-2 distorted 63 groups. Boltz-1 with the same workflow, inputs and seed distorted 0 of 23 sites where Boltz-2 distorted 19. With steering potentials, 52 groups were distorted, including 27 of 28 phosphotyrosine and 10 of 31 phosphoserine groups; 95% cluster-bootstrap CI of the paired difference −0.04 to 0.24 (site-level exact McNemar P = 0.035, sites treated as independent). Boltz-2 pLDDT (predicted local distance difference test) did not separate distorted from intact groups (area under the receiver operating characteristic curve, AUROC, 0.56 in the seeded and steered runs). Each model misplaced the phosphate by more than 2.0 Å at 15% to 20% of sites (differences between models not detectable). Low pLDDT at the phosphorylated residue was associated with misplacement for all four models (AUROC 0.82 to 0.94), but a similar association was found for unmodified hydroxyl oxygens. Most chains (54 of 63) had a close training-period homologue and two kinase clusters held 49 chains, so these rates may not hold for other phosphoproteins.

## INTRODUCTION

Phosphorylated residues occur in many experimental protein structures. In an RCSB search on 16 November 2026, 4,260 entries in the Protein Data Bank (PDB) contained phosphoserine (SEP), phosphothreonine (TPO) or phosphotyrosine (PTR).^1^ AlphaFold 3 (AF3)^2^ and the co-folding models that followed it, including Boltz-1,^3^ Boltz-2,^4^ Chai-1,^5^ Protenix^6,7^ and OpenFold3,^8^ accept chemically modified residues as input through the Chemical Component Dictionary (CCD). Predicted phosphoprotein structures can be used to study phosphorylation-dependent binding, and their interpretation then depends on the accuracy of the modified residue.

Evaluation of phosphorylated residues in these models has addressed related but different questions. Abramson et al. reported the fraction of modified protein residues with a pocket-aligned heavy-atom root-mean-square deviation (RMSD) below 2 Å as one category pooled over all modification types, and compared backbone accuracy with and without the phosphorylation modeled.^2^ Ramasamy et al. compared AF3 models with ensembles of phosphorylated and non-phosphorylated PDB conformers by RMSD.^9^ In a deposited data and code record, Fellinger et al. reported that AF3 and Chai-1 flatten the Cα of phosphorylated residues, that Boltz-2 does not, and that the predicted local distance difference test (pLDDT) does not flag this error.^10^ Medvedev et al. measured the effect of post-translational modifications on ligand position.^11^ For other modifications, HighRes_Builder evaluated AF3 on synthetic noncanonical residues,^12^ and the MODNAP benchmark applied PoseBusters^13^ checks to modified nucleotides.^14^ In these studies we found no report of the bond geometry of predicted phosphate groups, of phosphate placement separately from other modifications, of the crystal contacts of the phosphate group, or of whether confidence on the phosphate atoms identifies misplaced phosphates. Two unpublished reports in the Boltz issue tracker describe distorted geometry of modified residues other than phosphorylated ones, one of them noting correct phosphoserine geometry, and a community analysis in one report proposed that Boltz-2 represents modified polymer residues differently from ligands.^15,16^

Bond geometry and placement are different errors, and a placement threshold does not test bond geometry. A phosphoserine with correct bond lengths and chirality can point into solvent instead of forming the salt bridges observed in the crystal structure. In addition, co-folding benchmarks usually separate test structures from training data by release date, and PolyFold showed that the choice of homology filter changes apparent model performance.^17^ Boltz-2 offers optional inference-time steering potentials, which are intended to penalize physically invalid geometry during sampling.^4^ The aims of this study were to (i) measure the bond geometry of the predicted phosphate group, and for Boltz-2 test whether it repeats with a fixed seed and whether the steering potentials correct it, (ii) measure phosphate placement and contact recovery on crystal structures released after the training cutoff of each model, (iii) compare Boltz-2, Chai-1, Protenix-v1 and OpenFold3 on the same sites, with each model run on the same GPU type and scored on its own top-ranked sample, (iv) test whether confidence at the phosphorylated residue is associated with misplaced phosphates and (v) test whether a release-date split separates phosphosites from the training data at the training cutoffs of the models. AlphaFold 3 was not evaluated, because its model parameters are distributed only on request under separate terms of use; the code and weights of the four evaluated models were publicly downloadable without a request at the time of the analysis. Boltz-2 predicted a distorted phosphate group at most of the 93 sites, with and without a fixed seed and with its steering potentials, although not at most phosphoserine sites (14 and 10 of 31 in the seeded and steered runs). Chai-1, Protenix-v1 and OpenFold3 predicted distorted groups at 2 or fewer of the 93 sites. Low pLDDT at the phosphorylated residue was associated with misplaced phosphates for all four models, but not measurably more strongly than the pLDDT of that residue’s Cα, and no difference between models in the frequency of misplacement was detected.

## METHODS

### Data Sources

Structures were retrieved from the RCSB PDB^1^ on 13 November 2026 through the RCSB Search and Data application programming interfaces. Sequences of all PDB entries were taken from the wwPDB file `pdb_seqres.txt` on the same date. No human or animal data were used.

### Dataset Construction

Entries were included if they were released after 1 June 2023, determined by X-ray diffraction at a resolution of 2.5 Å or better, contained protein and no nucleic acid, and contained at least one SEP, TPO or PTR residue. This returned 504 entries. These entries held 896 protein entities, of which 605 had 50–600 residues, with 210 unique sequences. The unique sequences were ordered by resolution and then by shorter length, and the top 120 (2.09 Å or better) were taken forward. Three sequences tied at the cut-off resolution of 2.09 Å; the 2 shorter ones were kept. The other 90 sequences were not used, so the set favors well-resolved structures. Phosphosites were then taken from every protein chain of the 109 entries that held these sequences. All 109 entries contained a SEP, TPO or PTR residue with a complete phosphate group. In 46 entries no eligible chain carried such a residue: in 44 the residues lay only on chains shorter than 50 residues (mostly bound peptides), in 1 only on a chain longer than 600 residues, and in 1 only on chains excluded by length or residue mapping. This left 111 chains in 63 entries. The requirement for a fully modeled phosphate leaves out disordered phosphosites, at which errors may be larger and pLDDT lower. One chain (9UJ2_B) was excluded because it contains a modified cysteine (OCY) that was not supported as an input modification. Apart from this cysteine, its entity sequence is identical to that of 9UJ2_A, which is in the set, and no other input contained a blank or non-letter character. This left 110 chains. Because the inputs used the full deposited sequence (Input Preparation), 47 of these chains duplicated the full sequence of a retained chain, mostly as other copies in the same entry. One chain was kept per unique full sequence, taking the best resolution (smallest value in Å), then the most phosphosites, then the alphabetically lowest chain identifier. Predictions existed for 17 of the 47 duplicate chains (18 for Boltz-2) when this rule was set; they were excluded from all analyses and are deposited (Data and Software Availability). In 1 of the 26 groups with more than one chain, the chains differed in their modified positions; the kept chain carried all of them. The final set contained 63 chains and 93 phosphosites (Table S1) from 45 UniProt entries; 52 chains were protein kinases (Table S2). The selection steps are summarized in Figure 1. The date of 1 June 2023 is the training cutoff of Boltz-2,^4^ the latest stated cutoff among the four models, so every structure was released after the stated cutoff of all four models; this does not establish independence from their training data.

**Figure 1.**
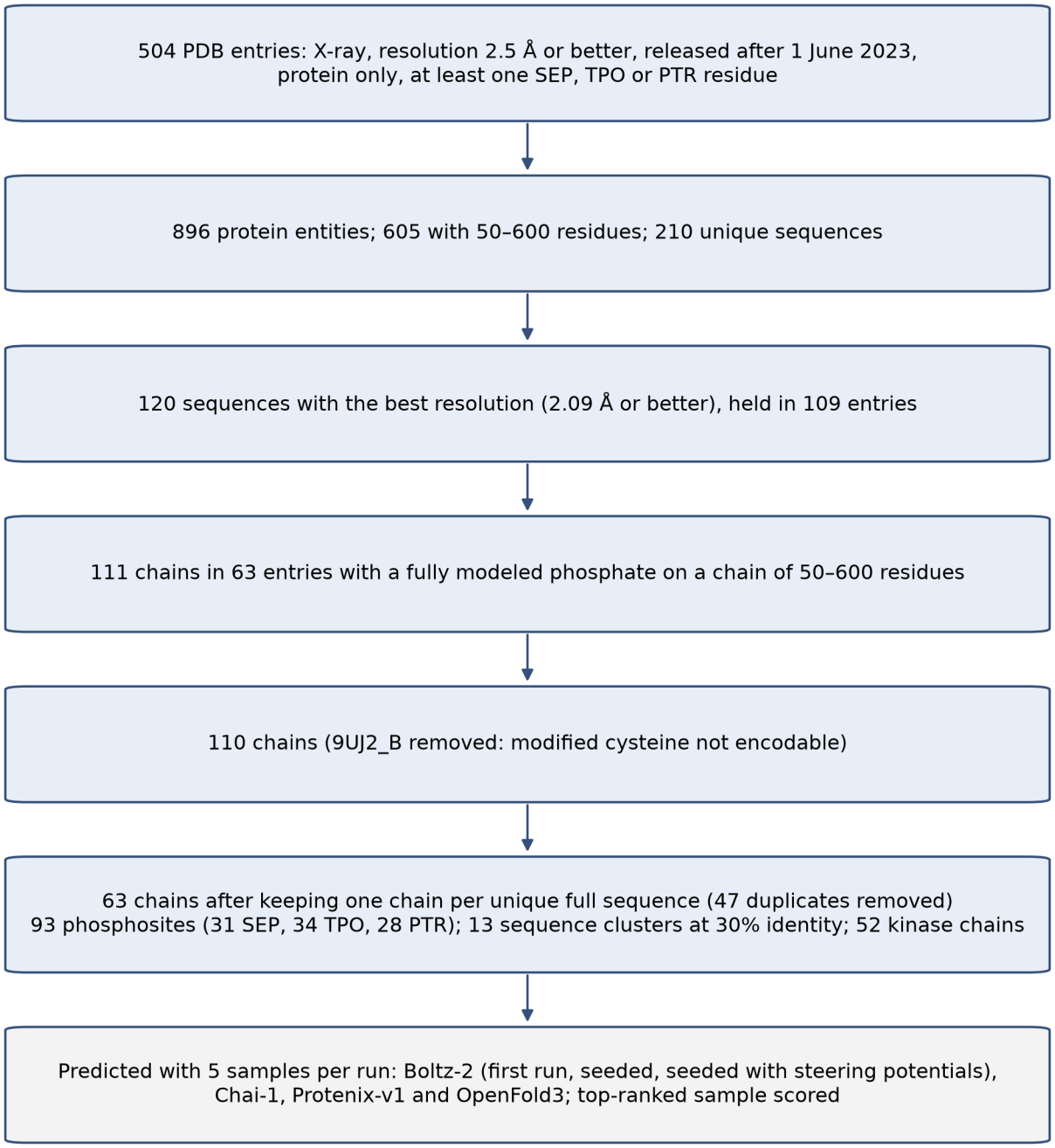
Selection of the evaluation set. Counts are PDB entries, entities, sequences or chains at each step; the last box lists the prediction runs.

### Input Preparation

Each chain was converted to one input per model containing the full deposited sequence of its entity (`entity_poly_seq`), including residues not modeled in the crystal structure, with each phosphorylated position given as a Chemical Component Dictionary (CCD) modification (SEP, TPO or PTR). Positions were mapped by `label_seq_id` (the 1-based index in the entity sequence) in the inputs, the validation and the scoring. The median sequence length was 312 residues and the maximum 570. Each chain was predicted alone, without partner chains, ligands, ions or water.

### Structure Prediction

All four models were run with 5 diffusion samples and 1 seed per chain on NVIDIA GeForce RTX 3090 GPUs. Boltz-2, Chai-1 and OpenFold3 used multiple sequence alignments (MSAs) from the ColabFold MMseqs2 server.^18^ Protenix-v1 used MSAs from the Protenix MSA server. OpenFold3 was run at version 0.4.2 (Table 1; the cited Zenodo record describes version 0.4.0). OpenFold3 draws its own seed per run; the seed was recorded from the output. The scored sample was the top-ranked sample of each model, selected by the model’s own ranking output: for Boltz-2, `model_0`, which Boltz-2 writes at the top after sorting by `confidence_score`; for Chai-1, the top entry of `ranking.json` (`aggregate_score`); for Protenix-v1, the sample with the highest `ranking_score`; for OpenFold3, the sample with the highest `sample_ranking_score`. Ranking used only scores produced by the model; the crystal coordinates were not available to inference or ranking. Workflow and package versions are given in Table 1. pLDDT reported on a 0–1 scale was rescaled to 0–100. Boltz-2 writes one pLDDT value per residue, so its phosphate pLDDT equals the pLDDT of the residue; Chai-1, Protenix-v1 and OpenFold3 write one value per atom. No templates were given to any model. Boltz-2 used its released weights with 3 recycling steps and 200 sampling steps, without inference-time steering potentials. Chai-1 used 3 trunk recycles, 200 diffusion time steps and seed 42. Protenix-v1 used the checkpoint `protenix_base_default_v1.0.0` with 10 recycling cycles, 200 diffusion steps and seed 101, in bfloat16 precision on the RTX 3090. OpenFold3 used the checkpoint `openfold3-p2-155k` with the `predict` preset; its recycling and diffusion steps were the preset defaults and were not overridden. The unseeded Boltz-2 run had no fixed seed, so its predictions cannot be regenerated exactly from the inputs. Protenix-v1 denotes the `v1.0.0` checkpoint run with the protenix 2.0.0 package, and OpenFold3 the openfold3 0.4.2 package with the preview weights named above. A prediction was accepted only if its sequence was identical to the input and every modified position carried the expected residue with atoms P, O1P, O2P and O3P.

**Table 1.**
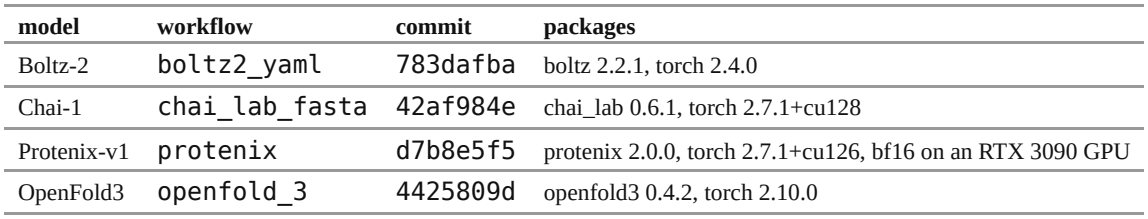
Workflow Versions Used.

### Seeded and Steered Boltz-2 Runs

Each of the 63 chains was predicted twice more with Boltz-2, with seed 42 and otherwise the settings of the first run (5 samples, 3 recycling steps, 200 sampling steps, same inputs and MSA server, RTX 3090 GPUs), at workflow commit `b970bee1` : once without the steering potentials (seeded run) and once with them (`--use_potentials`; steered run). This commit adds two workflow options to that of the unseeded run: a seed, passed to `boltz predict --seed`, and a switch for `--use_potentials` (default: off).

### Boltz-1 Control

To test whether the distortion comes from the workflow, the container or the inputs rather than from the model, the first 20 chains of the evaluation set, in its fixed order, were predicted with Boltz-1^3^ through the same Boltz-2 workflow and container (boltz 2.2.1), with the same inputs, MSA server, seed 42, 5 samples, 3 recycling steps and 200 sampling steps as the seeded run. Only the model option differed (`--model boltz1`, workflow commit `4ee622e7`); the Boltz-1 confidence checkpoint was downloaded in the task and checked against its SHA-256 sum. Runs were scored with the same geometry rule as the other runs. Runs that failed for a platform reason (no compatible GPU or GPU out of memory) were resubmitted; 1 chain never obtained a compatible GPU and was not predicted.

### Training-Period Homology

The full sequence of each chain was searched with MMseqs2^19^ against all protein chains of PDB entries released on or before each of two cutoffs: 1 June 2023 (Boltz-2) and 30 September 2021 (OpenFold3 and Protenix-v1). Chai-1’s cutoff is 12 January 2021;^5^ a separate search at that cutoff placed every chain in the same homology bin as the 30 September 2021 search, so the homology bins of Chai-1 are those of the 30 September 2021 search. The phosphorylated-homologue labels for Chai-1 used only hits from entries released by 12 January 2021. The homology score of a hit was its sequence identity × min(1, coverage/0.5), where coverage is the fraction of the query sequence covered by the alignment (MMseqs2 `qcov`). Chains were binned by their best score: 0.3 or lower, above 0.3 to 0.9, and above 0.9. A site had a prior-phosphorylation match if at least one hit with at least 90% identity and 50% coverage in the cutoff-specific PDB search carried SEP, TPO or PTR at the aligned residue. All qualifying hits from PDB entries containing these modified residues were checked. No identified match means that the PDB search did not find such a phosphorylated homologue; it does not establish that the site was unphosphorylated in the models’ training or distillation data. Because every chain released by the earlier cutoff was also released by the later one, a site seen at 30 September 2021 was counted as seen at 1 June 2023.

### Evaluation Metrics

The prediction was superposed on the crystal structure using the Cα atoms within 12 Å of the crystal phosphorus. The placement error was the RMSD over P, O1P, O2P and O3P. Because the three non-bridging oxygens are chemically equivalent, the minimum over the six permutations of their labels (O1P, O2P, O3P; P fixed) was used. The phosphorus displacement was also reported. Crystal contacts were nitrogen or oxygen atoms within 3.5 Å of a non-bridging phosphate oxygen in the crystal structure, excluding the residue itself. The search covered the whole crystal model, including water, ligands, other chains and symmetry mates. Each crystal contact was classified as made by the same chain, another polymer chain of the asymmetric unit, a non-water ligand or ion (metal ions within 3.0 Å also counted), water, or a symmetry mate. A site was called partner-dependent if any contact came from another chain, a ligand or ion, or a symmetry mate. Contact recovery used only the same-chain contacts, because a single-chain prediction cannot reproduce the others: a contact was retained if the same atom of the residue with the same `label_seq_id` lay within 3.5 Å of a non-bridging phosphate oxygen in the prediction. Sites without a same-chain contact (17 of 93) have no recovery value. A site with fewer than 4 matched Cα atoms in the superposition set was not scored; for every scored site the set held 5 or more Cα atoms (median 19). The quality of each crystal phosphate (Table S3) was described by the lowest occupancy and any alternative conformation of P, O1P, O2P and O3P, and by the mean B-factor of these atoms relative to the median Cα B-factor of the chain; a relative B-factor above 2 was called high. Confidence was the mean pLDDT over the four phosphate atoms. As a control for specificity, the same procedure was applied to the hydroxyl oxygen (OG of Ser, OG1 of Thr, OH of Tyr) of every unmodified Ser, Thr and Tyr in the same chains and to the corresponding ester oxygen of the phosphorylated residues: superposition on the Cα atoms within 12 Å of the crystal oxygen, error of that oxygen, its pLDDT, and an error above 2.0 Å counted as misplaced. Unmodified residues whose crystal oxygen had an alternative conformation or an occupancy below 1 were left out. The placement error of the phosphate was also recomputed after superposition on Cα atoms within 8 and 16 Å of the crystal phosphorus and on all Cα atoms of the chain. The phosphate RMSD was also computed after superposition on the N, Cα and C atoms of the phosphorylated residue and its two sequence neighbors (residue frame); misplaced sites were then split by whether their residue-frame RMSD was also above 2.0 Å; this split does not by itself separate side-chain from backbone error, because the residue frame moves with the local backbone. A predicted phosphate group was called distorted if a terminal P–O bond lay outside 1.40–1.65 Å, the ester P–O bond outside 1.50–1.75 Å or an O–P–O angle outside 95– 125°. For a matched control, the unmodified residues were weighted so that their distribution over residue type (Ser, Thr, Tyr) and local backbone error (Cα RMSD of residues i−2 to i+2 after the 12 Å superposition, in two bins: at most 1.0 Å, and above 1.0 Å) matched that of the phosphosites, and a pair-weighted AUROC was computed.

### Statistical Analysis

The primary analysis was paired: it used only chains on which all four models produced a valid top-ranked prediction, and only sites scored for all four. A site was classified as misplaced when its placement error (the phosphate RMSD defined above) exceeded 2.0 Å. This cut is the 2.0 Å RMSD criterion used for ligand poses in co-folding and docking benchmarks;^2,13^ because it is a convention, counts at 1.0, 1.5 and 3.0 Å and the continuous error are also reported in the Results. Sites within one chain, and chains within one protein family, are not independent. The 63 chains formed 13 clusters at 30% identity and 50% coverage (MMseqs2 `easy-cluster --min-seq-id 0.3 -c 0.5 --cov-mode 0 -s 7.5`), and the two largest held 28 and 21 chains, so the effective number of independent proteins is closer to 13 than to 63. The 95% confidence intervals (CIs) in the Abstract and Results were estimated by resampling the 13 sequence clusters as units (10,000 resamples, seed 0, percentile intervals). Sequence clusters were the resampling unit because chains within a cluster are not independent; chain-level intervals, which the analysis plan specified, are given as a sensitivity analysis in the Results. Because the ranking scores may contain pLDDT terms, the AUROC was also computed on one randomly drawn sample per run as a selection-independent check. Resamples in which the AUROC was undefined, because they held no misplaced or no well-placed site, were dropped (of 10,000: 2 for Boltz-2; 2 for Chai-1; 0 for Protenix-v1; 1 for OpenFold3). Percentile intervals from 13 clusters of very unequal size are approximate and asymmetric, and can place the point estimate near one end of the interval. For a count of zero misplaced or distorted sites, the one-sided 95% upper bound 1 − 0.05^(1/n) is given with n the number of clusters containing the sites under consideration; it bounds the probability that a cluster contains a misplaced site, under independent sampling of clusters, and is not an exact bound on the site-level rate. The bound with n the number of sites, which assumes independent sites, is given for comparison. The pLDDT cut of 90 was not prespecified and is descriptive only. Discrimination by pLDDT was summarized as the area under the receiver operating characteristic curve (AUROC). Models were compared in pairs on the same sites, by counting the sites misplaced by one model only and applying an exact two-sided sign test to these discordant sites; the marginal misplacement rates were not compared as unpaired proportions. The six pairwise P values and the McNemar P value of the steering comparison are the only P values reported in this paper and are given without adjustment for multiple comparisons. The sign test treats discordant sites as independent, whereas sites in one chain are not, so its P values are descriptive and not exact for this sampling structure. With few discordant sites per pair, the test can detect only large differences: with 7 discordant sites, P < 0.05 required a split of 7 to 0, and with 11 a split of 10 to 1, so the absence of a detected difference is not evidence that the models are equivalent. The spread over the five samples was reported as a secondary measure. The placement and confidence analyses were specified in a plan dated 16 November 2026 (Supporting Information), before the predictions analyzed here were run; the plan was not preregistered, and a pilot analysis with different model inputs preceded it. Within-cluster discrimination was summarized by a stratified AUROC that compares misplaced and well-placed sites only within the same cluster.

The following analyses are exploratory: the stratified AUROC, the AUROC over all samples and on the lowest-ranked sample, the upper bounds for the pLDDT cut of 90, the comparison of confidence measures, the continuous-error comparison, the tabulation by phosphorylated homologue, the contact classes and same-chain contact recovery, and the reference-quality and crystal-environment sensitivity analyses, the hydroxyl-oxygen control, the superposition sensitivity analysis, the residue-frame error decomposition, the phosphate geometry of the first run of each model and the matched control. Where such an analysis has its own table, the table title marks it as exploratory; Tables 2 and 3 also hold exploratory columns. The AUROC of phosphate pLDDT was compared with that of four other measures from the same top-ranked prediction, namely the pLDDT of the residue’s Cα, the mean pLDDT of its backbone atoms (N, Cα, C, O), the mean Cα pLDDT of the superposition set and the mean Cα pLDDT of the whole chain, as paired differences with cluster-bootstrap 95% CIs. The superposition-set Cα error was the Cα RMSD of the superposition set after superposition; it differs from the local backbone error of residues i−2 to i+2 used in the matched control. Misplacement rates were tabulated, without a statistical test, for sites with and without a qualifying phosphorylated PDB homologue at the model-matched cutoff. The root-mean-square error of the three non-bridging oxygens was derived from the placement RMSD r and the phosphorus displacement p as ((4r^2^ − p^2^)/3)^½. Sensitivity analyses repeated the misplacement rate and AUROC without sites whose crystal phosphate had an occupancy below 1 or an alternative conformation, without sites with a high relative B-factor, and without partner-dependent sites. Structures were read with gemmi 0.7.5.^20^ Analyses used Python 3.14.4, NumPy 2.5.4,^21^ SciPy 1.18.1^22^ and Matplotlib 3.11.2.^23^ MMseqs2 was used at commit `d0185a2d`; homology searches used `easy-search -s 7.5 --max-seqs 500`. The workflows ran under Nextflow 26.10.2. Bootstrap resampling and the random sample draws used seed 0.

**Table 2.**
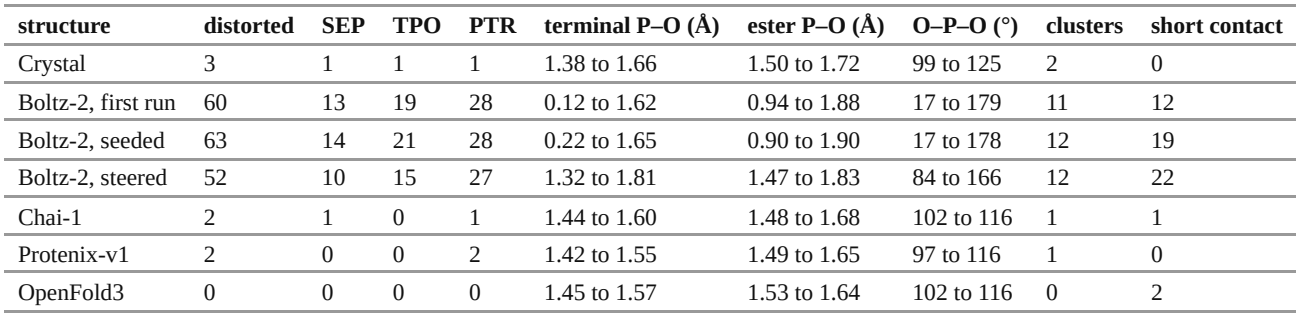
Phosphate Group Geometry of the Top-Ranked Prediction at the 93 Paired Sites. Distorted: groups with a terminal P–O bond outside 1.40–1.65 Å, the ester P–O bond outside 1.50–1.75 Å or an O–P–O angle outside 95–125°, of 93 (SEP, TPO and PTR: of 31, 34 and 28 sites). Clusters: sequence clusters (of 13) with at least one distorted site. Short contact: sites with a phosphate atom closer than 2.2 Å to a heavy atom of another residue. Seeded and steered: Boltz-2 with seed 42, without and with the steering potentials.

**Table 3.**
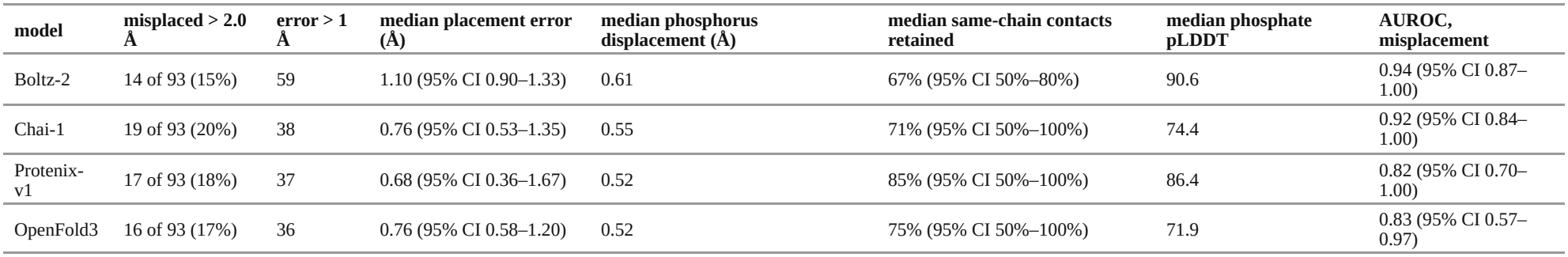
Placement, Contact Recovery and Confidence on the 93 Paired Sites. 95% CIs from resampling the 13 sequence clusters. Contact recovery is over the 76 sites with a same-chain crystal contact. Top-ranked sample of each model; per-site values are in Table S5.

The seeded and steered Boltz-2 runs were a post hoc addition, planned after the unseeded run had been analyzed and before their own outputs were examined. The site was the unit, and the label was that of the top-ranked sample (`model_0`). The proportions of distorted sites in the two runs were compared with an exact McNemar test on the discordant sites, with a 95% CI of the paired difference from resampling the 13 sequence clusters (10,000 resamples, seed 0). Two post hoc decision rules were set before these runs were examined: the distortion was considered to repeat if the seeded run gave at least 30 distorted sites, and to be removed by steering if the steered run gave 10 or fewer distorted sites with an exact McNemar P < 0.05. Placement error, counts by residue type, agreement with the first run and the AUROC of pLDDT for distortion are descriptive. A short contact was a distance below 2.2 Å from a phosphate atom to a heavy atom of another residue.

## RESULTS

### Predictions Completed

All 252 runs of the four models and the 126 seeded and steered Boltz-2 runs produced a valid prediction (Table S4). A valid top-ranked prediction from all four models was obtained for 63 chains with 93 sites (31 SEP, 34 TPO and 28 PTR sites).

### Phosphate Group Geometry

In the unseeded run, the top-ranked Boltz-2 prediction had a distorted phosphate group at 60 of 93 sites, compared with 2 for Chai-1, 2 for Protenix-v1 and 0 for OpenFold3; 3 of the 93 crystal groups were outside the same ranges (Table 2, Figure 2). Bond lengths and angles were computed from the unmodified coordinates of the output files, in which every SEP, TPO and PTR record carried the standard atom names (P, O1P, O2P, O3P and the ester oxygen), with no duplicate or missing atoms. For each of the four models, none of its 8,010 Ser, Thr, Tyr, Asp and Glu side-chain C–O bonds lay outside 1.15–1.55 Å; other residue types and other modified residues were not examined. In the seeded run, every SEP, TPO and PTR record held each phosphate atom name once, and at all 63 distorted groups the bond from the side chain to the ester oxygen (Cβ–Oγ or Cζ–Oη) was 1.33 to 1.50 Å. The distortion was confined to the phosphate: at 33 distorted groups two terminal oxygens were closer than 2.0 Å, and at 16 closer than 1.0 Å, whereas in intact groups the shortest O–O distance was at least 2.24 Å. Because the P–O and O–P–O values do not depend on which oxygen carries which name, a swap of oxygen labels cannot produce them.

**Figure 2.**
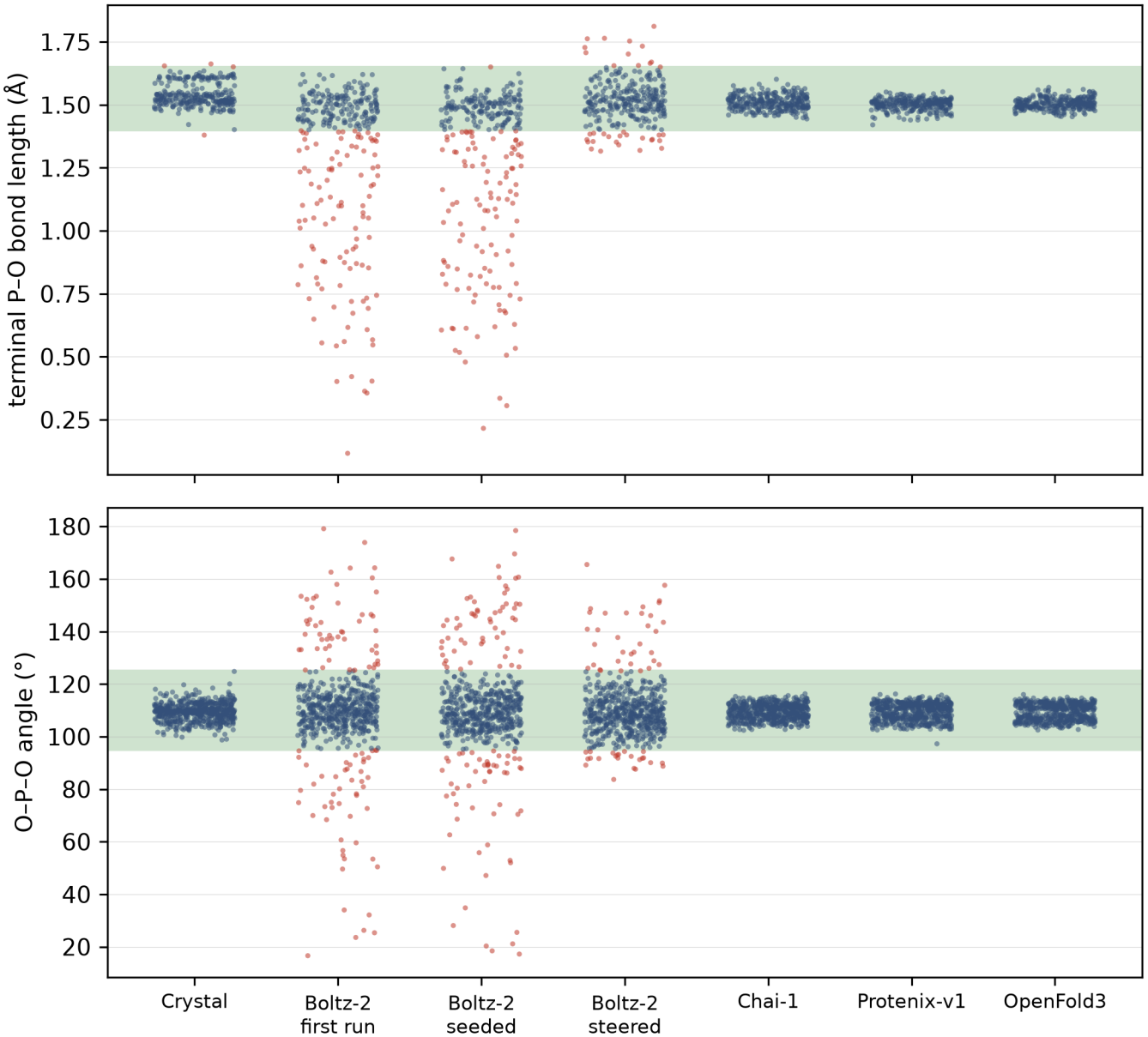
Terminal P–O bond lengths (top) and O–P–O angles (bottom) of the phosphate group in the crystal structures and in the top-ranked prediction of each model and Boltz-2 run, at the 93 paired sites. Green bands mark the accepted ranges; red points lie outside them.

With Boltz-1 run through the same workflow, container, inputs and seed, the top-ranked phosphate group was distorted at 0 of the 23 sites in the 19 chains predicted (6 sequence clusters; all on RTX 3090 GPUs), whereas the seeded Boltz-2 run distorted 19 of the same 23 sites and the unseeded run 21. Boltz-1 terminal P–O bonds ranged from 1.47 to 1.55 Å and O–P–O angles from 103° to 115°, and every phosphotyrosine in this subset was intact with Boltz-1 and distorted with Boltz-2 (15 of 15). The distortion therefore follows the Boltz-2 model and not the workflow, container, input files or seed.

With seed 42, Boltz-2 distorted the group at 63 of 93 sites, and the seeded and first runs gave the same label at 74 sites (Table 2). The seeded count of 63 sites met the post hoc criterion for repetition (at least 30 sites). In the seeded run, 48 of 279 terminal P–O bonds were shorter than 1.0 Å (shortest 0.22 Å), and O–P–O angles ranged from 17° to 178°. The group was distorted in at least one of the 5 samples at 86 sites and in all 5 samples at 43 sites. In the seeded run, the group was distorted at 51 sites at which the phosphate was not misplaced. Every phosphotyrosine group was distorted (28 of 28). The 95% cluster-bootstrap CI of the distorted fraction was 44% to 80% in the first run, 56% to 82% in the seeded run and 37% to 73% in the steered run. For Chai-1 and Protenix-v1 the upper limit was 4%. OpenFold3 had no distorted site, so its bootstrap interval is not defined; the one-sided 95% upper bound for a zero count (Statistical Analysis) is 3.2% with sites treated as independent and 21% per cluster. The distortion was not confined to the two large kinase clusters: the seeded run had a distorted site in 12 of 13 clusters, and outside the two largest clusters it distorted 13 of 18 sites (first run 12, steered 12). All 4 distorted groups of Chai-1 and Protenix-v1 failed only the ester P–O range, with ester bonds at most 0.02 Å below its lower limit of 1.50 Å; the 3 crystal groups lay outside the bond ranges by at most 0.02 Å.

With the steering potentials, Boltz-2 distorted the group at 52 of 93 sites. Relative to the seeded run, 17 sites were no longer distorted with steering and 6 were newly distorted (exact McNemar P = 0.035, with sites treated as independent). The paired difference in the proportion of distorted sites was 0.12 (95% cluster-bootstrap CI −0.04 to 0.24). With steering, 52 sites remained distorted, which did not meet the post hoc criterion for removal (10 or fewer). Phosphotyrosine remained distorted at 27 of 28 sites. With steering, terminal P–O bonds ranged from 1.32 Å to 1.81 Å (0 below 1.0 Å) and O–P–O angles from 84° to 166°. The group was distorted in at least one sample at 71 sites and in all 5 samples at 36. Short contacts below 2.2 Å from a phosphate atom to another residue were found at 22 sites with steering and 19 without. Placement error was similar with and without steering (median RMSD 1.18 Å with steering, 1.12 Å without; 12 and 14 sites misplaced); the difference was not tested.

Boltz-2 pLDDT did not discriminate distorted from intact groups (AUROC 0.56 in the seeded and 0.56 in the steered run; median residue pLDDT 90.8 at distorted and 91.7 at intact groups in the seeded run). When misplacement was defined by a phosphorus displacement above 2.0 Å, which the terminal oxygens do not affect, the first Boltz-2 run misplaced 13 sites (all of them also misplaced by RMSD) with an AUROC of 0.94. The larger oxygen error of Boltz-2 at a similar phosphorus displacement, reported with the continuous placement error below, is consistent with distortion of its phosphate group.

### Phosphate Placement on Paired Sites

Of the 93 paired sites, the phosphate was misplaced (placement error above 2.0 Å) at 14 (15%; 95% cluster CI 11%–36%) for Boltz-2, 19 (20%; 13%–36%) for Chai-1, 17 (18%; 13%–45%) for Protenix-v1 and 16 (17%; 12%–29%) for OpenFold3 (Table 3, Figure 3). Of the 93 paired sites, 11 were misplaced by all four models and 27 by at least one model. On the 76 sites with a same-chain crystal contact, the median fraction of these contacts retained ranged from 67% to 85%, with wide cluster-bootstrap intervals (Table 3).

**Figure 3.**
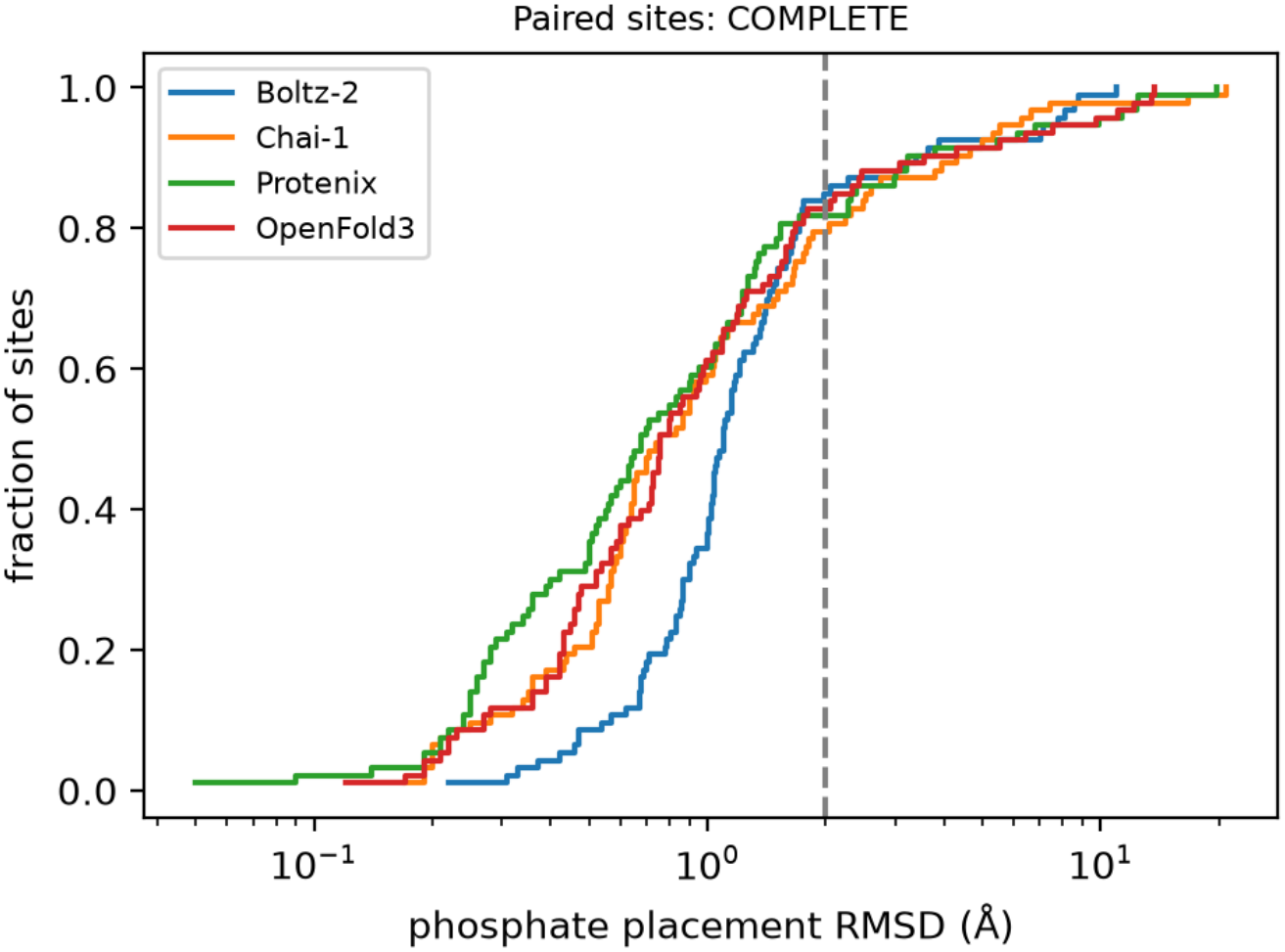
Cumulative fraction of the 93 paired sites by phosphate placement error (RMSD over P, O1P, O2P and O3P), for each model’s top-ranked sample. The dashed line marks 2 Å. RMSD, root-mean-square deviation.

### Comparison between Models

Table 4 gives, for each pair of models, the sites misplaced by both, by model A only and by model B only, and the number of sites at which model A had a strictly lower placement error than model B. Boltz-2 had a placement error above 1 Å at 59 of 93 sites, against 36 to 38 for the other models, and a median error of 1.10 Å against 0.68 to 0.76 Å (Table 3), although its rate above 2.0 Å was the lowest.

**Table 4.**
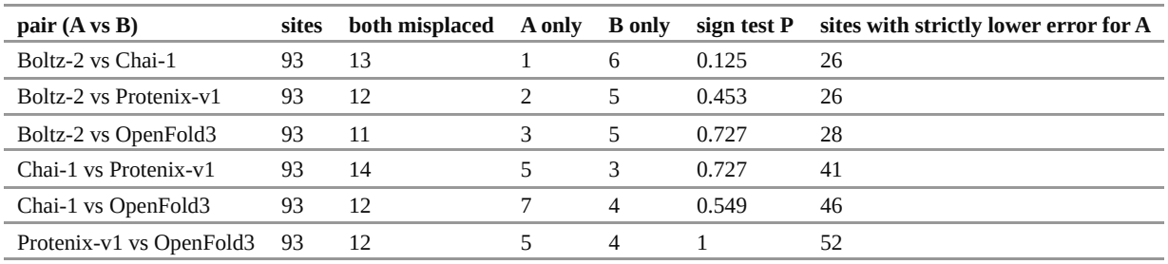
Paired Comparison of Misplacement (Exact Sign Test on Discordant Sites)

### Confidence of Phosphate Atoms

The AUROC of low phosphate pLDDT for misplacement was 0.94 (95% cluster CI 0.87–1.00) for Boltz-2; 0.92 (95% cluster CI 0.84–1.00) for Chai-1; 0.82 (95% cluster CI 0.70–1.00) for Protenix-v1; 0.83 (95% cluster CI 0.57–0.97) for OpenFold3 (Table 3, Figure 4A). None of the sites with a mean phosphate pLDDT of 90 or higher was misplaced (52 sites for Boltz-2 and 33 for Protenix-v1; Chai-1 and OpenFold3 had no site at this cut; in-sample, with a cut that was not prespecified; Table S6). Comparing misplaced and well-placed sites only within the same sequence cluster gave a stratified AUROC of 0.89 for Boltz-2 (0.85 to 1.00); 0.88 for Chai-1 (0.84 to 1.00); 0.73 for Protenix-v1 (0.65 to 0.97); 0.85 for OpenFold3 (0.25 to 0.99) (cluster-bootstrap 95% CIs), lower than the pooled value for Boltz-2, Chai-1 and Protenix-v1 and higher for OpenFold3, from 2 to 4 clusters that contained both misplaced and well-placed sites. Within the two kinase clusters the AUROC was 0.65 to 1.00. Clusters with lower mean phosphate pLDDT also had higher misplacement rates (Spearman ρ over 13 clusters: −0.71 for Boltz-2; −0.66 for Chai-1; −0.88 for Protenix-v1; −0.52 for OpenFold3; Figure 4B), so part of the pooled association lies between protein families. The median phosphate pLDDT differed between models although their misplacement rates were similar (Table 3, Figure 5); whether the numerical pLDDT scales are comparable between models was not established.

**Figure 4.**
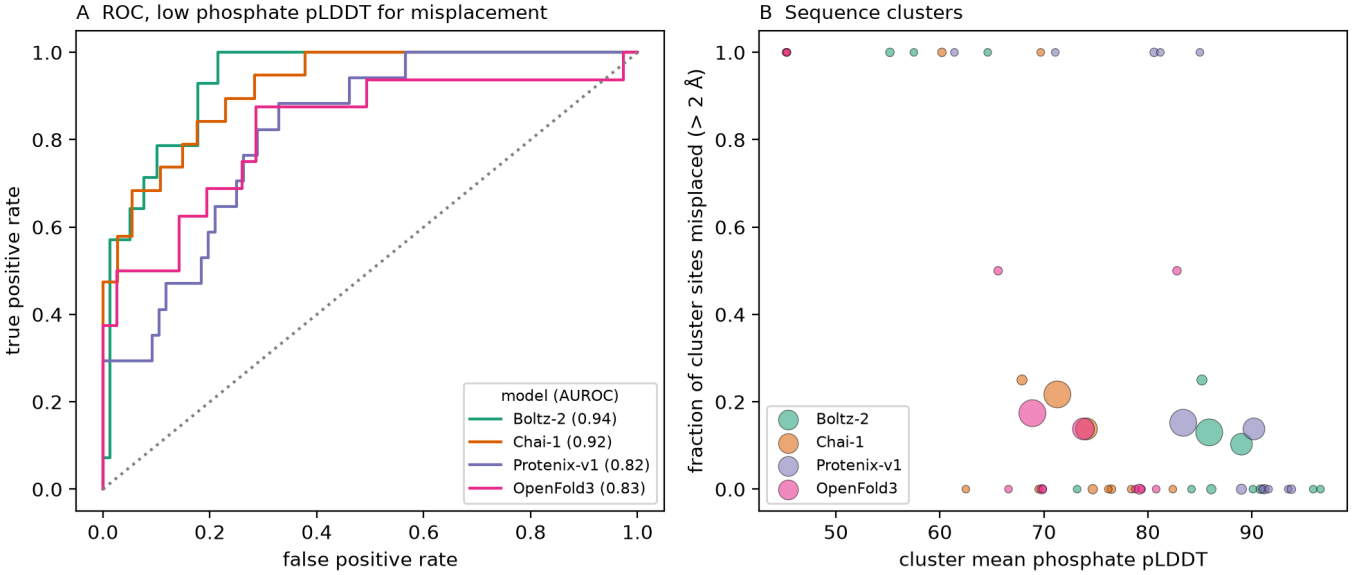
(A) Receiver operating characteristic (ROC) curves of low mean phosphate pLDDT for misplacement on the 93 paired sites, top-ranked sample of each model; the legend gives the AUROC. (B) Mean phosphate pLDDT and fraction of sites misplaced in each of the 13 sequence clusters, one marker per cluster and model; marker area is proportional to the number of sites in the cluster.

**Figure 5.**
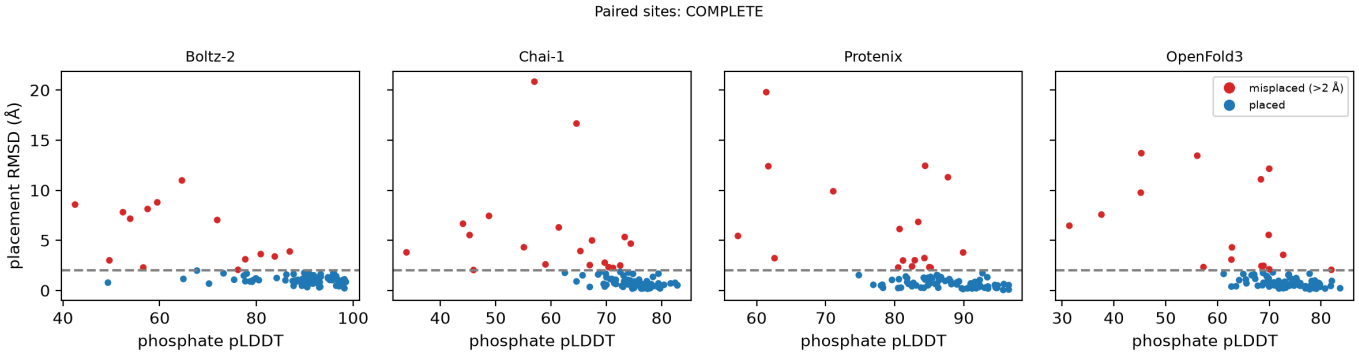
Mean phosphate pLDDT against placement error (RMSD) for each paired site and model. Red markers are sites misplaced (placement error above 2 Å); the dashed line marks 2 Å.

### Spread over the Five Samples

The placement error varied among the five diffusion samples of each run (Table 5). These samples come from one seed per chain, so they describe variation within a run, not reproducibility across seeds. The AUROC of phosphate pLDDT for misplacement was also computed over all five samples (465 per model; 0.82 to 0.92) and on the lowest-ranked valid sample of each run (0.80 to 0.94; Boltz-2 0.87 (95% cluster CI 0.71–1.00); Chai-1 0.94 (95% cluster CI 0.87–1.00); Protenix-v1 0.80 (95% cluster CI 0.67–1.00); OpenFold3 0.92 (95% cluster CI 0.84–1.00)); the association was also observed descriptively in samples not selected by the ranking score, although samples from the same run are correlated and were not treated as independent. Because each ranking score may contain pLDDT terms (the Boltz-2 `confidence_score` includes the mean pLDDT of the structure), the top-ranked sample could favor high pLDDT and bias the association. The top-ranked sample also had the highest mean phosphate pLDDT among the samples of its run in 17 (Chai-1) to 27 (Boltz-2) of 63 runs. As a selection-independent analysis, one valid sample was drawn at random from each run (seed 0); the AUROC was 0.83 (Protenix-v1) to 0.94 (Chai-1), and over 1,000 random draws the central 95% of AUROC values lay between 0.79 and 0.95 for all four models. With each sequence cluster left out in turn, the AUROC on the top-ranked samples stayed between 0.77 and 0.99; misplaced sites occurred in only 6 or 7 of the 13 clusters, depending on the model.

**Table 5.**
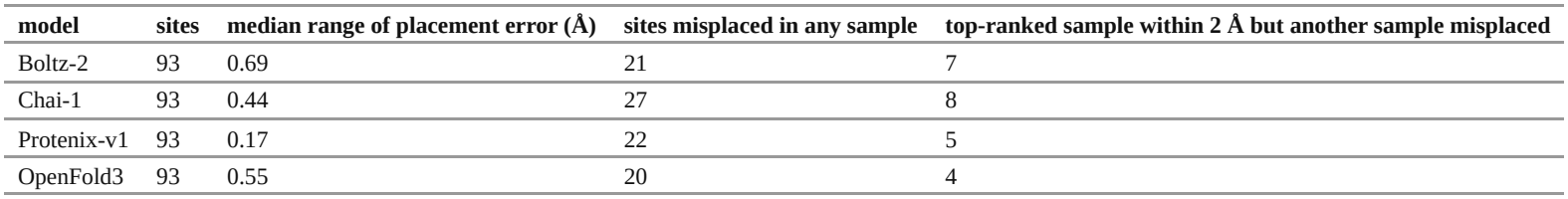
Placement Error over the Five Samples on Paired Sites.

### Training-Period Homologues

At both cutoffs, 54 of the 63 chains had a homology score above 0.9, 8 between 0.3 and 0.9 and 1 of 0.3 or lower (Table 6). At the 1 June 2023 cutoff, 78 of 93 paired sites had a qualifying phosphorylated PDB homologue; at 30 September 2021, 77 did; at 12 January 2021 (Chai-1), 76 did. Table 7 gives model-specific placement rates using each model’s assigned cutoff. Failure to identify a phosphorylated PDB homologue does not establish that the site was absent from the models’ training or distillation data.

**Table 6.**
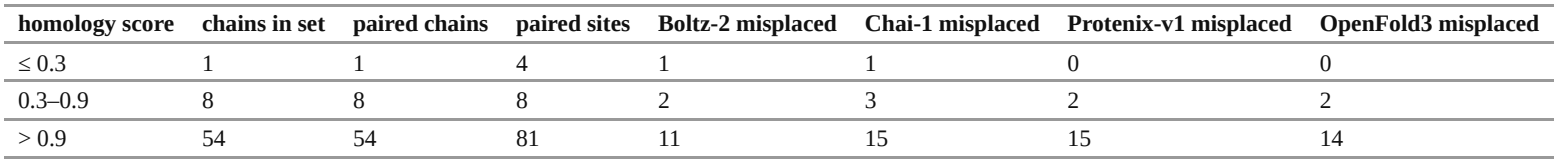
Misplaced Sites by Homology Bin (Paired Sites). The 1 June 2023 and 30 September 2021 cutoffs gave identical bins.

**Table 7.**
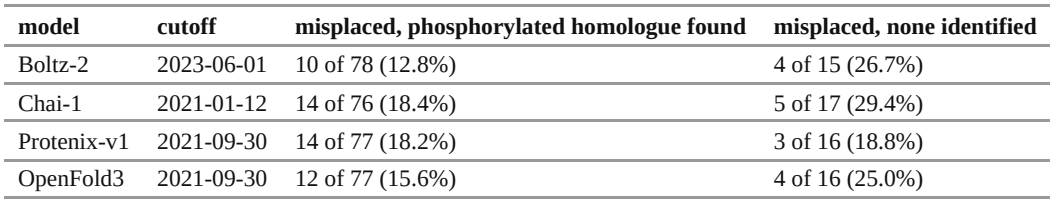
Phosphate Misplacement by Detection of a Phosphorylated PDB Homologue (Exploratory)

### Phosphate pLDDT Compared with Other Confidence Measures

For all four models, the point estimate of the AUROC was higher for phosphate pLDDT than for chain-level pLDDT, and the cluster-bootstrap 95% CI of the difference was above zero (Table 8). For the difference from the mean pLDDT of the local environment, the CI included zero for Chai-1, Protenix-v1 and OpenFold3, and its lower bound was 0.00 after rounding for Boltz-2. Phosphate pLDDT did not differ measurably from the pLDDT of the residue’s own Cα for any model; for Boltz-2 the two are the same value (Methods). For OpenFold3, the local-environment pLDDT had a higher AUROC (0.89) than phosphate pLDDT (0.83). The counts of misplaced phosphates with a superposition-set Cα error above 2 Å were 5 of 14 for Boltz-2; 7 of 19 for Chai-1; 7 of 17 for Protenix-v1; 9 of 16 for OpenFold3.

**Table 8.**
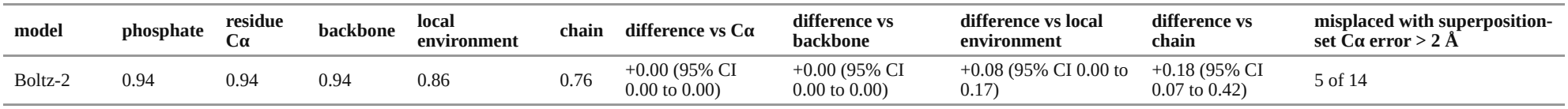
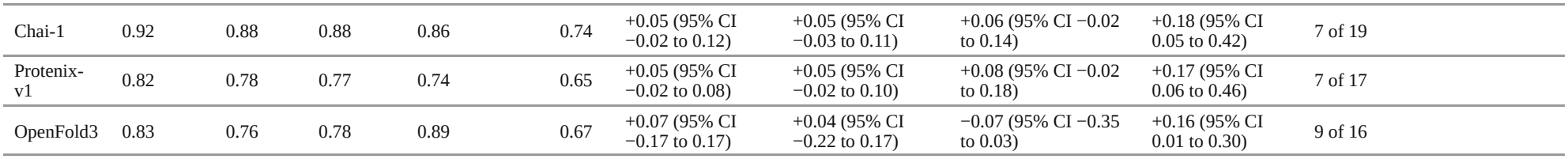
AUROC for Misplacement of Phosphate pLDDT and Other pLDDT Measures, and Paired Differences (Phosphate minus Other; Exploratory). Backbone is the mean over N, Cα, C and O of the residue; local environment is the mean Cα pLDDT of the superposition set. Differences were computed before rounding, with cluster-bootstrap 95% CIs.

### Sequence Clusters and Continuous Placement Error

At 30% sequence identity the 63 chains formed 13 clusters; the two largest held 28 and 21 chains, all protein kinases (Table S2). Boltz-2 had a higher placement error than each other model at 63 to 66 of the 93 sites (errors rounded to 0.01 Å; 1 to 2 exact ties per pair), with a median difference of 0.19 to 0.32 Å. The difference was larger for the oxygens than for the phosphorus: the median oxygen error of Boltz-2 was 1.22 Å against 0.72 to 0.84 Å, whereas its median phosphorus displacement was 0.61 Å against 0.52 to 0.55 Å (Table 9). These differences between models in continuous error are descriptive and were not tested.

**Table 9.**
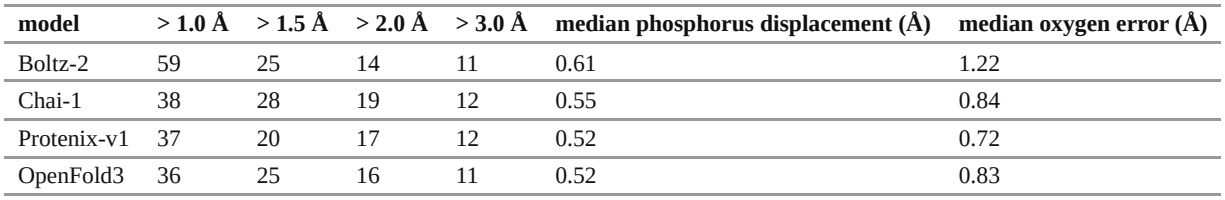
Sites above Four Error Thresholds, and Phosphorus and Oxygen Error (Exploratory)

### Reference Quality and Crystal Environment of the Phosphate

Of the 93 crystal phosphates, 8 had an atom with occupancy below 1, 1 had an alternative conformation and 35 had a mean B-factor more than twice the chain median Cα B-factor (median ratio 1.51). Misplacement was numerically more frequent at the high-B sites (8 to 10 of 35, 23% to 29%) than at the other 58 sites (10% to 16%), a difference that was not tested; some of the measured misplacement may lie at phosphates whose crystal position is less well defined. In the crystal, 22 phosphates contacted another chain (9), a ligand or ion (1) or a symmetry mate (12); these partner-dependent sites held 5 to 6 of the misplaced sites per model. Without them, misplacement was 13% to 20% and the AUROC of phosphate pLDDT stayed between 0.81 and 0.97 (Table 10). Weighting each sequence cluster equally gave misplacement rates of 25% to 41%, higher than the site-weighted rates.

**Table 10.**
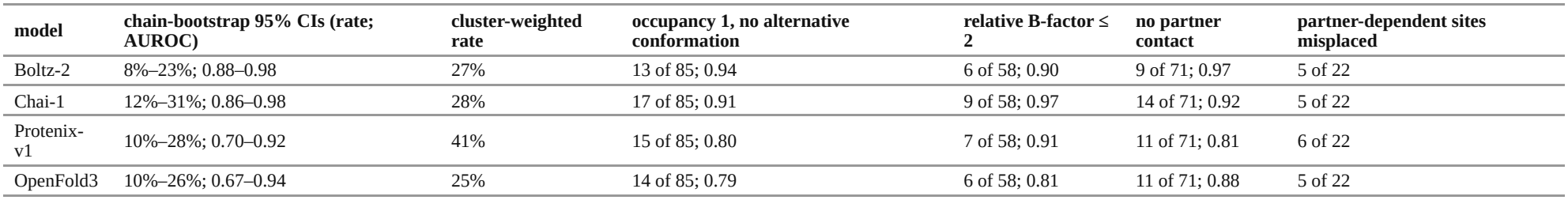
Sensitivity of the Misplacement Rate and AUROC to the Resampling Unit, Reference Quality and Crystal Environment (Exploratory). In the fourth to sixth columns, each cell gives misplaced sites of the sites kept, then the AUROC of phosphate pLDDT on those sites.

### Unmodified Hydroxyl Residues as a Control, and Superposition Sensitivity

In the same predictions, the hydroxyl oxygen of 2,560 unmodified Ser, Thr and Tyr residues was misplaced (error above 2.0 Å) at 12% to 13% of residues per model, and the ester oxygen of the 93 phosphorylated residues at 13% to 19% (Table 11). Low pLDDT of the hydroxyl oxygen was associated with its misplacement for the unmodified residues as well, with an AUROC of 0.83 to 0.86, against 0.83 to 0.95 for the same oxygen of the phosphorylated residues. The cluster-bootstrap CI of the AUROC difference (phosphorylated minus unmodified) was above zero for Boltz-2 and Chai-1 and included zero for the other models. Because a similar association was observed for unmodified Ser, Thr and Tyr hydroxyl oxygens in the same chains, it was not shown to be specific to phosphorylation.

**Table 11.**
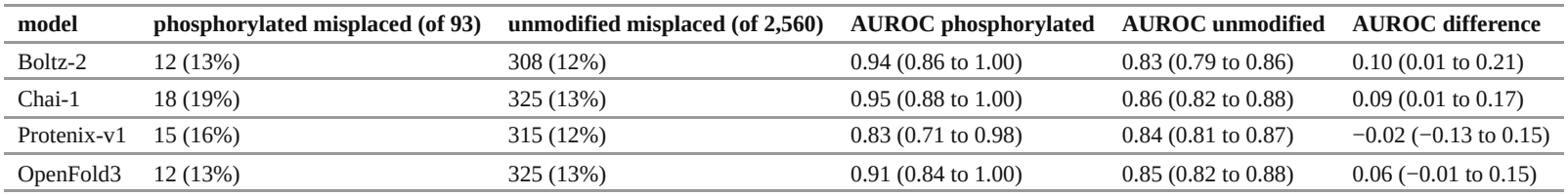
Hydroxyl-Oxygen Placement and pLDDT for Phosphorylated and Unmodified Ser, Thr and Tyr in the Same Predictions (Exploratory). Misplaced: oxygen error above 2.0 Å after local superposition. AUROC of the oxygen pLDDT with cluster-bootstrap 95% CIs; the difference is phosphorylated minus unmodified.

The primary superposition set used a 12 Å radius. With a 16 Å radius, 1 to 3 sites per model changed class; with 8 Å, 6 to 12 changed. After superposition on the whole chain, 18 to 25 sites per model were above 2.0 Å, because global superposition adds domain and loop displacement to the local error, and the AUROC of phosphate pLDDT was 0.76 to 0.88 (Table 12).

**Table 12.**
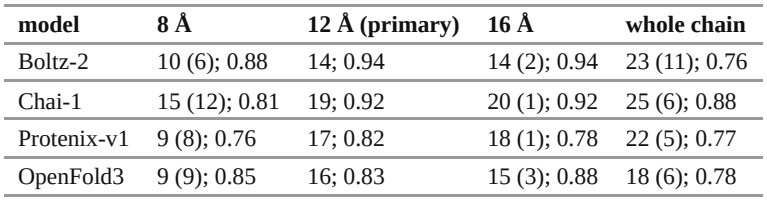
Phosphate Misplacement and AUROC by Superposition Set (Exploratory). Each cell gives the number of sites above 2.0 Å (in parentheses, sites that changed class relative to the 12 Å set), then the AUROC of phosphate pLDDT.

### Error Decomposition and a Matched Control

After superposition on the backbone of the phosphorylated residue and its two neighbors, 10 to 15 of the misplaced phosphates per model were still above 2.0 Å, and the other 2 to 6 fell below it (Table 13). This residue-frame test does not separate side-chain from backbone error: a different local backbone conformation also turns the side chain within that frame, and the local Cα RMSD of residues i−2 to i+2 was above 1.0 Å at 11, 16, 13 and 12 of the 14, 19, 17 and 16 misplaced sites (Boltz-2, Chai-1, Protenix-v1 and OpenFold3), including 9, 13, 8 and 7 that were above 2.0 Å in the residue frame. Misplaced sites often also showed local backbone displacement; side-chain torsions were not analyzed. When the unmodified residues were weighted to match the phosphosites on residue type and local backbone error, their AUROC was 0.85 to 0.86; the CI of the difference (ester-oxygen AUROC at the phosphosites minus matched-control AUROC) was above zero for Chai-1 and included zero for Boltz-2, Protenix-v1 and OpenFold3. The 2,560 unmodified residues came from the same 63 chains and 13 clusters as the phosphosites, so they are not independent observations; all CIs resample clusters. As a measure that needs no superposition, the local distance difference test (lDDT; the fraction of crystal distances reproduced within 0.5, 1, 2 and 4 Å, averaged) of the phosphorus atom over the crystal Cα atoms within 15 Å (median 0.46, 0.50, 0.55 and 0.53 at misplaced and 0.93, 0.96, 0.95 and 0.95 at well-placed sites) correlated with the placement error (Spearman ρ −0.70 for Boltz-2; −0.77 for Chai-1; −0.78 for Protenix-v1; −0.79 for OpenFold3). The phosphate pLDDT correlated with this lDDT (ρ 0.61 (0.27 to 0.83) for Boltz-2; 0.58 (0.42 to 0.74) for Chai-1; 0.44 (0.12 to 0.81) for Protenix-v1; 0.53 (0.29 to 0.75) for OpenFold3, cluster-bootstrap 95% CIs) and with the continuous placement error (ρ −0.44 for Boltz-2; −0.65 for Chai-1; −0.51 for Protenix-v1; −0.52 for OpenFold3), so the association was also seen with a measure that does not depend on the local superposition.

**Table 13.**
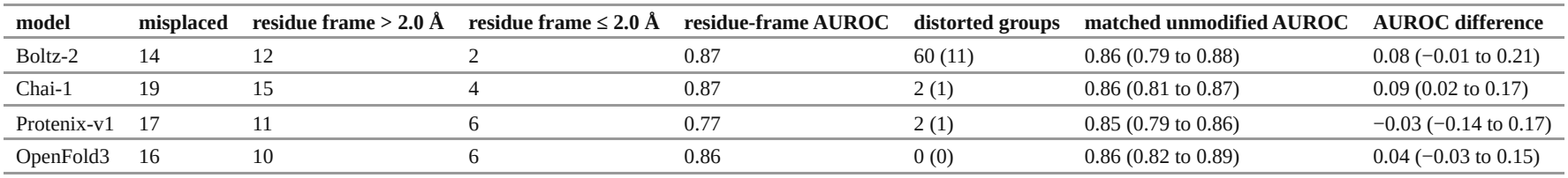
Error Decomposition, Distorted Phosphate Groups and Matched Hydroxyl-Oxygen Control (Exploratory). Residue frame above 2.0 Å: misplaced sites whose phosphate RMSD stays above 2.0 Å after superposition on the residue frame; at or below: the remainder (the labels describe the test, not a cause). Residue-frame AUROC: AUROC of phosphate pLDDT for a residue-frame RMSD above 2.0 Å. Distorted: groups with a bond or angle outside the stated ranges, of 93 (in parentheses, at misplaced sites). Matched control: AUROC of the unmodified hydroxyl oxygens weighted to the phosphosite distribution over residue type and local backbone error, and the difference (AUROC of the ester oxygen of the phosphorylated residues, as in the hydroxyl-oxygen control, minus the matched unmodified AUROC), with cluster-bootstrap 95% CIs.

## DISCUSSION

With the Boltz-2 release and the single-chain inputs tested here, the top-ranked prediction had a distorted phosphate group at more than half of the 93 phosphosites, whereas Chai-1, Protenix-v1 and OpenFold3 did so at 2 or fewer. The distortion was also found with a fixed seed (63 of 93 sites, same label as the unseeded run at 74); the two runs used the same input files and differed in seed and workflow commit. With the steering potentials, 52 instead of 63 sites were distorted and no terminal bond was shorter than 1.0 Å. More than half of the groups, including all but one phosphotyrosine, remained outside the accepted ranges, and the cluster-bootstrap interval of the difference included zero. Distortion was not reflected in pLDDT and was found mostly at sites where the phosphate was placed within 2.0 Å, so in this benchmark neither the confidence score nor a placement threshold separated distorted from intact groups. Boltz-1, run through the same workflow, container, inputs and seed, gave intact groups at all 23 sites it was tested on, so the distortion follows the Boltz-2 model; its cause within the model was not established. Two reports in the Boltz issue tracker describe distorted geometry of other modified residues, one of them noting correct phosphoserine geometry, and one asks whether the steering potentials are applied to modified residues;^15,16^ here phosphoserine was distorted less often than phosphothreonine and phosphotyrosine, and steering did not remove the distortion. For the Boltz-2 release and the single-chain inputs used here, most predicted phosphate groups lay outside the geometry ranges; the effect on salt-bridge and hydrogen-bond analysis was not measured.

In this study, Boltz-2, Chai-1, Protenix-v1 and OpenFold3 were compared on phosphosites in 63 protein chains from crystal structures released after the stated training cutoffs of all four models, although most chains had a close homologue released before those cutoffs. The models received the same input sequences and the same number of samples, and each chain was run with one seed. Other settings differed between models: recycling and precision differed, Protenix-v1 used a different MSA server and OpenFold3 used its preset defaults (Structure Prediction). Low pLDDT at the phosphorylated residue was associated with misplaced phosphates for all four models. A similar association was observed for the hydroxyl oxygen of unmodified Ser, Thr and Tyr in the same chains (Table 11), so it was not shown to be specific to the phosphate group. In this benchmark, the AUROC at phosphosites was higher than at the hydroxyl oxygens of unmodified Ser, Thr and Tyr for Boltz-2 and Chai-1 and did not differ measurably for Protenix-v1 and OpenFold3; after matching on residue type and local backbone error, the difference remained above zero for Chai-1 only; other side chains were not tested and no threshold was validated. The pairs of models disagreed at too few sites for the paired comparisons to detect a difference in misplacement at the 2.0 Å threshold or to show equivalence (Table 4). At the lower threshold of 1 Å, Boltz-2 exceeded the threshold at more sites than the other models (Table 9). Most misplaced sites also showed local backbone displacement, and the residue-frame analysis did not separate side-chain error from backbone error (Table 13).

No site with a phosphate pLDDT of 90 or higher (Boltz-2 and Protenix-v1 only) was misplaced, but this in-sample observation rests on 8 clusters and does not validate a threshold (Table S6). Because the comparability of pLDDT scales between models was not established, one pLDDT cut cannot be assumed to carry over between models. In a deposited data and code record, Fellinger et al. reported that pLDDT does not flag the distortion of the Cα atom of phosphorylated residues by AlphaFold 3 and Chai-1.^10^ The two results concern different atoms and different errors and are not directly comparable: Fellinger et al. measured the geometry of the Cα, whereas here the confidence of the residue was associated with the placement error of its phosphate. Phosphate pLDDT could not be distinguished from the pLDDT of the residue’s own Cα (Table 8), so these data do not show that the signal is specific to the phosphate atoms. Backbone error near the site may account for part of the association, because 5 to 9 of the misplaced phosphates per model had a superposition-set Cα error above 2 Å (Table 8). Within sequence clusters the AUROC was 0.73 to 0.89, lower than the pooled value for 3 of the four models, and clusters with lower mean pLDDT had more misplaced sites, so part of the association reflects differences between protein families. The association was also observed on one randomly drawn sample per run, which the ranking score did not choose (AUROC 0.83 to 0.94).

Most chains (54 of 63 at the 1 June 2023 cutoff and 54 at the 30 September 2021 cutoff) had a close training-period homologue. Stephenson et al. reported that the choice of homology filter changes the apparent performance of structure prediction models;^17^ the present set contains too few chains without a close homologue to estimate phosphosite performance reliably in that group. Sites without an identified phosphorylated PDB homologue (15 to 17 per model) held 3 to 5 misplaced sites per model (Table 7), too few to compare placement with and without such a homologue. The PDB search also cannot establish whether a model encountered a site through distillation or another source.

Each chain was predicted alone, without partner chains or ligands; 22 of the 93 crystal phosphates had a contact with another chain, a ligand or ion, or a symmetry mate, and the association with pLDDT remained when these sites were excluded (Table 10). In addition, 35 crystal phosphates had a high relative B-factor and held more of the misplaced sites, so some misplacement may reflect an uncertain reference position. Protenix-v1 used a different MSA server from the other three models. The homology search covered the PDB only, not the distillation sets of the models. Each pair of models disagreed at 7 to 11 sites only, which limits the power of the paired comparisons. The chains fall into 13 sequence clusters, two of which hold most of the set, so the results describe these protein families more than phosphoproteins in general. The higher placement error of Boltz-2 lay mainly in the non-bridging oxygens; its effect on hydrogen-bond geometry was not measured. The seeded and steered runs used one seed, so the seed-to-seed variation of the steered run was not measured. AlphaFold 3 was not evaluated (Introduction), and the results may not hold for other co-folding models.

## CONCLUSIONS

In this benchmark, Boltz-2 (boltz 2.2.1, single-chain inputs) predicted a distorted phosphate group at most phosphosites, with and without a fixed seed, and with its inference-time steering potentials 52 of 93 sites remained distorted; Chai-1, Protenix-v1 and OpenFold3 predicted distorted groups at 2 or fewer sites, and Boltz-1 run through the same workflow at none of the 23 sites tested. Low pLDDT at the phosphorylated residue was associated with misplaced phosphates in Boltz-2, Chai-1, Protenix-v1 and OpenFold3, more strongly than chain-level pLDDT, but not measurably more strongly than the pLDDT of the same residue’s Cα. Each model misplaced the phosphate group by more than 2.0 Å at 15% to 20% of the 93 sites of this benchmark, which is dominated by two kinase clusters, and the paired comparisons on the same sites had too few discordant sites to detect a difference between models (exact sign test, smallest unadjusted P = 0.125 among six comparisons; Table 4). A similar association was observed for unmodified Ser, Thr and Tyr hydroxyl oxygens in the same chains, so the association was not shown to be specific to phosphorylation. Because 54 of the 63 post-cutoff chains have a close training-period homologue, the release-date split used here was not a test on unseen phosphoproteins. We suggest that benchmarks of phosphorylated residues check the bond geometry of the predicted phosphate group and report the training-period homology of the test set in addition to the release-date split.

## Supporting information

Supporting Information: analysis archive (inputs, per-site results, scripts, top-ranked structures)

## ABBREVIATIONS

AUROC: area under the receiver operating characteristic curve
CCD: Chemical Component Dictionary
CI: confidence interval
GPU: graphics processing unit
lDDT: local distance difference test
MSA: multiple sequence alignment
PDB: Protein Data Bank
pLDDT: predicted local distance difference test
PTR: phosphotyrosine
RMSD: root-mean-square deviation
SEP: phosphoserine
TPO: phosphothreonine
TRS: Tool Registry Service.

## DATA AND SOFTWARE AVAILABILITY

The four prediction workflows are deposited in the Omic tool registry, a Global Alliance for Genomics and Health (GA4GH) Tool Registry Service (TRS) at https://trs.cluster.omic.ai. Each workflow was run at the commit and with the container image listed below. The Chai-1, Protenix-v1 and OpenFold3 images are referenced by digest; the Boltz-2 image is referenced by tag. All images are hosted in the Omic container registry (harbor.cluster.omic.ai/omic/). The workflow definitions (`main.nf`) are also included in the Supporting Information archive, so they can be read without access to the registry.

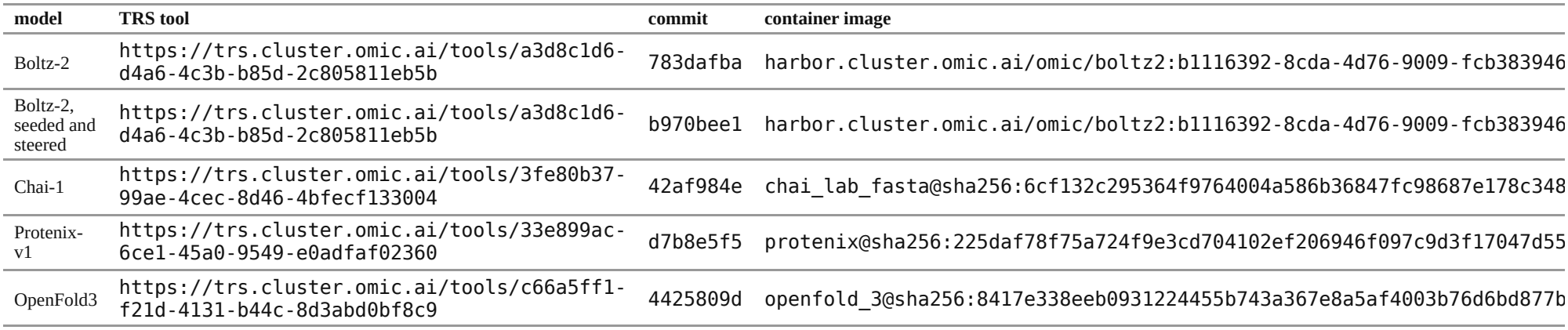

The model inputs (`data/v2/inputs`), the dataset (`cases.json`, `dedup.json`), homology (`homology.json`, `seen.json`), frozen versions (`frozen.json`), per-run results (`<model>/results.json`), failures (`failures.json`), the derived statistics (`numbers.json`, `paired_sites.json`) and the analysis scripts (`v2_inputs.py`, `v2_batch.py`, `v2_collect.py`, `v2_analyze.py`, `v2_seen.py`, `v2_robust.py`, `v2_homology_chai.py`, `v2_extras.py`, `v2_build_paper.py`), the exploratory statistics (`robust_numbers.json`, `extras_numbers.json`) and the analysis plan (`RERUN_PLAN.md`) are provided as Supporting Information (`SI_phosphate_placement_v3.zip`) and are deposited, with the predicted structures, at Zenodo (DOI: 10.5281/zenodo.24681782) under a CC BY 4.0 license. All reported statistics can be regenerated from the per-run results in this archive with the analysis scripts. The predicted structures are provided as a second Supporting Information file (`predictions_v2_all_samples.tar.gz`): all five samples of each run for the 63 chains of the evaluation set and for 17 further chains (18 for Boltz-2) that were predicted but removed as duplicate sequences (Dataset Construction), as PDB files for Boltz-2 and mmCIF files for the other models, with the pLDDT written by each model in the B-factor column (per residue for Boltz-2, per atom for the others). The rank of each sample is given in the per-run results. The MSAs are not included. The first Boltz-2 run cannot be rerun exactly because its seed was not fixed. The seeded and steered Boltz-2 runs (`data/v3/runs.json`, `data/v3/<run>/results.json`), their top-ranked predicted structures (all five samples of each run are in the Zenodo record as `predictions_seeded_steered_all_samples.tar.gz`), the derived statistics (`v3_numbers.json`, `v3_site_rows.json`) and their scripts (`v3_batch.py`, `v3_collect.py`, `v3_analyze.py`, `v3_figs.py`, `v3_build_paper.py`) are included in the same archive. The crystal structures are available from the PDB under the identifiers in Table S1. Boltz-2 (MIT license), Chai-1 (chai-lab, Apache 2.0), Protenix (Apache 2.0) and OpenFold3 (Apache 2.0) are publicly available.

## ASSOCIATED CONTENT

### Supporting Information

Table S1, evaluation set with resolution, length and training-period homology per site; Table S2, sequence clusters, protein families and misplaced sites; Table S3, crystal reference quality and environment per site; Table S4, runs per model; Table S5, per-site results of the top-ranked prediction; Table S6, sites with a mean phosphate pLDDT of 90 or higher; Figure S1, terminal P–O bond lengths of the crystal and predicted phosphate groups (PDF), complementing Figure 2. Analysis archive with inputs, per-site results and scripts (ZIP). Predicted structures, all five samples of each run with model pLDDT (`predictions_v2_all_samples.tar.gz`, TAR.GZ).

## AUTHOR INFORMATION

### Authors

Olamide Isreal Odesanya, Omic Inc., Seattle, Washington, USA;

Mervin Gaitho, Omic Inc., Seattle, Washington, USA;

Gabriel Richman, Omic Inc., Seattle, Washington, USA;

### Author Contributions

M.S. designed the benchmark, ran the predictions and analysis, and wrote the manuscript. O.I.O. and M.G. checked the analysis and reviewed the manuscript. G.R. supervised the study and revised the manuscript.

### Notes

G.R. is the founder of Omic Inc., and M.S., O.I.O. and M.G. are employees of Omic Inc., which operates the research platform used to run the workflows. The authors declare no other competing interests.

## ACKNOWLEDGMENTS

The predictions were run on the Omic research platform (https://omic.ai), with the workflows and containers listed in Data and Software Availability and the hardware given in Methods. This work was funded by Omic Inc.

## Use of AI Tools

Claude (Anthropic) helped write the analysis scripts and draft the text, and Claude Sonnet and DeepSeek models were used to review drafts of the manuscript. The reported statistics are computed by these scripts from the per-run results in the Supporting Information archive. The authors checked the work and take responsibility for it.

## Supporting Information

### Supplementary Tables

**Table S1.**
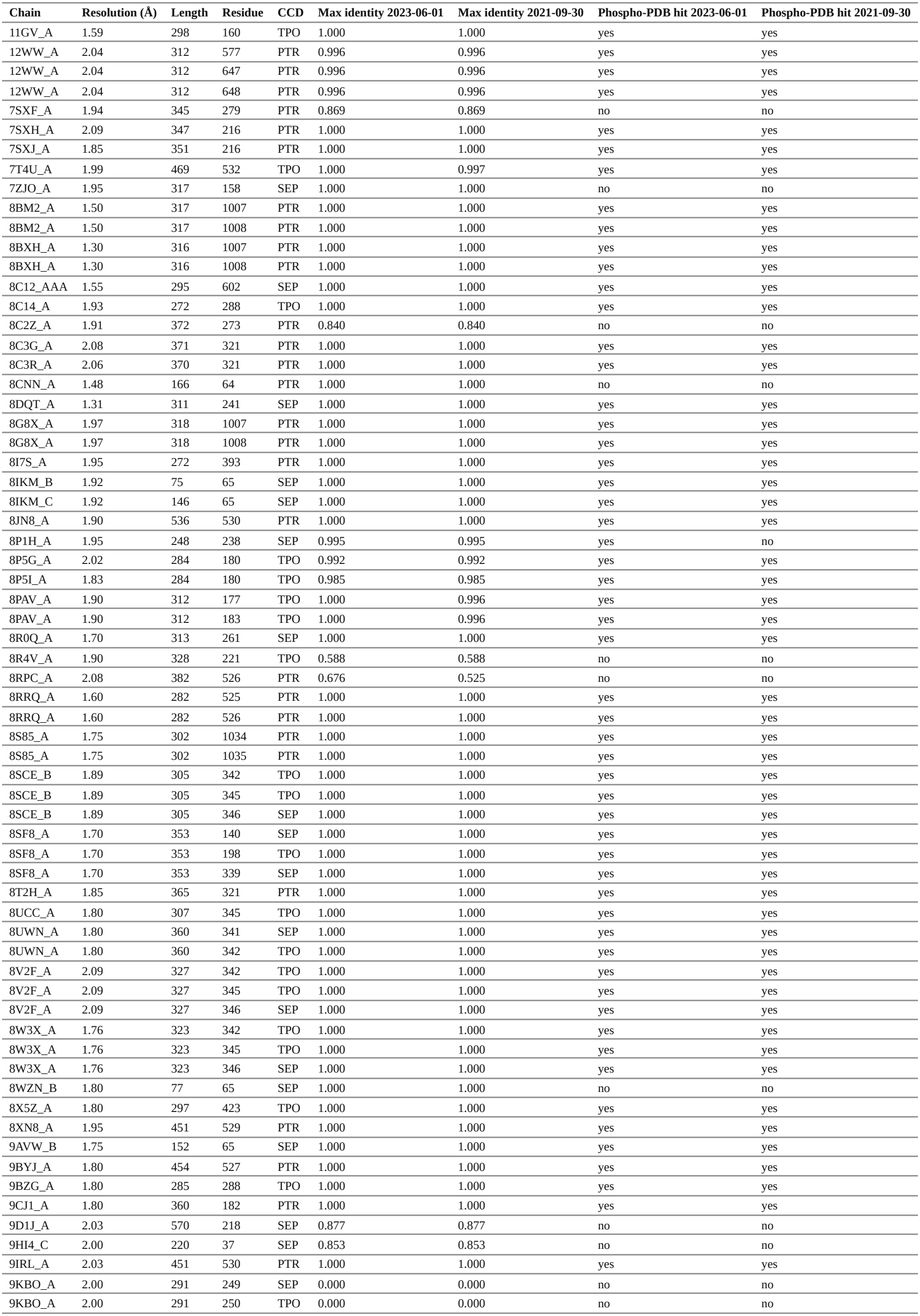
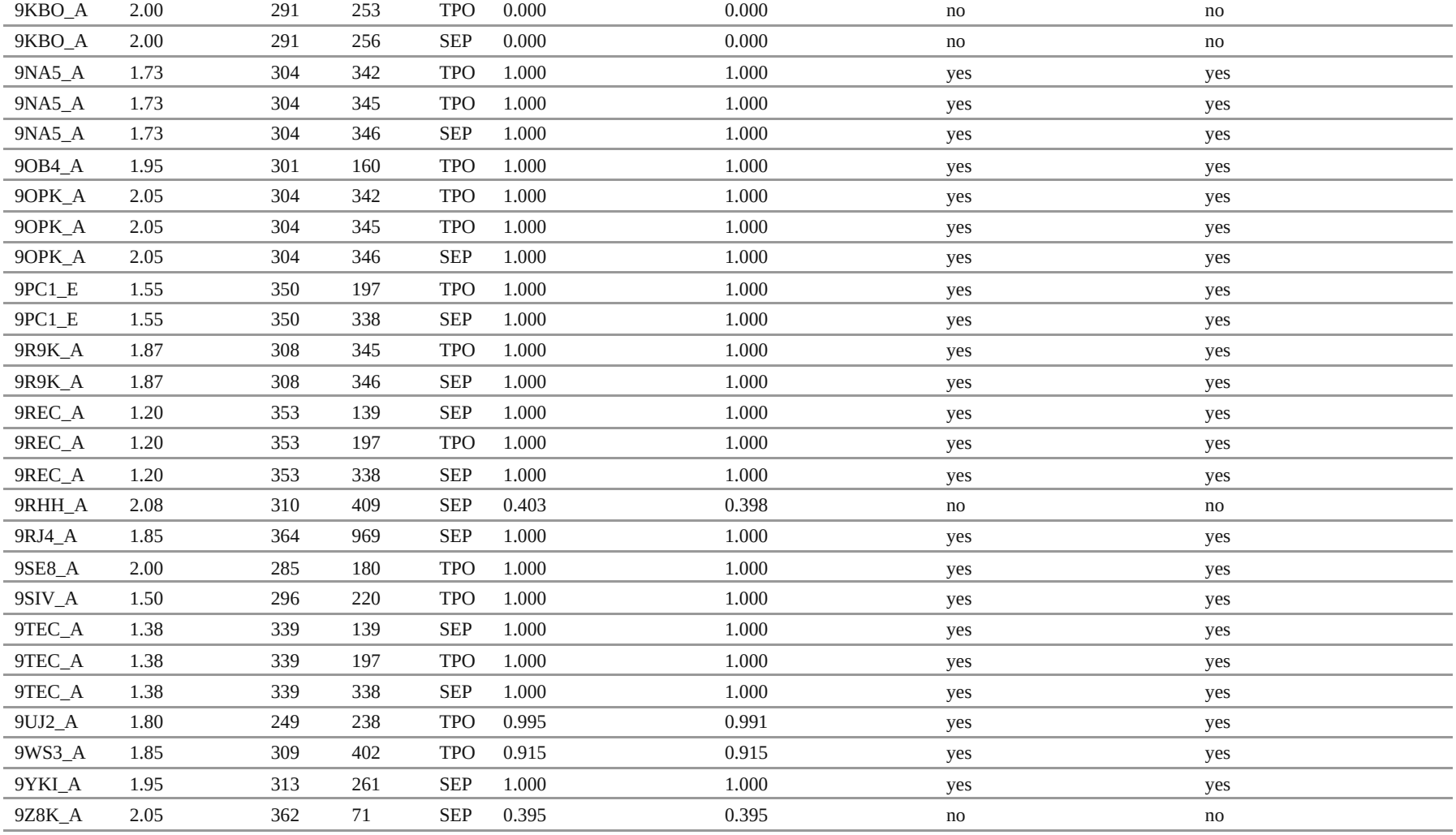
Planned evaluation set (63 chains, 93 phosphosites) Max identity is the highest sequence identity to any PDB chain released before each cutoff. Phospho-PDB hit means at least one hit with ≥90% identity and ≥50% coverage from a PDB entry containing SEP, TPO or PTR has the modified residue at the aligned site. No hit identified does not establish that the model had no training or distillation exposure.

**Table S2.**
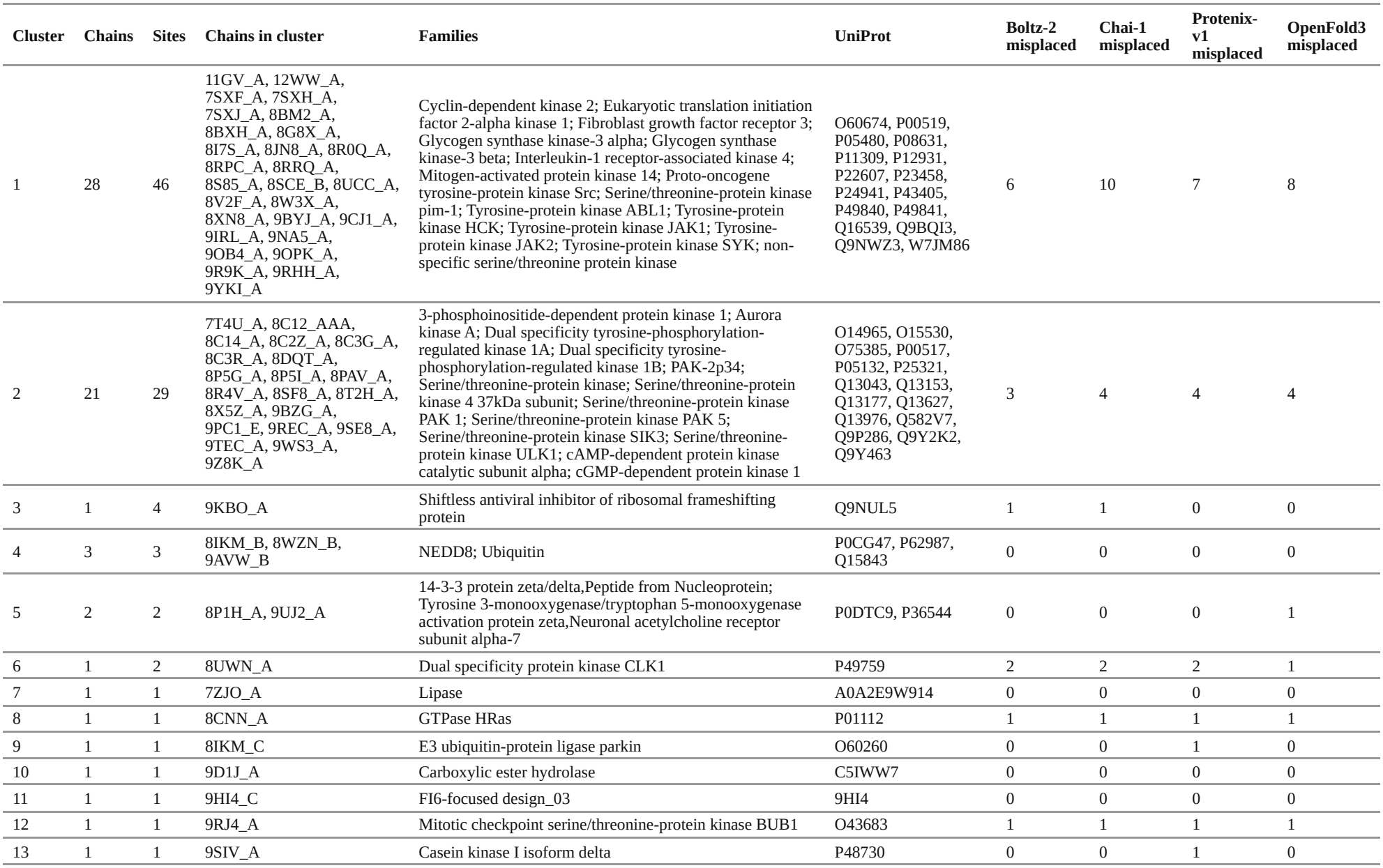
Sequence clusters at 30% identity (13 clusters), protein families and misplaced sites. Families are the entity descriptions and UniProt accessions of the crystal mmCIF files. Misplaced: sites above 2 Å for the top-ranked prediction. Exploratory (scripts/v2_robust.py).

**Table S3.**
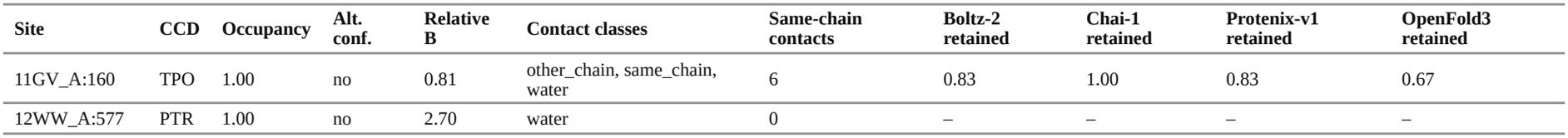
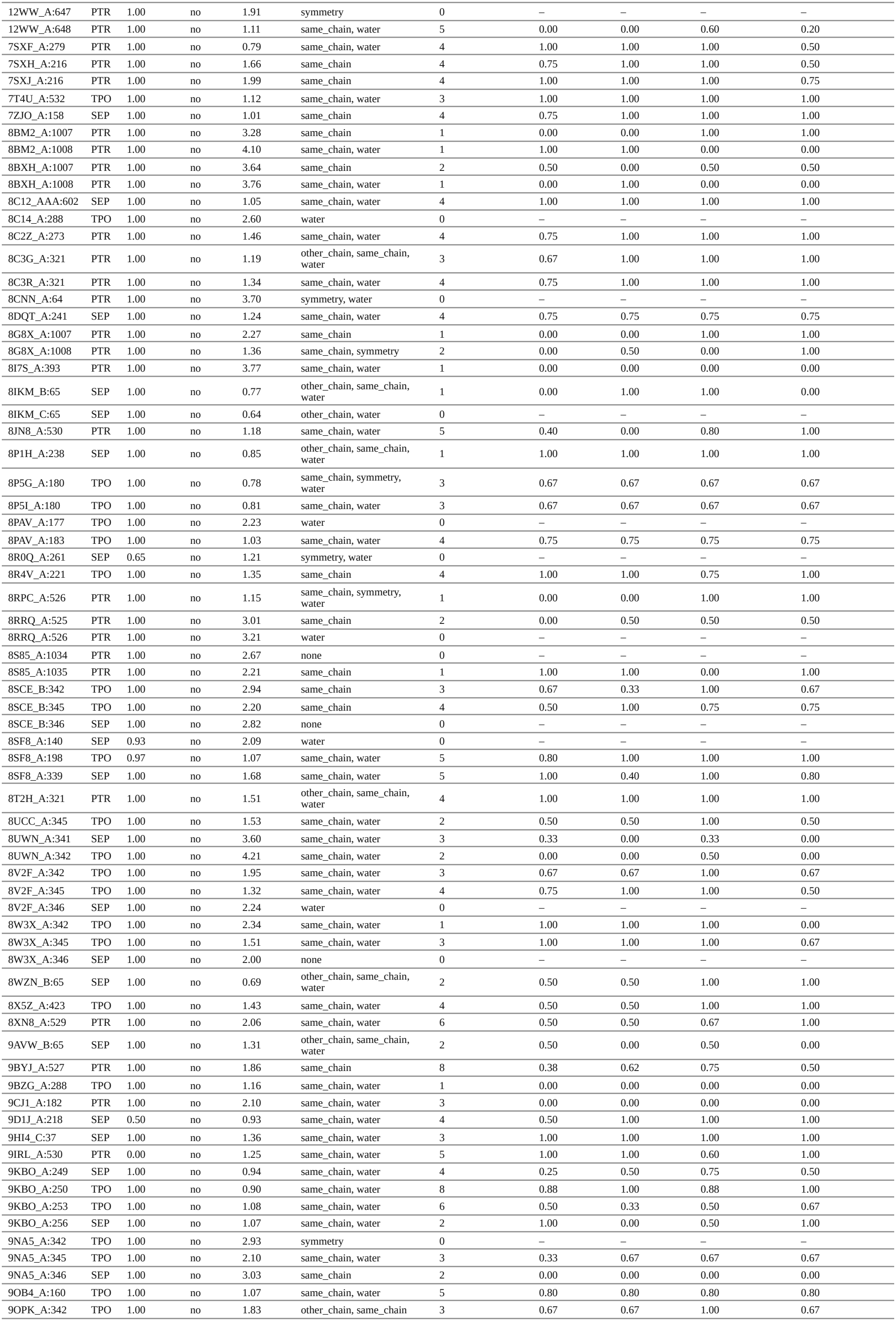
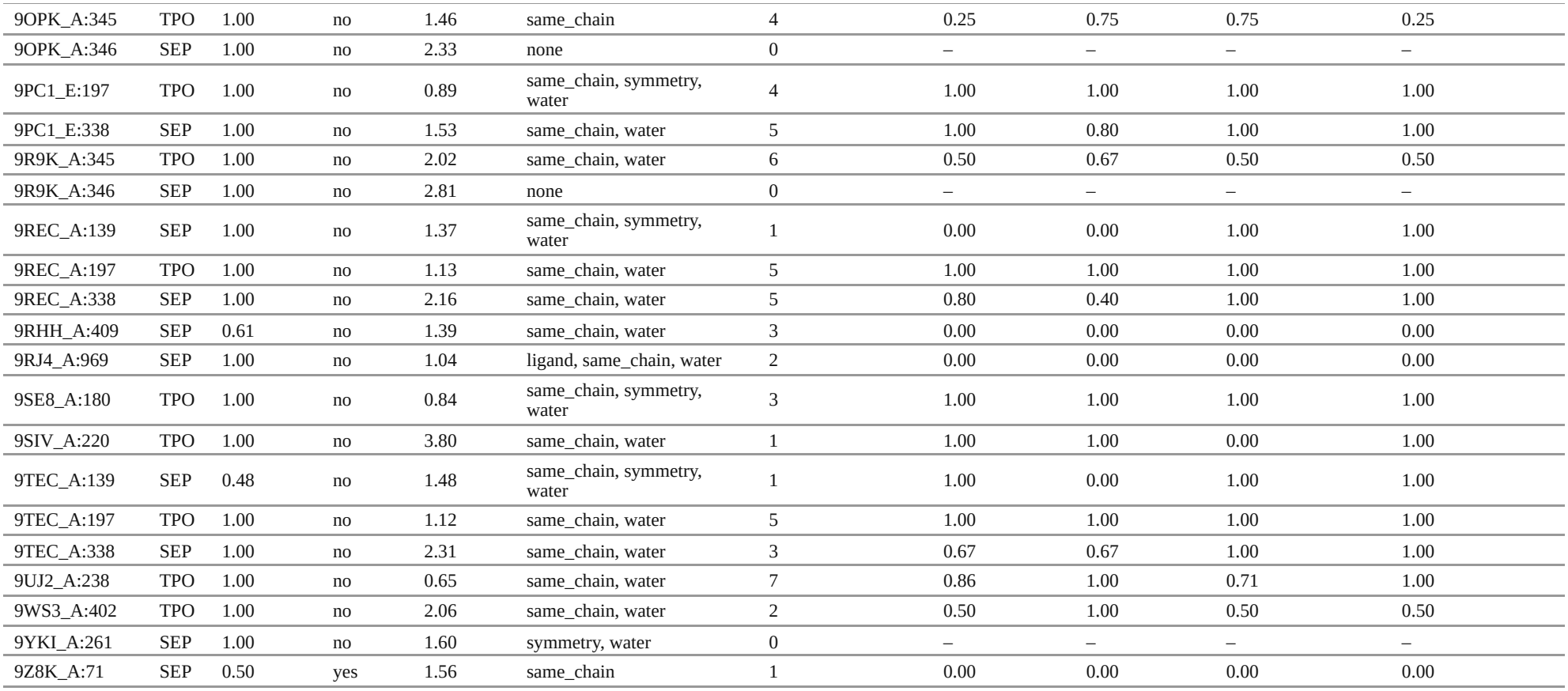
Crystal reference quality and environment per site. Occupancy: lowest over P, O1P, O2P, O3P. Relative B: mean phosphate B-factor over the chain median Cα B-factor. Contacts: classes of N or O atoms within 3.5 Å of a non-bridging oxygen. Same-chain contacts retained: fraction for the top-ranked prediction.

**Table S4.**
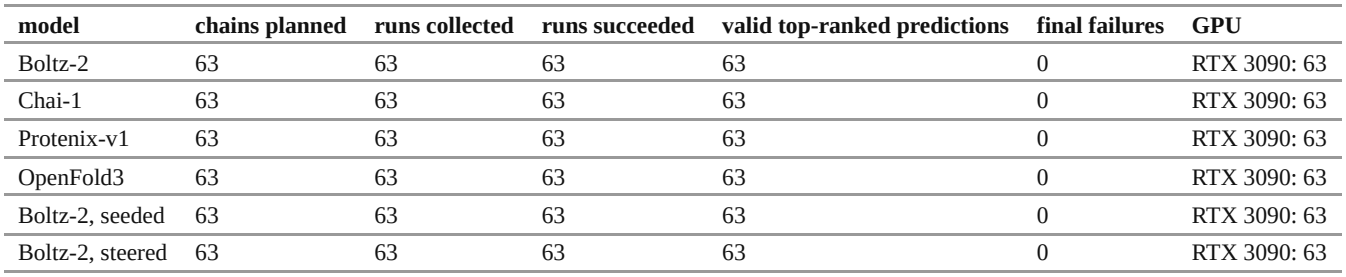
Runs per model. Runs stopped by an infrastructure error before the model started were resubmitted once with identical inputs (20 runs for the four models, 4 for the seeded and steered Boltz-2 runs); a second failure, or any model error, was final.

| **model** | **chains planned** | **runs collected** | **runs succeeded** | **valid top-ranked predictions** | **final failures** | **GPU** |
|---|---|---|---|---|---|---|
| Boltz-2 | 63 | 63 | 63 | 63 | 0 | RTX 3090: 63 |
| Chai-1 | 63 | 63 | 63 | 63 | 0 | RTX 3090: 63 |
| Protenix-v1 | 63 | 63 | 63 | 63 | 0 | RTX 3090: 63 |
| OpenFold3 | 63 | 63 | 63 | 63 | 0 | RTX 3090: 63 |
| Boltz-2, seeded | 63 | 63 | 63 | 63 | 0 | RTX 3090: 63 |
| Boltz-2, steered | 63 | 63 | 63 | 63 | 0 | RTX 3090: 63 |

**Table S5.**
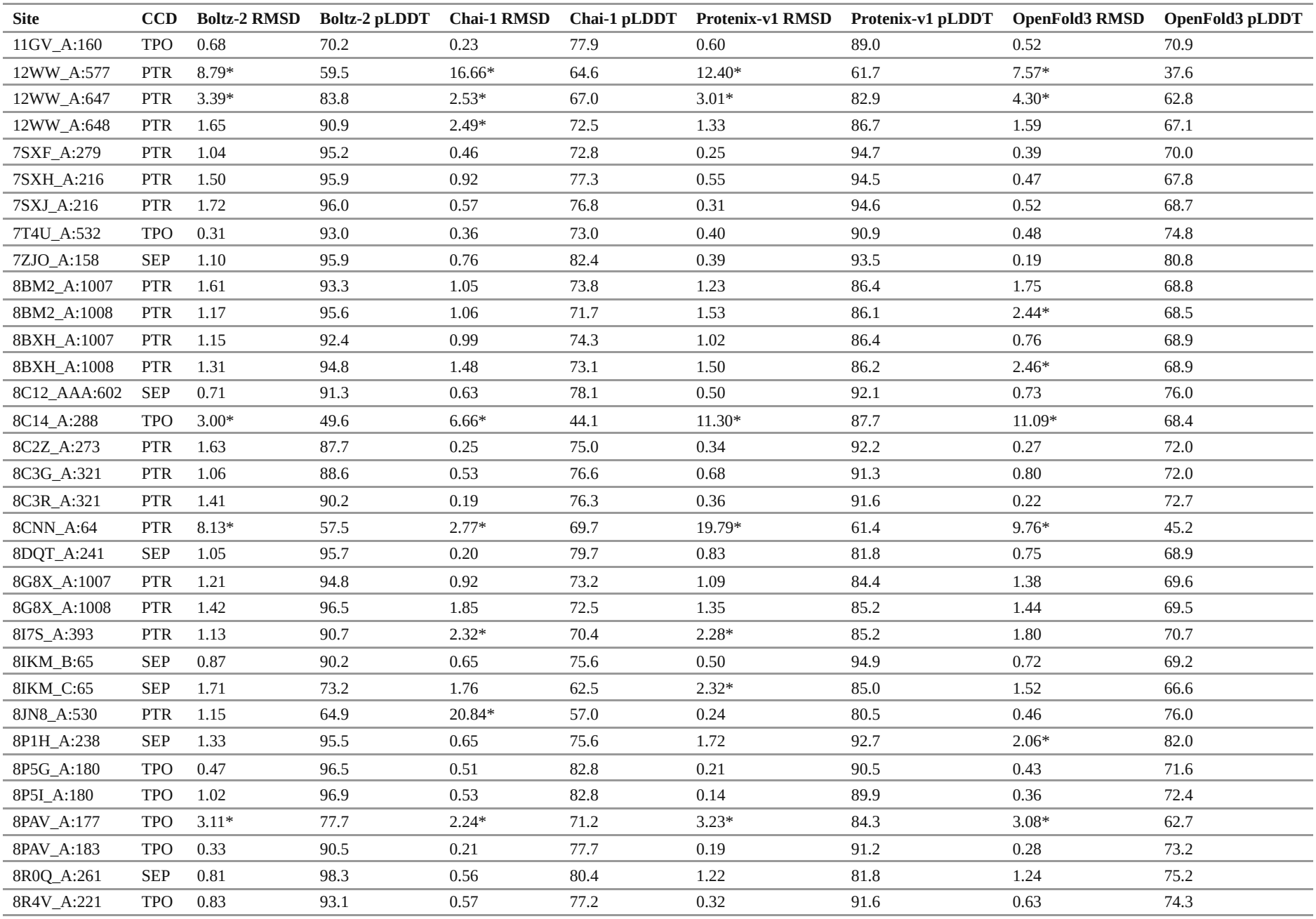
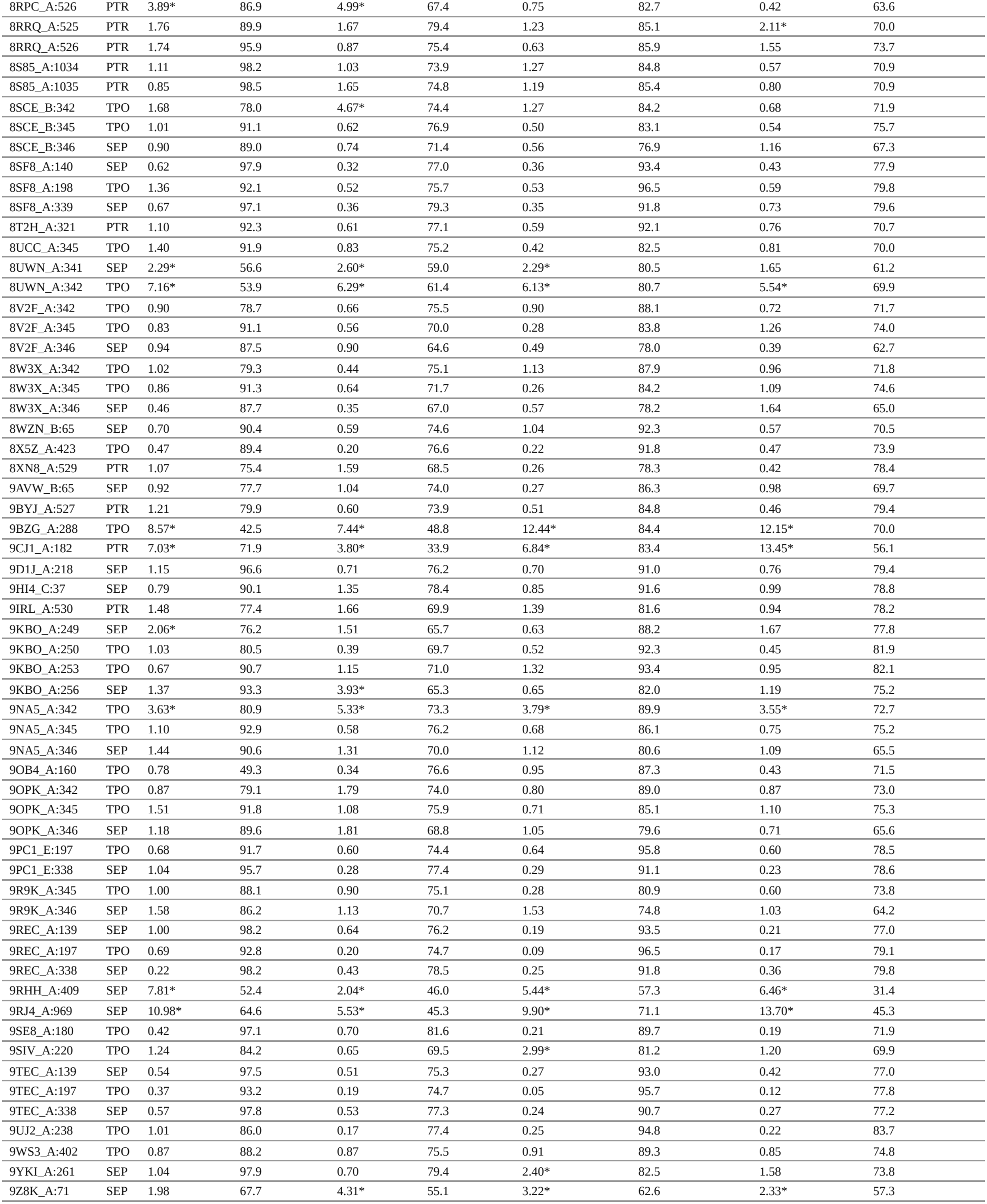
Per-site results of the top-ranked prediction (93 sites) RMSD: phosphate placement RMSD (Å), as defined in Methods; * marks misplacement (> 2 Å). pLDDT: phosphate pLDDT, as defined in Methods. Only sites where all four models have a valid top-ranked prediction are listed.

**Table S6.**
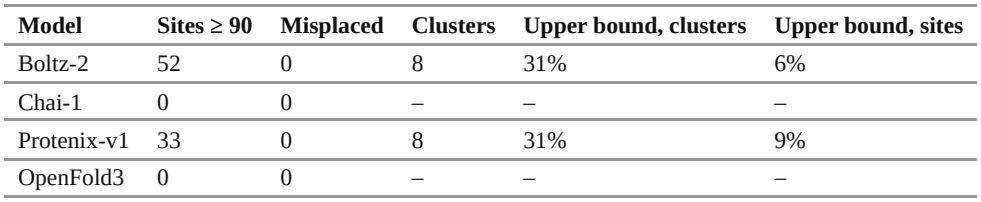
Sites with a mean phosphate pLDDT of 90 or higher (in-sample; exploratory) The cut of 90 was not in the analysis plan. Upper bounds are one-sided 95% bounds for a count of zero, 1 − 0.05^(1/n), with n the number of clusters (probability that a cluster contains a misplaced site) or the number of sites (site-level rate if sites are treated as independent).

**Figure S1.**
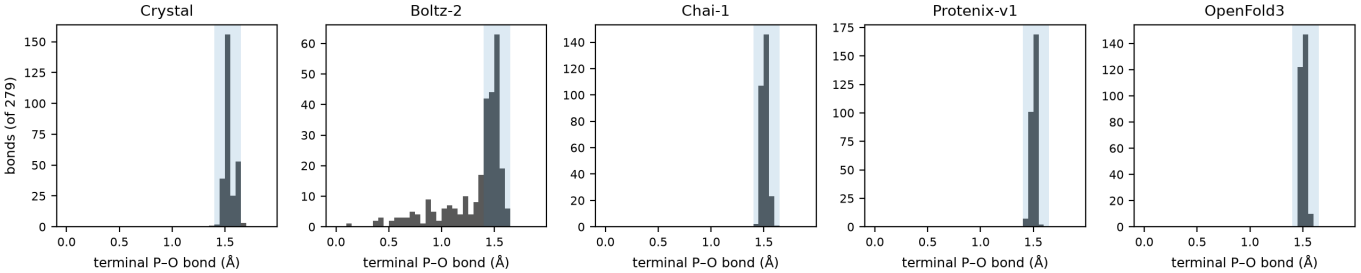
Terminal P–O bond lengths of the crystal and predicted phosphate groups (exploratory) Histograms of the three terminal P–O bond lengths of each of the 93 phosphate groups (279 bonds per panel) in the crystal structures and in the top-ranked prediction of each model, as written in the output files. The shaded band (1.40–1.65 Å) is the range used to call a group distorted (scripts/v2_d3.py, v2_d4.py).

## REFERENCES

1. Burley, S. K.; Bhikadiya, C.; Bi, C.; Bittrich, S.; Chao, H.; Chen, L.; Craig, P. A.; Crichlow, G. V.; Dalenberg, K.; Duarte, J. M.; et al. RCSB Protein Data Bank (RCSB.org): delivery of experimentally-determined PDB structures alongside one million computed structure models of proteins from artificial intelligence/machine learning. Nucleic Acids Res. 2023, 51, D488–D508. DOI: 10.1093/nar/gkac1077.

2. Abramson, J.; Adler, J.; Dunger, J.; Evans, R.; Green, T.; Pritzel, A.; Ronneberger, O.; Willmore, L.; Ballard, A. J.; Bambrick, J.; et al. Accurate structure prediction of biomolecular interactions with AlphaFold 3. Nature 2024, 630, 493–500. DOI: 10.1038/s41586-024-07487-w.

3. Wohlwend, J.; Corso, G.; Passaro, S.; Getz, N.; Reveiz, M.; Leidal, K.; Swiderski, W.; Atkinson, L.; Portnoi, T.; Chinn, I.; et al. Boltz-1: Democratizing Biomolecular Interaction Modeling. bioRxiv 2024. DOI: 10.1101/2024.11.19.624167.

4. Passaro, S.; Corso, G.; Wohlwend, J.; Reveiz, M.; Thaler, S.; Somnath, V. R.; Getz, N.; Portnoi, T.; Roy, J.; Stark, H.; et al. Boltz-2: Towards Accurate and Efficient Binding Affinity Prediction. bioRxiv 2025. DOI: 10.1101/2025.06.14.659707.

5. Chai Discovery; Boitreaud, J.; Dent, J.; McPartlon, M.; Meier, J.; Reis, V.; Rogozhnikov, A.; Wu, K. Chai-1: Decoding the molecular interactions of life. bioRxiv 2024. DOI: 10.1101/2024.10.10.615955.

6. ByteDance AML AI4Science Team; Chen, X.; Zhang, Y.; Lu, C.; Ma, W.; Guan, J.; Gong, C.; Yang, J.; Zhang, H.; Zhang, K.; et al. Protenix - Advancing Structure Prediction Through a Comprehensive AlphaFold3 Reproduction. bioRxiv 2025. DOI: 10.1101/2025.01.08.631967.

7. Protenix Team; Zhang, Y.; Gong, C.; Zhang, H.; Ma, W.; Liu, Z.; Chen, X.; Guan, J.; Wang, L.; Yang, Y.; et al. Protenix-v1: Toward High-Accuracy Open-Source Biomolecular Structure Prediction. bioRxiv 2026. DOI: 10.64898/2026.02.05.703733.

8. The OpenFold3 Team. OpenFold3-preview, version 0.4.0; Zenodo, 2026. DOI: 10.5281/zenodo.19001000.

9. Ramasamy, P.; Zuallaert, J.; Martens, L.; Vranken, W. F. Assessing the relation between protein phosphorylation, AlphaFold3 models, and conformational variability. Protein Sci. 2026, 35, e70376. DOI: 10.1002/pro.70376.

10. Fellinger, C.; Zheng, J. W.; Conibear, A. C.; Heid, E. Data and Code: AlphaFold3 and Chai-1 Frequently Distort Cα for Phosphorylated Residues; Zenodo, 2026. DOI: 10.5281/zenodo.23732345.

11. Medvedev, K. E.; Schaeffer, R. D.; Grishin, N. V. Leveraging AI to explore structural contexts of post-translational modifications in drug binding. J. Cheminf. 2025, 17, 67. DOI: 10.1186/s13321-025-01019-y.

12. Han, Y.; Mei, J.; Li, G.; Dai, E.; Lu, H.; Zhang, C.; Zhang, Y.; Lin, C.; Zeng, C.; Duan, H.; et al. HighRes_Builder: improved access and modeling of noncanonical residues for protein structure prediction. Brief. Bioinform. 2026, 27, bbag272. DOI: 10.1093/bib/bbag272.

13. Buttenschoen, M.; Morris, G. M.; Deane, C. M. PoseBusters: AI-based docking methods fail to generate physically valid poses or generalise to novel sequences. Chem. Sci. 2024, 15, 3130–3139. DOI: 10.1039/d3sc04185a.

14. Fu, J.; Milam, V. T.; McShan, A. C. The MODNAP benchmark set for modeling ribose-based modified nucleic acid and nucleic acid–protein complexes: a case study with AlphaFold 3. Nucleic Acids Res. 2026, 54, gkag999. DOI: 10.1093/nar/gkag999.

15. benf549. Steering potentials not applied to modified residues? GitHub issue 350, jwohlwend/boltz, 2025. https://github.com/jwohlwend/boltz/issues/350 (accessed 2026-11-24).

16. fnachon. Wrong 3D geometry for residue modifications. GitHub issue 518, jwohlwend/boltz, 2025, with a boltz-community comment of 2026-04-26. https://github.com/jwohlwend/boltz/issues/518 (accessed 2026-11-24).

17. Stephenson, H.; Voicu, D.; Novakov, V.; Levy, M.; Marsilio, J.; Kottke, C.; Sarparast, S.; Ebert, M. PolyFold: Homology Filtering Approach Alters Apparent Structure Prediction Model Performances. bioRxiv 2026. DOI: 10.64898/2026.06.16.732304.

18. Mirdita, M.; Schütze, K.; Moriwaki, Y.; Heo, L.; Ovchinnikov, S.; Steinegger, M. ColabFold: making protein folding accessible to all. Nat. Methods 2022, 19, 679–682. DOI: 10.1038/s41592-022-01488-1.

19. Steinegger, M.; Söding, J. MMseqs2 enables sensitive protein sequence searching for the analysis of massive data sets. Nat. Biotechnol. 2017, 35, 1026–1028. DOI: 10.1038/nbt.3988.

20. Wojdyr, M. GEMMI: A library for structural biology. J. Open Source Softw. 2022, 7, 4200. DOI: 10.21105/joss.04200.

21. Harris, C. R.; Millman, K. J.; van der Walt, S. J.; Gommers, R.; Virtanen, P.; Cournapeau, D.; Wieser, E.; Taylor, J.; Berg, S.; Smith, N. J.; et al. Array programming with NumPy. Nature 2020, 585, 357–362. DOI: 10.1038/s41586-020-2649-2.

22. Virtanen, P.; Gommers, R.; Oliphant, T. E.; Haberland, M.; Reddy, T.; Cournapeau, D.; Burovski, E.; Peterson, P.; Weckesser, W.; Bright, J.; et al. SciPy 1.0: fundamental algorithms for scientific computing in Python. Nat. Methods 2020, 17, 261–272. DOI: 10.1038/s41592-019-0686-2.

23. Hunter, J. D. Matplotlib: A 2D Graphics Environment. Comput. Sci. Eng. 2007, 9, 90–95. DOI: 10.1109/MCSE.2007.55.

