## Supporting Information: analysis archive (inputs, per-site results, scripts, top-ranked structures) for "Distorted Phosphate Groups in Boltz-2 Predictions: A Benchmark of Four Co-Folding Models on Kinase-Rich Phosphoprotein Crystal Structures": 9D1J_A.yaml

```
version: 1
sequences:
  - protein:
      id: A
      sequence: MNFKVSQVEKLKWKIKCFENKFLNYRLSTNETAVAETEYGKVKGIKRLTVYDDSYYSFEGIPYAQPPLGELRFKAPQRPTPWDGVRDCCNNKDKSVQVDFITGKTCGSEDCLYLSVYTNNLAPETKRPVLVYIHGGGFVIGENHREYYGPDYFIKKDVVLITIQYRLGVLGFLSLNSEELNVPGNAGLKDQVMALRWIKNNCANFGGNPDNITVFGESAGGASAHYMMLTEQTRGLFHRGILMSGNAVCPWAISQNQHRAYAIAKLNGYKGENNDKDVLEFLMKAKAHDLIKLEDKVLTPEEHVNKVMFAFGPTVEPYQTADCVLPKHPREMVKTAWGNSIPTMMGNTSYEGLLFTPIVKQMPALLKELETCANFVPTELADSERSSAETLELGAKIKKAHVTGETPTNDNFLDLCSHFYFWFPMHRLLQIRFKHTSGTPVYLYRFDFDSEEIINPYRIMRHGRGVKGVSHADELTYLFWNALAKRLPKESREYKTIERMVGIWTQFATTGNPYSNEIDGLENIIWDPIKKSDEVYKCLNISDELKIIDVPEMEKIKQWESLYEKRKDLF
      modifications:
        - position: 218
          ccd: SEP
```
