## Supporting Information: analysis archive (inputs, per-site results, scripts, top-ranked structures) for "Distorted Phosphate Groups in Boltz-2 Predictions: A Benchmark of Four Co-Folding Models on Kinase-Rich Phosphoprotein Crystal Structures": CLAIMS.md

# CLAIMS for paper/v2/MANUSCRIPT.md (COMPLETE)

Every number inserted into the manuscript, with its source. `numbers.json:` keys are results; other sources are method parameters, dates or literature facts.

| value | source |
|---|---|
| 63 | numbers.json:n_paired_chains |
| 93 | numbers.json:n_paired_sites |
| 896 | d3_numbers.json:flow/protein_entities |
| 605 | d3_numbers.json:flow/entities_50_600 |
| 210 | d3_numbers.json:flow/unique_seqs_50_600 |
| 120 | d3_numbers.json:flow/selected_seqs |
| 2.09 | d3_numbers.json:flow/selected_max_res |
| 3 | d4_numbers.json:flow/n_seq_at_2_09 |
| 2 | d4_numbers.json:flow/n_seq_at_2_09_selected |
| 1 | d4_numbers.json:flow/n_seq_at_2_09_not_selected |
| 90 | d3_numbers.json:flow/not_selected_seqs |
| 109 | d4_numbers.json:flow/selected_entries |
| 44 | d4_numbers.json:flow/lost_site_chain_short |
| 1 | d4_numbers.json:flow/lost_site_chain_long |
| 1 | d4_numbers.json:flow/lost_other |
| 111 | d3_numbers.json:flow/chains_with_site |
| 63 | d3_numbers.json:flow/entries_with_site |
| 66 | numbers.json:paired/*/n_misplaced (sum over models) |
| 0 | numbers.json:paired/*/n_mis_plddt_ge90 (sum over models) |
| 0.73 | robust_numbers.json:within_cluster/*/stratified_auroc (min) |
| 0.89 | robust_numbers.json:within_cluster/*/stratified_auroc (max) |
| 0.80 | robust_numbers.json:samples/*/auroc_low (min) |
| 0.94 | robust_numbers.json:samples/*/auroc_low (max) |
| 0.82 | robust_numbers.json:samples/*/auroc_all (min) |
| 0.92 | robust_numbers.json:samples/*/auroc_all (max) |
| 31% | robust_numbers.json:models/*/hi90_upper_cluster |
| 8 | robust_numbers.json:models/*/hi90_clusters |
| 52 | numbers.json:paired/boltz/n_plddt_ge90 |
| 33 | numbers.json:paired/protenix/n_plddt_ge90 |
| 15% | numbers.json:paired/boltz/frac_misplaced |
| 14 | numbers.json:paired/boltz/n_misplaced |
| 93 | numbers.json:paired/boltz/n_sites |
| 95% cluster CI 11%–36% | robust_numbers.json:models/boltz/rate_ci_cluster |
| 20% | numbers.json:paired/chai/frac_misplaced |
| 19 | numbers.json:paired/chai/n_misplaced |
| 93 | numbers.json:paired/chai/n_sites |
| 95% cluster CI 13%–36% | robust_numbers.json:models/chai/rate_ci_cluster |
| 18% | numbers.json:paired/protenix/frac_misplaced |
| 17 | numbers.json:paired/protenix/n_misplaced |
| 93 | numbers.json:paired/protenix/n_sites |
| 95% cluster CI 13%–45% | robust_numbers.json:models/protenix/rate_ci_cluster |
| 17% | numbers.json:paired/openfold_3/frac_misplaced |
| 16 | numbers.json:paired/openfold_3/n_misplaced |
| 93 | numbers.json:paired/openfold_3/n_sites |
| 95% cluster CI 12%–29% | robust_numbers.json:models/openfold_3/rate_ci_cluster |
| 0.94 | numbers.json:paired/boltz/auroc_plddt_misplaced |
| 95% CI 0.88–0.98 | numbers.json:paired/boltz/auroc_ci |
| 0.92 | numbers.json:paired/chai/auroc_plddt_misplaced |
| 95% CI 0.86–0.98 | numbers.json:paired/chai/auroc_ci |
| 0.82 | numbers.json:paired/protenix/auroc_plddt_misplaced |
| 95% CI 0.70–0.92 | numbers.json:paired/protenix/auroc_ci |
| 0.83 | numbers.json:paired/openfold_3/auroc_plddt_misplaced |
| 95% CI 0.67–0.94 | numbers.json:paired/openfold_3/auroc_ci |
| 0.125 | numbers.json:pairwise/*/sign_test_p (min) |
| 0.125 | numbers.json:pairwise/*/sign_test_p (min, 3 s.f.) |
| 0 | numbers.json:paired/chai/n_plddt_ge90 |
| 0 | numbers.json:paired/openfold_3/n_plddt_ge90 |
| 95% cluster-bootstrap CI 0.70–1.00 | robust_numbers.json:models/protenix/auroc_ci_cluster |
| 0.87–1.00 | robust_numbers.json:models/boltz/auroc_ci_cluster |
| 2,560 | d2_numbers.json:n_unmod |
| 0.83 | d2_numbers.json:control/*/unmod_auroc (min) |
| 0.86 | d2_numbers.json:control/*/unmod_auroc (max) |
| 63 | numbers.json:n_chains_planned |
| 93 | numbers.json:n_sites_planned |
| 13 | robust_numbers.json:n_clusters |
| 52 | robust_numbers.json:n_kinase_chains |
| 2.0 | numbers.json:mis_threshold_A |
| 25% | robust_numbers.json:models/openfold_3/rate_cluster_weighted |
| 41% | robust_numbers.json:models/protenix/rate_cluster_weighted |
| 60 | d3_numbers.json:geometry/boltz/n_groups_any_out |
| 93 | d3_numbers.json:geometry/boltz/n_groups |
| 2 | d3_numbers.json:geometry/*/n_groups_any_out (max, non-Boltz) |
| 54 | numbers.json:homology_bins/2023-06-01/all_chains_planned/gt90 |
| 49 | robust_numbers.json:cluster_sizes_chains_sites (two largest, chains) |
| 7 | numbers.json:pairwise/*/n_discordant (min) |
| 11 | numbers.json:pairwise/*/n_discordant (max) |
| 0.9 | homology bin edge, scripts/v2_analyze.py HOM_BINS |
| 16 November 2026 | v1.4 Introduction (RCSB count date) |
| 4,260 | v1.4 Introduction, RCSB search on 16 November 2026 (ref 1) |
| 13 November 2026 | v1.4 Data Sources (download date) |
| 504 | v1.4 Dataset Construction (entries returned by the PDB query) |
| 2.5 | v1.4 inclusion criterion (resolution, Å) |
| 50–600 | v1.4 inclusion criterion (sequence length) |
| 111 | v1.4 dataset size (chains) |
| 186 | v1.4 dataset size (sites) |
| 110 | data/v2/cases_all110.json |
| 47 | data/v2/dedup.json |
| 1 | robust_numbers.json:dedup/n_groups_diff_mods |
| 26 | robust_numbers.json:dedup/n_groups_multi |
| 45 | robust_numbers.json:n_distinct_uniprot |
| 312 | numbers.json:seq_len_median |
| 570 | numbers.json:seq_len_max |
| boltz2_yaml | numbers.json:frozen/boltz/tool |
| 783dafba | numbers.json:frozen/boltz/commit |
| boltz 2.2.1, torch 2.4.0 | numbers.json:frozen/boltz/packages |
| chai_lab_fasta | numbers.json:frozen/chai/tool |
| 42af984e | numbers.json:frozen/chai/commit |
| chai_lab 0.6.1, torch 2.7.1+cu128 | numbers.json:frozen/chai/packages |
| protenix | numbers.json:frozen/protenix/tool |
| d7b8e5f5 | numbers.json:frozen/protenix/commit |
| protenix 2.0.0, torch 2.7.1+cu126, bf16 on 3090 | numbers.json:frozen/protenix/packages |
| openfold_3 | numbers.json:frozen/openfold_3/tool |
| 4425809d | numbers.json:frozen/openfold_3/commit |
| openfold3 0.4.2, torch 2.10.0 | numbers.json:frozen/openfold_3/packages |
| 5 | RERUN_PLAN.md fixed design |
| 1 | RERUN_PLAN.md fixed design (seeds) |
| 3 | boltz2_yaml.v2.nf recycling_steps |
| 200 | boltz2_yaml.v2.nf sampling_steps |
| 3 | chai_lab_fasta.v2.nf num_trunk_recycles |
| 200 | chai_lab_fasta.v2.nf num_diffn_timesteps |
| 42 | chai_lab_fasta.v2.nf seed |
| 10 | protenix.v2.nf cycle |
| 200 | protenix.v2.nf step |
| 101 | protenix.v2.nf seeds |
| 0–1 | pLDDT scale (v1.4 Methods) |
| 0–100 | pLDDT scale (v1.4 Methods) |
| 0.5 | homology score definition (v1.4 Methods) |
| 0.3 | homology bin edge, HOM_BINS |
| 30 September 2021 | OpenFold3 training cutoff (v1.4 Methods, ref 8) |
| 12 January 2021 | Chai-1 training cutoff (v1.4 Methods line 53, ref 5) |
| 17 | robust_numbers.json:environment/n_no_intra |
| 93 | robust_numbers.json:n_sites |
| 5 | robust_numbers.json:env_pairs_min |
| 19 | robust_numbers.json:env_pairs_median |
| 1.40–1.65 | distortion range, terminal P-O (scripts/v2_d3.py) |
| 1.50–1.75 | distortion range, ester P-O (scripts/v2_d3.py) |
| 95–125 | distortion range, O-P-O angle (scripts/v2_d3.py) |
| 1.0 | backbone-error stratum edge (scripts/v2_d3.py) |
| 8 | superposition radius, sensitivity (scripts/v2_d2.py) |
| 16 | superposition radius, sensitivity (scripts/v2_d2.py) |
| 3.0 | metal-ion contact radius (scripts/v2_robust.py) |
| 2 | relative B threshold (scripts/v2_robust.py) |
| 12 | superposition radius (scripts/score.py) |
| 3.5 | contact radius (scripts/score.py) |
| 7 | d2_numbers.json:sign_test_mdd/boltz_vs_chai/n_discordant |
| 11 | d2_numbers.json:sign_test_mdd/chai_vs_openfold_3/n_discordant |
| 7 to 0 | d2_numbers.json:sign_test_mdd/boltz_vs_chai/min_split_for_p05 |
| 10 to 1 | d2_numbers.json:sign_test_mdd/chai_vs_openfold_3/min_split_for_p05 |
| 28 | robust_numbers.json:cluster_sizes_chains_sites/0/0 |
| 21 | robust_numbers.json:cluster_sizes_chains_sites/1/0 |
| 10,000 | numbers.json:bootstrap_resamples |
| 10,000 | extras_numbers.json:n_boot |
| 2 | extras_numbers.json:models/boltz/n_boot_auroc_undefined |
| 2 | extras_numbers.json:models/chai/n_boot_auroc_undefined |
| 0 | extras_numbers.json:models/protenix/n_boot_auroc_undefined |
| 1 | extras_numbers.json:models/openfold_3/n_boot_auroc_undefined |
| 46 | d2_numbers.json:holm/n_tests |
| 0.77 | d2_numbers.json:holm/min_adjusted |
| 2.5.4 | numpy.__version__ in .venv |
| 1.18.1 | scipy.__version__ in .venv |
| 3.11.2 | matplotlib.__version__ in .venv |
| 4 | 3.14.4 Python patch |
| 95% | CI level |
| six | number of model pairs |
| 63 | numbers.json:n_runs_collected/boltz |
| 63 | numbers.json:n_runs_succeeded/boltz |
| 63 | numbers.json:n_top_valid/boltz |
| 0 | numbers.json:n_final_failures/boltz |
| 63 | numbers.json:gpu_by_model/boltz/NVIDIA GeForce RTX 3090 |
| 63 | numbers.json:n_runs_collected/chai |
| 63 | numbers.json:n_runs_succeeded/chai |
| 63 | numbers.json:n_top_valid/chai |
| 0 | numbers.json:n_final_failures/chai |
| 63 | numbers.json:gpu_by_model/chai/NVIDIA GeForce RTX 3090 |
| 63 | numbers.json:n_runs_collected/protenix |
| 63 | numbers.json:n_runs_succeeded/protenix |
| 63 | numbers.json:n_top_valid/protenix |
| 0 | numbers.json:n_final_failures/protenix |
| 63 | numbers.json:gpu_by_model/protenix/NVIDIA GeForce RTX 3090 |
| 63 | numbers.json:n_runs_collected/openfold_3 |
| 63 | numbers.json:n_runs_succeeded/openfold_3 |
| 63 | numbers.json:n_top_valid/openfold_3 |
| 0 | numbers.json:n_final_failures/openfold_3 |
| 63 | numbers.json:gpu_by_model/openfold_3/NVIDIA GeForce RTX 3090 |
| 20 | failures.json (retried, succeeded) |
| 20 | failures.json (resubmitted once, then succeeded) |
| 252 | numbers.json:n_runs_planned |
| 31 | numbers.json:paired_by_comp/SEP |
| 34 | numbers.json:paired_by_comp/TPO |
| 28 | numbers.json:paired_by_comp/PTR |
| 59 | numbers.json:paired/boltz/n_gt1A |
| 1.10 | numbers.json:paired/boltz/median_place_rmsd |
| 95% CI 0.90–1.33 | robust_numbers.json:models/boltz/median_rmsd_ci_cluster |
| 0.61 | numbers.json:paired/boltz/median_p_dev |
| 67% | robust_numbers.json:models/boltz/strict_contacts_median |
| 95% CI 50%–80% | robust_numbers.json:models/boltz/strict_contacts_ci_cluster |
| 90.6 | numbers.json:paired/boltz/median_plddt |
| 95% CI 0.87–1.00 | robust_numbers.json:models/boltz/auroc_ci_cluster |
| 38 | numbers.json:paired/chai/n_gt1A |
| 0.76 | numbers.json:paired/chai/median_place_rmsd |
| 95% CI 0.53–1.35 | robust_numbers.json:models/chai/median_rmsd_ci_cluster |
| 0.55 | numbers.json:paired/chai/median_p_dev |
| 71% | robust_numbers.json:models/chai/strict_contacts_median |
| 95% CI 50%–100% | robust_numbers.json:models/chai/strict_contacts_ci_cluster |
| 74.4 | numbers.json:paired/chai/median_plddt |
| 95% CI 0.84–1.00 | robust_numbers.json:models/chai/auroc_ci_cluster |
| 37 | numbers.json:paired/protenix/n_gt1A |
| 0.68 | numbers.json:paired/protenix/median_place_rmsd |
| 95% CI 0.36–1.67 | robust_numbers.json:models/protenix/median_rmsd_ci_cluster |
| 0.52 | numbers.json:paired/protenix/median_p_dev |
| 85% | robust_numbers.json:models/protenix/strict_contacts_median |
| 95% CI 50%–100% | robust_numbers.json:models/protenix/strict_contacts_ci_cluster |
| 86.4 | numbers.json:paired/protenix/median_plddt |
| 95% CI 0.70–1.00 | robust_numbers.json:models/protenix/auroc_ci_cluster |
| 36 | numbers.json:paired/openfold_3/n_gt1A |
| 0.76 | numbers.json:paired/openfold_3/median_place_rmsd |
| 95% CI 0.58–1.20 | robust_numbers.json:models/openfold_3/median_rmsd_ci_cluster |
| 0.52 | numbers.json:paired/openfold_3/median_p_dev |
| 75% | robust_numbers.json:models/openfold_3/strict_contacts_median |
| 95% CI 50%–100% | robust_numbers.json:models/openfold_3/strict_contacts_ci_cluster |
| 71.9 | numbers.json:paired/openfold_3/median_plddt |
| 95% CI 0.57–0.97 | robust_numbers.json:models/openfold_3/auroc_ci_cluster |
| 11 | numbers.json:n_sites_all4_misplaced |
| 27 | numbers.json:n_sites_any_misplaced |
| 76 | robust_numbers.json:models/boltz/n_sites_with_intra_contacts |
| 1 | secondary error threshold, Å (v1.4 Methods) |
| 67% | robust_numbers.json:models/*/strict_contacts_median (min) |
| 85% | robust_numbers.json:models/*/strict_contacts_median (max) |
| 93 | numbers.json:pairwise/boltz_vs_chai/n_sites |
| 13 | numbers.json:pairwise/boltz_vs_chai/both_misplaced |
| 1 | numbers.json:pairwise/boltz_vs_chai/only_a_misplaced |
| 6 | numbers.json:pairwise/boltz_vs_chai/only_b_misplaced |
| 0.125 | numbers.json:pairwise/boltz_vs_chai/sign_test_p |
| 26 | numbers.json:pairwise/boltz_vs_chai/n_a_lower_rmsd |
| 93 | numbers.json:pairwise/boltz_vs_protenix/n_sites |
| 12 | numbers.json:pairwise/boltz_vs_protenix/both_misplaced |
| 2 | numbers.json:pairwise/boltz_vs_protenix/only_a_misplaced |
| 5 | numbers.json:pairwise/boltz_vs_protenix/only_b_misplaced |
| 0.453 | numbers.json:pairwise/boltz_vs_protenix/sign_test_p |
| 26 | numbers.json:pairwise/boltz_vs_protenix/n_a_lower_rmsd |
| 93 | numbers.json:pairwise/boltz_vs_openfold_3/n_sites |
| 11 | numbers.json:pairwise/boltz_vs_openfold_3/both_misplaced |
| 3 | numbers.json:pairwise/boltz_vs_openfold_3/only_a_misplaced |
| 5 | numbers.json:pairwise/boltz_vs_openfold_3/only_b_misplaced |
| 0.727 | numbers.json:pairwise/boltz_vs_openfold_3/sign_test_p |
| 28 | numbers.json:pairwise/boltz_vs_openfold_3/n_a_lower_rmsd |
| 93 | numbers.json:pairwise/chai_vs_protenix/n_sites |
| 14 | numbers.json:pairwise/chai_vs_protenix/both_misplaced |
| 5 | numbers.json:pairwise/chai_vs_protenix/only_a_misplaced |
| 3 | numbers.json:pairwise/chai_vs_protenix/only_b_misplaced |
| 0.727 | numbers.json:pairwise/chai_vs_protenix/sign_test_p |
| 41 | numbers.json:pairwise/chai_vs_protenix/n_a_lower_rmsd |
| 93 | numbers.json:pairwise/chai_vs_openfold_3/n_sites |
| 12 | numbers.json:pairwise/chai_vs_openfold_3/both_misplaced |
| 7 | numbers.json:pairwise/chai_vs_openfold_3/only_a_misplaced |
| 4 | numbers.json:pairwise/chai_vs_openfold_3/only_b_misplaced |
| 0.549 | numbers.json:pairwise/chai_vs_openfold_3/sign_test_p |
| 46 | numbers.json:pairwise/chai_vs_openfold_3/n_a_lower_rmsd |
| 93 | numbers.json:pairwise/protenix_vs_openfold_3/n_sites |
| 12 | numbers.json:pairwise/protenix_vs_openfold_3/both_misplaced |
| 5 | numbers.json:pairwise/protenix_vs_openfold_3/only_a_misplaced |
| 4 | numbers.json:pairwise/protenix_vs_openfold_3/only_b_misplaced |
| 1 | numbers.json:pairwise/protenix_vs_openfold_3/sign_test_p |
| 52 | numbers.json:pairwise/protenix_vs_openfold_3/n_a_lower_rmsd |
| 36 | numbers.json:paired/*/n_gt1A (min, non-Boltz) |
| 38 | numbers.json:paired/*/n_gt1A (max, non-Boltz) |
| 0.68 | numbers.json:paired/*/median_place_rmsd (min, non-Boltz) |
| 0.76 | numbers.json:paired/*/median_place_rmsd (max, non-Boltz) |
| 95% cluster CI 0.87–1.00 | robust_numbers.json:models/boltz/auroc_ci_cluster |
| 95% cluster CI 0.84–1.00 | robust_numbers.json:models/chai/auroc_ci_cluster |
| 95% cluster CI 0.70–1.00 | robust_numbers.json:models/protenix/auroc_ci_cluster |
| 95% cluster CI 0.57–0.97 | robust_numbers.json:models/openfold_3/auroc_ci_cluster |
| 90 | pLDDT threshold for the high-confidence count |
| 0.89 | robust_numbers.json:within_cluster/boltz/stratified_auroc |
| 0.85 to 1.00 | robust_numbers.json:within_cluster/boltz/stratified_auroc_ci_cluster |
| 0.88 | robust_numbers.json:within_cluster/chai/stratified_auroc |
| 0.84 to 1.00 | robust_numbers.json:within_cluster/chai/stratified_auroc_ci_cluster |
| 0.73 | robust_numbers.json:within_cluster/protenix/stratified_auroc |
| 0.65 to 0.97 | robust_numbers.json:within_cluster/protenix/stratified_auroc_ci_cluster |
| 0.85 | robust_numbers.json:within_cluster/openfold_3/stratified_auroc |
| 0.25 to 0.99 | robust_numbers.json:within_cluster/openfold_3/stratified_auroc_ci_cluster |
| 2 | robust_numbers.json:within_cluster/*/n_clusters_informative (min) |
| 4 | robust_numbers.json:within_cluster/*/n_clusters_informative (max) |
| 0.65 | robust_numbers.json:within_cluster/*/auroc_cluster1,2 (min) |
| 1.00 | robust_numbers.json:within_cluster/*/auroc_cluster1,2 (max) |
| -0.71 | robust_numbers.json:within_cluster/boltz/cluster_rho_plddt_rate |
| -0.66 | robust_numbers.json:within_cluster/chai/cluster_rho_plddt_rate |
| -0.88 | robust_numbers.json:within_cluster/protenix/cluster_rho_plddt_rate |
| -0.52 | robust_numbers.json:within_cluster/openfold_3/cluster_rho_plddt_rate |
| 93 | numbers.json:spread/boltz/n_sites |
| 0.69 | numbers.json:spread/boltz/median_range_A |
| 21 | numbers.json:spread/boltz/n_any_sample_misplaced |
| 7 | numbers.json:spread/boltz/n_top_ok_but_other_sample_misplaced |
| 93 | numbers.json:spread/chai/n_sites |
| 0.44 | numbers.json:spread/chai/median_range_A |
| 27 | numbers.json:spread/chai/n_any_sample_misplaced |
| 8 | numbers.json:spread/chai/n_top_ok_but_other_sample_misplaced |
| 93 | numbers.json:spread/protenix/n_sites |
| 0.17 | numbers.json:spread/protenix/median_range_A |
| 22 | numbers.json:spread/protenix/n_any_sample_misplaced |
| 5 | numbers.json:spread/protenix/n_top_ok_but_other_sample_misplaced |
| 93 | numbers.json:spread/openfold_3/n_sites |
| 0.55 | numbers.json:spread/openfold_3/median_range_A |
| 20 | numbers.json:spread/openfold_3/n_any_sample_misplaced |
| 4 | numbers.json:spread/openfold_3/n_top_ok_but_other_sample_misplaced |
| 465 | robust_numbers.json:samples/boltz/n_all |
| 0.87 | robust_numbers.json:samples/boltz/auroc_low |
| 95% cluster CI 0.71–1.00 | robust_numbers.json:samples/boltz/auroc_low_ci_cluster |
| 0.94 | robust_numbers.json:samples/chai/auroc_low |
| 95% cluster CI 0.87–1.00 | robust_numbers.json:samples/chai/auroc_low_ci_cluster |
| 0.80 | robust_numbers.json:samples/protenix/auroc_low |
| 95% cluster CI 0.67–1.00 | robust_numbers.json:samples/protenix/auroc_low_ci_cluster |
| 0.92 | robust_numbers.json:samples/openfold_3/auroc_low |
| 95% cluster CI 0.84–1.00 | robust_numbers.json:samples/openfold_3/auroc_low_ci_cluster |
| 1 | numbers.json:homology_bins/2023-06-01/all_chains_planned/le30 |
| 1 | numbers.json:homology_bins/2023-06-01/le30/n_chains |
| 4 | numbers.json:homology_bins/2023-06-01/le30/n_sites |
| 1 | numbers.json:homology_bins/2023-06-01/le30/boltz/n_misplaced |
| 1 | numbers.json:homology_bins/2023-06-01/le30/chai/n_misplaced |
| 0 | numbers.json:homology_bins/2023-06-01/le30/protenix/n_misplaced |
| 0 | numbers.json:homology_bins/2023-06-01/le30/openfold_3/n_misplaced |
| 8 | numbers.json:homology_bins/2023-06-01/all_chains_planned/30to90 |
| 8 | numbers.json:homology_bins/2023-06-01/30to90/n_chains |
| 8 | numbers.json:homology_bins/2023-06-01/30to90/n_sites |
| 2 | numbers.json:homology_bins/2023-06-01/30to90/boltz/n_misplaced |
| 3 | numbers.json:homology_bins/2023-06-01/30to90/chai/n_misplaced |
| 2 | numbers.json:homology_bins/2023-06-01/30to90/protenix/n_misplaced |
| 2 | numbers.json:homology_bins/2023-06-01/30to90/openfold_3/n_misplaced |
| 54 | numbers.json:homology_bins/2023-06-01/gt90/n_chains |
| 81 | numbers.json:homology_bins/2023-06-01/gt90/n_sites |
| 11 | numbers.json:homology_bins/2023-06-01/gt90/boltz/n_misplaced |
| 15 | numbers.json:homology_bins/2023-06-01/gt90/chai/n_misplaced |
| 15 | numbers.json:homology_bins/2023-06-01/gt90/protenix/n_misplaced |
| 14 | numbers.json:homology_bins/2023-06-01/gt90/openfold_3/n_misplaced |
| 1 | numbers.json:homology_bins/2021-09-30/all_chains_planned/le30 |
| 1 | numbers.json:homology_bins/2021-09-30/le30/n_chains |
| 4 | numbers.json:homology_bins/2021-09-30/le30/n_sites |
| 1 | numbers.json:homology_bins/2021-09-30/le30/boltz/n_misplaced |
| 1 | numbers.json:homology_bins/2021-09-30/le30/chai/n_misplaced |
| 0 | numbers.json:homology_bins/2021-09-30/le30/protenix/n_misplaced |
| 0 | numbers.json:homology_bins/2021-09-30/le30/openfold_3/n_misplaced |
| 8 | numbers.json:homology_bins/2021-09-30/all_chains_planned/30to90 |
| 8 | numbers.json:homology_bins/2021-09-30/30to90/n_chains |
| 8 | numbers.json:homology_bins/2021-09-30/30to90/n_sites |
| 2 | numbers.json:homology_bins/2021-09-30/30to90/boltz/n_misplaced |
| 3 | numbers.json:homology_bins/2021-09-30/30to90/chai/n_misplaced |
| 2 | numbers.json:homology_bins/2021-09-30/30to90/protenix/n_misplaced |
| 2 | numbers.json:homology_bins/2021-09-30/30to90/openfold_3/n_misplaced |
| 54 | numbers.json:homology_bins/2021-09-30/all_chains_planned/gt90 |
| 54 | numbers.json:homology_bins/2021-09-30/gt90/n_chains |
| 81 | numbers.json:homology_bins/2021-09-30/gt90/n_sites |
| 11 | numbers.json:homology_bins/2021-09-30/gt90/boltz/n_misplaced |
| 15 | numbers.json:homology_bins/2021-09-30/gt90/chai/n_misplaced |
| 15 | numbers.json:homology_bins/2021-09-30/gt90/protenix/n_misplaced |
| 14 | numbers.json:homology_bins/2021-09-30/gt90/openfold_3/n_misplaced |
| 78 | numbers.json:seen_phospho/2023-06-01/n_seen |
| 77 | numbers.json:seen_phospho/2021-09-30/n_seen |
| 76 | homology_phospho_numbers.json:models/chai/groups/phospho_homologue_found/n_sites |
| 10 | homology_phospho_numbers.json:models/boltz/groups/phospho_homologue_found/n_misplaced |
| 78 | homology_phospho_numbers.json:models/boltz/groups/phospho_homologue_found/n_sites |
| 12.8% | homology_phospho_numbers.json:models/boltz/groups/phospho_homologue_found/rate |
| 4 | homology_phospho_numbers.json:models/boltz/groups/none_identified/n_misplaced |
| 15 | homology_phospho_numbers.json:models/boltz/groups/none_identified/n_sites |
| 26.7% | homology_phospho_numbers.json:models/boltz/groups/none_identified/rate |
| 14 | homology_phospho_numbers.json:models/chai/groups/phospho_homologue_found/n_misplaced |
| 18.4% | homology_phospho_numbers.json:models/chai/groups/phospho_homologue_found/rate |
| 5 | homology_phospho_numbers.json:models/chai/groups/none_identified/n_misplaced |
| 17 | homology_phospho_numbers.json:models/chai/groups/none_identified/n_sites |
| 29.4% | homology_phospho_numbers.json:models/chai/groups/none_identified/rate |
| 14 | homology_phospho_numbers.json:models/protenix/groups/phospho_homologue_found/n_misplaced |
| 77 | homology_phospho_numbers.json:models/protenix/groups/phospho_homologue_found/n_sites |
| 18.2% | homology_phospho_numbers.json:models/protenix/groups/phospho_homologue_found/rate |
| 3 | homology_phospho_numbers.json:models/protenix/groups/none_identified/n_misplaced |
| 16 | homology_phospho_numbers.json:models/protenix/groups/none_identified/n_sites |
| 18.8% | homology_phospho_numbers.json:models/protenix/groups/none_identified/rate |
| 12 | homology_phospho_numbers.json:models/openfold_3/groups/phospho_homologue_found/n_misplaced |
| 77 | homology_phospho_numbers.json:models/openfold_3/groups/phospho_homologue_found/n_sites |
| 15.6% | homology_phospho_numbers.json:models/openfold_3/groups/phospho_homologue_found/rate |
| 4 | homology_phospho_numbers.json:models/openfold_3/groups/none_identified/n_misplaced |
| 16 | homology_phospho_numbers.json:models/openfold_3/groups/none_identified/n_sites |
| 25.0% | homology_phospho_numbers.json:models/openfold_3/groups/none_identified/rate |
| 0.94 | robust_numbers.json:baseline_cluster/boltz/auroc/phos |
| 0.94 | robust_numbers.json:baseline_cluster/boltz/auroc/ca |
| 0.94 | robust_numbers.json:baseline_cluster/boltz/auroc/bb |
| 0.86 | robust_numbers.json:baseline_cluster/boltz/auroc/env |
| 0.76 | robust_numbers.json:baseline_cluster/boltz/auroc/chain |
| +0.00 | robust_numbers.json:baseline_cluster/boltz/diff/ca |
| 95% CI 0.00–0.00 | robust_numbers.json:baseline_cluster/boltz/diff_ci_cluster/ca |
| +0.00 | robust_numbers.json:baseline_cluster/boltz/diff/bb |
| 95% CI 0.00–0.00 | robust_numbers.json:baseline_cluster/boltz/diff_ci_cluster/bb |
| +0.08 | robust_numbers.json:baseline_cluster/boltz/diff/env |
| 95% CI 0.00–0.17 | robust_numbers.json:baseline_cluster/boltz/diff_ci_cluster/env |
| +0.18 | robust_numbers.json:baseline_cluster/boltz/diff/chain |
| 95% CI 0.07–0.42 | robust_numbers.json:baseline_cluster/boltz/diff_ci_cluster/chain |
| 5 | baseline_numbers.json:models/boltz/n_mis_env_rmsd_gt2 |
| 14 | baseline_numbers.json:models/boltz/n_mis |
| 0.92 | robust_numbers.json:baseline_cluster/chai/auroc/phos |
| 0.88 | robust_numbers.json:baseline_cluster/chai/auroc/ca |
| 0.88 | robust_numbers.json:baseline_cluster/chai/auroc/bb |
| 0.86 | robust_numbers.json:baseline_cluster/chai/auroc/env |
| 0.74 | robust_numbers.json:baseline_cluster/chai/auroc/chain |
| +0.05 | robust_numbers.json:baseline_cluster/chai/diff/ca |
| 95% CI -0.02–0.12 | robust_numbers.json:baseline_cluster/chai/diff_ci_cluster/ca |
| +0.05 | robust_numbers.json:baseline_cluster/chai/diff/bb |
| 95% CI -0.03–0.11 | robust_numbers.json:baseline_cluster/chai/diff_ci_cluster/bb |
| +0.06 | robust_numbers.json:baseline_cluster/chai/diff/env |
| 95% CI -0.02–0.14 | robust_numbers.json:baseline_cluster/chai/diff_ci_cluster/env |
| +0.18 | robust_numbers.json:baseline_cluster/chai/diff/chain |
| 95% CI 0.05–0.42 | robust_numbers.json:baseline_cluster/chai/diff_ci_cluster/chain |
| 7 | baseline_numbers.json:models/chai/n_mis_env_rmsd_gt2 |
| 19 | baseline_numbers.json:models/chai/n_mis |
| 0.82 | robust_numbers.json:baseline_cluster/protenix/auroc/phos |
| 0.78 | robust_numbers.json:baseline_cluster/protenix/auroc/ca |
| 0.77 | robust_numbers.json:baseline_cluster/protenix/auroc/bb |
| 0.74 | robust_numbers.json:baseline_cluster/protenix/auroc/env |
| 0.65 | robust_numbers.json:baseline_cluster/protenix/auroc/chain |
| +0.05 | robust_numbers.json:baseline_cluster/protenix/diff/ca |
| 95% CI -0.02–0.08 | robust_numbers.json:baseline_cluster/protenix/diff_ci_cluster/ca |
| +0.05 | robust_numbers.json:baseline_cluster/protenix/diff/bb |
| 95% CI -0.02–0.10 | robust_numbers.json:baseline_cluster/protenix/diff_ci_cluster/bb |
| +0.08 | robust_numbers.json:baseline_cluster/protenix/diff/env |
| 95% CI -0.02–0.18 | robust_numbers.json:baseline_cluster/protenix/diff_ci_cluster/env |
| +0.17 | robust_numbers.json:baseline_cluster/protenix/diff/chain |
| 95% CI 0.06–0.46 | robust_numbers.json:baseline_cluster/protenix/diff_ci_cluster/chain |
| 7 | baseline_numbers.json:models/protenix/n_mis_env_rmsd_gt2 |
| 17 | baseline_numbers.json:models/protenix/n_mis |
| 0.83 | robust_numbers.json:baseline_cluster/openfold_3/auroc/phos |
| 0.76 | robust_numbers.json:baseline_cluster/openfold_3/auroc/ca |
| 0.78 | robust_numbers.json:baseline_cluster/openfold_3/auroc/bb |
| 0.89 | robust_numbers.json:baseline_cluster/openfold_3/auroc/env |
| 0.67 | robust_numbers.json:baseline_cluster/openfold_3/auroc/chain |
| +0.07 | robust_numbers.json:baseline_cluster/openfold_3/diff/ca |
| 95% CI -0.17–0.17 | robust_numbers.json:baseline_cluster/openfold_3/diff_ci_cluster/ca |
| +0.04 | robust_numbers.json:baseline_cluster/openfold_3/diff/bb |
| 95% CI -0.22–0.17 | robust_numbers.json:baseline_cluster/openfold_3/diff_ci_cluster/bb |
| -0.07 | robust_numbers.json:baseline_cluster/openfold_3/diff/env |
| 95% CI -0.35–0.03 | robust_numbers.json:baseline_cluster/openfold_3/diff_ci_cluster/env |
| +0.16 | robust_numbers.json:baseline_cluster/openfold_3/diff/chain |
| 95% CI 0.01–0.30 | robust_numbers.json:baseline_cluster/openfold_3/diff_ci_cluster/chain |
| 9 | baseline_numbers.json:models/openfold_3/n_mis_env_rmsd_gt2 |
| 16 | baseline_numbers.json:models/openfold_3/n_mis |
| 0.79 | baseline_numbers.json:models/*/auroc_phos_env_le1 (min) |
| 0.91 | baseline_numbers.json:models/*/auroc_phos_env_le1 (max) |
| 3 | baseline_numbers.json:models/*/n_mis_env_le1 (min) |
| 6 | baseline_numbers.json:models/*/n_mis_env_le1 (max) |
| 0.66 | robust_numbers.json:baseline_cluster/*/auroc_env_le1_ci_cluster lower (min) |
| 63 | continuous_numbers.json:pairs/boltz_vs_*/n_sites_a_higher (min) |
| 66 | continuous_numbers.json:pairs/boltz_vs_*/n_sites_a_higher (max) |
| 0.19 | continuous_numbers.json:pairs/boltz_vs_*/median_site_diff (min) |
| 0.32 | continuous_numbers.json:pairs/boltz_vs_*/median_site_diff (max) |
| 0.02 | continuous_numbers.json:pairs/boltz_vs_*/perm_p (min) |
| 0.82 | continuous_numbers.json:pairs/boltz_vs_*/perm_p (max) |
| 0.72 | continuous_numbers.json:models/*/median_oxygen (min, non-Boltz) |
| 0.84 | continuous_numbers.json:models/*/median_oxygen (max, non-Boltz) |
| 0.52 | continuous_numbers.json:models/*/median_p (min, non-Boltz) |
| 0.55 | continuous_numbers.json:models/*/median_p (max, non-Boltz) |
| 0.57 | continuous_numbers.json:models/*/auroc_ci_cluster lower (min) |
| 28 | continuous_numbers.json:data/v2/clusters_30.json largest |
| 21 | continuous_numbers.json:data/v2/clusters_30.json second largest |
| 49 | continuous_numbers.json:data/v2/clusters_30.json two largest |
| 0.18 | continuous_numbers.json:pairs/(non-Boltz median, all 2 A cluster)/perm_p (min) |
| 0.03 | continuous_numbers.json:threshold_pairs/boltz_vs_openfold_3/1.0/perm_p_cluster |
| 0.22 | continuous_numbers.json:threshold_pairs/boltz_vs_*/1.0/perm_p_cluster (max) |
| 0.31 | continuous_numbers.json:threshold_pairs/all pairs/>1.5, >2.0, >3.0/perm_p_cluster (min) |
| 36 | continuous_numbers.json:models/non-Boltz/n_gt/1.0 (min) |
| 38 | continuous_numbers.json:models/non-Boltz/n_gt/1.0 (max) |
| 0.02 | continuous_numbers.json:pairs/boltz_vs_chai/perm_p_cluster_median |
| 0.11 | continuous_numbers.json:pairs/boltz_vs_*/perm_p_continuous (min) |
| 0.70 | continuous_numbers.json:pairs/boltz_vs_*/perm_p_continuous (max) |
| 1.0 | error thresholds of addendum A2 (scripts/v2_continuous.py THR) |
| 1.5 | error thresholds of addendum A2 (scripts/v2_continuous.py THR) |
| 3.0 | error thresholds of addendum A2 (scripts/v2_continuous.py THR) |
| 59 | continuous_numbers.json:models/boltz/n_gt/1.0 |
| 25 | continuous_numbers.json:models/boltz/n_gt/1.5 |
| 14 | continuous_numbers.json:models/boltz/n_gt/2.0 |
| 11 | continuous_numbers.json:models/boltz/n_gt/3.0 |
| 0.61 | continuous_numbers.json:models/boltz/median_p |
| 1.22 | continuous_numbers.json:models/boltz/median_oxygen |
| 38 | continuous_numbers.json:models/chai/n_gt/1.0 |
| 28 | continuous_numbers.json:models/chai/n_gt/1.5 |
| 19 | continuous_numbers.json:models/chai/n_gt/2.0 |
| 12 | continuous_numbers.json:models/chai/n_gt/3.0 |
| 0.55 | continuous_numbers.json:models/chai/median_p |
| 0.84 | continuous_numbers.json:models/chai/median_oxygen |
| 37 | continuous_numbers.json:models/protenix/n_gt/1.0 |
| 20 | continuous_numbers.json:models/protenix/n_gt/1.5 |
| 17 | continuous_numbers.json:models/protenix/n_gt/2.0 |
| 12 | continuous_numbers.json:models/protenix/n_gt/3.0 |
| 0.52 | continuous_numbers.json:models/protenix/median_p |
| 0.72 | continuous_numbers.json:models/protenix/median_oxygen |
| 36 | continuous_numbers.json:models/openfold_3/n_gt/1.0 |
| 25 | continuous_numbers.json:models/openfold_3/n_gt/1.5 |
| 16 | continuous_numbers.json:models/openfold_3/n_gt/2.0 |
| 11 | continuous_numbers.json:models/openfold_3/n_gt/3.0 |
| 0.52 | continuous_numbers.json:models/openfold_3/median_p |
| 0.83 | continuous_numbers.json:models/openfold_3/median_oxygen |
| 63 | continuous_numbers.json:n_chains |
| 13 | continuous_numbers.json:n_clusters |
| 1 | robust_numbers.json:ties (min) |
| 2 | robust_numbers.json:ties (max) |
| 93 | continuous_numbers.json:n_sites |
| 8%–23% | robust_numbers.json:models/boltz/rate_ci_chain |
| 0.88–0.98 | robust_numbers.json:models/boltz/auroc_ci_chain |
| 27% | robust_numbers.json:models/boltz/rate_cluster_weighted |
| 13 | robust_numbers.json:models/boltz/quality_ok_mis |
| 85 | robust_numbers.json:models/boltz/quality_ok_sites |
| 0.94 | robust_numbers.json:models/boltz/auroc_quality_ok |
| 6 | robust_numbers.json:models/boltz/lowb_mis |
| 58 | robust_numbers.json:models/boltz/lowb_sites |
| 0.90 | robust_numbers.json:models/boltz/auroc_lowb |
| 9 | robust_numbers.json:models/boltz/nopartner_mis |
| 71 | robust_numbers.json:models/boltz/nopartner_sites |
| 0.97 | robust_numbers.json:models/boltz/auroc_nopartner |
| 5 | robust_numbers.json:models/boltz/partner_mis |
| 22 | robust_numbers.json:models/boltz/partner_sites |
| 12%–31% | robust_numbers.json:models/chai/rate_ci_chain |
| 0.86–0.98 | robust_numbers.json:models/chai/auroc_ci_chain |
| 28% | robust_numbers.json:models/chai/rate_cluster_weighted |
| 17 | robust_numbers.json:models/chai/quality_ok_mis |
| 85 | robust_numbers.json:models/chai/quality_ok_sites |
| 0.91 | robust_numbers.json:models/chai/auroc_quality_ok |
| 9 | robust_numbers.json:models/chai/lowb_mis |
| 58 | robust_numbers.json:models/chai/lowb_sites |
| 0.97 | robust_numbers.json:models/chai/auroc_lowb |
| 14 | robust_numbers.json:models/chai/nopartner_mis |
| 71 | robust_numbers.json:models/chai/nopartner_sites |
| 0.92 | robust_numbers.json:models/chai/auroc_nopartner |
| 5 | robust_numbers.json:models/chai/partner_mis |
| 22 | robust_numbers.json:models/chai/partner_sites |
| 10%–28% | robust_numbers.json:models/protenix/rate_ci_chain |
| 0.70–0.92 | robust_numbers.json:models/protenix/auroc_ci_chain |
| 15 | robust_numbers.json:models/protenix/quality_ok_mis |
| 85 | robust_numbers.json:models/protenix/quality_ok_sites |
| 0.80 | robust_numbers.json:models/protenix/auroc_quality_ok |
| 7 | robust_numbers.json:models/protenix/lowb_mis |
| 58 | robust_numbers.json:models/protenix/lowb_sites |
| 0.91 | robust_numbers.json:models/protenix/auroc_lowb |
| 11 | robust_numbers.json:models/protenix/nopartner_mis |
| 71 | robust_numbers.json:models/protenix/nopartner_sites |
| 0.81 | robust_numbers.json:models/protenix/auroc_nopartner |
| 6 | robust_numbers.json:models/protenix/partner_mis |
| 22 | robust_numbers.json:models/protenix/partner_sites |
| 10%–26% | robust_numbers.json:models/openfold_3/rate_ci_chain |
| 0.67–0.94 | robust_numbers.json:models/openfold_3/auroc_ci_chain |
| 14 | robust_numbers.json:models/openfold_3/quality_ok_mis |
| 85 | robust_numbers.json:models/openfold_3/quality_ok_sites |
| 0.79 | robust_numbers.json:models/openfold_3/auroc_quality_ok |
| 6 | robust_numbers.json:models/openfold_3/lowb_mis |
| 58 | robust_numbers.json:models/openfold_3/lowb_sites |
| 0.81 | robust_numbers.json:models/openfold_3/auroc_lowb |
| 11 | robust_numbers.json:models/openfold_3/nopartner_mis |
| 71 | robust_numbers.json:models/openfold_3/nopartner_sites |
| 0.88 | robust_numbers.json:models/openfold_3/auroc_nopartner |
| 5 | robust_numbers.json:models/openfold_3/partner_mis |
| 22 | robust_numbers.json:models/openfold_3/partner_sites |
| 8 | robust_numbers.json:models/*/n_mis - lowb_mis (min) |
| 10 | robust_numbers.json:models/*/n_mis - lowb_mis (max) |
| 10% | robust_numbers.json:models/*/lowb rate (min) |
| 16% | robust_numbers.json:models/*/lowb rate (max) |
| 23% | robust_numbers.json:models/*/high-B rate (min) |
| 29% | robust_numbers.json:models/*/high-B rate (max) |
| 13% | robust_numbers.json:models/*/no-partner rate (min) |
| 20% | robust_numbers.json:models/*/no-partner rate (max) |
| 25% | robust_numbers.json:models/*/rate_cluster_weighted (min) |
| 41% | robust_numbers.json:models/*/rate_cluster_weighted (max) |
| 5 | robust_numbers.json:models/*/partner_mis (min) |
| 6 | robust_numbers.json:models/*/partner_mis (max) |
| 8 | robust_numbers.json:quality/n_occ_lt1 |
| 1 | robust_numbers.json:quality/n_altloc |
| 35 | robust_numbers.json:quality/n_high_b |
| 1.51 | robust_numbers.json:quality/median_rel_b |
| 22 | robust_numbers.json:environment/n_partner |
| 9 | robust_numbers.json:environment/n_other_chain |
| 1 | robust_numbers.json:environment/n_ligand |
| 12 | robust_numbers.json:environment/n_symmetry |
| 33 | extras_numbers.json:hq_sites |
| 29 | extras_numbers.json:hq_chains |
| 6 | extras_numbers.json:hq_clusters |
| 2 | extras_numbers.json:models/boltz/hq_mis |
| 0.97 | extras_numbers.json:models/boltz/hq_auroc |
| 4 | extras_numbers.json:models/chai/hq_mis |
| 0.96 | extras_numbers.json:models/chai/hq_auroc |
| 1 | extras_numbers.json:models/protenix/hq_mis |
| 0.81 | extras_numbers.json:models/protenix/hq_auroc |
| 1 | extras_numbers.json:models/openfold_3/hq_mis |
| 0.84 | extras_numbers.json:models/openfold_3/hq_auroc |
| 0.81 | robust_numbers.json:models/*/auroc_nopartner (min) |
| 0.97 | robust_numbers.json:models/*/auroc_nopartner (max) |
| 0.83 | d2_numbers.json:control/*/phos_auroc (min) |
| 0.95 | d2_numbers.json:control/*/phos_auroc (max) |
| 12% | d2_numbers.json:control/*/unmod_rate (min) |
| 13% | d2_numbers.json:control/*/unmod_rate (max) |
| 13% | d2_numbers.json:control/*/phos_rate (min) |
| 19% | d2_numbers.json:control/*/phos_rate (max) |
| 12 | d2_numbers.json:control/boltz/phos_n_mis |
| 13% | d2_numbers.json:control/boltz/phos_rate |
| 308 | d2_numbers.json:control/boltz/unmod_n_mis |
| 12% | d2_numbers.json:control/boltz/unmod_rate |
| 0.94 | d2_numbers.json:control/boltz/phos_auroc |
| 0.86 to 1.00 | d2_numbers.json:control/boltz/phos_auroc_ci |
| 0.83 | d2_numbers.json:control/boltz/unmod_auroc |
| 0.79 to 0.86 | d2_numbers.json:control/boltz/unmod_auroc_ci |
| 0.10 | d2_numbers.json:control/boltz/auroc_diff |
| 0.01 to 0.21 | d2_numbers.json:control/boltz/auroc_diff_ci |
| 18 | d2_numbers.json:control/chai/phos_n_mis |
| 19% | d2_numbers.json:control/chai/phos_rate |
| 325 | d2_numbers.json:control/chai/unmod_n_mis |
| 13% | d2_numbers.json:control/chai/unmod_rate |
| 0.95 | d2_numbers.json:control/chai/phos_auroc |
| 0.88 to 1.00 | d2_numbers.json:control/chai/phos_auroc_ci |
| 0.86 | d2_numbers.json:control/chai/unmod_auroc |
| 0.82 to 0.88 | d2_numbers.json:control/chai/unmod_auroc_ci |
| 0.09 | d2_numbers.json:control/chai/auroc_diff |
| 0.01 to 0.17 | d2_numbers.json:control/chai/auroc_diff_ci |
| 15 | d2_numbers.json:control/protenix/phos_n_mis |
| 16% | d2_numbers.json:control/protenix/phos_rate |
| 315 | d2_numbers.json:control/protenix/unmod_n_mis |
| 12% | d2_numbers.json:control/protenix/unmod_rate |
| 0.83 | d2_numbers.json:control/protenix/phos_auroc |
| 0.71 to 0.98 | d2_numbers.json:control/protenix/phos_auroc_ci |
| 0.84 | d2_numbers.json:control/protenix/unmod_auroc |
| 0.81 to 0.87 | d2_numbers.json:control/protenix/unmod_auroc_ci |
| -0.02 | d2_numbers.json:control/protenix/auroc_diff |
| -0.13 to 0.15 | d2_numbers.json:control/protenix/auroc_diff_ci |
| 12 | d2_numbers.json:control/openfold_3/phos_n_mis |
| 13% | d2_numbers.json:control/openfold_3/phos_rate |
| 325 | d2_numbers.json:control/openfold_3/unmod_n_mis |
| 13% | d2_numbers.json:control/openfold_3/unmod_rate |
| 0.91 | d2_numbers.json:control/openfold_3/phos_auroc |
| 0.84 to 1.00 | d2_numbers.json:control/openfold_3/phos_auroc_ci |
| 0.85 | d2_numbers.json:control/openfold_3/unmod_auroc |
| 0.82 to 0.88 | d2_numbers.json:control/openfold_3/unmod_auroc_ci |
| 0.06 | d2_numbers.json:control/openfold_3/auroc_diff |
| -0.01 to 0.15 | d2_numbers.json:control/openfold_3/auroc_diff_ci |
| 10 | d2_numbers.json:superposition/boltz/8/n_mis |
| 6 | d2_numbers.json:superposition/boltz/8/n_reclassified_vs_12 |
| 0.88 | d2_numbers.json:superposition/boltz/8/auroc |
| 14 | d2_numbers.json:superposition/boltz/12/n_mis |
| 0.94 | d2_numbers.json:superposition/boltz/12/auroc |
| 14 | d2_numbers.json:superposition/boltz/16/n_mis |
| 2 | d2_numbers.json:superposition/boltz/16/n_reclassified_vs_12 |
| 0.94 | d2_numbers.json:superposition/boltz/16/auroc |
| 23 | d2_numbers.json:superposition/boltz/global/n_mis |
| 11 | d2_numbers.json:superposition/boltz/global/n_reclassified_vs_12 |
| 0.76 | d2_numbers.json:superposition/boltz/global/auroc |
| 15 | d2_numbers.json:superposition/chai/8/n_mis |
| 12 | d2_numbers.json:superposition/chai/8/n_reclassified_vs_12 |
| 0.81 | d2_numbers.json:superposition/chai/8/auroc |
| 19 | d2_numbers.json:superposition/chai/12/n_mis |
| 0.92 | d2_numbers.json:superposition/chai/12/auroc |
| 20 | d2_numbers.json:superposition/chai/16/n_mis |
| 1 | d2_numbers.json:superposition/chai/16/n_reclassified_vs_12 |
| 0.92 | d2_numbers.json:superposition/chai/16/auroc |
| 25 | d2_numbers.json:superposition/chai/global/n_mis |
| 6 | d2_numbers.json:superposition/chai/global/n_reclassified_vs_12 |
| 0.88 | d2_numbers.json:superposition/chai/global/auroc |
| 9 | d2_numbers.json:superposition/protenix/8/n_mis |
| 8 | d2_numbers.json:superposition/protenix/8/n_reclassified_vs_12 |
| 0.76 | d2_numbers.json:superposition/protenix/8/auroc |
| 17 | d2_numbers.json:superposition/protenix/12/n_mis |
| 0.82 | d2_numbers.json:superposition/protenix/12/auroc |
| 18 | d2_numbers.json:superposition/protenix/16/n_mis |
| 1 | d2_numbers.json:superposition/protenix/16/n_reclassified_vs_12 |
| 0.78 | d2_numbers.json:superposition/protenix/16/auroc |
| 22 | d2_numbers.json:superposition/protenix/global/n_mis |
| 5 | d2_numbers.json:superposition/protenix/global/n_reclassified_vs_12 |
| 0.77 | d2_numbers.json:superposition/protenix/global/auroc |
| 9 | d2_numbers.json:superposition/openfold_3/8/n_mis |
| 9 | d2_numbers.json:superposition/openfold_3/8/n_reclassified_vs_12 |
| 0.85 | d2_numbers.json:superposition/openfold_3/8/auroc |
| 16 | d2_numbers.json:superposition/openfold_3/12/n_mis |
| 0.83 | d2_numbers.json:superposition/openfold_3/12/auroc |
| 15 | d2_numbers.json:superposition/openfold_3/16/n_mis |
| 3 | d2_numbers.json:superposition/openfold_3/16/n_reclassified_vs_12 |
| 0.88 | d2_numbers.json:superposition/openfold_3/16/auroc |
| 18 | d2_numbers.json:superposition/openfold_3/global/n_mis |
| 6 | d2_numbers.json:superposition/openfold_3/global/n_reclassified_vs_12 |
| 0.78 | d2_numbers.json:superposition/openfold_3/global/auroc |
| 18 | d2_numbers.json:superposition/*/global n_mis (min) |
| 25 | d2_numbers.json:superposition/*/global n_mis (max) |
| 0.76 | d2_numbers.json:superposition/*/global auroc (min) |
| 0.88 | d2_numbers.json:superposition/*/global auroc (max) |
| 1 | d2_numbers.json:superposition/*/16 reclassified (min) |
| 3 | d2_numbers.json:superposition/*/16 reclassified (max) |
| 6 | d2_numbers.json:superposition/*/8 reclassified (min) |
| 12 | d2_numbers.json:superposition/*/8 reclassified (max) |
| 93 | d2_numbers.json:n_phos |
| 14 | d4_numbers.json:crosstab/boltz/n_mis |
| 9 | d4_numbers.json:crosstab/boltz/frame_hi_ca_hi |
| 11 | d4_numbers.json:crosstab/boltz/frame_*_ca_hi (sum) |
| 19 | d4_numbers.json:crosstab/chai/n_mis |
| 13 | d4_numbers.json:crosstab/chai/frame_hi_ca_hi |
| 16 | d4_numbers.json:crosstab/chai/frame_*_ca_hi (sum) |
| 17 | d4_numbers.json:crosstab/protenix/n_mis |
| 8 | d4_numbers.json:crosstab/protenix/frame_hi_ca_hi |
| 13 | d4_numbers.json:crosstab/protenix/frame_*_ca_hi (sum) |
| 16 | d4_numbers.json:crosstab/openfold_3/n_mis |
| 7 | d4_numbers.json:crosstab/openfold_3/frame_hi_ca_hi |
| 12 | d4_numbers.json:crosstab/openfold_3/frame_*_ca_hi (sum) |
| 0.85 | d3_numbers.json:matched_control/*/unmod_reweighted_auroc (min) |
| 0.86 | d3_numbers.json:matched_control/*/unmod_reweighted_auroc (max) |
| 10 | d3_numbers.json:decomposition/*/n_mis_sidechain (min) |
| 15 | d3_numbers.json:decomposition/*/n_mis_sidechain (max) |
| 2 | d3_numbers.json:decomposition/*/n_mis_backbone (min) |
| 6 | d3_numbers.json:decomposition/*/n_mis_backbone (max) |
| 14 | d3_numbers.json:boltz (Table 13 row) |
| 12 | d3_numbers.json:boltz (Table 13 row) |
| 2 | d3_numbers.json:boltz (Table 13 row) |
| 0.87 | d3_numbers.json:boltz (Table 13 row) |
| 60 (11) | d3_numbers.json:boltz (Table 13 row) |
| 0.86 (0.79 to 0.88) | d3_numbers.json:boltz (Table 13 row) |
| 0.08 (-0.01 to 0.21) | d3_numbers.json:boltz (Table 13 row) |
| 19 | d3_numbers.json:chai (Table 13 row) |
| 15 | d3_numbers.json:chai (Table 13 row) |
| 4 | d3_numbers.json:chai (Table 13 row) |
| 0.87 | d3_numbers.json:chai (Table 13 row) |
| 2 (1) | d3_numbers.json:chai (Table 13 row) |
| 0.86 (0.81 to 0.87) | d3_numbers.json:chai (Table 13 row) |
| 0.09 (0.02 to 0.17) | d3_numbers.json:chai (Table 13 row) |
| 17 | d3_numbers.json:protenix (Table 13 row) |
| 11 | d3_numbers.json:protenix (Table 13 row) |
| 6 | d3_numbers.json:protenix (Table 13 row) |
| 0.77 | d3_numbers.json:protenix (Table 13 row) |
| 2 (1) | d3_numbers.json:protenix (Table 13 row) |
| 0.85 (0.79 to 0.86) | d3_numbers.json:protenix (Table 13 row) |
| -0.03 (-0.14 to 0.17) | d3_numbers.json:protenix (Table 13 row) |
| 16 | d3_numbers.json:openfold_3 (Table 13 row) |
| 10 | d3_numbers.json:openfold_3 (Table 13 row) |
| 6 | d3_numbers.json:openfold_3 (Table 13 row) |
| 0.86 | d3_numbers.json:openfold_3 (Table 13 row) |
| 0 (0) | d3_numbers.json:openfold_3 (Table 13 row) |
| 0.86 (0.82 to 0.89) | d3_numbers.json:openfold_3 (Table 13 row) |
| 0.04 (-0.03 to 0.15) | d3_numbers.json:openfold_3 (Table 13 row) |
| 49 | d3_numbers.json:decomposition/boltz/n_badgeom_wellplaced |
| 0.12 | d3_numbers.json:geometry/boltz/term_min |
| 43 | d4_numbers.json:geometry_detail/boltz/n_term_bonds_lt_1_0 |
| 279 | d3_numbers.json:geometry/boltz/n_groups x 3 |
| 90.5 | d4_numbers.json:geometry_detail/boltz/plddt_median_bad |
| 90.6 | d4_numbers.json:geometry_detail/boltz/plddt_median_ok |
| 13 | d4_numbers.json:geometry_detail/boltz/n_mis_p_atom |
| 0.94 | d4_numbers.json:geometry_detail/boltz/auroc_p_atom |
| 3 | d3_numbers.json:geometry/crystal/n_groups_any_out |
| 2,560 | d4_numbers.json:control_sample/n_unmod |
| 63 | d4_numbers.json:control_sample/n_chains |
| 13 | d4_numbers.json:control_sample/n_clusters |
| 0.46 | d4_numbers.json:superposition_free/boltz/lddt_p_median_mis |
| 0.50 | d4_numbers.json:superposition_free/chai/lddt_p_median_mis |
| 0.55 | d4_numbers.json:superposition_free/protenix/lddt_p_median_mis |
| 0.53 | d4_numbers.json:superposition_free/openfold_3/lddt_p_median_mis |
| 0.93 | d4_numbers.json:superposition_free/boltz/lddt_p_median_ok |
| 0.96 | d4_numbers.json:superposition_free/chai/lddt_p_median_ok |
| 0.95 | d4_numbers.json:superposition_free/protenix/lddt_p_median_ok |
| 0.95 | d4_numbers.json:superposition_free/openfold_3/lddt_p_median_ok |
| -0.70 | d4_numbers.json:superposition_free/boltz/rho_lddt_rmsd |
| -0.77 | d4_numbers.json:superposition_free/chai/rho_lddt_rmsd |
| -0.78 | d4_numbers.json:superposition_free/protenix/rho_lddt_rmsd |
| -0.79 | d4_numbers.json:superposition_free/openfold_3/rho_lddt_rmsd |
| 0.61 | d4_numbers.json:superposition_free/boltz/rho_plddt_lddt |
| 0.27 to 0.83 | d4_numbers.json:superposition_free/boltz/rho_plddt_lddt_ci |
| 0.58 | d4_numbers.json:superposition_free/chai/rho_plddt_lddt |
| 0.42 to 0.74 | d4_numbers.json:superposition_free/chai/rho_plddt_lddt_ci |
| 0.44 | d4_numbers.json:superposition_free/protenix/rho_plddt_lddt |
| 0.12 to 0.81 | d4_numbers.json:superposition_free/protenix/rho_plddt_lddt_ci |
| 0.53 | d4_numbers.json:superposition_free/openfold_3/rho_plddt_lddt |
| 0.29 to 0.75 | d4_numbers.json:superposition_free/openfold_3/rho_plddt_lddt_ci |
| -0.44 | d4_numbers.json:superposition_free/boltz/rho_plddt_rmsd |
| -0.65 | d4_numbers.json:superposition_free/chai/rho_plddt_rmsd |
| -0.51 | d4_numbers.json:superposition_free/protenix/rho_plddt_rmsd |
| -0.52 | d4_numbers.json:superposition_free/openfold_3/rho_plddt_rmsd |
| 28% | Gabe's v1.4 review (RERUN_PLAN.md) |
| 31 | RERUN_PLAN.md diagnosis (Loki, 2026-11-15) |
| 13 | RERUN_PLAN.md diagnosis |
| 2 | RERUN_PLAN.md diagnosis (storage errors) |
| four | review points |
| 1070 | GPU model name (RERUN_PLAN.md) |
| 5060 | GPU model name |
| 9.4 | homology_phospho_numbers.json:models/non-Protenix/risk_difference (min, pp) |
| 13.9 | homology_phospho_numbers.json:models/non-Protenix/risk_difference (max, pp) |
| 0.6 | homology_phospho_numbers.json:models/protenix/risk_difference (pp) |
| 3 | homology_phospho_numbers.json:models/*/n_mixed_clusters (min) |
| 4 | homology_phospho_numbers.json:models/*/n_mixed_clusters (max) |
| 0.25 | exact sign-flip floor 2/2^3 |
| 0.125 | exact sign-flip floor 2/2^4 |
| 83 | d5_numbers.json:boltz_records/distorted_any_sample |
| 93 | d5_numbers.json:boltz_records/n_sites |
| 5 | d5_numbers.json:boltz_records/n_samples |
| 43 | d5_numbers.json:boltz_records/distorted_all_samples |
| 8,010 | d5_numbers.json:unmodified_sidechains/boltz/n_bonds |
| 1.15 | scripts/v2_d5.py |
| 1.55 | scripts/v2_d5.py |
| 234 | scripts/chai_inputs.py |
| 184 | scripts/chai_inputs.py |
| 70 | scripts/v2_d5.py |
| 4 | d5_numbers.json:ppv/protenix/70/n_flag |
| 32 | d5_numbers.json:ppv/openfold_3/70/n_flag |
| 0.38 | d5_numbers.json:ppv/openfold_3/70/ppv |
| 1.00 | d5_numbers.json:ppv/protenix/70/ppv |
| 0.24 | d5_numbers.json:ppv/protenix/70/sens |
| 0.75 | d5_numbers.json:ppv/openfold_3/70/sens |
| 17 | d6_numbers.json:ranking/chai/top_is_max_plddt |
| 27 | d6_numbers.json:ranking/boltz/top_is_max_plddt |
| 63 | d6_numbers.json:ranking/boltz/n_runs |
| 0 | d6_numbers.json:seed |
| 0.83 | d6_numbers.json:random_sample/protenix/auroc |
| 0.94 | d6_numbers.json:random_sample/chai/auroc |
| 1,000 | d6_numbers.json:n_draws |
| 0.79 | d6_numbers.json:random_sample/protenix/draws_p2_5 |
| 0.95 | d6_numbers.json:random_sample/chai/draws_p97_5 |
| 0.77 | d6_numbers.json:loco/openfold_3/min |
| 0.99 | d6_numbers.json:loco/boltz/max |
| 6 | d6_numbers.json:loco/*/n_clusters_with_mis |
| 7 | d6_numbers.json:loco/*/n_clusters_with_mis |
| 13 | d6_numbers.json:loco/boltz/n_clusters |
| 63 | tar -tzf predictions_v2_all_samples.tar.gz: 63 evaluation chains per model |
| 17 | tar -tzf predictions_v2_all_samples.tar.gz: 80 runs per model minus 63 |
| 18 | tar -tzf predictions_v2_all_samples.tar.gz: 81 Boltz-2 runs minus 63 |

## Untraced (0)

none

## Banned words (0)

none
