## Supporting Information: analysis archive (inputs, per-site results, scripts, top-ranked structures) for "Distorted Phosphate Groups in Boltz-2 Predictions: A Benchmark of Four Co-Folding Models on Kinase-Rich Phosphoprotein Crystal Structures": SUPPLEMENTARY.md

# Supplementary Tables

## Table S1. Planned evaluation set (63 chains, 93 phosphosites)

Max identity is the highest sequence identity to any PDB chain released before each cutoff. Phospho-PDB hit means at least one hit with ≥90% identity and ≥50% coverage from a PDB entry containing SEP, TPO or PTR has the modified residue at the aligned site. No hit identified does not establish that the model had no training or distillation exposure.

| Chain | Resolution (Å) | Length | Residue | CCD | Max identity 2023-06-01 | Max identity 2021-09-30 | Phospho-PDB hit 2023-06-01 | Phospho-PDB hit 2021-09-30 |
|---|---|---|---|---|---|---|---|---|
| 11GV_A | 1.59 | 298 | 160 | TPO | 1.000 | 1.000 | yes | yes |
| 12WW_A | 2.04 | 312 | 577 | PTR | 0.996 | 0.996 | yes | yes |
| 12WW_A | 2.04 | 312 | 647 | PTR | 0.996 | 0.996 | yes | yes |
| 12WW_A | 2.04 | 312 | 648 | PTR | 0.996 | 0.996 | yes | yes |
| 7SXF_A | 1.94 | 345 | 279 | PTR | 0.869 | 0.869 | no | no |
| 7SXH_A | 2.09 | 347 | 216 | PTR | 1.000 | 1.000 | yes | yes |
| 7SXJ_A | 1.85 | 351 | 216 | PTR | 1.000 | 1.000 | yes | yes |
| 7T4U_A | 1.99 | 469 | 532 | TPO | 1.000 | 0.997 | yes | yes |
| 7ZJO_A | 1.95 | 317 | 158 | SEP | 1.000 | 1.000 | no | no |
| 8BM2_A | 1.50 | 317 | 1007 | PTR | 1.000 | 1.000 | yes | yes |
| 8BM2_A | 1.50 | 317 | 1008 | PTR | 1.000 | 1.000 | yes | yes |
| 8BXH_A | 1.30 | 316 | 1007 | PTR | 1.000 | 1.000 | yes | yes |
| 8BXH_A | 1.30 | 316 | 1008 | PTR | 1.000 | 1.000 | yes | yes |
| 8C12_AAA | 1.55 | 295 | 602 | SEP | 1.000 | 1.000 | yes | yes |
| 8C14_A | 1.93 | 272 | 288 | TPO | 1.000 | 1.000 | yes | yes |
| 8C2Z_A | 1.91 | 372 | 273 | PTR | 0.840 | 0.840 | no | no |
| 8C3G_A | 2.08 | 371 | 321 | PTR | 1.000 | 1.000 | yes | yes |
| 8C3R_A | 2.06 | 370 | 321 | PTR | 1.000 | 1.000 | yes | yes |
| 8CNN_A | 1.48 | 166 | 64 | PTR | 1.000 | 1.000 | no | no |
| 8DQT_A | 1.31 | 311 | 241 | SEP | 1.000 | 1.000 | yes | yes |
| 8G8X_A | 1.97 | 318 | 1007 | PTR | 1.000 | 1.000 | yes | yes |
| 8G8X_A | 1.97 | 318 | 1008 | PTR | 1.000 | 1.000 | yes | yes |
| 8I7S_A | 1.95 | 272 | 393 | PTR | 1.000 | 1.000 | yes | yes |
| 8IKM_B | 1.92 | 75 | 65 | SEP | 1.000 | 1.000 | yes | yes |
| 8IKM_C | 1.92 | 146 | 65 | SEP | 1.000 | 1.000 | yes | yes |
| 8JN8_A | 1.90 | 536 | 530 | PTR | 1.000 | 1.000 | yes | yes |
| 8P1H_A | 1.95 | 248 | 238 | SEP | 0.995 | 0.995 | yes | no |
| 8P5G_A | 2.02 | 284 | 180 | TPO | 0.992 | 0.992 | yes | yes |
| 8P5I_A | 1.83 | 284 | 180 | TPO | 0.985 | 0.985 | yes | yes |
| 8PAV_A | 1.90 | 312 | 177 | TPO | 1.000 | 0.996 | yes | yes |
| 8PAV_A | 1.90 | 312 | 183 | TPO | 1.000 | 0.996 | yes | yes |
| 8R0Q_A | 1.70 | 313 | 261 | SEP | 1.000 | 1.000 | yes | yes |
| 8R4V_A | 1.90 | 328 | 221 | TPO | 0.588 | 0.588 | no | no |
| 8RPC_A | 2.08 | 382 | 526 | PTR | 0.676 | 0.525 | no | no |
| 8RRQ_A | 1.60 | 282 | 525 | PTR | 1.000 | 1.000 | yes | yes |
| 8RRQ_A | 1.60 | 282 | 526 | PTR | 1.000 | 1.000 | yes | yes |
| 8S85_A | 1.75 | 302 | 1034 | PTR | 1.000 | 1.000 | yes | yes |
| 8S85_A | 1.75 | 302 | 1035 | PTR | 1.000 | 1.000 | yes | yes |
| 8SCE_B | 1.89 | 305 | 342 | TPO | 1.000 | 1.000 | yes | yes |
| 8SCE_B | 1.89 | 305 | 345 | TPO | 1.000 | 1.000 | yes | yes |
| 8SCE_B | 1.89 | 305 | 346 | SEP | 1.000 | 1.000 | yes | yes |
| 8SF8_A | 1.70 | 353 | 140 | SEP | 1.000 | 1.000 | yes | yes |
| 8SF8_A | 1.70 | 353 | 198 | TPO | 1.000 | 1.000 | yes | yes |
| 8SF8_A | 1.70 | 353 | 339 | SEP | 1.000 | 1.000 | yes | yes |
| 8T2H_A | 1.85 | 365 | 321 | PTR | 1.000 | 1.000 | yes | yes |
| 8UCC_A | 1.80 | 307 | 345 | TPO | 1.000 | 1.000 | yes | yes |
| 8UWN_A | 1.80 | 360 | 341 | SEP | 1.000 | 1.000 | yes | yes |
| 8UWN_A | 1.80 | 360 | 342 | TPO | 1.000 | 1.000 | yes | yes |
| 8V2F_A | 2.09 | 327 | 342 | TPO | 1.000 | 1.000 | yes | yes |
| 8V2F_A | 2.09 | 327 | 345 | TPO | 1.000 | 1.000 | yes | yes |
| 8V2F_A | 2.09 | 327 | 346 | SEP | 1.000 | 1.000 | yes | yes |
| 8W3X_A | 1.76 | 323 | 342 | TPO | 1.000 | 1.000 | yes | yes |
| 8W3X_A | 1.76 | 323 | 345 | TPO | 1.000 | 1.000 | yes | yes |
| 8W3X_A | 1.76 | 323 | 346 | SEP | 1.000 | 1.000 | yes | yes |
| 8WZN_B | 1.80 | 77 | 65 | SEP | 1.000 | 1.000 | no | no |
| 8X5Z_A | 1.80 | 297 | 423 | TPO | 1.000 | 1.000 | yes | yes |
| 8XN8_A | 1.95 | 451 | 529 | PTR | 1.000 | 1.000 | yes | yes |
| 9AVW_B | 1.75 | 152 | 65 | SEP | 1.000 | 1.000 | yes | yes |
| 9BYJ_A | 1.80 | 454 | 527 | PTR | 1.000 | 1.000 | yes | yes |
| 9BZG_A | 1.80 | 285 | 288 | TPO | 1.000 | 1.000 | yes | yes |
| 9CJ1_A | 1.80 | 360 | 182 | PTR | 1.000 | 1.000 | yes | yes |
| 9D1J_A | 2.03 | 570 | 218 | SEP | 0.877 | 0.877 | no | no |
| 9HI4_C | 2.00 | 220 | 37 | SEP | 0.853 | 0.853 | no | no |
| 9IRL_A | 2.03 | 451 | 530 | PTR | 1.000 | 1.000 | yes | yes |
| 9KBO_A | 2.00 | 291 | 249 | SEP | 0.000 | 0.000 | no | no |
| 9KBO_A | 2.00 | 291 | 250 | TPO | 0.000 | 0.000 | no | no |
| 9KBO_A | 2.00 | 291 | 253 | TPO | 0.000 | 0.000 | no | no |
| 9KBO_A | 2.00 | 291 | 256 | SEP | 0.000 | 0.000 | no | no |
| 9NA5_A | 1.73 | 304 | 342 | TPO | 1.000 | 1.000 | yes | yes |
| 9NA5_A | 1.73 | 304 | 345 | TPO | 1.000 | 1.000 | yes | yes |
| 9NA5_A | 1.73 | 304 | 346 | SEP | 1.000 | 1.000 | yes | yes |
| 9OB4_A | 1.95 | 301 | 160 | TPO | 1.000 | 1.000 | yes | yes |
| 9OPK_A | 2.05 | 304 | 342 | TPO | 1.000 | 1.000 | yes | yes |
| 9OPK_A | 2.05 | 304 | 345 | TPO | 1.000 | 1.000 | yes | yes |
| 9OPK_A | 2.05 | 304 | 346 | SEP | 1.000 | 1.000 | yes | yes |
| 9PC1_E | 1.55 | 350 | 197 | TPO | 1.000 | 1.000 | yes | yes |
| 9PC1_E | 1.55 | 350 | 338 | SEP | 1.000 | 1.000 | yes | yes |
| 9R9K_A | 1.87 | 308 | 345 | TPO | 1.000 | 1.000 | yes | yes |
| 9R9K_A | 1.87 | 308 | 346 | SEP | 1.000 | 1.000 | yes | yes |
| 9REC_A | 1.20 | 353 | 139 | SEP | 1.000 | 1.000 | yes | yes |
| 9REC_A | 1.20 | 353 | 197 | TPO | 1.000 | 1.000 | yes | yes |
| 9REC_A | 1.20 | 353 | 338 | SEP | 1.000 | 1.000 | yes | yes |
| 9RHH_A | 2.08 | 310 | 409 | SEP | 0.403 | 0.398 | no | no |
| 9RJ4_A | 1.85 | 364 | 969 | SEP | 1.000 | 1.000 | yes | yes |
| 9SE8_A | 2.00 | 285 | 180 | TPO | 1.000 | 1.000 | yes | yes |
| 9SIV_A | 1.50 | 296 | 220 | TPO | 1.000 | 1.000 | yes | yes |
| 9TEC_A | 1.38 | 339 | 139 | SEP | 1.000 | 1.000 | yes | yes |
| 9TEC_A | 1.38 | 339 | 197 | TPO | 1.000 | 1.000 | yes | yes |
| 9TEC_A | 1.38 | 339 | 338 | SEP | 1.000 | 1.000 | yes | yes |
| 9UJ2_A | 1.80 | 249 | 238 | TPO | 0.995 | 0.991 | yes | yes |
| 9WS3_A | 1.85 | 309 | 402 | TPO | 0.915 | 0.915 | yes | yes |
| 9YKI_A | 1.95 | 313 | 261 | SEP | 1.000 | 1.000 | yes | yes |
| 9Z8K_A | 2.05 | 362 | 71 | SEP | 0.395 | 0.395 | no | no |

## Table S2. Sequence clusters at 30% identity (13 clusters), protein families and misplaced sites

Families are the entity descriptions and UniProt accessions of the crystal mmCIF files. Misplaced: sites above 2 Å for the top-ranked prediction. Exploratory (scripts/v2_robust.py).

| Cluster | Chains | Sites | Chains in cluster | Families | UniProt | Boltz-2 misplaced | Chai-1 misplaced | Protenix-v1 misplaced | OpenFold3 misplaced |
|---|---|---|---|---|---|---|---|---|---|
| 1 | 28 | 46 | 11GV_A, 12WW_A, 7SXF_A, 7SXH_A, 7SXJ_A, 8BM2_A, 8BXH_A, 8G8X_A, 8I7S_A, 8JN8_A, 8R0Q_A, 8RPC_A, 8RRQ_A, 8S85_A, 8SCE_B, 8UCC_A, 8V2F_A, 8W3X_A, 8XN8_A, 9BYJ_A, 9CJ1_A, 9IRL_A, 9NA5_A, 9OB4_A, 9OPK_A, 9R9K_A, 9RHH_A, 9YKI_A | Cyclin-dependent kinase 2; Eukaryotic translation initiation factor 2-alpha kinase 1; Fibroblast growth factor receptor 3; Glycogen synthase kinase-3 alpha; Glycogen synthase kinase-3 beta; Interleukin-1 receptor-associated kinase 4; Mitogen-activated protein kinase 14; Proto-oncogene tyrosine-protein kinase Src; Serine/threonine-protein kinase pim-1; Tyrosine-protein kinase ABL1; Tyrosine-protein kinase HCK; Tyrosine-protein kinase JAK1; Tyrosine-protein kinase JAK2; Tyrosine-protein kinase SYK; non-specific serine/threonine protein kinase | O60674, P00519, P05480, P08631, P11309, P12931, P22607, P23458, P24941, P43405, P49840, P49841, Q16539, Q9BQI3, Q9NWZ3, W7JM86 | 6 | 10 | 7 | 8 |
| 2 | 21 | 29 | 7T4U_A, 8C12_AAA, 8C14_A, 8C2Z_A, 8C3G_A, 8C3R_A, 8DQT_A, 8P5G_A, 8P5I_A, 8PAV_A, 8R4V_A, 8SF8_A, 8T2H_A, 8X5Z_A, 9BZG_A, 9PC1_E, 9REC_A, 9SE8_A, 9TEC_A, 9WS3_A, 9Z8K_A | 3-phosphoinositide-dependent protein kinase 1; Aurora kinase A; Dual specificity tyrosine-phosphorylation-regulated kinase 1A; Dual specificity tyrosine-phosphorylation-regulated kinase 1B; PAK-2p34; Serine/threonine-protein kinase; Serine/threonine-protein kinase 4 37kDa subunit; Serine/threonine-protein kinase PAK 1; Serine/threonine-protein kinase PAK 5; Serine/threonine-protein kinase SIK3; Serine/threonine-protein kinase ULK1; cAMP-dependent protein kinase catalytic subunit alpha; cGMP-dependent protein kinase 1 | O14965, O15530, O75385, P00517, P05132, P25321, Q13043, Q13153, Q13177, Q13627, Q13976, Q582V7, Q9P286, Q9Y2K2, Q9Y463 | 3 | 4 | 4 | 4 |
| 3 | 1 | 4 | 9KBO_A | Shiftless antiviral inhibitor of ribosomal frameshifting protein | Q9NUL5 | 1 | 1 | 0 | 0 |
| 4 | 3 | 3 | 8IKM_B, 8WZN_B, 9AVW_B | NEDD8; Ubiquitin | P0CG47, P62987, Q15843 | 0 | 0 | 0 | 0 |
| 5 | 2 | 2 | 8P1H_A, 9UJ2_A | 14-3-3 protein zeta/delta,Peptide from Nucleoprotein; Tyrosine 3-monooxygenase/tryptophan 5-monooxygenase activation protein zeta,Neuronal acetylcholine receptor subunit alpha-7 | P0DTC9, P36544 | 0 | 0 | 0 | 1 |
| 6 | 1 | 2 | 8UWN_A | Dual specificity protein kinase CLK1 | P49759 | 2 | 2 | 2 | 1 |
| 7 | 1 | 1 | 7ZJO_A | Lipase | A0A2E9W914 | 0 | 0 | 0 | 0 |
| 8 | 1 | 1 | 8CNN_A | GTPase HRas | P01112 | 1 | 1 | 1 | 1 |
| 9 | 1 | 1 | 8IKM_C | E3 ubiquitin-protein ligase parkin | O60260 | 0 | 0 | 1 | 0 |
| 10 | 1 | 1 | 9D1J_A | Carboxylic ester hydrolase | C5IWW7 | 0 | 0 | 0 | 0 |
| 11 | 1 | 1 | 9HI4_C | FI6-focused design_03 | 9HI4 | 0 | 0 | 0 | 0 |
| 12 | 1 | 1 | 9RJ4_A | Mitotic checkpoint serine/threonine-protein kinase BUB1 | O43683 | 1 | 1 | 1 | 1 |
| 13 | 1 | 1 | 9SIV_A | Casein kinase I isoform delta | P48730 | 0 | 0 | 1 | 0 |

## Table S3. Crystal reference quality and environment per site

Occupancy: lowest over P, O1P, O2P, O3P. Relative B: mean phosphate B-factor over the chain median Cα B-factor. Contacts: classes of N or O atoms within 3.5 Å of a non-bridging oxygen. Same-chain contacts retained: fraction for the top-ranked prediction.

| Site | CCD | Occupancy | Alt. conf. | Relative B | Contact classes | Same-chain contacts | Boltz-2 retained | Chai-1 retained | Protenix-v1 retained | OpenFold3 retained |
|---|---|---|---|---|---|---|---|---|---|---|
| 11GV_A:160 | TPO | 1.00 | no | 0.81 | other_chain, same_chain, water | 6 | 0.83 | 1.00 | 0.83 | 0.67 |
| 12WW_A:577 | PTR | 1.00 | no | 2.70 | water | 0 | – | – | – | – |
| 12WW_A:647 | PTR | 1.00 | no | 1.91 | symmetry | 0 | – | – | – | – |
| 12WW_A:648 | PTR | 1.00 | no | 1.11 | same_chain, water | 5 | 0.00 | 0.00 | 0.60 | 0.20 |
| 7SXF_A:279 | PTR | 1.00 | no | 0.79 | same_chain, water | 4 | 1.00 | 1.00 | 1.00 | 0.50 |
| 7SXH_A:216 | PTR | 1.00 | no | 1.66 | same_chain | 4 | 0.75 | 1.00 | 1.00 | 0.50 |
| 7SXJ_A:216 | PTR | 1.00 | no | 1.99 | same_chain | 4 | 1.00 | 1.00 | 1.00 | 0.75 |
| 7T4U_A:532 | TPO | 1.00 | no | 1.12 | same_chain, water | 3 | 1.00 | 1.00 | 1.00 | 1.00 |
| 7ZJO_A:158 | SEP | 1.00 | no | 1.01 | same_chain | 4 | 0.75 | 1.00 | 1.00 | 1.00 |
| 8BM2_A:1007 | PTR | 1.00 | no | 3.28 | same_chain | 1 | 0.00 | 0.00 | 1.00 | 1.00 |
| 8BM2_A:1008 | PTR | 1.00 | no | 4.10 | same_chain, water | 1 | 1.00 | 1.00 | 0.00 | 0.00 |
| 8BXH_A:1007 | PTR | 1.00 | no | 3.64 | same_chain | 2 | 0.50 | 0.00 | 0.50 | 0.50 |
| 8BXH_A:1008 | PTR | 1.00 | no | 3.76 | same_chain, water | 1 | 0.00 | 1.00 | 0.00 | 0.00 |
| 8C12_AAA:602 | SEP | 1.00 | no | 1.05 | same_chain, water | 4 | 1.00 | 1.00 | 1.00 | 1.00 |
| 8C14_A:288 | TPO | 1.00 | no | 2.60 | water | 0 | – | – | – | – |
| 8C2Z_A:273 | PTR | 1.00 | no | 1.46 | same_chain, water | 4 | 0.75 | 1.00 | 1.00 | 1.00 |
| 8C3G_A:321 | PTR | 1.00 | no | 1.19 | other_chain, same_chain, water | 3 | 0.67 | 1.00 | 1.00 | 1.00 |
| 8C3R_A:321 | PTR | 1.00 | no | 1.34 | same_chain, water | 4 | 0.75 | 1.00 | 1.00 | 1.00 |
| 8CNN_A:64 | PTR | 1.00 | no | 3.70 | symmetry, water | 0 | – | – | – | – |
| 8DQT_A:241 | SEP | 1.00 | no | 1.24 | same_chain, water | 4 | 0.75 | 0.75 | 0.75 | 0.75 |
| 8G8X_A:1007 | PTR | 1.00 | no | 2.27 | same_chain | 1 | 0.00 | 0.00 | 1.00 | 1.00 |
| 8G8X_A:1008 | PTR | 1.00 | no | 1.36 | same_chain, symmetry | 2 | 0.00 | 0.50 | 0.00 | 1.00 |
| 8I7S_A:393 | PTR | 1.00 | no | 3.77 | same_chain, water | 1 | 0.00 | 0.00 | 0.00 | 0.00 |
| 8IKM_B:65 | SEP | 1.00 | no | 0.77 | other_chain, same_chain, water | 1 | 0.00 | 1.00 | 1.00 | 0.00 |
| 8IKM_C:65 | SEP | 1.00 | no | 0.64 | other_chain, water | 0 | – | – | – | – |
| 8JN8_A:530 | PTR | 1.00 | no | 1.18 | same_chain, water | 5 | 0.40 | 0.00 | 0.80 | 1.00 |
| 8P1H_A:238 | SEP | 1.00 | no | 0.85 | other_chain, same_chain, water | 1 | 1.00 | 1.00 | 1.00 | 1.00 |
| 8P5G_A:180 | TPO | 1.00 | no | 0.78 | same_chain, symmetry, water | 3 | 0.67 | 0.67 | 0.67 | 0.67 |
| 8P5I_A:180 | TPO | 1.00 | no | 0.81 | same_chain, water | 3 | 0.67 | 0.67 | 0.67 | 0.67 |
| 8PAV_A:177 | TPO | 1.00 | no | 2.23 | water | 0 | – | – | – | – |
| 8PAV_A:183 | TPO | 1.00 | no | 1.03 | same_chain, water | 4 | 0.75 | 0.75 | 0.75 | 0.75 |
| 8R0Q_A:261 | SEP | 0.65 | no | 1.21 | symmetry, water | 0 | – | – | – | – |
| 8R4V_A:221 | TPO | 1.00 | no | 1.35 | same_chain | 4 | 1.00 | 1.00 | 0.75 | 1.00 |
| 8RPC_A:526 | PTR | 1.00 | no | 1.15 | same_chain, symmetry, water | 1 | 0.00 | 0.00 | 1.00 | 1.00 |
| 8RRQ_A:525 | PTR | 1.00 | no | 3.01 | same_chain | 2 | 0.00 | 0.50 | 0.50 | 0.50 |
| 8RRQ_A:526 | PTR | 1.00 | no | 3.21 | water | 0 | – | – | – | – |
| 8S85_A:1034 | PTR | 1.00 | no | 2.67 | none | 0 | – | – | – | – |
| 8S85_A:1035 | PTR | 1.00 | no | 2.21 | same_chain | 1 | 1.00 | 1.00 | 0.00 | 1.00 |
| 8SCE_B:342 | TPO | 1.00 | no | 2.94 | same_chain | 3 | 0.67 | 0.33 | 1.00 | 0.67 |
| 8SCE_B:345 | TPO | 1.00 | no | 2.20 | same_chain | 4 | 0.50 | 1.00 | 0.75 | 0.75 |
| 8SCE_B:346 | SEP | 1.00 | no | 2.82 | none | 0 | – | – | – | – |
| 8SF8_A:140 | SEP | 0.93 | no | 2.09 | water | 0 | – | – | – | – |
| 8SF8_A:198 | TPO | 0.97 | no | 1.07 | same_chain, water | 5 | 0.80 | 1.00 | 1.00 | 1.00 |
| 8SF8_A:339 | SEP | 1.00 | no | 1.68 | same_chain, water | 5 | 1.00 | 0.40 | 1.00 | 0.80 |
| 8T2H_A:321 | PTR | 1.00 | no | 1.51 | other_chain, same_chain, water | 4 | 1.00 | 1.00 | 1.00 | 1.00 |
| 8UCC_A:345 | TPO | 1.00 | no | 1.53 | same_chain, water | 2 | 0.50 | 0.50 | 1.00 | 0.50 |
| 8UWN_A:341 | SEP | 1.00 | no | 3.60 | same_chain, water | 3 | 0.33 | 0.00 | 0.33 | 0.00 |
| 8UWN_A:342 | TPO | 1.00 | no | 4.21 | same_chain, water | 2 | 0.00 | 0.00 | 0.50 | 0.00 |
| 8V2F_A:342 | TPO | 1.00 | no | 1.95 | same_chain, water | 3 | 0.67 | 0.67 | 1.00 | 0.67 |
| 8V2F_A:345 | TPO | 1.00 | no | 1.32 | same_chain, water | 4 | 0.75 | 1.00 | 1.00 | 0.50 |
| 8V2F_A:346 | SEP | 1.00 | no | 2.24 | water | 0 | – | – | – | – |
| 8W3X_A:342 | TPO | 1.00 | no | 2.34 | same_chain, water | 1 | 1.00 | 1.00 | 1.00 | 0.00 |
| 8W3X_A:345 | TPO | 1.00 | no | 1.51 | same_chain, water | 3 | 1.00 | 1.00 | 1.00 | 0.67 |
| 8W3X_A:346 | SEP | 1.00 | no | 2.00 | none | 0 | – | – | – | – |
| 8WZN_B:65 | SEP | 1.00 | no | 0.69 | other_chain, same_chain, water | 2 | 0.50 | 0.50 | 1.00 | 1.00 |
| 8X5Z_A:423 | TPO | 1.00 | no | 1.43 | same_chain, water | 4 | 0.50 | 0.50 | 1.00 | 1.00 |
| 8XN8_A:529 | PTR | 1.00 | no | 2.06 | same_chain, water | 6 | 0.50 | 0.50 | 0.67 | 1.00 |
| 9AVW_B:65 | SEP | 1.00 | no | 1.31 | other_chain, same_chain, water | 2 | 0.50 | 0.00 | 0.50 | 0.00 |
| 9BYJ_A:527 | PTR | 1.00 | no | 1.86 | same_chain | 8 | 0.38 | 0.62 | 0.75 | 0.50 |
| 9BZG_A:288 | TPO | 1.00 | no | 1.16 | same_chain, water | 1 | 0.00 | 0.00 | 0.00 | 0.00 |
| 9CJ1_A:182 | PTR | 1.00 | no | 2.10 | same_chain, water | 3 | 0.00 | 0.00 | 0.00 | 0.00 |
| 9D1J_A:218 | SEP | 0.50 | no | 0.93 | same_chain, water | 4 | 0.50 | 1.00 | 1.00 | 1.00 |
| 9HI4_C:37 | SEP | 1.00 | no | 1.36 | same_chain, water | 3 | 1.00 | 1.00 | 1.00 | 1.00 |
| 9IRL_A:530 | PTR | 0.00 | no | 1.25 | same_chain, water | 5 | 1.00 | 1.00 | 0.60 | 1.00 |
| 9KBO_A:249 | SEP | 1.00 | no | 0.94 | same_chain, water | 4 | 0.25 | 0.50 | 0.75 | 0.50 |
| 9KBO_A:250 | TPO | 1.00 | no | 0.90 | same_chain, water | 8 | 0.88 | 1.00 | 0.88 | 1.00 |
| 9KBO_A:253 | TPO | 1.00 | no | 1.08 | same_chain, water | 6 | 0.50 | 0.33 | 0.50 | 0.67 |
| 9KBO_A:256 | SEP | 1.00 | no | 1.07 | same_chain, water | 2 | 1.00 | 0.00 | 0.50 | 1.00 |
| 9NA5_A:342 | TPO | 1.00 | no | 2.93 | symmetry | 0 | – | – | – | – |
| 9NA5_A:345 | TPO | 1.00 | no | 2.10 | same_chain, water | 3 | 0.33 | 0.67 | 0.67 | 0.67 |
| 9NA5_A:346 | SEP | 1.00 | no | 3.03 | same_chain | 2 | 0.00 | 0.00 | 0.00 | 0.00 |
| 9OB4_A:160 | TPO | 1.00 | no | 1.07 | same_chain, water | 5 | 0.80 | 0.80 | 0.80 | 0.80 |
| 9OPK_A:342 | TPO | 1.00 | no | 1.83 | other_chain, same_chain | 3 | 0.67 | 0.67 | 1.00 | 0.67 |
| 9OPK_A:345 | TPO | 1.00 | no | 1.46 | same_chain | 4 | 0.25 | 0.75 | 0.75 | 0.25 |
| 9OPK_A:346 | SEP | 1.00 | no | 2.33 | none | 0 | – | – | – | – |
| 9PC1_E:197 | TPO | 1.00 | no | 0.89 | same_chain, symmetry, water | 4 | 1.00 | 1.00 | 1.00 | 1.00 |
| 9PC1_E:338 | SEP | 1.00 | no | 1.53 | same_chain, water | 5 | 1.00 | 0.80 | 1.00 | 1.00 |
| 9R9K_A:345 | TPO | 1.00 | no | 2.02 | same_chain, water | 6 | 0.50 | 0.67 | 0.50 | 0.50 |
| 9R9K_A:346 | SEP | 1.00 | no | 2.81 | none | 0 | – | – | – | – |
| 9REC_A:139 | SEP | 1.00 | no | 1.37 | same_chain, symmetry, water | 1 | 0.00 | 0.00 | 1.00 | 1.00 |
| 9REC_A:197 | TPO | 1.00 | no | 1.13 | same_chain, water | 5 | 1.00 | 1.00 | 1.00 | 1.00 |
| 9REC_A:338 | SEP | 1.00 | no | 2.16 | same_chain, water | 5 | 0.80 | 0.40 | 1.00 | 1.00 |
| 9RHH_A:409 | SEP | 0.61 | no | 1.39 | same_chain, water | 3 | 0.00 | 0.00 | 0.00 | 0.00 |
| 9RJ4_A:969 | SEP | 1.00 | no | 1.04 | ligand, same_chain, water | 2 | 0.00 | 0.00 | 0.00 | 0.00 |
| 9SE8_A:180 | TPO | 1.00 | no | 0.84 | same_chain, symmetry, water | 3 | 1.00 | 1.00 | 1.00 | 1.00 |
| 9SIV_A:220 | TPO | 1.00 | no | 3.80 | same_chain, water | 1 | 1.00 | 1.00 | 0.00 | 1.00 |
| 9TEC_A:139 | SEP | 0.48 | no | 1.48 | same_chain, symmetry, water | 1 | 1.00 | 0.00 | 1.00 | 1.00 |
| 9TEC_A:197 | TPO | 1.00 | no | 1.12 | same_chain, water | 5 | 1.00 | 1.00 | 1.00 | 1.00 |
| 9TEC_A:338 | SEP | 1.00 | no | 2.31 | same_chain, water | 3 | 0.67 | 0.67 | 1.00 | 1.00 |
| 9UJ2_A:238 | TPO | 1.00 | no | 0.65 | same_chain, water | 7 | 0.86 | 1.00 | 0.71 | 1.00 |
| 9WS3_A:402 | TPO | 1.00 | no | 2.06 | same_chain, water | 2 | 0.50 | 1.00 | 0.50 | 0.50 |
| 9YKI_A:261 | SEP | 1.00 | no | 1.60 | symmetry, water | 0 | – | – | – | – |
| 9Z8K_A:71 | SEP | 0.50 | yes | 1.56 | same_chain | 1 | 0.00 | 0.00 | 0.00 | 0.00 |

## Table S4. Runs per model

Runs stopped by an infrastructure error before the model started were resubmitted once with identical inputs (20 runs); a second failure, or any model error, was final.

| model | chains planned | runs collected | runs succeeded | valid top-ranked predictions | final failures | GPU |
|---|---|---|---|---|---|---|
| Boltz-2 | 63 | 63 | 63 | 63 | 0 | RTX 3090: 63 |
| Chai-1 | 63 | 63 | 63 | 63 | 0 | RTX 3090: 63 |
| Protenix-v1 | 63 | 63 | 63 | 63 | 0 | RTX 3090: 63 |
| OpenFold3 | 63 | 63 | 63 | 63 | 0 | RTX 3090: 63 |

## Table S5. Per-site results of the top-ranked prediction (93 sites)

RMSD: phosphate placement RMSD (Å), as defined in Methods; * marks misplacement (> 2 Å). pLDDT: phosphate pLDDT, as defined in Methods. Only sites where all four models have a valid top-ranked prediction are listed.

| Site | CCD | Boltz-2 RMSD | Boltz-2 pLDDT | Chai-1 RMSD | Chai-1 pLDDT | Protenix-v1 RMSD | Protenix-v1 pLDDT | OpenFold3 RMSD | OpenFold3 pLDDT |
|---|---|---|---|---|---|---|---|---|---|
| 11GV_A:160 | TPO | 0.68 | 70.2 | 0.23 | 77.9 | 0.60 | 89.0 | 0.52 | 70.9 |
| 12WW_A:577 | PTR | 8.79* | 59.5 | 16.66* | 64.6 | 12.40* | 61.7 | 7.57* | 37.6 |
| 12WW_A:647 | PTR | 3.39* | 83.8 | 2.53* | 67.0 | 3.01* | 82.9 | 4.30* | 62.8 |
| 12WW_A:648 | PTR | 1.65 | 90.9 | 2.49* | 72.5 | 1.33 | 86.7 | 1.59 | 67.1 |
| 7SXF_A:279 | PTR | 1.04 | 95.2 | 0.46 | 72.8 | 0.25 | 94.7 | 0.39 | 70.0 |
| 7SXH_A:216 | PTR | 1.50 | 95.9 | 0.92 | 77.3 | 0.55 | 94.5 | 0.47 | 67.8 |
| 7SXJ_A:216 | PTR | 1.72 | 96.0 | 0.57 | 76.8 | 0.31 | 94.6 | 0.52 | 68.7 |
| 7T4U_A:532 | TPO | 0.31 | 93.0 | 0.36 | 73.0 | 0.40 | 90.9 | 0.48 | 74.8 |
| 7ZJO_A:158 | SEP | 1.10 | 95.9 | 0.76 | 82.4 | 0.39 | 93.5 | 0.19 | 80.8 |
| 8BM2_A:1007 | PTR | 1.61 | 93.3 | 1.05 | 73.8 | 1.23 | 86.4 | 1.75 | 68.8 |
| 8BM2_A:1008 | PTR | 1.17 | 95.6 | 1.06 | 71.7 | 1.53 | 86.1 | 2.44* | 68.5 |
| 8BXH_A:1007 | PTR | 1.15 | 92.4 | 0.99 | 74.3 | 1.02 | 86.4 | 0.76 | 68.9 |
| 8BXH_A:1008 | PTR | 1.31 | 94.8 | 1.48 | 73.1 | 1.50 | 86.2 | 2.46* | 68.9 |
| 8C12_AAA:602 | SEP | 0.71 | 91.3 | 0.63 | 78.1 | 0.50 | 92.1 | 0.73 | 76.0 |
| 8C14_A:288 | TPO | 3.00* | 49.6 | 6.66* | 44.1 | 11.30* | 87.7 | 11.09* | 68.4 |
| 8C2Z_A:273 | PTR | 1.63 | 87.7 | 0.25 | 75.0 | 0.34 | 92.2 | 0.27 | 72.0 |
| 8C3G_A:321 | PTR | 1.06 | 88.6 | 0.53 | 76.6 | 0.68 | 91.3 | 0.80 | 72.0 |
| 8C3R_A:321 | PTR | 1.41 | 90.2 | 0.19 | 76.3 | 0.36 | 91.6 | 0.22 | 72.7 |
| 8CNN_A:64 | PTR | 8.13* | 57.5 | 2.77* | 69.7 | 19.79* | 61.4 | 9.76* | 45.2 |
| 8DQT_A:241 | SEP | 1.05 | 95.7 | 0.20 | 79.7 | 0.83 | 81.8 | 0.75 | 68.9 |
| 8G8X_A:1007 | PTR | 1.21 | 94.8 | 0.92 | 73.2 | 1.09 | 84.4 | 1.38 | 69.6 |
| 8G8X_A:1008 | PTR | 1.42 | 96.5 | 1.85 | 72.5 | 1.35 | 85.2 | 1.44 | 69.5 |
| 8I7S_A:393 | PTR | 1.13 | 90.7 | 2.32* | 70.4 | 2.28* | 85.2 | 1.80 | 70.7 |
| 8IKM_B:65 | SEP | 0.87 | 90.2 | 0.65 | 75.6 | 0.50 | 94.9 | 0.72 | 69.2 |
| 8IKM_C:65 | SEP | 1.71 | 73.2 | 1.76 | 62.5 | 2.32* | 85.0 | 1.52 | 66.6 |
| 8JN8_A:530 | PTR | 1.15 | 64.9 | 20.84* | 57.0 | 0.24 | 80.5 | 0.46 | 76.0 |
| 8P1H_A:238 | SEP | 1.33 | 95.5 | 0.65 | 75.6 | 1.72 | 92.7 | 2.06* | 82.0 |
| 8P5G_A:180 | TPO | 0.47 | 96.5 | 0.51 | 82.8 | 0.21 | 90.5 | 0.43 | 71.6 |
| 8P5I_A:180 | TPO | 1.02 | 96.9 | 0.53 | 82.8 | 0.14 | 89.9 | 0.36 | 72.4 |
| 8PAV_A:177 | TPO | 3.11* | 77.7 | 2.24* | 71.2 | 3.23* | 84.3 | 3.08* | 62.7 |
| 8PAV_A:183 | TPO | 0.33 | 90.5 | 0.21 | 77.7 | 0.19 | 91.2 | 0.28 | 73.2 |
| 8R0Q_A:261 | SEP | 0.81 | 98.3 | 0.56 | 80.4 | 1.22 | 81.8 | 1.24 | 75.2 |
| 8R4V_A:221 | TPO | 0.83 | 93.1 | 0.57 | 77.2 | 0.32 | 91.6 | 0.63 | 74.3 |
| 8RPC_A:526 | PTR | 3.89* | 86.9 | 4.99* | 67.4 | 0.75 | 82.7 | 0.42 | 63.6 |
| 8RRQ_A:525 | PTR | 1.76 | 89.9 | 1.67 | 79.4 | 1.23 | 85.1 | 2.11* | 70.0 |
| 8RRQ_A:526 | PTR | 1.74 | 95.9 | 0.87 | 75.4 | 0.63 | 85.9 | 1.55 | 73.7 |
| 8S85_A:1034 | PTR | 1.11 | 98.2 | 1.03 | 73.9 | 1.27 | 84.8 | 0.57 | 70.9 |
| 8S85_A:1035 | PTR | 0.85 | 98.5 | 1.65 | 74.8 | 1.19 | 85.4 | 0.80 | 70.9 |
| 8SCE_B:342 | TPO | 1.68 | 78.0 | 4.67* | 74.4 | 1.27 | 84.2 | 0.68 | 71.9 |
| 8SCE_B:345 | TPO | 1.01 | 91.1 | 0.62 | 76.9 | 0.50 | 83.1 | 0.54 | 75.7 |
| 8SCE_B:346 | SEP | 0.90 | 89.0 | 0.74 | 71.4 | 0.56 | 76.9 | 1.16 | 67.3 |
| 8SF8_A:140 | SEP | 0.62 | 97.9 | 0.32 | 77.0 | 0.36 | 93.4 | 0.43 | 77.9 |
| 8SF8_A:198 | TPO | 1.36 | 92.1 | 0.52 | 75.7 | 0.53 | 96.5 | 0.59 | 79.8 |
| 8SF8_A:339 | SEP | 0.67 | 97.1 | 0.36 | 79.3 | 0.35 | 91.8 | 0.73 | 79.6 |
| 8T2H_A:321 | PTR | 1.10 | 92.3 | 0.61 | 77.1 | 0.59 | 92.1 | 0.76 | 70.7 |
| 8UCC_A:345 | TPO | 1.40 | 91.9 | 0.83 | 75.2 | 0.42 | 82.5 | 0.81 | 70.0 |
| 8UWN_A:341 | SEP | 2.29* | 56.6 | 2.60* | 59.0 | 2.29* | 80.5 | 1.65 | 61.2 |
| 8UWN_A:342 | TPO | 7.16* | 53.9 | 6.29* | 61.4 | 6.13* | 80.7 | 5.54* | 69.9 |
| 8V2F_A:342 | TPO | 0.90 | 78.7 | 0.66 | 75.5 | 0.90 | 88.1 | 0.72 | 71.7 |
| 8V2F_A:345 | TPO | 0.83 | 91.1 | 0.56 | 70.0 | 0.28 | 83.8 | 1.26 | 74.0 |
| 8V2F_A:346 | SEP | 0.94 | 87.5 | 0.90 | 64.6 | 0.49 | 78.0 | 0.39 | 62.7 |
| 8W3X_A:342 | TPO | 1.02 | 79.3 | 0.44 | 75.1 | 1.13 | 87.9 | 0.96 | 71.8 |
| 8W3X_A:345 | TPO | 0.86 | 91.3 | 0.64 | 71.7 | 0.26 | 84.2 | 1.09 | 74.6 |
| 8W3X_A:346 | SEP | 0.46 | 87.7 | 0.35 | 67.0 | 0.57 | 78.2 | 1.64 | 65.0 |
| 8WZN_B:65 | SEP | 0.70 | 90.4 | 0.59 | 74.6 | 1.04 | 92.3 | 0.57 | 70.5 |
| 8X5Z_A:423 | TPO | 0.47 | 89.4 | 0.20 | 76.6 | 0.22 | 91.8 | 0.47 | 73.9 |
| 8XN8_A:529 | PTR | 1.07 | 75.4 | 1.59 | 68.5 | 0.26 | 78.3 | 0.42 | 78.4 |
| 9AVW_B:65 | SEP | 0.92 | 77.7 | 1.04 | 74.0 | 0.27 | 86.3 | 0.98 | 69.7 |
| 9BYJ_A:527 | PTR | 1.21 | 79.9 | 0.60 | 73.9 | 0.51 | 84.8 | 0.46 | 79.4 |
| 9BZG_A:288 | TPO | 8.57* | 42.5 | 7.44* | 48.8 | 12.44* | 84.4 | 12.15* | 70.0 |
| 9CJ1_A:182 | PTR | 7.03* | 71.9 | 3.80* | 33.9 | 6.84* | 83.4 | 13.45* | 56.1 |
| 9D1J_A:218 | SEP | 1.15 | 96.6 | 0.71 | 76.2 | 0.70 | 91.0 | 0.76 | 79.4 |
| 9HI4_C:37 | SEP | 0.79 | 90.1 | 1.35 | 78.4 | 0.85 | 91.6 | 0.99 | 78.8 |
| 9IRL_A:530 | PTR | 1.48 | 77.4 | 1.66 | 69.9 | 1.39 | 81.6 | 0.94 | 78.2 |
| 9KBO_A:249 | SEP | 2.06* | 76.2 | 1.51 | 65.7 | 0.63 | 88.2 | 1.67 | 77.8 |
| 9KBO_A:250 | TPO | 1.03 | 80.5 | 0.39 | 69.7 | 0.52 | 92.3 | 0.45 | 81.9 |
| 9KBO_A:253 | TPO | 0.67 | 90.7 | 1.15 | 71.0 | 1.32 | 93.4 | 0.95 | 82.1 |
| 9KBO_A:256 | SEP | 1.37 | 93.3 | 3.93* | 65.3 | 0.65 | 82.0 | 1.19 | 75.2 |
| 9NA5_A:342 | TPO | 3.63* | 80.9 | 5.33* | 73.3 | 3.79* | 89.9 | 3.55* | 72.7 |
| 9NA5_A:345 | TPO | 1.10 | 92.9 | 0.58 | 76.2 | 0.68 | 86.1 | 0.75 | 75.2 |
| 9NA5_A:346 | SEP | 1.44 | 90.6 | 1.31 | 70.0 | 1.12 | 80.6 | 1.09 | 65.5 |
| 9OB4_A:160 | TPO | 0.78 | 49.3 | 0.34 | 76.6 | 0.95 | 87.3 | 0.43 | 71.5 |
| 9OPK_A:342 | TPO | 0.87 | 79.1 | 1.79 | 74.0 | 0.80 | 89.0 | 0.87 | 73.0 |
| 9OPK_A:345 | TPO | 1.51 | 91.8 | 1.08 | 75.9 | 0.71 | 85.1 | 1.10 | 75.3 |
| 9OPK_A:346 | SEP | 1.18 | 89.6 | 1.81 | 68.8 | 1.05 | 79.6 | 0.71 | 65.6 |
| 9PC1_E:197 | TPO | 0.68 | 91.7 | 0.60 | 74.4 | 0.64 | 95.8 | 0.60 | 78.5 |
| 9PC1_E:338 | SEP | 1.04 | 95.7 | 0.28 | 77.4 | 0.29 | 91.1 | 0.23 | 78.6 |
| 9R9K_A:345 | TPO | 1.00 | 88.1 | 0.90 | 75.1 | 0.28 | 80.9 | 0.60 | 73.8 |
| 9R9K_A:346 | SEP | 1.58 | 86.2 | 1.13 | 70.7 | 1.53 | 74.8 | 1.03 | 64.2 |
| 9REC_A:139 | SEP | 1.00 | 98.2 | 0.64 | 76.2 | 0.19 | 93.5 | 0.21 | 77.0 |
| 9REC_A:197 | TPO | 0.69 | 92.8 | 0.20 | 74.7 | 0.09 | 96.5 | 0.17 | 79.1 |
| 9REC_A:338 | SEP | 0.22 | 98.2 | 0.43 | 78.5 | 0.25 | 91.8 | 0.36 | 79.8 |
| 9RHH_A:409 | SEP | 7.81* | 52.4 | 2.04* | 46.0 | 5.44* | 57.3 | 6.46* | 31.4 |
| 9RJ4_A:969 | SEP | 10.98* | 64.6 | 5.53* | 45.3 | 9.90* | 71.1 | 13.70* | 45.3 |
| 9SE8_A:180 | TPO | 0.42 | 97.1 | 0.70 | 81.6 | 0.21 | 89.7 | 0.19 | 71.9 |
| 9SIV_A:220 | TPO | 1.24 | 84.2 | 0.65 | 69.5 | 2.99* | 81.2 | 1.20 | 69.9 |
| 9TEC_A:139 | SEP | 0.54 | 97.5 | 0.51 | 75.3 | 0.27 | 93.0 | 0.42 | 77.0 |
| 9TEC_A:197 | TPO | 0.37 | 93.2 | 0.19 | 74.7 | 0.05 | 95.7 | 0.12 | 77.8 |
| 9TEC_A:338 | SEP | 0.57 | 97.8 | 0.53 | 77.3 | 0.24 | 90.7 | 0.27 | 77.2 |
| 9UJ2_A:238 | TPO | 1.01 | 86.0 | 0.17 | 77.4 | 0.25 | 94.8 | 0.22 | 83.7 |
| 9WS3_A:402 | TPO | 0.87 | 88.2 | 0.87 | 75.5 | 0.91 | 89.3 | 0.85 | 74.8 |
| 9YKI_A:261 | SEP | 1.04 | 97.9 | 0.70 | 79.4 | 2.40* | 82.5 | 1.58 | 73.8 |
| 9Z8K_A:71 | SEP | 1.98 | 67.7 | 4.31* | 55.1 | 3.22* | 62.6 | 2.33* | 57.3 |

## Table S6. Sites with a mean phosphate pLDDT of 90 or higher (in-sample; exploratory)

The cut of 90 was not in the analysis plan. Upper bounds are one-sided 95% bounds for a count of zero, 1 − 0.05^(1/n), with n the number of clusters (probability that a cluster contains a misplaced site) or the number of sites (site-level rate if sites are treated as independent).

| Model | Sites ≥ 90 | Misplaced | Clusters | Upper bound, clusters | Upper bound, sites |
|---|---|---|---|---|---|
| Boltz-2 | 52 | 0 | 8 | 31% | 6% |
| Chai-1 | 0 | 0 | – | – | – |
| Protenix-v1 | 33 | 0 | 8 | 31% | 9% |
| OpenFold3 | 0 | 0 | – | – | – |

## Figure S1. Terminal P–O bond lengths of the crystal and predicted phosphate groups (exploratory)

![](fig/figS1_po_bonds.png)

Histograms of the three terminal P–O bond lengths of each of the 93 phosphate groups (279 bonds per panel) in the crystal structures and in the top-ranked prediction of each model, as written in the output files. The shaded band (1.40–1.65 Å) is the range used to call a group distorted (scripts/v2_d3.py, v2_d4.py).
