## Supporting Information: analysis archive (inputs, per-site results, scripts, top-ranked structures) for "Distorted Phosphate Groups in Boltz-2 Predictions: A Benchmark of Four Co-Folding Models on Kinase-Rich Phosphoprotein Crystal Structures": RERUN_PLAN.md

# PTM placement v2 rerun: execution plan

Written 2026-11-16, before any v2 result exists. It answers Gabe's review of v1.4: "Chai-1 lost 28% of
chains to container/GPU errors, Protenix is missing entirely, chai-lab version unrecorded, one
diffusion sample… so rerun those or cut the comparison and publish the benchmark-design paper."

The user approved the following on 2026-11-16: RTX 3090 only, full deposited sequences, TRS tool
updates, and the full batch. Everything below is fixed now. A result cannot change it. Any change
after the first non-smoke submit goes into a dated "Deviations" section at the end, with the reason.

Work directory: `~/ptm-valid` (scripts, data). Progress goes to `~/ptm-valid/STATE_v2.json`.
Outputs go to `s3://omic/mahdi/ptm-valid-v2/<model>/out/<case>/`. v1.4 data is never touched.
Nothing leaves the machine: no Slack, no push, no preprint. The user reviews the result.

## Diagnosis behind the rerun (Loki namespace `experiments`, 2026-11-15 10:00-17:00 UTC)

The GPU pool has GTX 1070 (node24, sm_61), RTX 3090 (node25, node34, sm_86), RTX 6000 Ada 48 GB
(node31, sm_89) and RTX 5060 Ti 16 GB (node22, sm_120).
- **Chai-1, 31 failed chains.** All 31 tasks died on the GTX 1070 node with "CUDA error: no kernel
  image is available". The image is torch 2.7.1 cu128, which has no sm_61 kernels. The failures
  were not OOM and not MSA. v1.4 recorded a cause for only 13 of them, and called 2 of those
  storage errors, which was wrong.
- **Protenix.** The image is cu126 (sm_50 to sm_90). The smoke landed on the 5060 Ti and died. It
  has never succeeded.
- **v1.4 successes** also ran on mixed cards, and the card was not logged per run.

## Fixed design

| item | v1.4 | v2 |
|---|---|---|
| models | Boltz-2, Chai-1, OpenFold3 (Protenix failed) | Boltz-2, Chai-1, Protenix-v1, OpenFold3 |
| cases | 110 chains (9UJ2_B dropped, broken input) | the same 110 chains. 9UJ2_B stays out |
| sequence | modelled residues only (gaps fused) | full deposited entity sequence (`entity_poly_seq`). Median 310 residues, max 570. No case leaves the 50-600 window |
| residue mapping | index in the crystal polymer | `label_seq_id` (1-based entity index) everywhere: inputs, validation, scoring |
| GPU | whatever the pod got | RTX 3090 only, enforced twice (see below). Card name and UUID logged per run |
| samples | 1 | 5 diffusion samples, 1 seed, all models |
| scored sample | the one sample | each model's own top-ranked sample. Never best-by-error. Spread over the 5 samples is reported as secondary |
| MSA | ColabFold server (Protenix tool default: its own server) | ColabFold server for all four if the Protenix tool supports it; otherwise the difference is stated in Methods |
| versions | chai-lab unrecorded | gitea commit + image digest + package versions in every run log. Tools frozen at batch start |
| homology | 2023-06-01 cutoff only | both cutoffs: 2023-06-01 (Boltz-2) and 2021-09-30 (Chai-1, Protenix, OpenFold3), on the v2 sequences |

### 3090-only enforcement
1. **Pin.** Each tool gets a `params.node_hosts` option (default empty, so other users of the tool
   see no change). When set, the task carries a `pod` `affinity` with a required node-affinity rule
   `kubernetes.io/hostname In [k8s-node25, k8s-node34]` (Nextflow `pod` directive, `affinity`
   option). WES's own `gpu=yes` selector still applies.
2. **Guard.** Each task reads `nvidia-smi --query-gpu=name`. When `params.require_gpu` is set and the
   name does not contain it, the task exits 75 before running the model. A run on any other card
   cannot produce a result.
3. **Proof.** One smoke per model. If no task starts within 30 minutes while the 3090s are free,
   the selector is wrong: stop the smoke and write a blocker. Never guess a different label.

### Failure rules (fixed now)
- Exit 75 (wrong card): Nextflow retries up to 3 times. With the pin, this should never fire.
- GPU OOM on the 3090: retry the run once with the same settings. If it fails again, it is a final
  failure for that model. There is no fallback to the 48 GB card and no reduction in samples.
- Any other failure: diagnose with `wes_diagnose_run` / `experiment_failure`. Retry once only if the
  cause is infrastructure (pod eviction, MSA server timeout, S3), never for a model error.
- A failed submit is never re-sent blind. The run name is searched first (`wes_list_runs`).
- **Primary analysis is paired:** only chains on which all four models produce a valid top-ranked
  prediction. Per-model numbers on all of each model's own successes are secondary. Every final
  failure is listed with its cause.

## Stages

| # | Stage | Done when |
|---|---|---|
| A | **v2 inputs + scorer.** New `scripts/v2_inputs.py` writes full-sequence inputs for all 4 models to `data/v2/inputs/<model>/`. `score.py` and validation map sites by `label_seq_id`. | Regression test: the new scorer, run on the v1.4 Boltz-2 predictions with the v1.4 mapping, reproduces v1.4 `place_rmsd` for every site to 0.01 A |
| B | **Tool updates in TRS** (boltz2_yaml, chai_lab_fasta, protenix, openfold_3): pin + guard options, version/digest/GPU logging. Each write is read back. | 4 tools updated, read-back matches |
| C | **Smokes.** One case (11GV_A), 5 samples, on each model, pinned. | Each smoke SUCCEEDED on an RTX 3090 (gpu.txt). Its output passes validation. The top-ranked sample file and field are identified from the real output and written into the collectors |
| D | **Freeze.** Record each tool's gitea commit and image digest in `data/v2/frozen.json`. Commit this plan. No tool edits after this point. | commit exists |
| E | **Batch.** 440 runs (4 models x 110). One global cap of **4 runs in flight across all models** (2 cards). Order: interleaved by case, so a partial batch still gives paired data. An automation checks every 20 min, tops up, applies the failure rules. | every run terminal, failures handled once |
| F | **Collect + score.** Validate each prediction (full sequence match, phosphate atoms present), take the top-ranked sample, score all 5 for the spread. | `data/v2/<model>/results.json` for 4 models |
| G | **Homology on v2 sequences**, both cutoffs (CPU, runs during E). | `data/v2/homology.json` |
| H | **Analysis + manuscript v2.** Paired analysis, bootstrap by case, discordant-pair sign tests between models (never marginal rates). Every number generated from data. v1.4 vs v2 differences explained. | draft built, `CLAIMS.md` all checked, user notified |

## Cost and time

Observed 1-sample task times in v1.4: Boltz-2 median 2.4 min, Chai-1 3.7 min, OpenFold3 4.5 min.
With 5 samples, estimate 2-3x. 440 runs is about 30-70 GPU-hours, so 1-1.5 days wall time on
the two 3090s, longer if other users hold them. A cap of 4 in flight means at most 2 pods wait.

## Smoke findings (2026-11-16, before the batch)

- All 4 smokes (case 11GV_A, 5 samples) SUCCEEDED on an RTX 3090 (node25 and node34). All 20
  samples were valid and scored. This is Protenix's first successful run.
- Protenix with `msa_server_mode colabfold` failed: "No such file … bfd.mgnify30.metaeuk30.smag30.a3m".
  Protenix therefore uses its own MSA server. The other three use ColabFold. Methods must say so.
- Top-ranked sample: Boltz `model_0` (written sorted by `confidence_score`); Chai `ranking.json[0]`
  (`aggregate_score`); Protenix max `ranking_score`; OpenFold3 max `sample_ranking_score`.
- OpenFold3 draws its own seed per run. The seed is recorded from the output path.
- Frozen commits (`~/ptm-valid/data/v2/frozen.json`): boltz2_yaml 783dafba, chai_lab_fasta 42af984e,
  protenix d7b8e5f5, openfold_3 4425809d. The batch submits by commit SHA.
- Homology on the v2 sequences gives the same bins at both cutoffs: <=30% 4, 30-90% 10, >90% 96.

## Deviations

### 2026-11-17 ~16:00 CET: one chain per unique full sequence (110 -> 63 chains)

- **What:** the evaluation set is cut from 110 to 63 chains, one per unique full deposited sequence. The rule is:
  lowest resolution value, then most phosphosites, then chain name. It was fixed without looking at any result.
  Kept and dropped chains are listed in `~/ptm-valid/data/v2/dedup.json`, and the 110-chain list stays in
  `data/v2/cases_all110.json`.
- **Why:** the v1.4 rule "one chain per unique sequence" was applied to the modelled residues. With the full
  sequences fixed above, 47 of the 110 chains became exact copies of another chain, mostly copies from the same
  entry (7ZJO A-D, 9KBO A-D, ...). The copies are the same model input. Counting them as independent units
  makes the bootstrap CIs too narrow. The internal audit on 2026-11-17 found this, and the user chose the fast route.
- **Effect:** runs already done for dropped chains are kept on S3 but are not analysed. 144 of the planned runs
  are left instead of about 273. Every other part of the fixed design is unchanged.

### 2026-11-17: training cutoff for Chai-1

- Chai-1's cutoff is 12 January 2021 (v1.4 ref 5). It is not 2021-09-30 as written under Fixed design above.
  No third homology search was run. The 2021-09-30 search is applied to Chai-1, and the Methods state it as an
  upper bound on Chai-1's homology.


### 2026-11-18: analyses added after review of the complete results (not in the fixed design)

Added after the multi-AI JCIM review (GPT-6.1, Claude Code, Codex; review/multi_ai/2026-11-18_*). Each is
labelled in the manuscript as added after review. None changes a primary result.
- A1 `scripts/v2_baseline.py`: AUROC of phosphate pLDDT vs residue CA, backbone, local-environment (12 A) and
  chain pLDDT, paired chain-bootstrap differences; local backbone CA RMSD. Finding: Boltz-2 writes per-residue
  pLDDT (phosphate pLDDT = residue pLDDT); phosphate pLDDT beats chain pLDDT for all four models, not the residue CA.
- A2 `scripts/v2_continuous.py`: MMseqs2 clusters at 30% id / 50% cov (13 clusters; largest 28 and 21 chains);
  cluster sign-flip tests of continuous error (mean and median) and of 2.0 A discordance; cluster-bootstrap
  sensitivity CIs for misplacement rate and AUROC; oxygen vs phosphorus error. Finding: Boltz-2 higher error at
  63-66 of 93 sites, in the oxygens; cluster tests P 0.02-0.82, not established. AUROC cluster lower bound >= 0.57.
- A4 `scripts/v2_robust.py` (overnight round 1, after review 2026-11-18_0151): the 13 sequence clusters became the
  resampling unit for the CIs in the abstract and Table 3 (chain bootstrap, as planned, kept as sensitivity in
  Table 10); exact one-sided 95% upper bounds for the zero-event pLDDT >= 90 counts with clusters as units (31%);
  the pLDDT 90 cut is stated as not prespecified. Contact recovery redefined as same-chain crystal contacts with the
  same label_seq residue and atom (17 of 93 sites have none). Crystal reference quality (occupancy < 1: 8 sites,
  altloc: 1, phosphate B > 2x chain median CA B: 35) and crystal environment (22 partner-dependent sites: other
  chain 9, ligand/ion 1, symmetry mate 12) with misplacement and AUROC excluding each group (Table 10). Finding:
  high-B sites hold 8-10 of 14-19 misplaced sites per model; excluding partner-dependent sites leaves AUROC 0.81-0.97.
  No reruns; computed from saved structures and crystal files.
- A5 (overnight round 2, after review 2026-11-18_0204): Table 8 differences recomputed with clusters as the
  resampling unit (v2_robust.py baseline_cluster; backbone column added); phosphate vs local-environment pLDDT no
  longer has a CI above zero for any model, phosphate vs chain still does for all four. Protein families per cluster
  (Table S3: 45 UniProt entries, 52 of 63 chains protein kinases, all 49 chains of the two largest clusters) and
  per-site reference quality/environment (Table S4). Inference settings stated from the frozen workflows. All
  exploratory analyses listed once in Statistical Analysis and marked in Tables 7-10.
- A7 (overnight round 4, after review 2026-11-18_0224): Chai-1 phosphorylated-homologue labels at its own cutoff
  (2021-01-12; hits from the 2021-09-30 search restricted to entries released by then; 76 of 93 sites; Table 7 Chai-1
  row recomputed). Zero-event bound stated as a bound on the cluster-level event probability; superposition set size
  (min 5, median 19 CA); sign-flip floors per cluster count; cluster-weighted rates and Boltz-2 >1 A in Discussion.
- A8 (overnight round 5, after review 2026-11-18_0234): AUROC over all five samples (0.82-0.92) and on the
  lowest-ranked valid sample of each run (0.80-0.94), to check that the association does not come from selection
  by the ranking score; deduplication groups with different modified positions (1 of 26, kept chain carries all).
  Table 2 (runs per model) moved to SI Table S5, main tables renumbered; GPU-pinning detail cut. Abstract and
  Conclusions no longer carry the post hoc pLDDT >= 90 counts; OpenFold3 stratified AUROC wording corrected.
- A9 (day round D1, 2026-11-18, R6 daytime list; scripts/v2_extras.py -> paper/v2/extras_numbers.json, exploratory):
  count of cluster-bootstrap resamples with undefined AUROC (2, 2, 0, 1 of 10,000; dropped); joint high-quality
  subset (occupancy 1, no altloc, relative B <= 2, no partner: 33 sites, 6 clusters; 1-4 misplaced per model);
  Figure 3 (ROC curves; per-cluster mean phosphate pLDDT vs misplacement rate). pLDDT >= 90 counts moved to SI
  Table S6. Text: env-pLDDT CI lower bound exactly 0 for Boltz-2 stated; table references in first-mention order;
  Table 9 caption separated; per-model Spearman values with true minus signs; "misplaced (placement error above
  2.0 A)" used throughout; coverage defined as MMseqs2 qcov; literature-search scope (14 Nov 2026) and why
  AlphaFold 3 was not run; Fellinger reference described as a data and code record; OpenFold3 0.4.2 package vs
  0.4.0 record noted; Discussion repetition trimmed.
- A10 (day round D2, 2026-11-18, after review 2026-11-18_1109; scripts/v2_d2.py -> paper/v2/d2_numbers.json, exploratory):
  hydroxyl-oxygen control: OG/OG1/OH of 2,560 unmodified Ser/Thr/Tyr in the same 63 chains vs the ester oxygen of
  the 93 phosphosites, local superposition (CA within 12 A of the crystal oxygen), error > 2.0 A; misplaced 12-13%
  vs 13-19%; pLDDT AUROC 0.83-0.86 (unmodified) vs 0.83-0.95, so the association is not phospho-specific (Abstract,
  Discussion, Conclusions now say so). Superposition sensitivity of the phosphate RMSD: 8 A, 16 A, whole chain
  (16 A: 1-3 sites per model reclassified; whole chain: 18-25 misplaced, AUROC 0.76-0.88). Minimum split of the
  2.0 A sign test for P < 0.05 (7-0 at 7 discordant, 10-1 at 11). Holm over all 46 model-comparison and homology
  P values: smallest adjusted P 0.77. Text: Discussion opener states the protocol differences and one seed;
  "The main finding is" and "In conclusion," removed; AlphaFold 3 limitation in Discussion and Conclusions.
- A11 (day round D3, 2026-11-18, after review 2026-11-18_1140; scripts/v2_d3.py -> paper/v2/d3_numbers.json, exploratory):
  Dataset flow recomputed from the saved selection files: 504 entries -> 896 protein entities -> 605 with 50-600
  residues -> 210 unique sequences -> the 120 with the best resolution (<= 2.09 A; the other 90 were not used, a cap
  inherited from the 2026-11-13 kill-test selection) -> 111 chains in 63 entries with a fully modeled phosphate ->
  110 -> 63 after dedup. Now stated in Dataset Construction with the bias toward well-resolved structures and
  ordered phosphates. Residue-frame error decomposition (N, CA, C of residues i-1..i+1): 10-15 of the misplaced
  sites per model are side-chain-driven, 2-6 backbone-driven. Phosphate geometry: Boltz-2 distorted groups at 60 of
  93 sites (terminal P-O down to 0.12 A; 49 at sites under 2.0 A), Chai-1 2, Protenix-v1 2, OpenFold3 0, crystal 3.
  Matched hydroxyl control (unmodified residues reweighted to the phosphosite distribution over residue type x local
  backbone error <= 1 / > 1 A): AUROC 0.85-0.86; difference CI above zero for Chai-1 only. Text: sentences flagged
  OVERSTATE/PROCESS/UNCLEAR in review 1140 rewritten (control wording, "For a user" line, literature-search
  narration, frozen-by-commit, MSA-server reason, analysis-plan file name, permutation wording), 2.0 A cut rationale,
  duplicate median-pLDDT sentence removed from the Discussion, AF3 removed from Conclusions (kept in Discussion).
- A12 (day round D4, 2026-11-18, after review 2026-11-18_1205; scripts/v2_d4.py -> paper/v2/d4_numbers.json, exploratory):
  Dataset flow detail: unique sequences ordered by resolution then shorter length, top 120 kept (pilot-analysis size,
  fixed before any prediction); 3 sequences at exactly 2.09 A, 2 kept and 1 not by that order. The 109 entries of
  the 120 sequences all had a fully modeled SEP/TPO/PTR, but in 44 only on chains < 50 aa (bound peptides), 1 only on a
  chain > 600 aa, 1 excluded by length or mapping -> 111 chains in 63 entries. Boltz-2 geometry: 43 of 279 terminal
  P-O bonds < 1.0 A (Figure S1), median residue pLDDT 90.5 distorted vs 90.6 intact; P-atom-only misplacement 13
  sites (all also misplaced by RMSD), AUROC 0.94; steering potentials off named as a possible, untested cause.
  Cross-tab of residue-frame vs local Ca RMSD (> 1 A at 11/14, 16/19, 13/17, 12/16 misplaced sites): "most
  misplacement lay in the side chain" withdrawn, Table 12 columns relabelled as the frame test. Superposition-free
  P-atom lDDT over Ca within 15 A: Spearman with placement RMSD -0.70 to -0.79; with phosphate pLDDT 0.44-0.61 (cluster
  CI > 0 for all). Stratified AUROC CIs added; control sample n (63 chains, 13 clusters, not independent) stated.
  Text: review-1205 OVERSTATE/PROCESS/UNCLEAR/AI_TONE sentences rewritten (novelty claim, "no statistically
  detectable difference", kinase count in abstract, cutoff wording, 2.09 A in Discussion, plan history, GPU in
  Results, "Every number ..." in AI-tools statement, point-estimate AUROC, 0.00 lower bound, descriptive samples).
- A13 (day round D5, 2026-11-18, after review 2026-11-18_1227; scripts/v2_d5.py -> paper/v2/d5_numbers.json, exploratory):
  Boltz-2 output check: every SEP/TPO/PTR record in all 5 samples had standard atom names (P, O1P-O3P, ester O),
  10/11/16 atoms, no duplicates; distorted group in >= 1 sample at 83 of 93 sites, in all 5 at 43 (64% of samples);
  unmodified Ser/Thr/Tyr/Asp/Glu side-chain C-O bonds (8,010 per model) all within 1.15-1.55 A for all four models ->
  distortion specific to the phosphate group, not an atom-labeling error; steering potentials stated as a setting,
  not a cause. PPV and sensitivity of pLDDT < 70 (and < 80) per model, in-sample and descriptive (scales differ).
  Text: Discussion side-chain sentence replaced (both reviewers ERROR), "usually came with" softened, superposition-set
  Ca error renamed (distinct from local backbone error i-2..i+2), lDDT defined, 9UJ2_B cause (input-building error,
  position 234 on a 184-residue sequence), Supporting Information paragraph, Table 1 renamed, review-1227 PROCESS/
  UNCLEAR/AI_TONE sentences rewritten, deposit "before publication".
- A14 (day round D6, 2026-11-18, after review 2026-11-18_1249; scripts/v2_d6.py -> paper/v2/d6_numbers.json, exploratory):
  ranking-score selection check: one valid sample drawn at random per run (seed 0), AUROC of phosphate pLDDT with
  cluster CI, and its spread over 1,000 random draws; how often the top-ranked sample also had the highest site pLDDT;
  leave-one-cluster-out AUROC range and clusters with misplaced sites. No model rerun.
  Text: Methods residue-frame split stated neutrally (no side-chain/backbone attribution), RCSB count date explained
  (16 Nov search, 13 Nov retrieval), unmodified side-chain sentence limited to what was examined, OpenFold3 recycling
  and diffusion steps = preset defaults, sign test called descriptive (cluster sign-flip accounts for dependence),
  matched-control difference named, P-atom criterion stated, review-1249 PROCESS/UNCLEAR/OVERSTATE sentences rewritten.
- A15 (day round D7, 2026-11-18, after review 2026-11-18_1313; scripts/v2_d7.py -> paper/v2/d7_numbers.json, check only):
  cause of the 9UJ2_B exclusion read from saved files: the pilot input builder wrote the modified cysteine OCY (blank
  one-letter code in gemmi) as a space at position 185 of the 242-residue input, so readers stopped at 184 residues and
  TPO 234 fell outside; entity sequence otherwise identical to 9UJ2_A (CME at the same position); no other pilot input
  (111) and no v2 input (110) has a non-letter character. No model rerun.
  Text: Results/Discussion use "superposition-set Ca error" for the counts and the within-1 A AUROC; Discussion states
  the matched-control result (Chai-1 only) and "comparability of pLDDT scales not established"; selection-independent
  random-sample check named in Statistical Analysis and Discussion; matched-control numerator = ester-oxygen AUROC;
  "not shown to be specific"; atom-labeling sentence limited to output records; "in this workflow"; nominal P values
  no longer singled out (none below 0.05 after Holm); RCSB timing narration removed; power caveat in Introduction.
- D8 (day round D8, 2026-11-18, after review 2026-11-18_1339; text only, no new analysis, no rerun): random-sample
  check worded as "unlikely to account for it"; Boltz-2 atom-record sentence limited to what was checked; regeneration
  scope (statistics from per-run results; predicted structures not archived; Boltz-2 not exactly rerunnable, no fixed
  seed); 9UJ2_B sentence shortened; 2.09 A tie stated plainly; sign-test sentence split; 2.0 A criterion cited
  (AlphaFold 3, PoseBusters); Discussion repeat of marginal-rate sentence dropped; threshold sentence merged; lDDT
  "does not depend on the local superposition"; OpenFold3 0.4.2 run vs 0.4.0 cited record noted; model availability
  and platform sentences clarified.
