## Supporting Information: analysis archive (inputs, per-site results, scripts, top-ranked structures) for "Distorted Phosphate Groups in Boltz-2 Predictions: A Benchmark of Four Co-Folding Models on Kinase-Rich Phosphoprotein Crystal Structures": v2_analyze.py

```
#!/usr/bin/env python3
"""Plan stage H (analysis). Reads data/v2/<model>/results.json, cases.json, homology.json,
frozen.json (and seen.json if present) and writes paper/v2/numbers.json + paper/v2/fig/*.png.
Every number in the v2 manuscript comes from numbers.json.

Primary analysis is PAIRED: only chains on which all four models have a valid top-ranked
prediction. A site is (case, seqid, comp). Misplaced = place_rmsd > 2 A.
Uncertainty: bootstrap resampled by CASE (sites in one chain are not independent), 10,000 resamples.
Model comparison: discordant site pairs + exact two-sided sign test (binomial), never marginal rates.
"""
import json, random, statistics, sys
from itertools import combinations
from pathlib import Path
import numpy as np
from scipy.stats import binomtest
import matplotlib
matplotlib.use("Agg")
import matplotlib.pyplot as plt

ROOT = Path(__file__).resolve().parent.parent
V2, P = ROOT / "data/v2", ROOT / "paper/v2"
FIG = P / "fig"
MODELS = ["boltz", "chai", "protenix", "openfold_3"]
LABEL = {"boltz": "Boltz-2", "chai": "Chai-1", "protenix": "Protenix", "openfold_3": "OpenFold3"}
MIS = 2.0
B = 10000
N_PLANNED = len(json.loads((Path(__file__).resolve().parent.parent / "data/v2/cases.json").read_text()))  # 63 after dedup (RERUN_PLAN Deviations)
HOM_BINS = [("le30", 0.0, 0.30), ("30to90", 0.30, 0.90), ("gt90", 0.90, 1.01)]


def auroc(scores, labels):
    """P(pLDDT of a misplaced site < pLDDT of a well-placed one); 0.5 = no signal."""
    pos = [s for s, l in zip(scores, labels) if l]; neg = [s for s, l in zip(scores, labels) if not l]
    if not pos or not neg:
        return None
    return sum((p < n) + 0.5 * (p == n) for p in pos for n in neg) / (len(pos) * len(neg))


def boot(by_case, fn, seed=0):
    rng = random.Random(seed)
    keys = list(by_case)
    if not keys:
        return None
    vals = []
    for _ in range(B):
        v = fn([s for k in (rng.choice(keys) for _ in keys) for s in by_case[k]])
        if v is not None:
            vals.append(v)
    return [round(float(np.percentile(vals, 2.5)), 3), round(float(np.percentile(vals, 97.5)), 3)] if vals else None


def r(v, d=3):
    return None if v is None else round(float(v), d)


def frac_mis(ss):
    return sum(x["mis"] for x in ss) / len(ss) if ss else None


def med(key):
    return lambda ss: (statistics.median(v) if (v := [x[key] for x in ss if x.get(key) is not None]) else None)


def main():
    cases = {c["name"]: c for c in json.loads((V2 / "cases.json").read_text())}
    hom = json.loads((V2 / "homology.json").read_text())
    frozen = json.loads((V2 / "frozen.json").read_text())
    seen_path = V2 / "seen_full.json" if (V2 / "seen_full.json").exists() else V2 / "seen.json"
    seen = json.loads(seen_path.read_text()) if seen_path.exists() else None
    res = {m: json.loads(f.read_text()) if (f := V2 / m / "results.json").exists() else {} for m in MODELS}
    res = {m: {c: r for c, r in res[m].items() if c in cases} for m in MODELS}  # drop deduplicated chains (dedup.json)

    def top_sites(m, case):
        rec = res[m].get(case)
        if not rec or not rec.get("top_valid"):
            return None
        return {(s["seqid"], s["comp"]): s for s in rec["samples"][0]["sites"] if s.get("place_rmsd") is not None}

    paired_cases = sorted(c for c in cases if all(top_sites(m, c) is not None for m in MODELS))
    # sites scored by all four models on the paired chains
    site_rows = []  # one row per site, per-model values
    for c in paired_cases:
        per = {m: top_sites(m, c) for m in MODELS}
        for key in sorted(set.intersection(*(set(v) for v in per.values()))):
            row = {"case": c, "seqid": key[0], "comp": key[1],
                   "hom": {cut: (hom.get(c) or {}).get(cut, {}).get("score") for cut in ("2023-06-01", "2021-09-30")}}
            for m in MODELS:
                s = per[m][key]
                row[m] = {"place_rmsd": s["place_rmsd"], "mis": s["place_rmsd"] > MIS, "plddt": s.get("plddt"),
                          "contacts_kept": s.get("contacts_kept"), "p_dev": s.get("p_dev")}
            site_rows.append(row)

    n_done = {m: sum(1 for v in res[m].values() if v["state"] in ("SUCCEEDED", "COMPLETE")) for m in MODELS}
    complete = all(len(res[m]) == N_PLANNED for m in MODELS)
    N = {"status": "COMPLETE" if complete else f"PARTIAL ({len(paired_cases)} chains)",
         "n_chains_planned": N_PLANNED, "n_runs_planned": N_PLANNED * len(MODELS),
         "n_runs_collected": {m: len(res[m]) for m in MODELS},
         "n_runs_succeeded": n_done,
         "n_top_valid": {m: sum(1 for v in res[m].values() if v.get("top_valid")) for m in MODELS},
         "n_paired_chains": len(paired_cases), "n_paired_sites": len(site_rows),
         "paired_by_comp": {k: sum(1 for x in site_rows if x["comp"] == k) for k in ("SEP", "TPO", "PTR")},
         "mis_threshold_A": MIS, "bootstrap_resamples": B, "bootstrap_unit": "case (chain)",
         "n_sites_planned": sum(c["n_mods"] for c in cases.values()),
         "seq_len_median": statistics.median(c["len"] for c in cases.values()),
         "seq_len_max": max(c["len"] for c in cases.values())}
    fail = json.loads((V2 / "failures.json").read_text()) if (V2 / "failures.json").exists() else {}
    N["failures"] = {m: fail.get(m, {}) for m in MODELS}
    # an entry is final unless its single permitted retry succeeded (status "retried" and the case has a valid result)
    def _final(m, c, d):
        if "final" in d:
            return bool(d["final"])
        return not (d.get("status") == "retried" and bool((res[m].get(c) or {}).get("top_valid")))
    N["n_final_failures"] = {m: sum(1 for c, d in fail.get(m, {}).items() if _final(m, c, d)) for m in MODELS}
    N["n_retried_ok"] = {m: sum(1 for c, d in fail.get(m, {}).items() if not _final(m, c, d)) for m in MODELS}
    for m in MODELS:
        for c, d in N["failures"][m].items():
            d["is_final"] = _final(m, c, d)

    # per-model numbers on the paired set
    per_model = {}
    for m in MODELS:
        ss = [dict(x[m], case=x["case"]) for x in site_rows]
        by_case = {}
        for s in ss:
            by_case.setdefault(s["case"], []).append(s)
        au = lambda q: auroc([x["plddt"] for x in q], [x["mis"] for x in q])
        kept = [x["contacts_kept"] for x in ss if x["contacts_kept"] is not None]
        per_model[m] = {
            "n_sites": len(ss), "n_misplaced": sum(x["mis"] for x in ss),
            "frac_misplaced": r(frac_mis(ss)), "frac_misplaced_ci": boot(by_case, frac_mis),
            "median_place_rmsd": r(med("place_rmsd")(ss), 2), "median_place_rmsd_ci": boot(by_case, med("place_rmsd")),
            "median_contacts_kept": r(statistics.median(kept), 2) if kept else None,
            "median_contacts_kept_ci": boot(by_case, med("contacts_kept")),
            "n_keep_lt_half": sum(1 for v in kept if v < 0.5),
            "n_sites_with_contacts": len(kept),
            "n_gt1A": sum(1 for x in ss if x["place_rmsd"] > 1.0),
            "median_p_dev": r(med("p_dev")(ss), 2),
            "n_mis_plddt_ge90": sum(1 for x in ss if x["mis"] and (x["plddt"] or 0) >= 90),
            "n_plddt_ge90": sum(1 for x in ss if (x["plddt"] or 0) >= 90),
            "median_plddt": r(med("plddt")(ss), 1),
            "auroc_plddt_misplaced": r(au(ss)), "auroc_ci": boot(by_case, au),
        }
    N["paired"] = per_model

    # pairwise comparisons: discordant sites + exact sign test
    comp = {}
    for a, b in combinations(MODELS, 2):
        only_a = sum(1 for x in site_rows if x[a]["mis"] and not x[b]["mis"])
        only_b = sum(1 for x in site_rows if x[b]["mis"] and not x[a]["mis"])
        both = sum(1 for x in site_rows if x[a]["mis"] and x[b]["mis"])
        lower = sum(1 for x in site_rows if x[a]["place_rmsd"] < x[b]["place_rmsd"])
        comp[f"{a}_vs_{b}"] = {"only_a_misplaced": only_a, "only_b_misplaced": only_b, "both_misplaced": both,
                              "n_discordant": only_a + only_b,
                              "sign_test_p": r(binomtest(only_a, only_a + only_b).pvalue, 4) if only_a + only_b else None,
                              "n_a_lower_rmsd": lower, "n_sites": len(site_rows)}
    N["pairwise"] = comp
    N["n_sites_all4_misplaced"] = sum(1 for x in site_rows if all(x[m]["mis"] for m in MODELS))
    N["n_sites_any_misplaced"] = sum(1 for x in site_rows if any(x[m]["mis"] for m in MODELS))

    # spread over the 5 samples (top-valid paired chains, every valid sample)
    spread = {}
    for m in MODELS:
        ranges, any_mis, top_ok_other_mis = [], 0, 0
        n = 0
        for x in site_rows:
            vals = [s["place_rmsd"] for smp in res[m][x["case"]]["samples"] if smp["valid"]
                    for s in smp["sites"] if (s["seqid"], s["comp"]) == (x["seqid"], x["comp"]) and s.get("place_rmsd") is not None]
            if len(vals) < 2:
                continue
            n += 1
            ranges.append(max(vals) - min(vals))
            any_mis += any(v > MIS for v in vals)
            top_ok_other_mis += (not x[m]["mis"]) and any(v > MIS for v in vals)
        spread[m] = {"n_sites": n, "median_range_A": r(statistics.median(ranges), 2) if ranges else None,
                     "n_any_sample_misplaced": any_mis, "n_top_ok_but_other_sample_misplaced": top_ok_other_mis}
    N["spread"] = spread

    # homology bins, both cutoffs
    hb = {}
    for cut in ("2023-06-01", "2021-09-30"):
        hb[cut] = {}
        for name, lo, hi in HOM_BINS:
            g = [x for x in site_rows if x["hom"][cut] is not None and lo <= x["hom"][cut] < hi]
            hb[cut][name] = {"n_chains": len({x["case"] for x in g}), "n_sites": len(g),
                             **{m: {"n_misplaced": sum(x[m]["mis"] for x in g), "frac_misplaced": r(frac_mis([x[m] for x in g]))} for m in MODELS}}
        hb[cut]["all_chains_planned"] = {name: sum(1 for c in cases if (s := (hom.get(c) or {}).get(cut, {}).get("score")) is not None and lo <= s < hi)
                                         for name, lo, hi in HOM_BINS}
    N["homology_bins"] = hb

    # memorisation control (site phosphorylated in a >=90% homologue before cutoff), per cutoff
    if seen:
        sp = {}
        for cut in ("2023-06-01", "2021-09-30"):
            per_case = seen[cut]
            g_seen = [x for x in site_rows if (per_case.get(x["case"]) or {}).get(str(x["seqid"]), {}).get("seen_phospho") is True]
            g_un = [x for x in site_rows if (per_case.get(x["case"]) or {}).get(str(x["seqid"]), {}).get("seen_phospho") is False]
            sp[cut] = {"n_seen": len(g_seen), "n_unseen": len(g_un),
                       **{m: {"seen_n_mis": sum(x[m]["mis"] for x in g_seen), "unseen_n_mis": sum(x[m]["mis"] for x in g_un),
                              "seen_frac_mis": r(frac_mis([x[m] for x in g_seen])), "unseen_frac_mis": r(frac_mis([x[m] for x in g_un]))}
                          for m in MODELS}}
        N["seen_phospho"] = sp
        N["seen_phospho_source"] = str(seen_path.relative_to(ROOT))
    else:
        N["seen_phospho"] = "not computed yet (data/v2/seen.json missing)"

    # GPU / version table
    gpus = {}
    for m in MODELS:
        g = {}
        for v in res[m].values():
            name = (v.get("gpu") or "none").split(",")[0]
            g[name] = g.get(name, 0) + 1
        gpus[m] = g
    N["gpu_by_model"] = gpus
    N["all_rtx3090"] = all(set(g) <= {"NVIDIA GeForce RTX 3090"} for g in gpus.values())
    N["frozen"] = {m: {k: frozen[m].get(k) for k in ("tool", "commit", "packages")} for m in MODELS}

    P.mkdir(parents=True, exist_ok=True); FIG.mkdir(exist_ok=True)
    (P / "numbers.json").write_text(json.dumps(N, indent=1))
    (P / "paired_sites.json").write_text(json.dumps(site_rows, indent=1))

    if site_rows:
        plt.figure(figsize=(5, 3.8))
        for m in MODELS:
            x = sorted(row[m]["place_rmsd"] for row in site_rows)
            plt.step(x, np.arange(1, len(x) + 1) / len(x), where="post", label=LABEL[m])
        plt.axvline(MIS, ls="--", c="grey"); plt.xscale("log")
        plt.xlabel("phosphate placement RMSD (Å)"); plt.ylabel("fraction of sites")
        plt.title(f"Paired sites: {N['status']}", fontsize=9); plt.legend(fontsize=8); plt.tight_layout()
        plt.savefig(FIG / "placement_cdf.png", dpi=200); plt.close()
        fig, ax = plt.subplots(1, 4, figsize=(12, 3.2), sharey=True)
        for a, m in zip(ax, MODELS):
            a.scatter([row[m]["plddt"] for row in site_rows], [row[m]["place_rmsd"] for row in site_rows], s=10,
                      c=["C3" if row[m]["mis"] else "C0" for row in site_rows])
            a.axhline(MIS, ls="--", c="grey"); a.set_title(LABEL[m], fontsize=9); a.set_xlabel("phosphate pLDDT")
        ax[0].set_ylabel("placement RMSD (Å)")
        ax[-1].legend(handles=[plt.Line2D([], [], ls="", marker="o", c="C3", label=f"misplaced (>{MIS:g} Å)"),
                               plt.Line2D([], [], ls="", marker="o", c="C0", label="placed")], fontsize=7)
        fig.suptitle(f"Paired sites: {N['status']}", fontsize=9); plt.tight_layout(); plt.savefig(FIG / "plddt_vs_rmsd.png", dpi=200); plt.close()
    print(json.dumps({k: N[k] for k in ("status", "n_paired_chains", "n_paired_sites", "all_rtx3090")}))
    return 0


if __name__ == "__main__":
    sys.exit(main())
```
