## Supporting Information: analysis archive (inputs, per-site results, scripts, top-ranked structures) for "Distorted Phosphate Groups in Boltz-2 Predictions: A Benchmark of Four Co-Folding Models on Kinase-Rich Phosphoprotein Crystal Structures": v2_baseline.py

```
#!/usr/bin/env python3
"""Addendum A1 (2026-11-18, after the multi-AI JCIM review; not in the fixed plan, see RERUN_PLAN.md Deviations).

Does pLDDT on the phosphate atoms separate misplaced from well-placed phosphates better than simpler confidence
measures from the same top-ranked prediction?
  phos   mean pLDDT over P, O1P, O2P, O3P (the paper's measure)
  ca     pLDDT of the phosphoresidue's CA
  bb     mean pLDDT over N, CA, C, O of the phosphoresidue
  env    mean CA pLDDT of the residues whose crystal CA lies within 12 A of the crystal P (the superposition set)
  chain  mean CA pLDDT over the whole predicted chain
Also the local backbone error: CA RMSD of the superposition set after the same superposition as score.py.
AUROC = P(score of a misplaced site < score of a well-placed one). 95% CIs and paired differences
(phos minus other) by bootstrap over chains, 10,000 resamples, seed 0, as in v2_analyze.py.
Writes data/v2/baseline.json and paper/v2/baseline_numbers.json.
"""
import json, random
from pathlib import Path
import gemmi
import numpy as np

ROOT = Path(__file__).resolve().parent.parent
V2 = ROOT / "data/v2"
MODELS = ["boltz", "chai", "protenix", "openfold_3"]
PH = ["P", "O1P", "O2P", "O3P"]
ENV, B = 12.0, 10_000
MEAS = ["phos", "ca", "bb", "env", "chain"]


def auroc(scores, labels):
    pos = [s for s, l in zip(scores, labels) if l]; neg = [s for s, l in zip(scores, labels) if not l]
    if not pos or not neg:
        return None
    return sum((p < n) + 0.5 * (p == n) for p in pos for n in neg) / (len(pos) * len(neg))


def pred_file(m, case):
    rec = json.loads((V2 / m / "results.json").read_text())[case]
    return ROOT / "out/v2" / m / case / (Path(rec["samples"][0]["file"]).name + ".scored.pdb")


def site_feats(case, c, mod, pf, xs):
    ps = gemmi.read_structure(str(pf)); ps.setup_entities()
    prr = list(ps[0][0])
    xch = next(ch for ch in xs[0] if ch.name == c["chain"])
    xpoly = xch.get_polymer()
    xres = next(r for r in xpoly if r.seqid.num == mod["auth_seqid"] and r.name == mod["ccd"])
    pres = prr[mod["position"] - 1]
    assert pres.name == mod["ccd"], (case, pres.name)
    b = lambda r, a: r.find_atom(a, "*").b_iso
    centre = xres.find_atom("P", "*").pos
    pairs, envb = [], []
    for xr in xpoly:
        j = xr.label_seq - 1 if xr.label_seq else None
        xa = xr.find_atom("CA", "*")
        pa = prr[j].find_atom("CA", "*") if j is not None and 0 <= j < len(prr) else None
        if xa and pa and xa.pos.dist(centre) <= ENV:
            pairs.append((xa.pos, pa.pos)); envb.append(pa.b_iso)
    X = np.array([[p.x, p.y, p.z] for p, _ in pairs]); P = np.array([[q.x, q.y, q.z] for _, q in pairs])
    xc, pc = X.mean(0), P.mean(0)
    U, S, Vt = np.linalg.svd((P - pc).T @ (X - xc)); d = np.sign(np.linalg.det(U @ Vt))
    Rm = U @ np.diag([1, 1, d]) @ Vt
    env_rmsd = float(np.sqrt(np.mean(np.sum(((P - pc) @ Rm + xc - X) ** 2, axis=1))))
    cas = [r.find_atom("CA", "*").b_iso for r in prr if r.find_atom("CA", "*")]
    return {"phos": round(float(np.mean([b(pres, a) for a in PH])), 1), "ca": b(pres, "CA"),  # rounded like score.py
            "bb": float(np.mean([b(pres, a) for a in ("N", "CA", "C", "O")])),
            "env": float(np.mean(envb)), "chain": float(np.mean(cas)), "env_rmsd": env_rmsd, "env_n": len(pairs)}


def boot(by_case, fn, seed=0):
    rng = random.Random(seed); keys = list(by_case); vals = []
    for _ in range(B):
        v = fn([s for k in (rng.choice(keys) for _ in keys) for s in by_case[k]])
        if v is not None:
            vals.append(v)
    return [round(float(np.percentile(vals, 2.5)), 3), round(float(np.percentile(vals, 97.5)), 3)] if vals else None


def main():
    cases = {c["name"]: c for c in json.loads((V2 / "cases.json").read_text())}
    sites = json.loads((ROOT / "paper/v2/paired_sites.json").read_text())
    xcache = {}
    rows = []
    for s in sites:
        c = cases[s["case"]]
        mod = next(m for m in c["mods"] if m["auth_seqid"] == s["seqid"] and m["ccd"] == s["comp"])
        if c["pdb_id"] not in xcache:
            xs = gemmi.read_structure(str(ROOT / "data/cif" / f"{c['pdb_id']}.cif")); xs.setup_entities()
            xs.remove_alternative_conformations(); xcache[c["pdb_id"]] = xs
        row = {"case": s["case"], "seqid": s["seqid"], "comp": s["comp"]}
        for m in MODELS:
            f = site_feats(s["case"], c, mod, pred_file(m, s["case"]), xcache[c["pdb_id"]])
            f["mis"] = s[m]["mis"]; f["place_rmsd"] = s[m]["place_rmsd"]
            f["phos_check"] = abs(f["phos"] - s[m]["plddt"]) < 0.11   # must reproduce the scored pLDDT
            row[m] = f
        rows.append(row)
    (V2 / "baseline.json").write_text(json.dumps(rows, indent=1))

    out = {"n_sites": len(rows), "n_chains": len({r["case"] for r in rows}), "phos_reproduced": all(
        r[m]["phos_check"] for r in rows for m in MODELS), "models": {}}
    for m in MODELS:
        by_case = {}
        for r in rows:
            by_case.setdefault(r["case"], []).append(r[m])
        au = lambda ss, k: auroc([x[k] for x in ss], [x["mis"] for x in ss])
        mo = {"auroc": {}, "auroc_ci": {}, "diff_vs_phos": {}, "diff_ci": {}}
        allr = [r[m] for r in rows]
        for k in MEAS:
            mo["auroc"][k] = round(au(allr, k), 3)
            mo["auroc_ci"][k] = boot(by_case, lambda ss, k=k: au(ss, k))
            if k != "phos":
                diff = lambda ss, k=k: (None if au(ss, "phos") is None or au(ss, k) is None else au(ss, "phos") - au(ss, k))
                mo["diff_vs_phos"][k] = round(diff(allr), 3)
                mo["diff_ci"][k] = boot(by_case, diff)
        mis = [x for x in allr if x["mis"]]
        mo["n_mis"] = len(mis)
        mo["n_mis_env_rmsd_gt2"] = sum(1 for x in mis if x["env_rmsd"] > 2.0)
        mo["n_mis_env_rmsd_le1"] = sum(1 for x in mis if x["env_rmsd"] <= 1.0)
        good = [x for x in allr if x["env_rmsd"] <= 1.0]
        mo["n_sites_env_le1"] = len(good)
        mo["n_mis_env_le1"] = sum(x["mis"] for x in good)
        gbc = {}
        for r in rows:
            if r[m]["env_rmsd"] <= 1.0:
                gbc.setdefault(r["case"], []).append(r[m])
        a = au(good, "phos")
        mo["auroc_phos_env_le1"] = None if a is None else round(a, 3)
        mo["auroc_phos_env_le1_ci"] = boot(gbc, lambda ss: au(ss, "phos")) if a is not None else None
        a2 = au(good, "env")
        mo["auroc_env_env_le1"] = None if a2 is None else round(a2, 3)
        mo["median_env_rmsd"] = round(float(np.median([x["env_rmsd"] for x in allr])), 2)
        out["models"][m] = mo
    (ROOT / "paper/v2/baseline_numbers.json").write_text(json.dumps(out, indent=1))
    print(json.dumps(out, indent=1))


if __name__ == "__main__":
    main()
```
