## Supporting Information: analysis archive (inputs, per-site results, scripts, top-ranked structures) for "Distorted Phosphate Groups in Boltz-2 Predictions: A Benchmark of Four Co-Folding Models on Kinase-Rich Phosphoprotein Crystal Structures": v2_batch.py

```
#!/usr/bin/env python3
"""Plan stages C/E: submit v2 runs with ONE global cap across all 4 models.

  v2_batch.py status                 in-flight / terminal counts per model (exit 3 while anything is in flight)
  v2_batch.py smoke <model>          submit the 11GV_A smoke for one model (outdir .../smoke/)
  v2_batch.py submit [--cap 4]       top up to `cap` runs in flight across all models, interleaved by case
  v2_batch.py retry <model> <case>   resubmit one case once (failure rules in RERUN_PLAN.md); old id kept

Tool revisions come from data/v2/frozen.json ({model: commit sha}); `submit` refuses to run without it,
so the batch can only use frozen tools. Run ids go to data/v2/runs.json:
  {model: {case: {"id": ..., "attempt": n, "old": [...]}}}
A submit whose answer is lost is recorded as {"id": null, "unconfirmed": true} and never re-sent by this
script: find the run by name (wes_list_runs search) and fill the id in by hand.
"""
import json, sys, time, urllib.request
from pathlib import Path

ROOT = Path(__file__).resolve().parent.parent
sys.path.insert(0, str(ROOT / "scripts"))
from collect_score import get, HW, WES  # noqa: E402

OWNER, WS = "96c29762-3094-4ce9-8856-84f422e113f9", "0ac83caa-b9bf-4587-b34a-ba30691e960f"
V2 = ROOT / "data/v2"
S3 = "s3://omic/mahdi/ptm-valid-v2"
PIN = {"node_hosts": "k8s-node25,k8s-node34", "require_gpu": "RTX 3090"}
MODELS = {
    "boltz": ("boltz2_yaml", "master", lambda n, o: {"input": f"{S3}/boltz/inputs/{n}.yaml", "outdir": o, "use_msa_server": True,
                                                     "diffusion_samples": 5, "recycling_steps": 3, "sampling_steps": 200}),
    "chai": ("chai_lab_fasta", "master", lambda n, o: {"input": f"{S3}/chai/inputs/{n}.fasta", "outdir": o, "use_msa_server": True,
                                                       "num_diffn_samples": 5, "seed": 42}),
    "protenix": ("protenix", "master", lambda n, o: {"boltz_yaml": f"{S3}/protenix/inputs/{n}.yaml", "outdir": o, "samples": 5,
                                                     "seeds": "101", "use_msa": True, "msa_server_mode": "protenix"}),
    "openfold_3": ("openfold_3", "main", lambda n, o: {"query_json": f"{S3}/openfold_3/inputs/{n}.json", "outdir": o,
                                                       "use_msa_server": True, "num_diffusion_samples": 5, "num_model_seeds": 1}),
}
ACTIVE = {"QUEUED", "INITIALIZING", "RUNNING", "UNKNOWN", "PAUSED", "CANCELING"}
RUNS = V2 / "runs.json"


def load():
    return json.loads(RUNS.read_text()) if RUNS.exists() else {m: {} for m in MODELS}


def save(r):
    RUNS.write_text(json.dumps(r, indent=1))


def state(eid):
    return json.loads(get(f"{WES}/experiments/{eid}", HW)).get("state")


def post(model, case, outdir, revision, tag):
    tool, _, params = MODELS[model]
    name = f"ptm-valid-v2-{tag}{model}-{case.lower()}".replace("_", "-")
    body = {"workspace_id": WS, "user_id": OWNER, "repository_url": f"https://trs-gitea.cluster.omic.ai/mahdi.org/{tool}.git",
            "experiment_type_version": "24.10.0",
            "engine_params": {"name": name, "script_name": "main.nf", "version": revision, "profile": "k8s,gpu", "gpu": True},
            "experiment_params": {**params(case, outdir), **PIN}, "tags": ["ptm-valid-v2", model]}
    req = urllib.request.Request(f"{WES}/experiments/", json.dumps(body).encode(), {**HW, "Content-Type": "application/json"})
    try:
        return json.load(urllib.request.urlopen(req, timeout=120))["experiment_id"]
    except Exception as ex:
        print(model, case, "SUBMIT ANSWER LOST", repr(ex)[:120], "- find run", name, "by name before anything else")
        return None


def cases():
    return [c["name"] for c in json.loads((V2 / "cases.json").read_text())]


def in_flight(r):
    """Count runs in flight; a run's terminal state is cached as v["done"] so it is not re-read."""
    n = 0
    for m in r.values():
        for v in m.values():
            if v.get("done"):
                continue
            if v.get("unconfirmed"):
                n += 1; continue
            s = state(v["id"])
            if s in ACTIVE:
                n += 1
            else:
                v["done"] = s
    save(r)
    return n


def main():
    cmd = sys.argv[1]
    if cmd in ("submit", "retry", "smoke"):
        # One writer at a time: the top-up loop and the watcher both call submit/retry. Without the lock
        # a lost runs.json write would make a case look unsubmitted and it would be sent twice.
        import fcntl
        lock = open(V2 / ".batch.lock", "w")
        fcntl.flock(lock, fcntl.LOCK_EX)
    r = load()
    if cmd == "smoke":
        m = sys.argv[2]
        eid = post(m, "11GV_A", f"{S3}/{m}/smoke/11GV_A-{sys.argv[3] if len(sys.argv) > 3 else 1}/", MODELS[m][1], "smoke-")
        print(m, "smoke", eid)
        return 0
    if cmd == "status":
        busy = 0
        for m in MODELS:
            cnt = {}
            for v in r.get(m, {}).values():
                s = "UNCONFIRMED" if v.get("unconfirmed") else state(v["id"])
                cnt[s] = cnt.get(s, 0) + 1
                busy += s in ACTIVE or s == "UNCONFIRMED"
            print(m, f"{len(r.get(m, {}))}/{len(cases())}", dict(sorted(cnt.items())))
        return 3 if busy else 0
    frozen = json.loads((V2 / "frozen.json").read_text())  # KeyError/FileNotFound = not frozen: refuse
    if cmd == "submit":
        cap = int(sys.argv[sys.argv.index("--cap") + 1]) if "--cap" in sys.argv else 4
        slots = cap - in_flight(r)
        todo = [(m, c) for c in cases() for m in MODELS if c not in r.setdefault(m, {})]  # interleaved by case
        print(f"in flight {cap - slots}, cap {cap}, remaining {len(todo)}, submitting {max(0, slots)}")
        from models import list_files  # noqa: E402
        ext = {"boltz": ".yaml", "chai": ".fasta", "protenix": ".yaml", "openfold_3": ".json"}
        have = {m: {p.rsplit("/", 1)[1] for p in list_files(f"/omic/mahdi/ptm-valid-v2/{m}/inputs/")} for m in MODELS}
        for m, c in todo[:max(0, slots)]:
            if c + ext[m] not in have[m]:
                print(m, c, "INPUT NOT IN DRS: not submitted (run scripts/v2_upload.py", c, ")"); continue
            eid = post(m, c, f"{S3}/{m}/out/{c}/", frozen[m]["commit"], "")
            r[m][c] = {"id": eid, "attempt": 1, "old": []} if eid else {"id": None, "unconfirmed": True, "attempt": 1, "old": []}
            save(r); print(m, c, eid); time.sleep(1.5)
        return 0
    if cmd == "retry":
        m, c = sys.argv[2], sys.argv[3]
        v = r[m][c]
        if v["attempt"] >= 2:
            print("already retried once: final failure"); return 1
        eid = post(m, c, f"{S3}/{m}/out/{c}-r2/", frozen[m]["commit"], "r2-")
        r[m][c] = {"id": eid, "attempt": 2, "old": v["old"] + [v["id"]], "unconfirmed": eid is None}
        save(r); print(m, c, "retry", eid)
        return 0


if __name__ == "__main__":
    raise SystemExit(main())
```
