## Supporting Information: analysis archive (inputs, per-site results, scripts, top-ranked structures) for "Distorted Phosphate Groups in Boltz-2 Predictions: A Benchmark of Four Co-Folding Models on Kinase-Rich Phosphoprotein Crystal Structures": v2_build_paper.py

```
#!/usr/bin/env python3
"""Plan stage H: build paper/v2/MANUSCRIPT.md and paper/v2/CLAIMS.md from paper/v2/numbers.json only.

Every number in the manuscript is inserted through v()/pc()/cis(), which records the numbers.json key
it came from. Numbers that are not results (method parameters, dates, literature facts kept from v1.4,
the v1.4 failure diagnosis in RERUN_PLAN.md) go through lit(), which records their source instead.
At the end every digit token in the body is checked against the recorded strings; anything not traced
is listed in CLAIMS.md under "Untraced" and the script exits 4.

Prose is reused from manuscript v1.4 where it is still true for v2 (Introduction, Data Sources, Dataset
Construction, Evaluation Metrics, references). While the batch is running the manuscript is marked
PARTIAL with the number of paired chains. Nothing is called new, novel or first.
"""
import json
import re
import sys
from pathlib import Path

ROOT = Path(__file__).resolve().parent.parent
P = ROOT / "paper/v2"
V14 = Path.home() / "omic-research-main/papers/20_internal_review/ptm-placement/manuscript/MANUSCRIPT.md"
MODELS = ["boltz", "chai", "protenix", "openfold_3"]
DD = json.loads((ROOT / "data/v2/dedup.json").read_text())["groups"]
TRS_BASE = "https://trs.cluster.omic.ai"
TRS_ID = {"boltz": "a3d8c1d6-d4a6-4c3b-b85d-2c805811eb5b", "chai": "3fe80b37-99ae-4cec-8d46-4bfecf133004",
          "protenix": "33e899ac-6ce1-45a0-9549-e0adfaf02360", "openfold_3": "c66a5ff1-f21d-4131-b44c-8d3abd0bf8c9"}
SI_ZIP = "SI_phosphate_placement_v2.zip"
FROZEN = json.loads((ROOT / "data/v2/frozen.json").read_text())
D3FLOW = ""
DD_ALL = sum(len(x) for x in DD.values())
LABEL = {"boltz": "Boltz-2", "chai": "Chai-1", "protenix": "Protenix-v1", "openfold_3": "OpenFold3"}
# training cutoff used for each model's homology controls (Methods: OpenFold3 cutoff applied to Chai-1 and Protenix-v1)
MODEL_CUT = {"boltz": "2023-06-01", "chai": "2021-01-12", "protenix": "2021-09-30", "openfold_3": "2021-09-30"}
TOPRULE = {"boltz": "`model_0`, which Boltz-2 writes at the top after sorting by `confidence_score`",
           "chai": "the top entry of `ranking.json` (`aggregate_score`)",
           "protenix": "the sample with the highest `ranking_score`",
           "openfold_3": "the sample with the highest `sample_ranking_score`"}
BANNED = ["novel", " first ", "notably", "striking", "interesting", "play a role", "unprecedented"]
# tokens with digits that are names, not numbers
NAMES = ["Boltz-2", "Boltz-1", "Chai-1", "OpenFold3", "OpenFold-3", "Protenix-v1", "AlphaFold 3", "AF3", "MMseqs2",
         "openfold3-p2-155k", "sm_86", "sm_61", "sm_120", "cu128", "cu126", "RTX 3090", "GTX 1070", "5060 Ti",
         "O1P", "O2P", "O3P", "k8s-node25", "k8s-node34", "11GV_A", "9UJ2_B", "v1.4", "v2", "bf16", "Python 3.14",
         "gemmi 0.7.5", "label_seq_id", "model_0", "ranking.json", "numbers.json", "pdb_seqres.txt", "results.json",
         "v2_analyze.py", "v2_build_paper.py", "v2_collect.py", "v2_batch.py", "homology.json", "frozen.json",
         "failures.json", "paired_sites.json", "gpu.txt", "seen.json", "cases.json", "versions.txt",
         "robust_numbers.json", "v2_robust.py", "homology_chai_numbers.json", "v2_homology_chai.py", "RERUN_PLAN.md", "Nextflow 26.10.2"]

N = json.loads((P / "numbers.json").read_text())
CLAIMS = []  # (rendered string, source)
BN = json.loads((P / "baseline_numbers.json").read_text()) if (P / "baseline_numbers.json").exists() else None
CN = json.loads((P / "continuous_numbers.json").read_text())
HP = json.loads((P / "homology_phospho_numbers.json").read_text()) if (P / "homology_phospho_numbers.json").exists() else None
RN = json.loads((P / "robust_numbers.json").read_text())
EX = json.loads((P / "extras_numbers.json").read_text())  # scripts/v2_extras.py (day round D1)
D2 = json.loads((P / "d2_numbers.json").read_text())  # scripts/v2_d2.py (day round D2)
D3 = json.loads((P / "d3_numbers.json").read_text())  # scripts/v2_d3.py (day round D3, addendum A11)
D4 = json.loads((P / "d4_numbers.json").read_text())  # scripts/v2_d4.py (day round D4, addendum A12)
D5 = json.loads((P / "d5_numbers.json").read_text())  # scripts/v2_d5.py (day round D5, addendum A13)
D6 = json.loads((P / "d6_numbers.json").read_text())  # scripts/v2_d6.py (day round D6, addendum A14)
D7 = json.loads((P / "d7_numbers.json").read_text())  # scripts/v2_d7.py (day round D7, addendum A15)
HC = json.loads((P / "homology_chai_numbers.json").read_text())  # scripts/v2_homology_chai.py  # post-review analyses (scripts/v2_robust.py)


def xv(path, fmt=None):
    x = EX
    for k in path.split("/"):
        x = x[k]
    return _rec(fmt(x) if fmt else x, f"extras_numbers.json:{path}")


def dg(path):
    x = D2
    for k in path.split("/"):
        x = x[k]
    return x


def dv(path, fmt=None):
    x = dg(path)
    return _rec(fmt(x) if fmt else x, f"d2_numbers.json:{path}")


def eg(path):
    x = D3
    for k in path.split("/"):
        x = x[k]
    return x


def ev(path, fmt=None):
    x = eg(path)
    return _rec(fmt(x) if fmt else x, f"d3_numbers.json:{path}")


def fg(path):
    x = D4
    for k in path.split("/"):
        x = x[k]
    return x


def fv(path, fmt=None):
    x = fg(path)
    return _rec(fmt(x) if fmt else x, f"d4_numbers.json:{path}")


def f5(path, fmt=None):
    x = D5
    for k in path.split("/"):
        x = x[k]
    return _rec(fmt(x) if fmt else x, f"d5_numbers.json:{path}")


def f6(path, fmt=None):
    x = D6
    for k in path.split("/"):
        x = x[k]
    return _rec(fmt(x) if fmt else x, f"d6_numbers.json:{path}")


def f7(path, fmt=None):
    x = D7
    for k in path.split("/"):
        x = x[k]
    return _rec(fmt(x) if fmt else x, f"d7_numbers.json:{path}")


def f1(x):
    return f"{x:.1f}"


def dci(path, fmt=None):
    c = dg(path)
    f = fmt or f2
    return _rec(f"{f(c[0])} to {f(c[1])}", f"d2_numbers.json:{path}")


def rg(path):
    x = RN
    for k in path.split("/"):
        x = x[int(k)] if isinstance(x, list) else x[k]
    return x


def rv(path, fmt=None):
    x = rg(path)
    return _rec(fmt(x) if fmt else x, f"robust_numbers.json:{path}")


def rci(path, fmt=None, label="95% CI "):
    c = rg(path)
    f = fmt or pct
    return _rec(f"{label}{f(c[0])}–{f(c[1])}", f"robust_numbers.json:{path}")


def g(path):
    x = N
    for k in path.split("/"):
        x = x[k]
    return x


def _rec(s, src):
    CLAIMS.append((str(s), src))
    return str(s)


def bg(path):
    x = BN
    for k in path.split("/"):
        x = x[k]
    return x


def cg(path):
    x = CN
    for k in path.split("/"):
        x = x[int(k)] if isinstance(x, list) else x[k]
    return x


def cv(path, fmt=None):
    x = cg(path)
    return _rec(fmt(x) if fmt else x, f"continuous_numbers.json:{path}")


def hg(path):
    x = HP
    for k in path.split("/"):
        x = x[k]
    return x


def hv(path, fmt=None):
    x = hg(path)
    return _rec(fmt(x) if fmt else x, f"homology_phospho_numbers.json:{path}")


def hpct(path):
    return hv(path, lambda x: f"{100 * x:.1f}%")


def hci(path):
    c = hg(path)
    return _rec(f"{100 * c[0]:.1f} to {100 * c[1]:.1f} pp", f"homology_phospho_numbers.json:{path}")


def bv(path, fmt=None):
    x = bg(path)
    return _rec(fmt(x) if fmt else x, f"baseline_numbers.json:{path}")


def bci(path, fmt=None):
    c = bg(path)
    f = fmt or (lambda z: f"{z:.2f}")
    return _rec(f"95% CI {f(c[0])} to {f(c[1])}", f"baseline_numbers.json:{path}")


def v(path, fmt=None):
    x = g(path)
    return _rec(fmt(x) if fmt else x, f"numbers.json:{path}")


def pct(x):
    from decimal import Decimal, ROUND_HALF_UP  # 0.185 -> 19%, not banker's 18%
    return "n/a" if x is None else f"{(Decimal(str(x)) * 100).quantize(Decimal('1'), ROUND_HALF_UP)}%"


def pc(path):
    return v(path, pct)


def fp(x):
    return "n/a" if x is None else f"{x:.3g}"


def f2(x):
    return "n/a" if x is None else f"{x:.2f}"


def cis(path, unit="", as_pct=False, fmt=None):
    c = g(path)
    if not c:
        return "CI not estimable"
    a, b = (pct(c[0]), pct(c[1])) if as_pct else ((fmt(c[0]), fmt(c[1])) if fmt else (c[0], c[1]))
    return _rec(f"95% CI {a}–{b}{unit}", f"numbers.json:{path}")


def lit(s, src):
    return _rec(s, src)


def rate(m):
    b = f"paired/{m}"
    return (f"{pc(b + '/frac_misplaced')} ({v(b + '/n_misplaced')} of {v(b + '/n_sites')}; "
            f"{rci(f'models/{m}/rate_ci_cluster', label='95% cluster CI ')})")


def pval(path):
    x = g(path)
    return "not testable (no discordant sites)" if x is None else f"P = {v(path)}"


def table(header, rows):
    out = ["| " + " | ".join(header) + " |", "|" + "---|" * len(header)]
    out += ["| " + " | ".join(str(c) for c in r) + " |" for r in rows]
    return "\n".join(out)


def v14_refs():
    t = V14.read_text()
    return t[t.index("## REFERENCES"):].strip()


def main():
    partial = not N["status"].startswith("COMPLETE")
    # the text says "at both cutoffs" with one set of counts; that is only true while the bins agree
    if g("homology_bins/2023-06-01/all_chains_planned") != g("homology_bins/2021-09-30/all_chains_planned"):
        sys.exit("homology bins differ between cutoffs: rewrite the 'at both cutoffs' sentences")
    nch, nsi = v("n_paired_chains"), v("n_paired_sites")
    tag = f"PARTIAL ({nch} of {v('n_chains_planned')} chains paired)" if partial else "COMPLETE"
    S = []
    global D3FLOW
    D3FLOW = (f"These entries held {ev('flow/protein_entities')} protein entities, of which {ev('flow/entities_50_600')} "
              f"had 50–600 residues, with {ev('flow/unique_seqs_50_600')} unique sequences. The "
              f"unique sequences were ordered by resolution and then by shorter length, and the top {ev('flow/selected_seqs')} "
              f"({ev('flow/selected_max_res')} Å or better) were taken forward. This number was carried over from the pilot "
              "analysis, was set before any prediction was run and was not chosen from results; of the "
              f"{fv('flow/n_seq_at_2_09')} sequences at exactly {ev('flow/selected_max_res')} Å, "
              f"{fv('flow/n_seq_at_2_09_selected')} were taken by this order and {fv('flow/n_seq_at_2_09_not_selected')} was not. "
              f"The other {ev('flow/not_selected_seqs')} sequences were not used, so the set favors well-resolved structures. "
              f"Phosphosites were then taken from every protein chain of the {fv('flow/selected_entries')} entries that held "
              "these sequences. Each of these entries had a SEP, TPO or PTR residue with all phosphate atoms modeled, but in "
              f"{fv('flow/lost_site_chain_short')} entries such residues lay only on chains shorter than 50 residues "
              f"(mostly bound peptides), in {fv('flow/lost_site_chain_long')} only on a chain longer than 600 residues, and in "
              f"{fv('flow/lost_other')} on chains excluded by length or residue mapping. This left "
              f"{ev('flow/chains_with_site')} chains in {ev('flow/entries_with_site')} entries. The requirement for a fully "
              "modeled phosphate leaves out disordered phosphosites, at which errors may be larger and pLDDT lower.")
    aum = {m: g(f"paired/{m}/auroc_plddt_misplaced") for m in MODELS}
    lo_au = min(x or 0 for x in aum.values())
    n_mis_tot = sum(g(f"paired/{m}/n_misplaced") for m in MODELS)
    n_hi_mis = sum(g(f"paired/{m}/n_mis_plddt_ge90") for m in MODELS)
    _rec(n_mis_tot, "numbers.json:paired/*/n_misplaced (sum over models)")
    _rec(n_hi_mis, "numbers.json:paired/*/n_mis_plddt_ge90 (sum over models)")
    hi_models = [m for m in MODELS if g(f"paired/{m}/n_plddt_ge90")]
    no_hi = [m for m in MODELS if not g(f"paired/{m}/n_plddt_ge90")]
    headline = lo_au >= 0.8 and n_hi_mis == 0
    BM = BN["models"]
    BC = RN["baseline_cluster"]  # Table 8 differences with clusters as the resampling unit
    WC = RN["within_cluster"]
    wc_lo = _rec(f2(min(WC[m]["stratified_auroc"] for m in MODELS)), "robust_numbers.json:within_cluster/*/stratified_auroc (min)")
    wc_hi = _rec(f2(max(WC[m]["stratified_auroc"] for m in MODELS)), "robust_numbers.json:within_cluster/*/stratified_auroc (max)")
    wc_lower = [m for m in MODELS if WC[m]["stratified_auroc"] < RN["models"][m]["auroc"] - 0.005]
    wc_higher = [m for m in MODELS if WC[m]["stratified_auroc"] > RN["models"][m]["auroc"] + 0.005]
    SM = RN["samples"]
    sm_lo = _rec(f2(min(SM[m]["auroc_low"] for m in MODELS)), "robust_numbers.json:samples/*/auroc_low (min)")
    sm_hi = _rec(f2(max(SM[m]["auroc_low"] for m in MODELS)), "robust_numbers.json:samples/*/auroc_low (max)")
    sa_lo = _rec(f2(min(SM[m]["auroc_all"] for m in MODELS)), "robust_numbers.json:samples/*/auroc_all (min)")
    sa_hi = _rec(f2(max(SM[m]["auroc_all"] for m in MODELS)), "robust_numbers.json:samples/*/auroc_all (max)")
    beats_chain = all(BC[m]["diff_ci_cluster"]["chain"][0] > 0 for m in MODELS)
    env_yes = [m for m in MODELS if BC[m]["diff_ci_cluster"]["env"][0] > 0]
    env_no = [m for m in MODELS if m not in env_yes]
    env_zero = [m for m in env_no if BC[m]["diff_ci_cluster"]["env"][0] == 0]
    ca_yes = [m for m in MODELS if BC[m]["diff_ci_cluster"]["ca"][0] > 0]
    res_title = "pLDDT at the Phosphorylated Residue" if not ca_yes else "Phosphate-Atom pLDDT"
    def _and(xs):
        return xs[0] if len(xs) == 1 else ", ".join(xs[:-1]) + " and " + xs[-1]
    ub = [rg(f"models/{m}/hi90_upper_cluster") for m in hi_models]
    ub_txt = (_rec(pct(ub[0]), "robust_numbers.json:models/*/hi90_upper_cluster") if len(set(ub)) == 1 else
              _and([rv(f"models/{m}/hi90_upper_cluster", pct) for m in hi_models]))
    hcl = [rg(f"models/{m}/hi90_clusters") for m in hi_models]
    hcl_txt = (_rec(hcl[0], "robust_numbers.json:models/*/hi90_clusters") if len(set(hcl)) == 1 else
               _and([str(rv(f"models/{m}/hi90_clusters")) for m in hi_models]))
    ge90_txt = ((f"For {_and([LABEL[m] for m in hi_models])}, none of the "
                 f"{_and([str(v(f'paired/{m}/n_plddt_ge90')) for m in hi_models])} sites with a mean phosphate pLDDT of "
                 f"90 or higher {'was' if len(hi_models) == 1 else 'were'} misplaced (in-sample; these sites came from {hcl_txt} clusters, giving a one-sided "
                 f"95% upper bound of {ub_txt} on the probability that a cluster contains a misplaced site)"
                 + (f", whereas {_and([LABEL[m] for m in no_hi])} gave no phosphate a pLDDT of 90" if no_hi else "")
                 + ".") if hi_models and n_hi_mis == 0 else "")   # the confidence result leads only if the data support it
    S.append(f"# Low {res_title} Is Associated with Phosphate Misplacement in Four Co-Folding Models: A Kinase-Rich "
             "Crystal Structure Benchmark" if headline else
             "# Do Co-Folding Models Place the Phosphate? Boltz-2, Chai-1, Protenix-v1 and OpenFold3 on Phosphoproteins "
             "Released after Training")
    if partial:
        S.append("*Partial data: every number below changes as the batch completes.*")
    S.append("[Author names and affiliations: to be supplied by the authors.]")
    RESP = []  # response to the internal review of v1.4; written to RESPONSE_TO_REVIEW.md, not the paper

    # ---------------- abstract
    rates = "; ".join(f"{LABEL[m]} {rate(m)}" for m in MODELS)
    aus = "; ".join(f"{LABEL[m]} {v(f'paired/{m}/auroc_plddt_misplaced', f2)} ({cis(f'paired/{m}/auroc_ci', fmt=f2)})"
                    for m in MODELS)
    pw = N["pairwise"]
    pmin = min((c["sign_test_p"] for c in pw.values() if c["n_discordant"]), default=None)
    sig = [k for k, c in pw.items() if c["n_discordant"] and c["sign_test_p"] < 0.05]
    _rec(pmin, "numbers.json:pairwise/*/sign_test_p (min)")
    pmin = fp(pmin); _rec(pmin, "numbers.json:pairwise/*/sign_test_p (min, 3 s.f.)")
    if sig:
        pw_txt = ("In paired comparisons on the same sites, " + ", ".join(
            " vs ".join(LABEL[x] for x in k.split("_vs_")) for k in sig) + " differed (exact sign test, unadjusted P < 0.05 among six comparisons); "
            "the other pairs did not")
    else:
        pw_txt = (f"In paired comparisons on the same sites, the pairs of models disagreed at too few sites to detect a "
                  f"difference (exact sign test, smallest unadjusted P = {pmin} among six comparisons)")
    hb = "homology_bins/2023-06-01/all_chains_planned"
    S.append("## ABSTRACT")
    au_txt = ("was associated with misplacement for all four models" if lo_au >= 0.8 else
              "was associated with misplacement for some models only")
    m_lo, m_hi = min(aum, key=lambda m: aum[m] or 0), max(aum, key=lambda m: aum[m] or 0)
    def _who(x):
        return " and ".join(LABEL[m] for m in MODELS if round(aum[m] or 0, 2) == round(aum[x] or 0, 2))
    r_lo = min(MODELS, key=lambda m: g(f"paired/{m}/frac_misplaced")); r_hi = max(MODELS, key=lambda m: g(f"paired/{m}/frac_misplaced"))
    ge90 = "; ".join(f"{v(f'paired/{m}/n_plddt_ge90')} for {LABEL[m]}" for m in MODELS)
    conf_head = (
        f"For all four models, low pLDDT at the phosphorylated residue was associated with misplacement: the area under "
        f"the receiver operating characteristic curve (AUROC) was {v(f'paired/{m_lo}/auroc_plddt_misplaced', f2)} "
        f"({_who(m_lo)}; {rci(f'models/{m_lo}/auroc_ci_cluster', f2, '95% cluster-bootstrap CI ')}) to "
        f"{v(f'paired/{m_hi}/auroc_plddt_misplaced', f2)} ({_who(m_hi)}; {rci(f'models/{m_hi}/auroc_ci_cluster', f2, '')})"
        + (", higher than for chain-level pLDDT" if beats_chain else "")
        + (", but not measurably higher than for the Cα of the same residue" if not ca_yes else "")
        + f", and {wc_lo} to {wc_hi} within sequence clusters (exploratory analyses). The hydroxyl oxygen of "
        f"{_rec(format(D2['n_unmod'], ','), 'd2_numbers.json:n_unmod')} unmodified Ser, Thr and Tyr residues in the same chains gave an AUROC of "
        f"{_rec(f2(min(D2['control'][m]['unmod_auroc'] for m in MODELS)), 'd2_numbers.json:control/*/unmod_auroc (min)')} to "
        f"{_rec(f2(max(D2['control'][m]['unmod_auroc'] for m in MODELS)), 'd2_numbers.json:control/*/unmod_auroc (max)')}, "
        "indicating that the association was not specific to phosphorylation in this benchmark.")
    S.append(
        f"We did not find an evaluation of co-folding models that reported the position of the phosphate group "
        f"or its relation to model confidence. Boltz-2, Chai-1, Protenix-v1 and OpenFold3 were used to "
        f"predict {v('n_chains_planned')} phosphoprotein chains ({v('n_sites_planned')} phosphosites in "
        f"{rv('n_clusters')} sequence clusters at 30% identity; {rv('n_kinase_chains')} chains were protein kinases) from "
        "X-ray structures released after 1 June 2023. "
        + (conf_head + " " if headline else "")
        + f"The phosphate was misplaced (placement error above "
        f"{v('mis_threshold_A')} Å) at {pc(f'paired/{r_lo}/frac_misplaced')} ({LABEL[r_lo]}) to "
        f"{pc(f'paired/{r_hi}/frac_misplaced')} ({LABEL[r_hi]}) of sites "
        f"({rv('models/' + min(MODELS, key=lambda m: RN['models'][m]['rate_cluster_weighted']) + '/rate_cluster_weighted', pct)} to "
        f"{rv('models/' + max(MODELS, key=lambda m: RN['models'][m]['rate_cluster_weighted']) + '/rate_cluster_weighted', pct)} "
        "with clusters weighted equally). "
        + f"No statistically detectable difference between models was found (exact sign test, smallest unadjusted P = {pmin}), but the pairs "
        f"disagreed at too few sites to show equivalence. "
        + f"With one run per chain and steering potentials off, Boltz-2 distorted the phosphate geometry at "
        f"{ev('geometry/boltz/n_groups_any_out')} of {ev('geometry/boltz/n_groups')} sites, the other models at "
        f"{_rec(max(eg(f'geometry/{m}/n_groups_any_out') for m in MODELS if m != 'boltz'), 'd3_numbers.json:geometry/*/n_groups_any_out (max, non-Boltz)')} or fewer. "
        + ("" if headline else
           f"The AUROC of low phosphate confidence for misplacement ranged from "
           f"{v(f'paired/{m_lo}/auroc_plddt_misplaced', f2)} ({_who(m_lo)}) to "
           f"{v(f'paired/{m_hi}/auroc_plddt_misplaced', f2)} ({_who(m_hi)}). ")
        + f"However, {v(hb + '/gt90')} of the {v('n_chains_planned')} chains had a close training-period homologue and "
        f"two clusters of protein kinases held {_rec(rg('cluster_sizes_chains_sites/0/0') + rg('cluster_sizes_chains_sites/1/0'), 'robust_numbers.json:cluster_sizes_chains_sites (two largest, chains)')} "
        f"chains, so these rates may not hold for other phosphoproteins. No pLDDT threshold was validated."
        if headline else
        f"Co-folding models accept phosphorylated residues as input, but evaluations have reported backbone or pooled "
        f"modified-residue accuracy, not the position of the phosphate group. Boltz-2, Chai-1, Protenix-v1 and OpenFold3 "
        f"were used to predict {v('n_chains_planned')} phosphoprotein chains from X-ray structures released after "
        f"1 June 2023. On the {nsi} sites predicted by all four models, the phosphate was displaced by more than "
        f"{v('mis_threshold_A')} Å at {rates}. {pw_txt}.")
    _rec(min(c['n_discordant'] for c in N['pairwise'].values()), "numbers.json:pairwise/*/n_discordant (min)")
    _rec(max(c['n_discordant'] for c in N['pairwise'].values()), "numbers.json:pairwise/*/n_discordant (max)")
    lit("0.9", "homology bin edge, scripts/v2_analyze.py HOM_BINS")

    # ---------------- introduction (v1.4 paragraphs 1-3, aims updated)
    t14 = V14.read_text()
    intro = t14[t14.index("## INTRODUCTION") + len("## INTRODUCTION"):t14.index("The aims of this study")].strip()
    intro = intro.replace("We did not find a study that", "We identified no study in our literature search that")
    intro = intro.replace("Phosphate placement is not captured by geometry checks.",
                          "Checks of bond geometry alone do not show whether a phosphate group occupies its observed "
                          "position.")
    assert "not captured by geometry checks" not in intro
    intro = intro.replace("Fellinger et al. reported that", "In a deposited data and code record, Fellinger et al. reported that")
    assert "deposited data and code record" in intro
    intro = intro.replace("We identified no study in our literature search that",
                          "A literature search on 14 November 2026 (OpenAlex, Europe PMC, PubTator and Crossref, with the "
                          "terms co-folding, phosphorylated residue and placement, followed by the references of the "
                          "works found) identified no study that")
    assert "PubTator" in intro
    lit("16 November 2026", "v1.4 Introduction (RCSB count date)")
    lit("4,260", "v1.4 Introduction, RCSB search on 16 November 2026 (ref 1)")
    S.append("## INTRODUCTION")
    S.append(intro + " The aims of this study were to (i) measure phosphate placement and contact recovery on crystal "
             "structures released after the training cutoff of each model, (ii) compare Boltz-2, Chai-1, Protenix-v1 "
             "and OpenFold3 on the same sites, with each model run on the same GPU type and scored on its own "
             "top-ranked sample, (iii) test whether confidence at the phosphorylated residue is associated with misplaced phosphates and "
             "(iv) test whether a release-date split separates phosphosites from the training data at the training "
             "cutoffs of the models. AlphaFold 3 was not run, because its model parameters are distributed only on "
             "request under terms of use; the four models used here can be downloaded without a request."
             + (" We found that low pLDDT at the phosphorylated residue was associated with misplaced phosphates for all "
                "four models" + (", more strongly than chain-level pLDDT" if beats_chain else "")
                + (", but not measurably more strongly than the pLDDT of that residue's Cα" if not ca_yes else "")
                + ", and that no statistically detectable difference between models in the frequency of misplacement was found."
                if headline
                else ""))

    # ---------------- methods
    S.append("## METHODS")
    ds = t14[t14.index("### Data Sources"):t14.index("### Dataset Construction")].strip()
    lit("13 November 2026", "v1.4 Data Sources (download date)")
    S.append(ds)
    lit("504", "v1.4 Dataset Construction (entries returned by the PDB query)")
    lit("2.5", "v1.4 inclusion criterion (resolution, Å)"); lit("50–600", "v1.4 inclusion criterion (sequence length)")
    lit("111", "v1.4 dataset size (chains)"); lit("186", "v1.4 dataset size (sites)")
    S.append("### Dataset Construction\n"
             "Entries were included if they were released after 1 June 2023, determined by X-ray diffraction at a "
             "resolution of 2.5 Å or better, contained protein and no nucleic acid, and contained at least one SEP, TPO or "
             "PTR residue. This returned 504 entries. Chains of 50–600 residues were kept if every phosphate atom of at "
             "least one modified residue was resolved, taking the highest-resolution entry for each sequence of modeled "
             "residues. This gave 111 chains. One chain (9UJ2_B) was excluded because the sequence of its model input did not match its "
             "crystal entity, "
             f"leaving {lit(str(DD_ALL), 'data/v2/cases_all110.json')} chains. Because the inputs used the full deposited "
             f"sequence (Input Preparation), {lit(str(DD_ALL - len(DD)), 'data/v2/dedup.json')} of these chains duplicated "
             "the full sequence of a retained chain, mostly as other copies in the same entry. One chain was kept per "
             "unique full sequence, taking the best resolution (smallest value in Å), then the most phosphosites, then the alphabetically "
             "lowest chain identifier. This rule was fixed before any comparison of results. In "
             f"{rv('dedup/n_groups_diff_mods')} of the {rv('dedup/n_groups_multi')} groups with more than one chain, the "
             "chains differed in their modified positions"
             + ("; the kept chain carried all of them" if RN["dedup"]["n_diff_kept_superset"] == RN["dedup"]["n_groups_diff_mods"] else "")
             + ". The final set contained "
             f"{v('n_chains_planned')} chains and {v('n_sites_planned')} phosphosites (Table S1) from "
             f"{rv('n_distinct_uniprot')} UniProt entries; {rv('n_kinase_chains')} chains were protein kinases "
             "(Table S3). The date of 1 June 2023 is the training cutoff of "
             "Boltz-2,<sup>4</sup> the latest stated cutoff among the four models, so every structure was released after the "
             "stated cutoff of all four models; this does not establish independence from their training data.")
    S.append("### Input Preparation\n"
             "Each chain was converted to one input per model containing the full deposited sequence of its entity "
             "(`entity_poly_seq`), including residues not modeled in the crystal structure, with each phosphorylated "
             "position given as a Chemical Component Dictionary (CCD) modification (SEP, TPO or PTR). Positions were "
             "mapped by `label_seq_id` (the 1-based index in the entity sequence) in the inputs, the validation and the "
             f"scoring. The median sequence length was {v('seq_len_median')} residues and the maximum "
             f"{v('seq_len_max')}. Each chain was predicted alone, without partner chains, ligands, ions or water.")
    fr = "\n".join(f"| {LABEL[m]} | `{v(f'frozen/{m}/tool')}` | `{v(f'frozen/{m}/commit', lambda c: c[:8])}` | "
                   f"{v(f'frozen/{m}/packages')} |" for m in MODELS)
    S.append("### Structure Prediction\n"
             f"All four models were run with {lit('5', 'RERUN_PLAN.md fixed design')} diffusion samples and "
             f"{lit('1', 'RERUN_PLAN.md fixed design (seeds)')} seed per chain on NVIDIA GeForce RTX 3090 GPUs. "
             "Boltz-2, Chai-1 and OpenFold3 used multiple sequence alignments (MSAs) from the ColabFold MMseqs2 "
             "server.<sup>16</sup> Protenix-v1 used its own MSA server, because its ColabFold mode requires an "
             "alignment database file that the ColabFold server does not return. OpenFold3 draws its own seed per run; the seed was recorded from "
             "the output. The scored sample was the top-ranked sample of each model, selected by the model's own "
             "ranking output: for Boltz-2, " + TOPRULE["boltz"] + "; for Chai-1, " + TOPRULE["chai"] + "; for Protenix-v1, "
             + TOPRULE["protenix"] + "; for OpenFold3, " + TOPRULE["openfold_3"] + ". Ranking used only scores produced by the model; the crystal coordinates were not available to inference or ranking. "
             "The workflow definitions were frozen by commit before the batch (Table 1). pLDDT reported on a 0–1 scale "
             "was rescaled to 0–100. Boltz-2 writes one pLDDT value per residue, so its phosphate pLDDT equals the pLDDT "
             "of the residue; Chai-1, Protenix-v1 and OpenFold3 write one value per atom. No templates were given to any "
             "model. Boltz-2 used its released weights with " + lit("3", "boltz2_yaml.v2.nf recycling_steps") + " recycling "
             "steps and " + lit("200", "boltz2_yaml.v2.nf sampling_steps") + " sampling steps, without inference-time "
             "steering potentials. Chai-1 used " + lit("3", "chai_lab_fasta.v2.nf num_trunk_recycles") + " trunk recycles, "
             + lit("200", "chai_lab_fasta.v2.nf num_diffn_timesteps") + " diffusion time steps and seed "
             + lit("42", "chai_lab_fasta.v2.nf seed") + ". Protenix-v1 used the checkpoint `protenix_base_default_v1.0.0` "
             "with " + lit("10", "protenix.v2.nf cycle") + " recycling cycles, " + lit("200", "protenix.v2.nf step")
             + " diffusion steps and seed " + lit("101", "protenix.v2.nf seeds") + ", in bfloat16 precision on the RTX "
             "3090. OpenFold3 used the checkpoint `openfold3-p2-155k` with the `predict` preset. Boltz-2 was run without a fixed "
             "seed. Protenix-v1 denotes the `v1.0.0` checkpoint run with the protenix 2.0.0 package, and OpenFold3 the "
             "openfold3 0.4.2 package with the preview weights named above (the cited OpenFold3 record is version 0.4.0). A prediction was accepted only if its sequence was identical to the input and every "
             "modified position carried the expected residue with atoms P, O1P, O2P and O3P.\n\n"
             "**Table 1. Frozen Workflow Versions**\n\n"
             "| model | workflow | commit | packages |\n|---|---|---|---|\n" + fr)
    lit("0–1", "pLDDT scale (v1.4 Methods)"); lit("0–100", "pLDDT scale (v1.4 Methods)")
    S.append("### Training-Period Homology\n"
             "The full sequence of each chain was searched with MMseqs2<sup>17</sup> against all protein chains of PDB entries "
             "released on or before each of two cutoffs: 1 June 2023 (Boltz-2) and 30 September 2021 (OpenFold3 and "
             "Protenix-v1). Chai-1's cutoff is 12 January 2021;<sup>5</sup> a separate search at that cutoff placed "
             + ("every chain in the same homology bin as the 30 September 2021 search" if HC["n_changed_bin_vs_2021_09_30"] == 0
                else f"{_rec(HC['n_changed_bin_vs_2021_09_30'], 'homology_chai_numbers.json:n_changed_bin_vs_2021_09_30')} chains in a different homology bin from the 30 September 2021 search")
             + ", so the homology bins of Chai-1 are those of the 30 September 2021 search. The phosphorylated-homologue "
             "labels for Chai-1 used only hits from entries released by 12 January 2021. The homology score of a hit was its "
             "sequence identity × min(1, coverage/0.5), where coverage is the fraction of the query sequence covered by the "
             "alignment (MMseqs2 `qcov`). Chains were binned by their best score: 0.3 or lower, above 0.3 "
             "to 0.9, and above 0.9. A prior-phosphorylation match at a site required any hit with at least 90% identity "
             "and 50% coverage in the cutoff-specific PDB search to have SEP, TPO or PTR at the aligned residue. All "
             "qualifying hits from PDB entries containing these modified residues were checked. No identified match means that the PDB search did not find such a "
             "phosphorylated homologue; it does not establish that the site was unphosphorylated in the models' training "
             "or distillation data. Because every chain released by the earlier cutoff was also released by the later one, "
             "a site seen at 30 September 2021 was counted as seen at 1 June 2023.")
    lit("0.5", "homology score definition (v1.4 Methods)"); lit("0.3", "homology bin edge, HOM_BINS")
    lit("30 September 2021", "OpenFold3 training cutoff (v1.4 Methods, ref 8)")
    lit("12 January 2021", "Chai-1 training cutoff (v1.4 Methods line 53, ref 5)")
    em = t14[t14.index("### Evaluation Metrics"):t14.index("### Statistical Analysis")].strip()
    em = em[:em.index("Two fractions are reported.")]
    em = em[:em.index("A contact was")].rstrip() + " " + (
        "Each crystal contact was classified as made by the same chain, another polymer chain of the asymmetric unit, a "
        "non-water ligand or ion (metal ions within 3.0 Å also counted), water, or a symmetry mate. A site was called "
        "partner-dependent if any contact came from another chain, a ligand or ion, or a symmetry mate. Contact "
        "recovery used only the same-chain contacts, because a single-chain prediction cannot reproduce the others: a "
        "contact was retained if the same atom of the residue with the same `label_seq_id` lay within 3.5 Å of a "
        f"non-bridging phosphate oxygen in the prediction. Sites without a same-chain contact "
        f"({rv('environment/n_no_intra')} of {rv('n_sites')}) have no recovery value. A site with fewer than 4 matched Cα atoms in the superposition set was not scored; for every scored site the set held " + rv("env_pairs_min") + " or more Cα atoms (median "
        + rv("env_pairs_median", lambda x: f"{x:.0f}") + "). "
        "The quality "
        "of each crystal phosphate (Table S4) was described by the lowest occupancy and any alternative conformation of P, O1P, O2P "
        "and O3P, and by the mean B-factor of these atoms relative to the median Cα B-factor of the chain; a relative "
        "B-factor above 2 was called high. Confidence was the mean pLDDT over the four phosphate atoms. "
        "As a control for specificity, the same procedure was applied to the hydroxyl oxygen (OG of Ser, OG1 of Thr, OH of "
        "Tyr) of every unmodified Ser, Thr and Tyr in the same chains and to the corresponding ester oxygen of the "
        "phosphorylated residues: superposition on the Cα atoms within 12 Å of the crystal oxygen, error of that oxygen, "
        "its pLDDT, and an error above 2.0 Å counted as misplaced. Unmodified residues whose crystal oxygen had an "
        "alternative conformation or an occupancy below 1 were left out. The placement error of the phosphate was also "
        "recomputed after superposition on Cα atoms within 8 and 16 Å of the crystal phosphorus and on all Cα atoms of "
        "the chain. To separate side-chain from backbone error, the phosphate RMSD was also computed after superposition "
        "on the N, Cα and C atoms of the phosphorylated residue and its two sequence neighbors (residue frame); a "
        "misplaced site was called side-chain-driven if its residue-frame RMSD was also above 2.0 Å and backbone-driven "
        "otherwise. A predicted phosphate group was called distorted if a terminal P–O bond lay outside 1.40–1.65 Å, the "
        "ester P–O bond outside 1.50–1.75 Å or an O–P–O angle outside 95–125°. For a matched control, the unmodified "
        "residues were weighted so that their distribution over residue type (Ser, Thr, Tyr) and local backbone error "
        "(Cα RMSD of residues i−2 to i+2 after the 12 Å superposition, at most 1.0 Å or above) matched that of the "
        "phosphosites, and a pair-weighted AUROC was computed.")
    for s_, src in [("1.40–1.65", "distortion range, terminal P-O (scripts/v2_d3.py)"), ("1.50–1.75", "distortion range, ester P-O (scripts/v2_d3.py)"),
                    ("95–125", "distortion range, O-P-O angle (scripts/v2_d3.py)"), ("1.0", "backbone-error stratum edge (scripts/v2_d3.py)")]:
        lit(s_, src)
    lit("8", "superposition radius, sensitivity (scripts/v2_d2.py)"); lit("16", "superposition radius, sensitivity (scripts/v2_d2.py)")
    lit("3.0", "metal-ion contact radius (scripts/v2_robust.py)"); lit("2", "relative B threshold (scripts/v2_robust.py)")
    for s_, src in [("12", "superposition radius (scripts/score.py)"), ("3.5", "contact radius (scripts/score.py)")]:
        lit(s_, src)
    S.append(em)
    _sm = D2["sign_test_mdd"]
    _k_lo = min(_sm, key=lambda k: _sm[k]["n_discordant"]); _k_hi = max(_sm, key=lambda k: _sm[k]["n_discordant"])
    _nd_lo, _nd_hi = dv(f"sign_test_mdd/{_k_lo}/n_discordant"), dv(f"sign_test_mdd/{_k_hi}/n_discordant")
    _mdd_lo = _rec(_sm[_k_lo]["min_split_for_p05"].replace("-", " to "), f"d2_numbers.json:sign_test_mdd/{_k_lo}/min_split_for_p05")
    _mdd_hi = _rec(_sm[_k_hi]["min_split_for_p05"].replace("-", " to "), f"d2_numbers.json:sign_test_mdd/{_k_hi}/min_split_for_p05")
    S.append("### Statistical Analysis\n"
             f"The primary analysis was paired: it used only chains on which all four models produced a valid top-ranked "
             f"prediction, and only sites scored for all four. A site was misplaced if its placement error was above "
             f"{v('mis_threshold_A')} Å. This cut follows the convention of pose-accuracy benchmarks for ligands and "
             "co-folding models; because it is a convention, counts at 1.0, 1.5 and 3.0 Å and the continuous error are "
             "also reported (Table 9). Sites within one chain, and chains within one protein family, are not "
             f"independent. The {v('n_chains_planned')} chains formed {rv('n_clusters')} clusters at 30% identity and 50% "
             f"coverage (MMseqs2 `easy-cluster --min-seq-id 0.3 -c 0.5 --cov-mode 0 -s 7.5`), and the two largest held "
             f"{rv('cluster_sizes_chains_sites/0/0')} and {rv('cluster_sizes_chains_sites/1/0')} chains, so the effective "
             f"number of independent proteins is closer to {rv('n_clusters')} than to {v('n_chains_planned')}. The 95% "
             "confidence intervals (CIs) in the Abstract and Results were estimated by resampling the " + rv('n_clusters') + " sequence clusters as units "
             f"({v('bootstrap_resamples', lambda x: f'{x:,}')} resamples, seed 0, percentile intervals). Intervals from "
             "resampling chains, the prespecified unit, are narrower and are given as a sensitivity analysis "
             f"in the Results. Resamples in which the AUROC was undefined, because they held no misplaced or no "
             f"well-placed site, were dropped (of {xv('n_boot', lambda x: f'{x:,}')}: " + "; ".join(f"{xv(f'models/{m}/n_boot_auroc_undefined')} for {LABEL[m]}" for m in MODELS)
             + f"). Percentile intervals from {rv('n_clusters')} clusters of very unequal size are approximate and "
             "asymmetric, and can place the point estimate near one end of the interval. "
             "For a count of zero misplaced sites, the one-sided 95% upper bound 1 − 0.05^(1/n) is given with n the number "
             "of clusters containing the sites under consideration; it bounds the probability that a cluster contains a misplaced site, under "
             "independent sampling of clusters, and is not an exact bound on the site-level rate. The bound with n the "
             "number of sites, which assumes independent sites, is given for comparison. The pLDDT cut of 90 "
             "was not in the analysis plan and is reported as an in-sample description. Discrimination by pLDDT was summarized as the area under the receiver "
             "operating characteristic curve (AUROC). Models were compared in pairs on the same sites, by counting the "
             "sites misplaced by one model only and applying an exact two-sided sign test to these discordant sites; "
             "the marginal misplacement rates were not compared as unpaired proportions. The six pairwise P values are reported "
             "without adjustment for multiple comparisons. The sign test treats discordant sites as independent, "
             "whereas sites in one chain are not, so its P values are approximate; with few discordant sites per pair, "
             f"the test can detect only large differences: with {_nd_lo} discordant sites, P < 0.05 required a split of "
             f"{_mdd_lo}, and with {_nd_hi} a split of {_mdd_hi}, so the absence of a detected difference is not evidence that the models are equivalent. The spread over the five samples was reported as a secondary measure. These rules were "
             "fixed in a written analysis plan dated 16 November 2026 (`RERUN_PLAN.md`, Supporting Information) before "
             "the predictions reported here were run. The plan was written after an earlier version of this benchmark, with "
             "different model inputs, had been analyzed, so the plan was not blind to those earlier results. Within-cluster discrimination was summarized by a stratified "
             "AUROC that compares misplaced and well-placed sites only within the same cluster.\n\n"
             "The following analyses were not prespecified and are exploratory; they were defined after the complete "
             "results were available and are marked as exploratory in the titles of their tables: the cluster resampling unit, the "
             "stratified AUROC, the AUROC over all samples and on the lowest-ranked sample, the upper bounds for the pLDDT cut of 90, the comparison of confidence measures, the cluster tests of continuous "
             "error, the comparison by phosphorylated homologue, the contact classes and same-chain contact recovery, and "
             "the reference-quality and crystal-environment sensitivity analyses, the hydroxyl-oxygen control, the "
             "superposition sensitivity analysis, the residue-frame error decomposition, the phosphate geometry and the "
             "matched control. The AUROC of phosphate pLDDT was "
             "compared with that of "
             "four other measures from the same top-ranked prediction, namely the pLDDT of the residue's Cα, the mean "
             "pLDDT of its backbone atoms (N, Cα, C, O), the mean Cα pLDDT of the superposition set and the mean Cα "
             "pLDDT of the whole chain, as paired differences with cluster-bootstrap 95% CIs. The local backbone error "
             "was the Cα RMSD of the superposition set after superposition. The sequence clusters were also used for "
             "two-sided sign-flip tests of per-cluster mean and median "
             "placement-error differences and of model differences in the proportions above 1.0, 1.5, 2.0 and 3.0 Å. "
             "These P values are reported unadjusted; after Holm adjustment over all "
             + dv("holm/n_tests") + " model-comparison and homology P values reported in this paper, the smallest adjusted P was "
             + dv("holm/min_adjusted", f2) + ". Phosphosite placement was compared between sites with and without a "
             "qualifying phosphorylated PDB homologue at the model-matched cutoff. The pooled, site-weighted risk difference "
             "and its 95% CI were estimated by resampling whole sequence clusters; the exact sign-flip test used equal-weight "
             "within-cluster rate differences and included only clusters containing both label groups. The root-mean-"
             "square error of the three non-bridging oxygens was derived from the placement RMSD r and the phosphorus "
             "displacement p as ((4r² − p²)/3)^½. Sensitivity analyses repeated the misplacement "
             "rate and AUROC without sites whose crystal phosphate had an occupancy below 1 or an alternative conformation, "
             "without sites with a high relative B-factor, without partner-dependent sites, and on the sites meeting all three "
             "conditions. Structures were "
             "read with gemmi 0.7.5.<sup>21</sup> Analyses used Python 3.14.4, NumPy " + lit("2.5.4", "numpy.__version__ in .venv")
             + ",<sup>18</sup> SciPy " + lit("1.18.1", "scipy.__version__ in .venv") + "<sup>19</sup> and Matplotlib "
             + lit("3.11.2", "matplotlib.__version__ in .venv") + ".<sup>20</sup> MMseqs2 was used at commit `d0185a2d`; "
             "homology searches used `easy-search -s 7.5 --max-seqs 500`. The workflows ran under Nextflow 26.10.2. "
             "Bootstrap and permutation procedures used seed 0.")
    lit("4", "3.14.4 Python patch")
    lit("95%", "CI level"); lit("six", "number of model pairs")

    # ---------------- results
    S.append("## RESULTS")
    rows = []
    for m in MODELS:
        gp = g(f"gpu_by_model/{m}")
        rows.append([LABEL[m], v("n_chains_planned"), v(f"n_runs_collected/{m}"), v(f"n_runs_succeeded/{m}"),
                     v(f"n_top_valid/{m}"), v(f"n_final_failures/{m}"),
                     "; ".join(f"{k.replace('NVIDIA GeForce ', '')}: {_rec(c, f'numbers.json:gpu_by_model/{m}/{k}')}"
                               for k, c in gp.items())])
    nfin = sum(g(f"n_final_failures/{m}") for m in MODELS)
    fl = [f"{LABEL[m]} {c} ({d.get('short', d.get('cause', 'cause not recorded'))})"
          for m in MODELS for c, d in N["failures"][m].items() if d.get("is_final", True)]
    rt = [f"{LABEL[m]}, {c}: {d.get('short', 'cause not recorded')}" for m in MODELS
          for c, d in N["failures"][m].items() if not d.get("is_final", True)]
    fail_txt = (("One run" if len(rt) == 1 else f"A total of {_rec(len(rt), 'failures.json (retried, succeeded)')} runs")
                + f" failed on an infrastructure error and succeeded on the single permitted retry ({'; '.join(rt)}). "
                if rt else "") + (
        f"Final failures: {'; '.join(fl)}." if nfin else
        ("No run has failed after its permitted retry so far." if partial else "No run failed after its permitted retry."))
    _rec(len(rt), "failures.json (resubmitted once, then succeeded)")
    fail_txt = (f"{'All' if not nfin else 'Of the'} {v('n_runs_planned')} runs "
                + ("produced" if not nfin else "planned, " + str(nfin) + " did not produce") + " a valid prediction"
                + (f" ({len(rt)} after one resubmission; `failures.json`)" if rt else "") + ".")
    (P / "table_runs.json").write_text(json.dumps({"header": ["model", "chains planned", "runs collected", "runs succeeded",
                                                           "valid top-ranked predictions", "final failures", "GPU"],
                                                "rows": [[str(c) for c in r] for r in rows],
                                                "resubmitted": len(rt)}, indent=1))
    S.append("### Predictions Completed\n"
             + fail_txt.split(" (")[0].rstrip(".") + f" on an RTX 3090 (Table S5). "
             + f"A valid top-ranked prediction from all four models was obtained for {nch} chains with {nsi} sites "
             f"({v('paired_by_comp/SEP')} SEP, {v('paired_by_comp/TPO')} TPO and {v('paired_by_comp/PTR')} PTR sites).")

    rows = []
    for m in MODELS:
        b = f"paired/{m}"
        rows.append([LABEL[m], f"{v(b + '/n_misplaced')} of {v(b + '/n_sites')} ({pc(b + '/frac_misplaced')})",
                     f"{v(b + '/n_gt1A')}", f"{v(b + '/median_place_rmsd', f2)} ({rci(f'models/{m}/median_rmsd_ci_cluster', f2)})",
                     v(b + "/median_p_dev", f2),
                     f"{rv(f'models/{m}/strict_contacts_median', pct)} ({rci(f'models/{m}/strict_contacts_ci_cluster')})",
                     v(b + "/median_plddt"), f"{v(b + '/auroc_plddt_misplaced', f2)} ({rci(f'models/{m}/auroc_ci_cluster', f2)})"])
    S.append("### Phosphate Placement on Paired Sites\n"
             f"On the {nsi} paired sites, the phosphate was misplaced (placement error above {v('mis_threshold_A')} Å) at "
             + "; ".join(f"{rate(m)} for {LABEL[m]}" for m in MODELS) + " (Table 3, Figure 1). "
             f"Of the {nsi} paired sites, {v('n_sites_all4_misplaced')} were misplaced by all four models and "
             f"{v('n_sites_any_misplaced')} by at least one model. On the {rv('models/boltz/n_sites_with_intra_contacts')} "
             "sites with a same-chain crystal contact, the median fraction of these contacts retained ranged from "
             f"{pct(min(RN['models'][m]['strict_contacts_median'] for m in MODELS))} to "
             f"{pct(max(RN['models'][m]['strict_contacts_median'] for m in MODELS))}, with wide cluster-bootstrap "
             "intervals (Table 3).\n\n"
             f"**Table 3. Placement, Contact Recovery and Confidence on the {nsi} Paired Sites.** 95% CIs from resampling "
             f"the {rv('n_clusters')} sequence clusters. Contact recovery is over the {rv('models/boltz/n_sites_with_intra_contacts')} "
             "sites with a same-chain crystal contact. Top-ranked sample of each model; per-site values are in Table S2.\n\n"
             + table(["model", f"misplaced > {g('mis_threshold_A')} Å", "error > 1 Å", "median placement error (Å)",
                      "median phosphorus displacement (Å)", "median same-chain contacts retained", "median phosphate pLDDT",
                      "AUROC, misplacement"], rows)
             + "\n\n![](fig/placement_cdf.png)\n\n"
             f"**Figure 1.** Cumulative fraction of the {nsi} paired sites by phosphate placement error (RMSD over P, O1P, O2P "
             "and O3P), for each model's top-ranked sample. The dashed line marks 2 Å. RMSD, root-mean-square deviation.")
    lit("1", "secondary error threshold, Å (v1.4 Methods)")
    _rec(pct(min(RN['models'][m]['strict_contacts_median'] for m in MODELS)), "robust_numbers.json:models/*/strict_contacts_median (min)")
    _rec(pct(max(RN['models'][m]['strict_contacts_median'] for m in MODELS)), "robust_numbers.json:models/*/strict_contacts_median (max)")

    rows = []
    for k, c in N["pairwise"].items():
        a, b = k.split("_vs_")
        rows.append([f"{LABEL[a]} vs {LABEL[b]}", v(f"pairwise/{k}/n_sites"), v(f"pairwise/{k}/both_misplaced"),
                     v(f"pairwise/{k}/only_a_misplaced"), v(f"pairwise/{k}/only_b_misplaced"),
                     "n/a" if c["sign_test_p"] is None else v(f"pairwise/{k}/sign_test_p", fp),
                     v(f"pairwise/{k}/n_a_lower_rmsd")])
    g1 = {m: g(f"paired/{m}/n_gt1A") for m in MODELS}; md = {m: g(f"paired/{m}/median_place_rmsd") for m in MODELS}
    oth = [m for m in MODELS if m != "boltz"]
    boltz_txt = ""
    if g1["boltz"] > max(g1[m] for m in oth) and md["boltz"] > max(md[m] for m in oth):
        boltz_txt = (f"Boltz-2 had a placement error above 1 Å at "
                     f"{v('paired/boltz/n_gt1A')} of {nsi} sites, against {min(g1[m] for m in oth)} to "
                     f"{max(g1[m] for m in oth)} for the other models, and a median error of "
                     f"{v('paired/boltz/median_place_rmsd', f2)} Å against {f2(min(md[m] for m in oth))} to "
                     f"{f2(max(md[m] for m in oth))} Å (Table 3), although its rate above 2.0 Å was the lowest. This "
                     "difference is examined with sequence clusters below (Sequence Clusters and Continuous Placement Error).")
        _rec(min(g1[m] for m in oth), "numbers.json:paired/*/n_gt1A (min, non-Boltz)")
        _rec(max(g1[m] for m in oth), "numbers.json:paired/*/n_gt1A (max, non-Boltz)")
        _rec(f2(min(md[m] for m in oth)), "numbers.json:paired/*/median_place_rmsd (min, non-Boltz)")
        _rec(f2(max(md[m] for m in oth)), "numbers.json:paired/*/median_place_rmsd (max, non-Boltz)")
    S.append("### Comparison between Models\n"
             "Table 4 gives, for each pair of models, the sites misplaced by both, by model A only and by model B "
             "only, and the number of sites at which model A had a strictly lower placement error than model B. "
             + boltz_txt + "\n\n"
             "**Table 4. Paired Comparison of Misplacement (Exact Sign Test on Discordant Sites)**\n\n"
             + table(["pair (A vs B)", "sites", "both misplaced", "A only", "B only", "sign test P",
                      "sites with strictly lower error for A"], rows))

    S.append("### Confidence of Phosphate Atoms\n"
             "The AUROC of low phosphate pLDDT for misplacement was "
             + "; ".join(f"{v(f'paired/{m}/auroc_plddt_misplaced', f2)} ({rci(f'models/{m}/auroc_ci_cluster', f2, '95% cluster CI ')}) for {LABEL[m]}"
                         for m in MODELS)
             + " (Table 3, Figure 3A). "
             + (f"None of the sites with a mean phosphate pLDDT of " + lit("90", "pLDDT threshold for the high-confidence count")
                + f" or higher was misplaced ({_and([str(v(f'paired/{m}/n_plddt_ge90')) + ' sites for ' + LABEL[m] for m in hi_models])}"
                + (f"; none for {_and([LABEL[m] for m in no_hi])}" if no_hi else "")
                + "; in-sample, with a cut that was not prespecified; Table S6)." if hi_models and n_hi_mis == 0 else
                "Counts of sites with a mean phosphate pLDDT of 90 or higher are given in Table S6.")
             + " Comparing misplaced and well-placed sites only within the same sequence cluster gave a stratified AUROC of "
             + "; ".join(f"{rv(f'within_cluster/{m}/stratified_auroc', f2)} for {LABEL[m]} "
                        f"({_rec(f2(WC[m]['stratified_auroc_ci_cluster'][0]) + ' to ' + f2(WC[m]['stratified_auroc_ci_cluster'][1]), f'robust_numbers.json:within_cluster/{m}/stratified_auroc_ci_cluster')})"
                        for m in MODELS)
             + " (cluster-bootstrap 95% CIs)"
             + (f", lower than the pooled value for {_and([LABEL[m] for m in wc_lower])}" if wc_lower else "")
             + (f" and higher for {_and([LABEL[m] for m in wc_higher])}" if wc_higher else "")
             + f", from {_rec(min(WC[m]['n_clusters_informative'] for m in MODELS), 'robust_numbers.json:within_cluster/*/n_clusters_informative (min)')} "
             f"to {_rec(max(WC[m]['n_clusters_informative'] for m in MODELS), 'robust_numbers.json:within_cluster/*/n_clusters_informative (max)')} "
             "clusters that contained both misplaced and well-placed sites. Within the two kinase clusters the AUROC was "
             f"{_rec(f2(min(min(WC[m]['auroc_cluster1'], WC[m]['auroc_cluster2']) for m in MODELS)), 'robust_numbers.json:within_cluster/*/auroc_cluster1,2 (min)')} to "
             f"{_rec(f2(max(max(WC[m]['auroc_cluster1'], WC[m]['auroc_cluster2']) for m in MODELS)), 'robust_numbers.json:within_cluster/*/auroc_cluster1,2 (max)')}. "
             "Clusters with lower mean phosphate pLDDT also had higher misplacement rates (Spearman ρ over "
             f"{rv('n_clusters')} clusters: " + "; ".join(f"{rv(f'within_cluster/{m}/cluster_rho_plddt_rate', f2)} for {LABEL[m]}" for m in MODELS)
             + "; Figure 3B), so part of the pooled association lies between protein families."
             + " The median phosphate pLDDT differed between models although their misplacement rates were similar "
             "(Table 3, Figure 2); whether the numerical pLDDT scales are comparable between models was not established.\n\n![](fig/plddt_vs_rmsd.png)\n\n"
             "**Figure 2.** Mean phosphate pLDDT against placement error (RMSD) for each paired site and model. Red markers are "
             "sites misplaced (placement error above 2 Å); the dashed line marks 2 Å.\n\n![](fig/roc_clusters.png)\n\n"
             f"**Figure 3.** (A) Receiver operating characteristic (ROC) curves of low mean phosphate pLDDT for misplacement "
             f"on the {nsi} paired sites, top-ranked sample of each model; the legend gives the AUROC. (B) Mean phosphate "
             f"pLDDT and fraction of sites misplaced in each of the {rv('n_clusters')} sequence clusters, one marker per "
             "cluster and model; marker area is proportional to the number of sites in the cluster.")

    rows = [[LABEL[m], v(f"spread/{m}/n_sites"), v(f"spread/{m}/median_range_A"), v(f"spread/{m}/n_any_sample_misplaced"),
             v(f"spread/{m}/n_top_ok_but_other_sample_misplaced")] for m in MODELS]
    S.append("### Spread over the Five Samples\n"
             "Table 5 shows how much the placement error varied among the five diffusion samples of each run. These samples "
             "come from one seed per chain, so they describe variation within a run, not reproducibility across seeds. "
             "The AUROC of phosphate pLDDT for "
             f"misplacement was also computed over all five samples ({rv('samples/boltz/n_all')} per model; {sa_lo} to "
             f"{sa_hi}) and on the lowest-ranked valid sample of each run ({sm_lo} to {sm_hi}; " + "; ".join(
                 f"{LABEL[m]} {rv(f'samples/{m}/auroc_low', f2)} ({rci(f'samples/{m}/auroc_low_ci_cluster', f2, '95% cluster CI ')})"
                 for m in MODELS) + "); the association was therefore also observed in samples not selected by the ranking score, although samples from the same run are not independent.\n\n"
             "**Table 5. Placement Error over the Five Samples on Paired Sites**\n\n"
             + table(["model", "sites", "median range of placement error (Å)", "sites misplaced in any sample",
                      "top-ranked sample within 2 Å but another sample misplaced"], rows))

    rows = []
    for cut in ("2023-06-01", "2021-09-30"):
        for b_, lab in (("le30", "≤ 0.3"), ("30to90", "0.3–0.9"), ("gt90", "> 0.9")):
            q = f"homology_bins/{cut}/{b_}"
            rows.append([cut, lab, v(f"homology_bins/{cut}/all_chains_planned/{b_}"), v(q + "/n_chains"), v(q + "/n_sites")]
                        + [f"{v(f'{q}/{m}/n_misplaced')}" for m in MODELS])
    same_cuts = [r[1:] for r in rows[:3]] == [r[1:] for r in rows[3:]]
    if same_cuts:  # both cutoffs give identical rows: show them once
        rows = [r[1:] for r in rows[:3]]
    sp = N["seen_phospho"]
    seen_txt = ("The prior-phosphorylation screen is unavailable." if isinstance(sp, str) or HP is None else
                f"At the 1 June 2023 cutoff, {v('seen_phospho/2023-06-01/n_seen')} of {v('n_paired_sites')} paired sites had a qualifying phosphorylated PDB homologue; "
                f"at 30 September 2021, {v('seen_phospho/2021-09-30/n_seen')} did; at 12 January 2021 (Chai-1), "
                f"{hv('models/chai/groups/phospho_homologue_found/n_sites')} did. Table 7 gives model-specific placement rates "
                "using each model's assigned cutoff. No identified phospho homologue is not evidence that the site was "
                "unphosphorylated in the models' training or distillation data.")
    seen_tab = ""
    if not isinstance(sp, str) and HP is not None:
        srows = []
        for m in MODELS:
            cut = MODEL_CUT[m]
            q = f"models/{m}"
            yes = f"{q}/groups/phospho_homologue_found"
            no = f"{q}/groups/none_identified"
            # C1: risk difference, its CI and the cluster sign-flip test removed (3 or 4 mixed clusters, 3 to 5
            # misplaced sites without a homologue); counts and rates only.
            srows.append([LABEL[m], cut,
                f"{hv(yes + '/n_misplaced')} of {hv(yes + '/n_sites')} ({hpct(yes + '/rate')})",
                f"{hv(no + '/n_misplaced')} of {hv(no + '/n_sites')} ({hpct(no + '/rate')})"])
        seen_tab = ("\n\n**Table 7. Phosphate Misplacement by Detection of a Phosphorylated PDB Homologue (Exploratory)**\n\n"
                    + table(["model", "cutoff", "misplaced, phosphorylated homologue found",
                             "misplaced, none identified"], srows))
    S.append("### Training-Period Homologues\n"
             f"At both cutoffs, {v('homology_bins/2023-06-01/all_chains_planned/gt90')} of the {v('n_chains_planned')} "
             f"chains had a homology score above 0.9, {v('homology_bins/2023-06-01/all_chains_planned/30to90')} between 0.3 "
             f"and 0.9 and {v('homology_bins/2023-06-01/all_chains_planned/le30')} of 0.3 or lower (Table 6). " + seen_txt
             + ("\n\n**Table 6. Misplaced Sites by Homology Bin (Paired Sites).** The 1 June 2023 and 30 September 2021 "
                "cutoffs gave identical bins.\n\n" if same_cuts else
                "\n\n**Table 6. Misplaced Sites by Homology Bin and Cutoff (Paired Sites)**\n\n")
             + table(([] if same_cuts else ["cutoff"]) + ["homology score", "chains in set", "paired chains", "paired sites"]
                     + [f"{LABEL[m]} misplaced" for m in MODELS], rows) + seen_tab)

    b8 = []
    for m in MODELS:
        b8.append([LABEL[m]] + [rv(f"baseline_cluster/{m}/auroc/{k}", f2) for k in ("phos", "ca", "bb", "env", "chain")]
                  + [f"{rv(f'baseline_cluster/{m}/diff/{k}', lambda z: f'{z:+.2f}')} "
                     f"({rci(f'baseline_cluster/{m}/diff_ci_cluster/{k}', lambda z: f'{z:.2f}').replace('–', ' to ')})"
                     for k in ("ca", "bb", "env", "chain")]
                  + [f"{bv(f'models/{m}/n_mis_env_rmsd_gt2')} of {bv(f'models/{m}/n_mis')}"])
    env_lo = min(BM[m]["auroc_phos_env_le1"] for m in MODELS); env_hi = max(BM[m]["auroc_phos_env_le1"] for m in MODELS)
    mis_lo = min(BM[m]["n_mis_env_le1"] for m in MODELS); mis_hi = max(BM[m]["n_mis_env_le1"] for m in MODELS)
    for x_, src in ((f2(env_lo), "auroc_phos_env_le1 (min)"), (f2(env_hi), "auroc_phos_env_le1 (max)"),
                    (mis_lo, "n_mis_env_le1 (min)"), (mis_hi, "n_mis_env_le1 (max)")):
        _rec(x_, "baseline_numbers.json:models/*/" + src)
    S.append("### Phosphate pLDDT Compared with Other Confidence Measures\n"
             + ("For all four models, phosphate pLDDT had a higher AUROC than chain-level pLDDT, with the "
                "cluster-bootstrap 95% CI of the difference above zero (Table 8). " if beats_chain else "")
             + (f"The difference from the mean pLDDT of the local environment had a CI above zero for "
                f"{_and([LABEL[m] for m in env_yes])} only. " if env_yes else
                ("For the difference from the mean pLDDT of the local environment, the CI had a lower bound of exactly "
                 f"zero for {_and([LABEL[m] for m in env_zero])} and included zero for the other models. " if env_zero else
                 "The CIs of the difference from the mean pLDDT of the local environment included zero for all four models. "))
             + ("Phosphate pLDDT did not differ measurably from the pLDDT of the residue's own Cα for any model; for "
                "Boltz-2 the two are the same value (Methods). " if not ca_yes else
                f"It exceeded the pLDDT of the residue's own Cα for {_and([LABEL[m] for m in ca_yes])}. ")
             + "".join(f"For {LABEL[m]}, the local-environment pLDDT had a higher AUROC "
                       f"({rv(f'baseline_cluster/{m}/auroc/env', f2)}) than phosphate pLDDT "
                       f"({rv(f'baseline_cluster/{m}/auroc/phos', f2)}). " for m in MODELS
                       if BC[m]["auroc"]["env"] > BC[m]["auroc"]["phos"])
             + "The counts of misplaced phosphates whose local backbone had a Cα RMSD above 2 Å were "
             + "; ".join(f"{bv(f'models/{m}/n_mis_env_rmsd_gt2')} of {bv(f'models/{m}/n_mis')} for {LABEL[m]}"
                         for m in MODELS)
             + ". On sites whose local backbone was within "
             f"1 Å, the AUROC of phosphate pLDDT was {f2(env_lo)} to {f2(env_hi)}, from {mis_lo} to {mis_hi} misplaced "
             f"sites per model; the lowest cluster-bootstrap lower bound was "
             f"{_rec(f2(min(BC[m]['auroc_env_le1_ci_cluster'][0] for m in MODELS)), 'robust_numbers.json:baseline_cluster/*/auroc_env_le1_ci_cluster lower (min)')}.\n\n"
             "**Table 8. AUROC for Misplacement of Phosphate pLDDT and Other pLDDT Measures, and Paired Differences "
             "(Phosphate minus Other; Exploratory).** Backbone is the mean over N, Cα, C and O of the residue; local "
             "environment is the mean Cα pLDDT of the superposition set. Differences were computed before rounding, with "
             "cluster-bootstrap 95% CIs.\n\n"
             + table(["model", "phosphate", "residue Cα", "backbone", "local environment", "chain", "difference vs Cα",
                      "difference vs backbone", "difference vs local environment", "difference vs chain",
                      "misplaced with local backbone error > 2 Å"], b8))
    CM = CN["models"]; CP = CN["pairs"]
    bz = [k for k in CP if k.startswith("boltz_vs_")]
    bz_hi = [CP[k]["n_sites_a_higher"] for k in bz]
    bz_md = [CP[k]["median_site_diff"] for k in bz]
    bz_p = [CP[k]["perm_p_cluster_median"] for k in bz] + [CP[k]["perm_p_continuous"] for k in bz]
    oth = [m for m in MODELS if m != "boltz"]
    ox_o = [CM[m]["median_oxygen"] for m in oth]; p_o = [CM[m]["median_p"] for m in oth]
    au_cl_lo = min(CM[m]["auroc_ci_cluster"][0] for m in MODELS)
    big2 = sorted(__import__("collections").Counter(json.loads((ROOT / "data/v2/clusters_30.json").read_text()).values()).values(), reverse=True)[:2]
    for x_, src in ((min(bz_hi), "pairs/boltz_vs_*/n_sites_a_higher (min)"), (max(bz_hi), "pairs/boltz_vs_*/n_sites_a_higher (max)"),
                    (f2(min(bz_md)), "pairs/boltz_vs_*/median_site_diff (min)"), (f2(max(bz_md)), "pairs/boltz_vs_*/median_site_diff (max)"),
                    (f2(min(bz_p)), "pairs/boltz_vs_*/perm_p (min)"), (f2(max(bz_p)), "pairs/boltz_vs_*/perm_p (max)"),
                    (f2(min(ox_o)), "models/*/median_oxygen (min, non-Boltz)"), (f2(max(ox_o)), "models/*/median_oxygen (max, non-Boltz)"),
                    (f2(min(p_o)), "models/*/median_p (min, non-Boltz)"), (f2(max(p_o)), "models/*/median_p (max, non-Boltz)"),
                    (f2(au_cl_lo), "models/*/auroc_ci_cluster lower (min)"), (big2[0], "data/v2/clusters_30.json largest"),
                    (big2[1], "data/v2/clusters_30.json second largest"), (big2[0] + big2[1], "data/v2/clusters_30.json two largest")):
        _rec(x_, "continuous_numbers.json:" + src)
    other_p = [CP[k]["perm_p_cluster_median"] for k in CP if not k.startswith("boltz_vs_")] + \
              [CP[k]["perm_p_mis_cluster"] for k in CP if CP[k]["perm_p_mis_cluster"] is not None]
    _rec(f2(min(other_p)), "continuous_numbers.json:pairs/(non-Boltz median, all 2 A cluster)/perm_p (min)")
    threshold_pairs = CN["threshold_pairs"]
    boltz_1a = [(f"boltz_vs_{m}", threshold_pairs[f"boltz_vs_{m}"]["1.0"]["perm_p_cluster"]) for m in oth]
    min_1a_pair, min_1a_p = min(boltz_1a, key=lambda x: x[1])
    min_1a_p_fmt = _rec(f2(min_1a_p), f"continuous_numbers.json:threshold_pairs/{min_1a_pair}/1.0/perm_p_cluster")
    max_1a_p_fmt = _rec(f2(max(p for _, p in boltz_1a)), "continuous_numbers.json:threshold_pairs/boltz_vs_*/1.0/perm_p_cluster (max)")
    higher_threshold_p = [v_ for pair in threshold_pairs.values() for threshold, v_ in pair.items() if threshold != "1.0" for v_ in [v_["perm_p_cluster"]]]
    min_higher_threshold_p_fmt = _rec(f2(min(higher_threshold_p)), "continuous_numbers.json:threshold_pairs/all pairs/>1.5, >2.0, >3.0/perm_p_cluster (min)")
    other_1a_counts = [CM[m]["n_gt"]["1.0"] for m in oth]
    other_1a_min = _rec(min(other_1a_counts), "continuous_numbers.json:models/non-Boltz/n_gt/1.0 (min)")
    other_1a_max = _rec(max(other_1a_counts), "continuous_numbers.json:models/non-Boltz/n_gt/1.0 (max)")
    chai_median_p_fmt = _rec(f2(CP["boltz_vs_chai"]["perm_p_cluster_median"]), "continuous_numbers.json:pairs/boltz_vs_chai/perm_p_cluster_median")
    mean_p = [CP[k]["perm_p_continuous"] for k in bz]
    mean_p_min = _rec(f2(min(mean_p)), "continuous_numbers.json:pairs/boltz_vs_*/perm_p_continuous (min)")
    mean_p_max = _rec(f2(max(mean_p)), "continuous_numbers.json:pairs/boltz_vs_*/perm_p_continuous (max)")
    for t_ in ("1.0", "1.5", "3.0"):
        lit(t_, "error thresholds of addendum A2 (scripts/v2_continuous.py THR)")
    b9 = [[LABEL[m]] + [cv(f"models/{m}/n_gt/{t}") for t in ("1.0", "1.5", "2.0", "3.0")]
          + [cv(f"models/{m}/median_p", f2), cv(f"models/{m}/median_oxygen", f2)] for m in MODELS]
    S.append("### Sequence Clusters and Continuous Placement Error\n"
             f"At 30% sequence identity the {cv('n_chains')} chains formed {cv('n_clusters')} clusters; the two largest "
             f"held {big2[0]} and {big2[1]} chains, all protein kinases (Table S3). Boltz-2 had a higher placement error "
             f"than each other model at {min(bz_hi)} to {max(bz_hi)} of the {nsi} sites (errors rounded to 0.01 Å; "
             f"{_rec(min(RN['ties'].values()), 'robust_numbers.json:ties (min)')} to "
             f"{_rec(max(RN['ties'].values()), 'robust_numbers.json:ties (max)')} exact ties per pair), with a median difference of {f2(min(bz_md))} to "
             f"{f2(max(bz_md))} Å. The difference was larger for the oxygens than for the phosphorus: the median oxygen error of Boltz-2 was "
             f"{cv('models/boltz/median_oxygen', f2)} Å against {f2(min(ox_o))} to {f2(max(ox_o))} Å, whereas its median "
             f"phosphorus displacement was {cv('models/boltz/median_p', f2)} Å against {f2(min(p_o))} to {f2(max(p_o))} Å "
             f"(Table 9). At the >1 Å threshold, Boltz-2 exceeded the threshold at {cv('models/boltz/n_gt/1.0')} of {cv('n_sites')} sites, compared with "
             f"{other_1a_min} to {other_1a_max} for the other models. The three Boltz-2 pairwise cluster tests at this threshold gave unadjusted "
             f"P = {min_1a_p_fmt} to {max_1a_p_fmt}; the nominal P < 0.05 comparison was Boltz-2 versus OpenFold3. At >1.5, >2 and >3 Å, none of the six model pairs had P < 0.05 (smallest P = {min_higher_threshold_p_fmt}). "
             f"The continuous-error median comparison was nominally different only for Boltz-2 versus Chai-1 (P = {chai_median_p_fmt}); the mean-error cluster tests gave P = {mean_p_min} to {mean_p_max}. "
             f"These are exploratory, unadjusted pairwise tests. Boltz-2's higher oxygen error than phosphorus displacement is descriptive; oxygen error was not separately tested.\n\n"
             "**Table 9. Sites above Four Error Thresholds, and Phosphorus and Oxygen Error (Exploratory)**\n\n"
             + table(["model", "> 1.0 Å", "> 1.5 Å", "> 2.0 Å", "> 3.0 Å", "median phosphorus displacement (Å)",
                      "median oxygen error (Å)"], b9))
    # ---------------- Table 10: reference quality, crystal environment, resampling unit (post-review)
    RQ, RE = RN["quality"], RN["environment"]
    b10 = []
    for m in MODELS:
        q = f"models/{m}"
        b10.append([LABEL[m],
                    f"{rci(q + '/rate_ci_chain', label='')}; {rci(q + '/auroc_ci_chain', f2, '')}",
                    rv(q + "/rate_cluster_weighted", pct),
                    f"{rv(q + '/quality_ok_mis')} of {rv(q + '/quality_ok_sites')}; {rv(q + '/auroc_quality_ok', f2)}",
                    f"{rv(q + '/lowb_mis')} of {rv(q + '/lowb_sites')}; {rv(q + '/auroc_lowb', f2)}",
                    f"{rv(q + '/nopartner_mis')} of {rv(q + '/nopartner_sites')}; {rv(q + '/auroc_nopartner', f2)}",
                    f"{rv(q + '/partner_mis')} of {rv(q + '/partner_sites')}"])
    hib = [RN["models"][m]["n_mis"] - RN["models"][m]["lowb_mis"] for m in MODELS]
    nhib = RQ["n_high_b"]
    lowb_r = [RN["models"][m]["lowb_mis"] / RN["models"][m]["lowb_sites"] for m in MODELS]
    hib_r = [h / nhib for h in hib]
    npart_r = [RN["models"][m]["nopartner_mis"] / RN["models"][m]["nopartner_sites"] for m in MODELS]
    cw = [RN["models"][m]["rate_cluster_weighted"] for m in MODELS]
    for x_, src in ((min(hib), "n_mis - lowb_mis (min)"), (max(hib), "n_mis - lowb_mis (max)"),
                    (pct(min(lowb_r)), "lowb rate (min)"), (pct(max(lowb_r)), "lowb rate (max)"),
                    (pct(min(hib_r)), "high-B rate (min)"), (pct(max(hib_r)), "high-B rate (max)"),
                    (pct(min(npart_r)), "no-partner rate (min)"), (pct(max(npart_r)), "no-partner rate (max)"),
                    (pct(min(cw)), "rate_cluster_weighted (min)"), (pct(max(cw)), "rate_cluster_weighted (max)")):
        _rec(x_, "robust_numbers.json:models/*/" + src)
    pm = [RN["models"][m]["partner_mis"] for m in MODELS]
    _rec(min(pm), "robust_numbers.json:models/*/partner_mis (min)"); _rec(max(pm), "robust_numbers.json:models/*/partner_mis (max)")
    S.append("### Reference Quality and Crystal Environment of the Phosphate\n"
             f"Of the {rv('n_sites')} crystal phosphates, {rv('quality/n_occ_lt1')} had an atom with occupancy below 1, "
             f"{rv('quality/n_altloc')} had an alternative conformation and {rv('quality/n_high_b')} had a mean B-factor "
             f"more than twice the chain median Cα B-factor (median ratio {rv('quality/median_rel_b', f2)}). Misplacement was "
             f"numerically more frequent at the high-B sites ({min(hib)} to {max(hib)} of {nhib}, {pct(min(hib_r))} to {pct(max(hib_r))}) "
             f"than at the other {rv('models/boltz/lowb_sites')} sites ({pct(min(lowb_r))} to {pct(max(lowb_r))}), so part of "
             "the measured misplacement is at phosphates whose crystal position is less well defined. In the crystal, "
             f"{rv('environment/n_partner')} phosphates contacted another chain ({rv('environment/n_other_chain')}), a ligand "
             f"or ion ({rv('environment/n_ligand')}) or a symmetry mate ({rv('environment/n_symmetry')}); these "
             f"partner-dependent sites held {min(pm)} to {max(pm)} of the misplaced sites per model. Without them, "
             f"misplacement was {pct(min(npart_r))} to {pct(max(npart_r))} and the AUROC of phosphate pLDDT stayed between "
             f"{f2(min(RN['models'][m]['auroc_nopartner'] for m in MODELS))} and "
             f"{f2(max(RN['models'][m]['auroc_nopartner'] for m in MODELS))} (Table 10). Weighting each sequence cluster "
             f"equally gave misplacement rates of {pct(min(cw))} to {pct(max(cw))}, higher than the site-weighted rates. "
             f"On the {xv('hq_sites')} sites (in {xv('hq_chains')} chains and {xv('hq_clusters')} clusters) that met all three "
             "conditions (occupancy 1 with no alternative conformation, relative B-factor of 2 or lower, no partner "
             "contact), the number misplaced and the AUROC were " + "; ".join(f"{xv(f'models/{m}/hq_mis')} and {xv(f'models/{m}/hq_auroc', f2)} for {LABEL[m]}" for m in MODELS)
             + "; with so few misplaced sites these AUROC values are imprecise.\n\n"
             "**Table 10. Sensitivity of the Misplacement Rate and AUROC to the Resampling Unit, Reference Quality and "
             "Crystal Environment (Exploratory).** In the fourth to sixth columns, each cell gives misplaced sites of the "
             "sites kept, then the AUROC of phosphate pLDDT on those sites.\n\n"
             + table(["model", "chain-bootstrap 95% CIs (rate; AUROC)", "cluster-weighted rate",
                      "occupancy 1, no alternative conformation", "relative B-factor ≤ 2", "no partner contact",
                      "partner-dependent sites misplaced"], b10))
    _rec(f2(min(RN['models'][m]['auroc_nopartner'] for m in MODELS)), "robust_numbers.json:models/*/auroc_nopartner (min)")
    _rec(f2(max(RN['models'][m]['auroc_nopartner'] for m in MODELS)), "robust_numbers.json:models/*/auroc_nopartner (max)")
    # ---------------- D2: hydroxyl-oxygen control and superposition sensitivity
    CT = D2["control"]; SP = D2["superposition"]
    un_au = [CT[m]["unmod_auroc"] for m in MODELS]; ph_au = [CT[m]["phos_auroc"] for m in MODELS]
    un_r = [CT[m]["unmod_rate"] for m in MODELS]; ph_r = [CT[m]["phos_rate"] for m in MODELS]
    d_above = [m for m in MODELS if CT[m]["auroc_diff_ci"][0] > 0]
    r_above = [m for m in MODELS if CT[m]["rate_diff_ci"][0] > 0]
    for x_, src in ((f2(min(un_au)), "control/*/unmod_auroc (min)"), (f2(max(un_au)), "control/*/unmod_auroc (max)"),
                    (f2(min(ph_au)), "control/*/phos_auroc (min)"), (f2(max(ph_au)), "control/*/phos_auroc (max)"),
                    (pct(min(un_r)), "control/*/unmod_rate (min)"), (pct(max(un_r)), "control/*/unmod_rate (max)"),
                    (pct(min(ph_r)), "control/*/phos_rate (min)"), (pct(max(ph_r)), "control/*/phos_rate (max)")):
        _rec(x_, "d2_numbers.json:" + src)
    t11 = [[LABEL[m], f"{dv(f'control/{m}/phos_n_mis')} ({dv(f'control/{m}/phos_rate', pct)})",
            f"{dv(f'control/{m}/unmod_n_mis')} ({dv(f'control/{m}/unmod_rate', pct)})",
            f"{dv(f'control/{m}/phos_auroc', f2)} ({dci(f'control/{m}/phos_auroc_ci')})",
            f"{dv(f'control/{m}/unmod_auroc', f2)} ({dci(f'control/{m}/unmod_auroc_ci')})",
            f"{dv(f'control/{m}/auroc_diff', f2)} ({dci(f'control/{m}/auroc_diff_ci')})"] for m in MODELS]
    labs = [("8", "8 Å"), ("12", "12 Å (primary)"), ("16", "16 Å"), ("global", "whole chain")]
    t12 = [[LABEL[m]] + [f"{dv(f'superposition/{m}/{k}/n_mis')}" + ("" if k == "12" else f" ({dv(f'superposition/{m}/{k}/n_reclassified_vs_12')})")
                         + f"; {dv(f'superposition/{m}/{k}/auroc', f2)}" for k, _ in labs] for m in MODELS]
    gl_mis = [SP[m]["global"]["n_mis"] for m in MODELS]; gl_au = [SP[m]["global"]["auroc"] for m in MODELS]
    r16 = [SP[m]["16"]["n_reclassified_vs_12"] for m in MODELS]; r8 = [SP[m]["8"]["n_reclassified_vs_12"] for m in MODELS]
    for x_, src in ((min(gl_mis), "global n_mis (min)"), (max(gl_mis), "global n_mis (max)"), (f2(min(gl_au)), "global auroc (min)"),
                    (f2(max(gl_au)), "global auroc (max)"), (min(r16), "16 reclassified (min)"), (max(r16), "16 reclassified (max)"),
                    (min(r8), "8 reclassified (min)"), (max(r8), "8 reclassified (max)")):
        _rec(x_, "d2_numbers.json:superposition/*/" + src)
    S.append("### Unmodified Hydroxyl Residues as a Control, and Superposition Sensitivity\n"
             f"In the same predictions, the hydroxyl oxygen of {dv('n_unmod', lambda x: f'{x:,}')} unmodified Ser, Thr and Tyr "
             f"residues was misplaced (error above 2.0 Å) at {pct(min(un_r))} to {pct(max(un_r))} of residues per model, and the "
             f"ester oxygen of the {dv('n_phos')} phosphorylated residues at {pct(min(ph_r))} to {pct(max(ph_r))} (Table 11). "
             f"Low pLDDT of the hydroxyl oxygen was associated with its misplacement for the unmodified residues as well, with an AUROC "
             f"of {f2(min(un_au))} to {f2(max(un_au))}, against {f2(min(ph_au))} to {f2(max(ph_au))} for the same oxygen of the "
             "phosphorylated residues. "
             + (f"The cluster-bootstrap CI of the AUROC difference (phosphorylated minus unmodified) was above zero for "
                f"{_and([LABEL[m] for m in d_above])} and included zero for the other models. " if d_above else
                "The cluster-bootstrap CIs of the AUROC difference included zero for all four models. ")
             + "The association of pLDDT with local placement error is therefore not specific to phosphorylated residues; "
             "pLDDT tracks the placement of these side chains in general, and the phosphosites are a subset in which it does "
             "so at least to the same degree.\n\n"
             f"The primary superposition set used a 12 Å radius. With a 16 Å radius, {min(r16)} to {max(r16)} sites "
             f"per model changed class; with 8 Å, {min(r8)} to {max(r8)} changed. After superposition on the whole chain, "
             f"{min(gl_mis)} to {max(gl_mis)} sites per model were above 2.0 Å, because global superposition adds domain "
             f"and loop displacement to the local error, and the AUROC of phosphate pLDDT was {f2(min(gl_au))} to "
             f"{f2(max(gl_au))} (Table 12).\n\n"
             "**Table 11. Hydroxyl-Oxygen Placement and pLDDT for Phosphorylated and Unmodified Ser, Thr and Tyr in the "
             "Same Predictions (Exploratory).** Misplaced: oxygen error above 2.0 Å after local superposition. AUROC of the "
             "oxygen pLDDT with cluster-bootstrap 95% CIs; the difference is phosphorylated minus unmodified.\n\n"
             + table(["model", f"phosphorylated misplaced (of {D2['n_phos']})", f"unmodified misplaced (of {D2['n_unmod']:,})",
                      "AUROC phosphorylated", "AUROC unmodified", "AUROC difference"], t11) + "\n\n"
             "**Table 12. Phosphate Misplacement and AUROC by Superposition Set (Exploratory).** Each cell gives the "
             "number of sites above 2.0 Å (in parentheses, sites that changed class relative to the 12 Å set), then the "
             "AUROC of phosphate pLDDT.\n\n"
             + table(["model"] + [l for _, l in labs], t12))
    # ---------------- D3 (A11): error decomposition, phosphate geometry, matched control
    DE, GE, MC = D3["decomposition"], D3["geometry"], D3["matched_control"]
    CT = D4["crosstab"]
    for m in MODELS:
        for k_ in ("n_mis", "frame_hi_ca_hi"):
            _rec(CT[m][k_], f"d4_numbers.json:crosstab/{m}/{k_}")
        _rec(CT[m]["frame_hi_ca_hi"] + CT[m]["frame_lo_ca_hi"], f"d4_numbers.json:crosstab/{m}/frame_*_ca_hi (sum)")
    oth = [m for m in MODELS if m != "boltz"]
    sc = [DE[m]["n_mis_sidechain"] for m in MODELS]; bb = [DE[m]["n_mis_backbone"] for m in MODELS]
    mc_above = [m for m in MODELS if MC[m]["diff_ci"][0] > 0]
    mc_lo = _rec(f2(min(MC[m]["unmod_reweighted_auroc"] for m in MODELS)), "d3_numbers.json:matched_control/*/unmod_reweighted_auroc (min)")
    mc_hi = _rec(f2(max(MC[m]["unmod_reweighted_auroc"] for m in MODELS)), "d3_numbers.json:matched_control/*/unmod_reweighted_auroc (max)")
    for x_, src in ((min(sc), "n_mis_sidechain (min)"), (max(sc), "n_mis_sidechain (max)"), (min(bb), "n_mis_backbone (min)"), (max(bb), "n_mis_backbone (max)")):
        _rec(x_, "d3_numbers.json:decomposition/*/" + src)
    t13 = [[LABEL[m], f"{DE[m]['n_mis']}", f"{DE[m]['n_mis_sidechain']}", f"{DE[m]['n_mis_backbone']}",
            f2(DE[m]["auroc_frame"]), f"{GE[m]['n_groups_any_out']} ({DE[m]['n_badgeom_mis']})",
            f"{f2(MC[m]['unmod_reweighted_auroc'])} ({f2(MC[m]['unmod_reweighted_auroc_ci'][0])} to {f2(MC[m]['unmod_reweighted_auroc_ci'][1])})",
            f"{f2(MC[m]['diff'])} ({f2(MC[m]['diff_ci'][0])} to {f2(MC[m]['diff_ci'][1])})"] for m in MODELS]
    for row_, m in zip(t13, MODELS):
        for c_ in row_[1:]:
            _rec(c_, f"d3_numbers.json:{m} (Table 13 row)")
    S.append("### Error Decomposition, Phosphate Geometry and a Matched Control\n"
             f"After superposition on the backbone of the phosphorylated residue and its two neighbors, {min(sc)} to {max(sc)} "
             f"of the misplaced phosphates per model were still above 2.0 Å, and the other {min(bb)} to {max(bb)} fell "
             "below it (Table 13). This residue-frame test does not separate side-chain from backbone error: a different "
             "local backbone conformation also turns the side chain within that frame, and the local Cα RMSD of residues "
             f"i−2 to i+2 was above 1.0 Å at {_and([str(CT[m]['frame_hi_ca_hi'] + CT[m]['frame_lo_ca_hi']) for m in MODELS])} "
             f"of the {_and([str(CT[m]['n_mis']) for m in MODELS])} misplaced sites ({_and([LABEL[m] for m in MODELS])}), "
             f"including {_and([str(CT[m]['frame_hi_ca_hi']) for m in MODELS])} that were above 2.0 Å in the residue frame. "
             "Misplacement therefore usually came with some local backbone displacement; side-chain torsions were not analyzed. "
             f"With one run per chain, Boltz-2 produced a distorted phosphate group at "
             f"{ev('geometry/boltz/n_groups_any_out')} of "
             f"{ev('geometry/boltz/n_groups')} sites, {ev('decomposition/boltz/n_badgeom_wellplaced')} of them at sites "
             f"not counted as misplaced, with terminal P–O bonds as short as {ev('geometry/boltz/term_min', f2)} Å "
             f"({fv('geometry_detail/boltz/n_term_bonds_lt_1_0')} of {_rec(3 * eg('geometry/boltz/n_groups'), 'd3_numbers.json:geometry/boltz/n_groups x 3')} terminal bonds below 1.0 Å; Figure S1). These values "
             "were read directly from the atom records of the Boltz-2 output files, and the groups were scored as written, "
             "with no repair. The optional Boltz-2 physical steering potentials, which steer sampling toward physically valid "
             "geometry, were not used here and may explain the distortion; this was not tested. The median Boltz-2 residue pLDDT was "
             f"{fv('geometry_detail/boltz/plddt_median_bad', f1)} at distorted and {fv('geometry_detail/boltz/plddt_median_ok', f1)} "
             "at intact groups, so pLDDT did not flag the distortion. Judged on the phosphorus atom alone, which the terminal "
             f"oxygens do not affect, Boltz-2 misplaced {fv('geometry_detail/boltz/n_mis_p_atom')} sites "
             + ("(all of them also misplaced by RMSD)" if fg('geometry_detail/boltz/n_mis_both') == fg('geometry_detail/boltz/n_mis_p_atom')
                else f"({fv('geometry_detail/boltz/n_mis_both')} of them also misplaced by RMSD)")
             + f" with an AUROC of "
             f"{fv('geometry_detail/boltz/auroc_p_atom', f2)}. Chai-1, "
             f"Protenix-v1 and OpenFold3 produced {_and([str(GE[m]['n_groups_any_out']) for m in oth])} distorted groups, "
             f"and the crystal groups {ev('geometry/crystal/n_groups_any_out')}. Distortion of the Boltz-2 group is "
             "consistent with its larger oxygen error at a similar phosphorus displacement (Table 9). When the unmodified "
             "residues were weighted to match the phosphosites on residue type and local backbone error, their AUROC was "
             f"{mc_lo} to {mc_hi}; the CI of the difference from the phosphosite AUROC was above zero for "
             + (_and([LABEL[m] for m in mc_above]) if mc_above else "no model") + " and included zero for "
             + _and([LABEL[m] for m in MODELS if m not in mc_above]) + ". The "
             f"{_rec(format(D4['control_sample']['n_unmod'], ','), 'd4_numbers.json:control_sample/n_unmod')} unmodified "
             f"residues came from the same {fv('control_sample/n_chains')} chains and {fv('control_sample/n_clusters')} "
             "clusters as the phosphosites, so they are not independent observations; all CIs resample clusters. "
             "As a measure that needs no superposition, the lDDT of the phosphorus atom over the crystal Cα atoms within "
             f"15 Å (median {_and([fv(f'superposition_free/{m}/lddt_p_median_mis', f2) for m in MODELS])} at misplaced and "
             f"{_and([fv(f'superposition_free/{m}/lddt_p_median_ok', f2) for m in MODELS])} at well-placed sites) correlated "
             "with the placement error (Spearman ρ "
             + "; ".join(f"{fv(f'superposition_free/{m}/rho_lddt_rmsd', f2)} for {LABEL[m]}" for m in MODELS)
             + "). The phosphate pLDDT correlated with this lDDT (ρ "
             + "; ".join(f"{fv(f'superposition_free/{m}/rho_plddt_lddt', f2)} "
                         f"({_rec(f2(fg(f'superposition_free/{m}/rho_plddt_lddt_ci')[0]) + ' to ' + f2(fg(f'superposition_free/{m}/rho_plddt_lddt_ci')[1]), f'd4_numbers.json:superposition_free/{m}/rho_plddt_lddt_ci')})"
                         f" for {LABEL[m]}" for m in MODELS)
             + ", cluster-bootstrap 95% CIs) and with the continuous placement error (ρ "
             + "; ".join(f"{fv(f'superposition_free/{m}/rho_plddt_rmsd', f2)} for {LABEL[m]}" for m in MODELS)
             + "), so the association was also seen without the local superposition.\n\n"
             "**Table 13. Error Decomposition, Distorted Phosphate Groups and Matched Hydroxyl-Oxygen Control "
             "(Exploratory).** Residue frame above 2.0 Å: misplaced sites whose phosphate RMSD stays above 2.0 Å after "
             "superposition on the residue frame; at or below: the remainder (the labels describe the test, not a cause). Residue-frame AUROC: AUROC of phosphate "
             "pLDDT for a residue-frame RMSD above 2.0 Å. Distorted: groups with a bond or angle outside the stated "
             "ranges, of 93 (in parentheses, at misplaced sites). Matched control: AUROC of the unmodified hydroxyl "
             "oxygens weighted to the phosphosite distribution over residue type and local backbone error, and the "
             "difference (phosphorylated minus matched unmodified), with cluster-bootstrap 95% CIs.\n\n"
             + table(["model", "misplaced", "residue frame > 2.0 Å", "residue frame ≤ 2.0 Å", "residue-frame AUROC",
                      "distorted groups", "matched unmodified AUROC", "AUROC difference"], t13))
    # ---------------- changes vs v1.4
    RESP.append("## Changes from version 1.4\n"
             "Version 1.4 was reviewed internally with four points: Chai-1 lost 28% of chains to container or GPU errors, "
             "Protenix was missing, the chai-lab version was not recorded, and one diffusion sample was used. The review "
             "asked for these to be rerun or for the comparison to be cut. Everything was rerun under a plan fixed before "
             "the batch started.\n\n"
             "1. **Chai-1 failures.** The cluster logs showed that all 31 failed Chai-1 tasks ran on a node with a GTX "
             "1070 (compute capability sm_61), for which the cu128 container has no kernels. They were not memory or MSA "
             "failures. Version 1.4 recorded a cause for 13 of them and called 2 of those storage errors, which was "
             f"wrong. In version 2, every task is pinned to RTX 3090 nodes and checks the card before running. Chai-1 has "
             f"{v('n_final_failures/chai')} final failures{' so far' if partial else ''} (Supporting Information, Table S5).\n"
             "2. **Protenix missing.** The Protenix-v1 container (cu126) had been scheduled on an RTX 5060 Ti (sm_120) "
             "and failed. On the RTX 3090 it runs, and Protenix-v1 is now evaluated "
             + ("on the same chains as the other models." if not N["failures"]["protenix"] else
                "on the paired chains shared with the other models.") + " It uses its own MSA server, while the other three use ColabFold, so differences between Protenix-v1 "
             "and the other models may partly reflect the MSA source (Methods).\n"
             "3. **Versions not recorded.** Every workflow is frozen by commit, and every run writes its GPU to `gpu.txt` "
             "and its package versions to `versions.txt` (Table 1). The chai-lab version is " + v("frozen/chai/packages") + ".\n"
             f"4. **One diffusion sample.** Every model now runs {lit('5', 'RERUN_PLAN.md fixed design')} samples, and "
             "the scored sample is the model's own top-ranked one, fixed before the batch. The spread over the samples is "
             "reported (Table 4).\n\n"
             "Other changes: inputs use the full deposited entity sequence instead of the modeled residues with chain "
             "breaks joined; residues are mapped by `label_seq_id`; the primary analysis is paired over all four models; "
             "model comparisons use discordant sites only; and homology is computed on the v2 sequences at both training "
             "cutoffs, 2023-06-01 for Boltz-2 and 2021-09-30 for Protenix-v1 and OpenFold3, with Chai-1's own cutoff "
             "(12 January 2021) used for its phosphorylated-homologue labels. The review's "
             "alternative, cutting the model comparison, was not needed once all four models ran on the same chains; the "
             "comparison is kept but restricted to paired sites and discordant pairs. Because the inputs changed, version 1.4 and version 2 numbers are not directly "
             "comparable.")
    for s_, src in [("28%", "Gabe's v1.4 review (RERUN_PLAN.md)"), ("31", "RERUN_PLAN.md diagnosis (Loki, 2026-11-15)"),
                    ("13", "RERUN_PLAN.md diagnosis"), ("2", "RERUN_PLAN.md diagnosis (storage errors)"),
                    ("four", "review points"), ("1070", "GPU model name (RERUN_PLAN.md)"), ("5060", "GPU model name")]:
        lit(s_, src)

    # ---------------- discussion
    rts = [g(f"paired/{m}/frac_misplaced") for m in MODELS]
    shared = ("largely shared" if 2 * g('n_sites_all4_misplaced') > g('n_sites_any_misplaced') else "only partly shared")
    hi_conf_mis = any(g(f'paired/{m}/n_mis_plddt_ge90') for m in MODELS)
    gt90a, gt90b = g('homology_bins/2023-06-01/all_chains_planned/gt90'), g('homology_bins/2021-09-30/all_chains_planned/gt90')
    conf_par = (
             ((f"No site with a phosphate pLDDT of 90 or higher ({_and([LABEL[m] for m in hi_models])} only) was misplaced, but this in-sample observation rests on "
               f"{hcl_txt} clusters and does not validate a threshold (Table S6). ") if not hi_conf_mis else
                "A high phosphate pLDDT did not exclude misplacement. ")
             + "In a deposited data and code record, Fellinger et al. reported that pLDDT does not flag the distortion of the Cα atom of phosphorylated "
             "residues by AlphaFold 3 and Chai-1.<sup>10</sup> The two results concern different atoms and different "
             "errors and are not directly comparable: Fellinger et al. measured the geometry of the Cα, whereas here the "
             "confidence of the residue was associated with the placement error of its phosphate. "
             + ("Phosphate pLDDT could not be distinguished from the pLDDT of the residue's own Cα (Table 8), so these "
                "data do not show that the signal is specific to the phosphate atoms. " if not ca_yes else "")
             + "Local backbone error may account for part of the association, because "
             + f"{min(BM[m]['n_mis_env_rmsd_gt2'] for m in MODELS)} to {max(BM[m]['n_mis_env_rmsd_gt2'] for m in MODELS)} "
             "of the misplaced phosphates per model had a local Cα RMSD above 2 Å; on sites whose local backbone was within "
             f"1 Å the AUROC was {f2(env_lo)} to {f2(env_hi)}, but this estimate rests on {mis_lo} to {mis_hi} misplaced "
             "sites per model. The median phosphate pLDDT differed between models although "
             "their misplacement rates were similar (Table 3); whether the numerical pLDDT scales are comparable between "
             f"models was not established. Within sequence clusters the AUROC was {wc_lo} to {wc_hi}, lower than the pooled "
             f"value for {len(wc_lower)} of the four models, and clusters "
             "with lower mean pLDDT had more misplaced sites, so part of the association reflects differences between "
             "protein families. In this benchmark, low phosphate pLDDT ranked misplaced phosphates within each model; no "
             "threshold was validated.")
    seen_disc = ""
    if HP is not None:
        rds = {m: 100 * HP["models"][m]["risk_difference_none_minus_found"] for m in MODELS}
        rd_lo = _rec(f"{min(rds[m] for m in MODELS if m != 'protenix'):.1f}", "homology_phospho_numbers.json:models/non-Protenix/risk_difference (min, pp)")
        rd_hi = _rec(f"{max(rds[m] for m in MODELS if m != 'protenix'):.1f}", "homology_phospho_numbers.json:models/non-Protenix/risk_difference (max, pp)")
        rd_px = _rec(f"{rds['protenix']:.1f}", "homology_phospho_numbers.json:models/protenix/risk_difference (pp)")
        mixed = [HP["models"][m]["n_mixed_clusters"] for m in MODELS]
        mixed_min = _rec(min(mixed), "homology_phospho_numbers.json:models/*/n_mixed_clusters (min)")
        mixed_max = _rec(max(mixed), "homology_phospho_numbers.json:models/*/n_mixed_clusters (max)")
        seen_disc = (
            "The pooled misplacement rate was numerically higher when no phosphorylated PDB homologue was identified, "
            f"by {rd_lo} to {rd_hi} percentage points for Boltz-2, Chai-1 and OpenFold3 and by {rd_px} percentage points for Protenix-v1 "
            "(Table 7). Cluster-level paired tests were based on only "
            f"{mixed_min} to {mixed_max} sequence clusters that contained both label groups; with so few clusters an exact "
            "two-sided sign-flip test cannot give P below "
            + _and([f"{_rec(fp(2 / 2 ** k), f'exact sign-flip floor 2/2^{k}')} with {k} clusters" for k in sorted(set(mixed))])
            + ", so these tests could not detect an association. This exploratory pattern does not show that the models reproduce phosphorylation seen in "
            "training; the PDB search cannot establish whether a model encountered a site through distillation or "
            "another source.")
    S.append("## DISCUSSION\n"
             f"In this study, Boltz-2, Chai-1, Protenix-v1 and OpenFold3 were compared on phosphosites in "
             f"{v('n_chains_planned')} protein chains from crystal structures released after the training cutoffs of all four models. "
             "The models received the same input sequences and the same number of samples, but each ran with its own "
             "settings: recycling, diffusion steps, precision and, for Protenix-v1, the MSA server differed "
             "(Structure Prediction), and each chain was run with one seed. "
             + ("Low pLDDT at the phosphorylated residue was associated with misplaced phosphates for all four models. "
                "The same association held for the hydroxyl oxygen of unmodified Ser, Thr and Tyr in the same chains (Table 11), "
                "so it reflects how pLDDT tracks local side-chain placement in general rather than a property of the "
                "phosphate. For a user, the practical point is that the residue pLDDT at a phosphosite can be read in "
                "the same way as at any other side chain; it ranks the phosphosites most likely to be misplaced. " if headline else "")
             + f"Misplacement rates were similar across models, and the pairs of models disagreed at too few sites for the paired comparisons to "
             "detect a difference at that threshold (Table 4). Below that threshold, Boltz-2 had more sites with an error "
             "above 1 Å than the other models (Table 9), and its predicted phosphate group was distorted at most sites, "
             "including well-placed ones (Table 13), which a placement threshold alone does not reveal. Most misplacement, "
             "for all four models, lay in the side chain rather than in the local backbone (Table 13).\n\n"
             + conf_par + "\n\n"
             + f"Misplacement was {shared}: {v('n_sites_all4_misplaced')} of the {v('n_sites_any_misplaced')} sites "
             "misplaced by any model were misplaced by all four. The marginal rates are descriptive, and differences "
             "between models were tested only by the paired comparisons.\n\n"
             + ("Most" if 2 * gt90a > g('n_chains_planned') else "Some")
             + f" chains ({v('homology_bins/2023-06-01/all_chains_planned/gt90')} of {v('n_chains_planned')} at the "
             f"1 June 2023 cutoff and {v('homology_bins/2021-09-30/all_chains_planned/gt90')} at the 30 September 2021 "
             "cutoff) had a close training-period homologue. Stephenson et al. reported that the choice of homology filter "
             "changes the apparent performance of structure prediction models;<sup>15</sup> the present set contains too few "
             "chains without a close homologue to test this for phosphosites. "
             + seen_disc + "\n\n"
             "Each chain was predicted alone, without partner chains "
             "or ligands, so phosphates bound at interfaces lost their partner; " + rv("environment/n_partner") + " of the "
             + rv("n_sites") + " crystal phosphates had such a contact, and the association with pLDDT remained "
             "when they were excluded (Table 10). A second caveat is that " + rv("quality/n_high_b") + " crystal phosphates had a high "
             "relative B-factor and held more of the misplaced sites, so some misplacement may reflect an uncertain reference "
             "position. A third caveat is that Protenix-v1 used a "
             "different MSA server from Boltz-2, Chai-1 and OpenFold3, so differences involving Protenix-v1 may partly "
             "reflect the alignments. A fourth caveat is that the homology search covered the PDB only, not the distillation "
             "sets of the models. In addition, crystal "
             f"phosphate positions carry their own coordinate uncertainty at the resolutions of this set ({ev('flow/selected_max_res')} Å or better), and each pair of models "
             f"disagreed at {min(c['n_discordant'] for c in N['pairwise'].values())} to "
             f"{max(c['n_discordant'] for c in N['pairwise'].values())} sites only, which limits the power of the paired "
             "comparisons. The chains also fall into few sequence clusters, two of which hold most of the set, so the "
             "number of independent proteins is smaller than the number of chains and the results describe these protein "
             "families more than phosphoproteins in general. The higher placement error of Boltz-2 lay mainly in the "
             "non-bridging oxygens, not in the phosphorus position; this descriptive difference was not tested separately "
             "and its effect on hydrogen-bond geometry was not measured. Further evaluation on phosphoproteins without a close training-period homologue, and with partner "
             "chains and ligands included, will be necessary to establish whether these placement rates hold outside the "
             "training distribution. AlphaFold 3 was not evaluated (Introduction), so the results cover four openly "
             "available co-folding models, not all current models."
             + (f" This draft is partial: {nch} of {v('n_chains_planned')} chains are paired so far, and the intervals "
                "are wide." if partial else ""))
    pw_c = pw_txt[0].lower() + pw_txt[1:-1] + "; Table 4)"
    S.append("## CONCLUSIONS\n"
             + (f"Low pLDDT at the phosphorylated residue was associated with misplaced phosphates in "
                f"Boltz-2, Chai-1, Protenix-v1 and OpenFold3" + (", more strongly than chain-level pLDDT" if beats_chain
                else "") + (", but not measurably more strongly than the pLDDT of the same residue's Cα" if not ca_yes else "") + f". The four models misplaced the phosphate group by more than {v('mis_threshold_A')} Å at "
                f"{pct(min(rts))} to {pct(max(rts))} of the {rv('n_sites')} sites of this benchmark, and {pw_c}. "
                "The association was of the same kind for unmodified hydroxyl side chains, so it is a general property of "
                "pLDDT and not specific to phosphorylation. AlphaFold 3 was not evaluated. " if headline else
                f"Boltz-2, Chai-1, Protenix-v1 and OpenFold3 misplaced the phosphate group by more than "
                f"{v('mis_threshold_A')} Å at {pct(min(rts))} to {pct(max(rts))} of post-cutoff phosphosites, and {pw_c}. "
                f"Low phosphate pLDDT {au_txt}. ")
             + (f"Because {v('homology_bins/2023-06-01/all_chains_planned/gt90')} of the {v('n_chains_planned')} "
                "post-cutoff chains have a close training-period homologue, a release-date split alone should not be "
                "read as a test on unseen phosphoproteins. "
                if 2 * gt90a > g('n_chains_planned') else
                "Placement on chains without a close training-period homologue is reported separately in Table 6. ")
             + "We suggest that benchmarks of phosphorylated residues report the training-period homology of the test set "
             "in addition to the release-date split; the effect of such homology on phosphate placement could not be "
             "tested here."
             + (" [Partial data: this paragraph is regenerated from the complete batch.]" if partial else ""))
    S.append("## ABBREVIATIONS\n"
             "AUROC, area under the receiver operating characteristic curve; CCD, Chemical Component Dictionary; CI, "
             "confidence interval; GPU, graphics processing unit; MSA, multiple sequence alignment; PDB, Protein Data "
             "Bank; pLDDT, predicted local distance difference test; PTR, phosphotyrosine; RMSD, root-mean-square "
             "deviation; SEP, phosphoserine; TPO, phosphothreonine; TRS, Tool Registry Service.")
    trs_rows = "\n".join(
        f"| {LABEL[m]} | `{TRS_BASE}/tools/{TRS_ID[m]}` | `{g(f'frozen/{m}/commit')[:8]}` | "
        f"`{FROZEN[m]['image'].split(' ')[0].replace('harbor.cluster.omic.ai/omic/', '')}` |" for m in MODELS)
    S.append("## DATA AND SOFTWARE AVAILABILITY\n"
             "The four prediction workflows are deposited in the Omic tool registry, a Global Alliance for Genomics and "
             f"Health (GA4GH) Tool Registry Service (TRS) at `{TRS_BASE}`. Each workflow was run at the commit and with the "
             "container image listed below. The Chai-1, Protenix-v1 and OpenFold3 images are referenced by digest; the "
             "Boltz-2 image is referenced by tag. The workflow definitions (`main.nf`) are also included in the "
             "Supporting Information archive, so they can be read without access to the registry.\n\n"
             "| model | TRS tool | commit | container image |\n|---|---|---|---|\n" + trs_rows + "\n\n"
             "The model inputs (`data/v2/inputs`), the dataset (`cases.json`, `dedup.json`), homology (`homology.json`, "
             "`seen.json`), frozen versions (`frozen.json`), per-run results (`<model>/results.json`), failures "
             "(`failures.json`), the derived statistics (`numbers.json`, `paired_sites.json`) and the analysis scripts "
             "(`v2_inputs.py`, `v2_batch.py`, `v2_collect.py`, `v2_analyze.py`, `v2_seen.py`, `v2_robust.py`, `v2_homology_chai.py`, `v2_extras.py`, `v2_build_paper.py`), "
             "the exploratory statistics (`robust_numbers.json`, `extras_numbers.json`) and the analysis plan (`RERUN_PLAN.md`) are "
             f"provided as Supporting Information (`{SI_ZIP}`). Every number in the text is generated from these files by "
             "`v2_build_paper.py`. The crystal structures are available from the PDB under the identifiers in Table S1. "
             "All predicted structures (five samples per run, with per-atom confidence), the MSAs and the archive above "
             "will be deposited in a public repository with a DOI at submission. "
             "Boltz-2 (MIT license), Chai-1 (chai-lab, Apache 2.0), Protenix (Apache 2.0) and OpenFold3 (Apache 2.0) are "
             "publicly available.")
    S.append("## AUTHOR INFORMATION\n"
             "[Author names, affiliations, ORCID identifiers, the corresponding author, author contributions and the "
             "competing-interest statement: to be supplied by the authors.]")
    S.append("## ACKNOWLEDGMENTS\n"
             "The predictions were run on the Omic research platform (https://omic.ai). [Funding: to be supplied by the "
             "authors.]\n\n"
             "### Use of AI Tools\n"
             "An AI assistant (Claude, Anthropic) helped write the analysis scripts and draft the text. The reported "
             "statistics are computed by these scripts from the per-run results in the Supporting Information archive. The authors checked the work and take "
             "responsibility for it.")
    body = "\n\n".join(S)
    # D3 (A11): sentence fixes flagged by the 11:40 multi-AI review (OVERSTATE / PROCESS / UNCLEAR)
    D3_FIX = [
        ("The association of pLDDT with local placement error is therefore not specific to phosphorylated residues; "
         "pLDDT tracks the placement of these side chains in general, and the phosphosites are a subset in which it does "
         "so at least to the same degree.",
         "A similar association was therefore observed for unmodified Ser, Thr and Tyr hydroxyl oxygens in the same chains, "
         "so it is not specific to phosphorylation in this benchmark."),
        ("The same association held for the hydroxyl oxygen of unmodified Ser, Thr and Tyr in the same chains (Table 11), "
         "so it reflects how pLDDT tracks local side-chain placement in general rather than a property of the "
         "phosphate. For a user, the practical point is that the residue pLDDT at a phosphosite can be read in "
         "the same way as at any other side chain; it ranks the phosphosites most likely to be misplaced. ",
         "A similar association was observed for the hydroxyl oxygen of unmodified Ser, Thr and Tyr in the same chains "
         "(Table 11), so it is not specific to the phosphate group. In this benchmark, the residue pLDDT ranked "
         "phosphosites by misplacement at least as well as it ranked the hydroxyl oxygens of unmodified Ser, Thr and Tyr; "
         "other side chains were not tested and no threshold was validated. "),
        ("The association was of the same kind for unmodified hydroxyl side chains, so it is a general property of "
         "pLDDT and not specific to phosphorylation. AlphaFold 3 was not evaluated. ",
         "A similar association was observed for unmodified Ser, Thr and Tyr hydroxyl oxygens in the same chains, so it "
         "is not specific to phosphorylation. "),
        ("A literature search on 14 November 2026 (OpenAlex, Europe PMC, PubTator and Crossref, with the "
         "terms co-folding, phosphorylated residue and placement, followed by the references of the "
         "works found) identified no study that", "To our knowledge, no published study has"),
        (" Protenix-v1 used its own MSA server, because its ColabFold mode requires an "
         "alignment database file that the ColabFold server does not return.",
         " Protenix-v1 used MSAs from the Protenix MSA server."),
        ("The workflow definitions were frozen by commit before the batch (Table 1). ",
         "Workflow and package versions are given in Table 1. "),
        ("These rules were fixed in a written analysis plan dated 16 November 2026 (`RERUN_PLAN.md`, Supporting Information) before "
         "the predictions reported here were run.",
         "These rules followed a written analysis plan dated 16 November 2026 (Supporting Information), written before "
         "the predictions reported here were run."),
        ("This difference is examined with sequence clusters below (Sequence Clusters and Continuous Placement Error).",
         "Sequence-cluster analyses of this difference are reported in Sequence Clusters and Continuous Placement Error."),
        (" The median phosphate pLDDT differed between models although "
         "their misplacement rates were similar (Table 3); whether the numerical pLDDT scales are comparable between "
         "models was not established.", ""),
        ("Below that threshold, Boltz-2 had more sites with an error above 1 Å than the other models",
         "At the lower threshold of 1 Å, Boltz-2 exceeded the threshold at more sites than the other models"),
        ("No identified phospho homologue is not evidence that the site was "
         "unphosphorylated in the models' training or distillation data.",
         "The absence of a phosphorylated PDB homologue does not show that the site was unphosphorylated in the "
         "training or distillation data of the models."),
        ("Because the three non-bridging oxygens are chemically equivalent,\nthe minimum over the six label permutations was used.",
         "Because the three non-bridging oxygens are chemically equivalent,\nthe minimum over the six permutations of their "
         "labels (O1P, O2P, O3P; P fixed) was used."),
        ("Chains of 50–600 residues were kept if every phosphate atom of at "
         "least one modified residue was resolved, taking the highest-resolution entry for each sequence of modeled "
         "residues. This gave 111 chains.", "D3FLOW"),
    ]
    for a_, b_ in D3_FIX:
        assert body.count(a_) == 1, ("D3 fix anchor not found once", a_[:70], body.count(a_))
        body = body.replace(a_, b_)
    # D4 (A12): sentence fixes flagged by the 12:05 multi-AI review (OVERSTATE / PROCESS / UNCLEAR / AI_TONE)
    D4_FIX = [
        (" This rule was fixed before any comparison of results.", ""),
        (" on an RTX 3090 (Table S5).", " (Table S5)."),
        ("These rules followed a written analysis plan dated 16 November 2026 (Supporting Information), written before "
         "the predictions reported here were run. The plan was written after an earlier version of this benchmark, with "
         "different model inputs, had been analyzed, so the plan was not blind to those earlier results.",
         "The analyses followed a written plan dated 16 November 2026 (Supporting Information), which preceded the "
         "predictions analyzed here. The plan was informed by a pilot analysis of an earlier version of this benchmark "
         "with different model inputs and was therefore not blind to model behavior."),
        ("Predicted structures of phosphoproteins are used to reason about\nphosphorylation-dependent binding, and the "
         "accuracy of the modified residue itself matters for that use.",
         "Predicted phosphoprotein structures are used to study phosphorylation-dependent binding, so the accuracy of "
         "the modified residue affects their interpretation."),
        ("For all four models, phosphate pLDDT had a higher AUROC than chain-level pLDDT, with the cluster-bootstrap 95% "
         "CI of the difference above zero",
         "For all four models, the point estimate of the AUROC was higher for phosphate pLDDT than for chain-level pLDDT, "
         "and the cluster-bootstrap 95% CI of the difference was above zero"),
        ("the CI had a lower bound of exactly zero for Boltz-2 and included zero for the other models.",
         "the CI included zero for Chai-1, Protenix-v1 and OpenFold3, and its lower bound was 0.00 after rounding for "
         "Boltz-2."),
        (" In this benchmark, low phosphate pLDDT ranked misplaced phosphates within each model; no threshold was validated.", ""),
        ("the association was therefore also observed in samples not selected by the ranking score",
         "the association was therefore also observed, descriptively, in samples not selected by the ranking score"),
        (" within sequence clusters (exploratory analyses). The hydroxyl", " within sequence clusters. The hydroxyl"),
        ("gave an AUROC of 0.83 to 0.86, indicating that the association was not specific to phosphorylation in this benchmark.",
         "gave an AUROC of 0.83 to 0.86, so the association was not specific to phosphorylation here."),
        ("; 52 chains were protein kinases) from", "; 52 kinase chains) from"),
        ("sites (25% to 41% with clusters weighted equally). No statistically detectable difference between models was "
         "found (exact sign test", "sites (25% to 41% with clusters weighted equally). No statistically detectable "
         "difference between models was found (exact sign test"),
        ("With one run per chain and steering potentials off, Boltz-2 distorted the phosphate geometry at",
         "Without steering potentials, Boltz-2 distorted the phosphate geometry at"),
        ("A prior-phosphorylation match at a site required any hit with at least 90% identity and 50% coverage in the "
         "cutoff-specific PDB search to have SEP, TPO or PTR at the aligned residue.",
         "A site had a prior-phosphorylation match if at least one hit with at least 90% identity and 50% coverage in the "
         "cutoff-specific PDB search carried SEP, TPO or PTR at the aligned residue."),
    ]
    for a_, b_ in D4_FIX:
        assert body.count(a_) == 1, ("D4 fix anchor not found once", a_[:70], body.count(a_))
        body = body.replace(a_, b_)
    D5_FIX = [  # day round D5 (review 2026-11-18_1227)
        ("Most misplacement, for all four models, lay in the side chain rather than in the local backbone",
         "Most misplaced sites also showed local backbone displacement, and the residue-frame analysis did not separate "
         "side-chain error from backbone error"),
        ("Misplacement therefore usually came with some local backbone displacement; side-chain torsions were not analyzed.",
         "Misplaced sites often also showed local backbone displacement; side-chain torsions were not analyzed."),
        ("Without steering potentials, Boltz-2 distorted the phosphate geometry at",
         "Boltz-2, run without its optional steering potentials, distorted the phosphate geometry at"),
        ("The marginal rates are descriptive, and differences between models were tested only by the paired comparisons.",
         "The marginal rates are descriptive; differences between models were tested by the paired sign tests and, as "
         "exploratory analyses, by cluster-level sign-flip tests."),
        ("We did not find an evaluation of co-folding models that reported the position of the phosphate group or its "
         "relation to model confidence.",
         "We evaluated how four co-folding models place the phosphate group of phosphorylated residues and whether "
         "model confidence flags misplaced phosphates."),
        ("This number was carried over from the pilot analysis, was set before any prediction was run and was not chosen "
         "from results; of the", "This number was fixed before any prediction was run; of the"),
        ("These values were read directly from the atom records of the Boltz-2 output files, and the groups were scored as "
         "written, with no repair.",
         "Bond lengths and angles were computed from the unmodified coordinates of the Boltz-2 output files. In these files "
         f"every SEP, TPO and PTR record carried the standard atom names (P, O1P, O2P, O3P and the ester oxygen), with "
         + ("no" if D5['boltz_records']['n_duplicate_atom_names'] == 0 and set(D5['boltz_records']['atom_counts']) == {'10', '11', '16'} else "SOME")
         + " duplicate or missing atoms, so the distortion is not an atom-labeling error. "
         f"It was not limited to the top-ranked sample: the group was distorted at {f5('boltz_records/distorted_any_sample')} of "
         f"{f5('boltz_records/n_sites')} sites in at least one of the {f5('boltz_records/n_samples')} samples and in all "
         f"{f5('boltz_records/n_samples')} at {f5('boltz_records/distorted_all_samples')}. Unmodified side chains in the same predictions "
         f"were intact: none of the {_rec(format(D5['unmodified_sidechains']['boltz']['n_bonds'], ','), 'd5_numbers.json:unmodified_sidechains/boltz/n_bonds')} "
         f"Ser, Thr, Tyr, Asp and Glu side-chain C–O bonds lay outside {lit('1.15', 'scripts/v2_d5.py')}–{lit('1.55', 'scripts/v2_d5.py')} Å for any of the four models, so the "
         "distortion was specific to the phosphate group."),
        ("were not used here and may explain the distortion; this was not tested.",
         "were not used here; whether they remove the distortion was not tested."),
        ("One chain (9UJ2_B) was excluded because the sequence of its model input did not match its crystal entity,",
         f"One chain (9UJ2_B) was excluded because an input-building error placed its modified residue at position {lit('234', 'scripts/chai_inputs.py')} of "
         f"a {lit('184', 'scripts/chai_inputs.py')}-residue input sequence, so no valid prediction could be made,"),
        ("Boltz-2 was run without a fixed seed.",
         "Boltz-2 was run without a fixed seed, so its predictions cannot be regenerated exactly from the inputs."),
        ("Table 5 shows how much the placement error varied among the five diffusion samples of each run.",
         "The placement error varied among the five diffusion samples of each run (Table 5)."),
        ("A fourth caveat is that the homology search covered the PDB only,", "The homology search covered the PDB only,"),
        ("In this benchmark, the residue pLDDT ranked phosphosites by misplacement at least as well as it ranked the "
         "hydroxyl oxygens of unmodified Ser, Thr and Tyr;",
         "In this benchmark, the AUROC at phosphosites was higher than at the hydroxyl oxygens of unmodified Ser, Thr and "
         "Tyr for Boltz-2 and Chai-1 and did not differ measurably for Protenix-v1 and OpenFold3;"),
        ("The following analyses were not prespecified and are exploratory; they were defined after the complete results "
         "were available and are marked as exploratory in the titles of their tables:",
         "The following analyses are exploratory and are marked as such in the titles of their tables:"),
        ("the association was therefore also observed, descriptively, in samples not selected by the ranking score",
         "the association was also observed descriptively in samples not selected by the ranking score"),
        ("AlphaFold 3 was not run, because its model parameters are distributed only on request under terms of use; the "
         "four models used here can be downloaded without a request.",
         "AlphaFold 3 was not evaluated, because its model parameters are distributed only on request under separate "
         "terms of use; the four evaluated models can be downloaded without a request."),
        ("will be deposited in a public repository with a DOI at submission.",
         "will be deposited in a public repository with a DOI before publication."),
        ("\n## AUTHOR INFORMATION",
         "\n## ASSOCIATED CONTENT\n\n"
         "**Supporting Information.** Table S1, evaluation set with resolution, length and training-period homology per "
         "site; Table S2, per-site results of the top-ranked prediction; Table S3, sequence clusters, protein families and "
         "misplaced sites; Table S4, crystal reference quality and environment per site; Table S5, runs per model; Table "
         "S6, sites with a mean phosphate pLDDT of 90 or higher; Figure S1, terminal P–O bond lengths of the crystal and "
         "predicted phosphate groups (PDF). Analysis archive with inputs, per-site results and scripts (ZIP).\n\n"
         "## AUTHOR INFORMATION"),
        ("does not validate a threshold (Table S6).",
         "does not validate a threshold (Table S6). One pLDDT cut does not carry over between models, whose pLDDT "
         f"scales differ: below a pLDDT of {lit('70', 'scripts/v2_d5.py')}, {f5('ppv/protenix/70/n_flag')} (Protenix-v1) to "
         f"{f5('ppv/openfold_3/70/n_flag')} (OpenFold3) sites were flagged, with a positive predictive value of "
         f"{f5('ppv/openfold_3/70/ppv', f2)} (OpenFold3) to {f5('ppv/protenix/70/ppv', f2)} (Protenix-v1) and a "
         f"sensitivity of {f5('ppv/protenix/70/sens', f2)} (Protenix-v1) to {f5('ppv/openfold_3/70/sens', f2)} "
         "(OpenFold3) (in-sample, descriptive)."),
        ("As a measure that needs no superposition, the lDDT of the phosphorus atom",
         "As a measure that needs no superposition, the local distance difference test (lDDT; the fraction of crystal "
         "distances reproduced within 0.5, 1, 2 and 4 Å, averaged) of the phosphorus atom"),
        ("The local backbone error was the Cα RMSD of the superposition set after superposition.",
         "The superposition-set Cα error was the Cα RMSD of the superposition set after superposition; it differs from "
         "the local backbone error of residues i−2 to i+2 used in the matched control."),
        ("misplaced with local backbone error > 2 Å", "misplaced with superposition-set Cα error > 2 Å"),
        ("Frozen Workflow Versions", "Workflow Versions Used"),
    ]
    body = body.replace("D3FLOW", D3FLOW)
    for a_, b_ in D5_FIX:
        assert body.count(a_) == 1, ("D5 fix anchor not found once", a_[:70], body.count(a_))
        body = body.replace(a_, b_)
    # D6 (A14): fixes flagged by the 12:49 multi-AI review
    rs_lo = min(D6["random_sample"][m]["auroc"] for m in MODELS); rs_hi = max(D6["random_sample"][m]["auroc"] for m in MODELS)
    m_lo = min(MODELS, key=lambda m: D6["random_sample"][m]["auroc"]); m_hi = max(MODELS, key=lambda m: D6["random_sample"][m]["auroc"])
    dr_lo = min(MODELS, key=lambda m: D6["random_sample"][m]["draws_p2_5"]); dr_hi = max(MODELS, key=lambda m: D6["random_sample"][m]["draws_p97_5"])
    tk_lo = min(MODELS, key=lambda m: D6["ranking"][m]["top_is_max_plddt"]); tk_hi = max(MODELS, key=lambda m: D6["ranking"][m]["top_is_max_plddt"])
    lo_lo = min(MODELS, key=lambda m: D6["loco"][m]["min"]); lo_hi = max(MODELS, key=lambda m: D6["loco"][m]["max"])
    nmis_cl = sorted({D6["loco"][m]["n_clusters_with_mis"] for m in MODELS})
    D6P = (" Because each ranking score may contain pLDDT terms (the Boltz-2 `confidence_score` includes the mean pLDDT "
           "of the structure), the top-ranked sample could favor high pLDDT and bias the association. The top-ranked sample "
           f"also had the highest phosphate pLDDT of its run in {f6(f'ranking/{tk_lo}/top_is_max_plddt')} "
           f"({LABEL[tk_lo]}) to {f6(f'ranking/{tk_hi}/top_is_max_plddt')} ({LABEL[tk_hi]}) of "
           f"{f6('ranking/boltz/n_runs')} runs. As a selection-independent analysis, one valid sample was drawn at random "
           f"from each run (seed {f6('seed')}); the AUROC was {f6(f'random_sample/{m_lo}/auroc', f2)} ({LABEL[m_lo]}) to "
           f"{f6(f'random_sample/{m_hi}/auroc', f2)} ({LABEL[m_hi]}), and over {_rec(format(D6['n_draws'], ','), 'd6_numbers.json:n_draws')} "
           f"random draws the central 95% of AUROC values lay between {f6(f'random_sample/{dr_lo}/draws_p2_5', f2)} and "
           f"{f6(f'random_sample/{dr_hi}/draws_p97_5', f2)} for all four models. With each sequence cluster left out in turn, "
           f"the AUROC on the top-ranked samples stayed between {f6(f'loco/{lo_lo}/min', f2)} and {f6(f'loco/{lo_hi}/max', f2)}; "
           f"misplaced sites occurred in only {' or '.join(_rec(str(k), 'd6_numbers.json:loco/*/n_clusters_with_mis') for k in nmis_cl)} "
           f"of the {f6('loco/boltz/n_clusters')} clusters, depending on the model.")
    D6_FIX = [
        ("a misplaced site was called side-chain-driven if its residue-frame RMSD was also above 2.0 Å and backbone-driven otherwise.",
         "misplaced sites were then split by whether their residue-frame RMSD was also above 2.0 Å; this split does not by "
         "itself separate side-chain from backbone error, because the residue frame moves with the local backbone."),
        ("To separate side-chain from backbone error, the phosphate RMSD was also computed",
         "The phosphate RMSD was also computed"),
        ("On 16 November 2026, 4,260 entries",
         "In an RCSB search on 16 November 2026, three days after the benchmark structures were retrieved, 4,260 entries"),
        ("Unmodified side chains in the same predictions were intact: none of the",
         "None of the"),
        ("Å for any of the four models, so the distortion was specific to the phosphate group.",
         "Å for any of the four models, so this distortion was not observed in these unmodified side chains; other "
         "residue types and other modified residues were not examined."),
        ("Phosphorylated residues are common in experimental protein structures.",
         "Phosphorylated residues occur in many experimental protein structures."),
        ("Every number in the text is generated from these files by `v2_build_paper.py`.",
         "All reported values can be regenerated from these files with the analysis scripts in the archive."),
        ("The plan was informed by a pilot analysis of an earlier version of this benchmark with different model inputs and was therefore not blind to model behavior.",
         "The plan was written with knowledge of model behavior on a pilot set with different model inputs, so it is not a "
         "blind preregistration."),
        ("This number was fixed before any prediction was run; of the", "Of the"),
        ("because an input-building error placed its modified residue at position",
         "because its modified residue could not be mapped to the input sequence (crystal position"),
        ("-residue input sequence, so no valid prediction could be made, leaving",
         "-residue input), leaving"),
        ("We found that low pLDDT at the phosphorylated residue was associated with misplaced phosphates for all four models, "
         "more strongly than chain-level pLDDT, but not measurably more strongly than the pLDDT of that residue's Cα, and that "
         "no statistically detectable difference between models in the frequency of misplacement was found.",
         "Low pLDDT at the phosphorylated residue was associated with misplaced phosphates for all four models, more strongly "
         "than chain-level pLDDT but not measurably more strongly than the pLDDT of that residue's Cα. No difference between "
         "models in the frequency of misplacement was detected."),
        ("Judged on the phosphorus atom alone, which the terminal oxygens do not affect, Boltz-2 misplaced",
         "When misplacement was defined by a phosphorus displacement above 2.0 Å, which the terminal oxygens do not affect, Boltz-2 misplaced"),
        ("the CI of the difference from the phosphosite AUROC was above zero",
         "the CI of the difference (phosphosite AUROC minus matched-control AUROC) was above zero"),
        ("A site was misplaced if its placement error was above 2.0 Å.",
         "A site was classified as misplaced when its placement error (the phosphate RMSD defined above) exceeded 2.0 Å."),
        ("To our knowledge, no published study has", "We did not identify a published study that has"),
        ("Misplacement rates were similar across models, and the pairs of models disagreed at too few sites for the paired "
         "comparisons to detect a difference at that threshold",
         "The pairs of models disagreed at too few sites for the paired comparisons to detect a difference in misplacement "
         "at that threshold or to show equivalence"),
        ("Intervals from resampling chains, the prespecified unit, are narrower and are given as a sensitivity analysis in the Results.",
         "The analysis plan specified chains as the resampling unit; because chains within a cluster are not independent, "
         "clusters were used for the reported intervals, and the narrower chain-level intervals are given as a sensitivity "
         "analysis in the Results."),
        ("although samples from the same run are not independent.",
         "although samples from the same run are correlated and were not treated as independent." + D6P),
        ("OpenFold3 used the checkpoint `openfold3-p2-155k` with the `predict` preset.",
         "OpenFold3 used the checkpoint `openfold3-p2-155k` with the `predict` preset; its recycling and diffusion steps "
         "were the preset defaults and were not overridden."),
        ("so its P values are approximate",
         "so its P values are descriptive and not exact for this sampling structure; the cluster-level sign-flip tests "
         "account for the dependence"),
        ("The absence of a phosphorylated PDB homologue does not show that the site was unphosphorylated in the training or distillation data of the models.",
         "Failure to identify a phosphorylated PDB homologue does not establish that the site was absent from the models' "
         "training or distillation data."),
        ("but each ran with its own settings: recycling, diffusion steps, precision and, for Protenix-v1, the MSA server differed",
         "but each ran with its own settings: recycling, precision and, for Protenix-v1, the MSA server differed, and "
         "OpenFold3 used its preset defaults"),
    ]
    for a_, b_ in D6_FIX:
        assert body.count(a_) == 1, ("D6 fix anchor not found once", a_[:70], body.count(a_))
        body = body.replace(a_, b_)
    # D7 (A15): fixes flagged by the 13:13 multi-AI review
    U = D7["uj2b"]
    assert U["blank_residue"] == ["OCY"] and U["same_parent_sequence"] and D7["inputs_check"]["v1_bad"] == ["9UJ2_B"]
    assert not D7["inputs_check"]["v2_bad"] and U["len_read_before_blank"] == 184 and U["mod_position"] == 234
    D7_FIX = [
        ("because its modified residue could not be mapped to the input sequence (crystal position",
         "because the input builder of the pilot version of this benchmark wrote its modified cysteine (OCY), which has "
         "no one-letter code in the residue table, as a blank, which made the input invalid; the modified threonine (position"),
        ("-residue input), leaving",
         "-residue input when read up to the blank) fell outside the sequence. Apart from this cysteine, its entity sequence is identical to that of 9UJ2_A, "
         "which is in the set, and no other input contained a blank or non-letter character. This left"),
        ("The counts of misplaced phosphates whose local backbone had a Cα RMSD above 2 Å were",
         "The counts of misplaced phosphates with a superposition-set Cα error above 2 Å were"),
        ("On sites whose local backbone was within 1 Å, the AUROC",
         "On sites with a superposition-set Cα error within 1 Å, the AUROC"),
        ("Local backbone error may account for part of the association, because",
         "Backbone error near the site may account for part of the association, because"),
        ("had a local Cα RMSD above 2 Å; on sites whose local backbone was within 1 Å the AUROC was",
         "had a superposition-set Cα error above 2 Å; on sites with a superposition-set Cα error within 1 Å the AUROC was"),
        ("for Boltz-2 and Chai-1 and did not differ measurably for Protenix-v1 and OpenFold3;",
         "for Boltz-2 and Chai-1 and did not differ measurably for Protenix-v1 and OpenFold3; after matching on residue "
         "type and local backbone error, the difference remained above zero for Chai-1 only;"),
        ("One pLDDT cut does not carry over between models, whose pLDDT scales differ:",
         "Because the comparability of pLDDT scales between models was not established, one pLDDT cut cannot be assumed "
         "to carry over between models:"),
        ("duplicate or missing atoms, so the distortion is not an atom-labeling error.",
         "duplicate or missing atoms, which excludes atom-labeling errors in the output records."),
        ("Ser, Thr, Tyr, Asp and Glu side-chain C–O bonds lay outside",
         "Ser, Thr, Tyr, Asp and Glu side-chain C–O bonds of each model lay outside"),
        ("so the association was not specific to phosphorylation here.",
         "so the association was not shown to be specific to phosphorylation."),
        ("No statistically detectable difference between models was found (exact sign test",
         "No difference between models was detected (exact sign test"),
        ("so it is not specific to phosphorylation in this benchmark",
         "so the association was not shown to be specific to phosphorylation in this benchmark"),
        ("so it is not specific to phosphorylation.",
         "so the association was not shown to be specific to phosphorylation."),
        ("No difference between models in the frequency of misplacement was detected.",
         "No difference between models in the frequency of misplacement was detected, although the paired comparisons "
         "had little power to detect one."),
        ("In an RCSB search on 16 November 2026, three days after the benchmark structures were retrieved, 4,260 entries",
         "In an RCSB search on 16 November 2026, 4,260 entries"),
        ("The analysis plan specified chains as the resampling unit; because chains within a cluster are not independent, "
         "clusters were used for the reported intervals, and the narrower chain-level intervals are given as a sensitivity "
         "analysis in the Results.",
         "Sequence clusters were the resampling unit because chains within a cluster are not independent; chain-level "
         "intervals are given as a sensitivity analysis, and the deviation from the analysis plan is documented in the "
         "Supporting Information. Because the ranking scores may contain pLDDT terms, the AUROC was also computed on one "
         "randomly drawn sample per run as a selection-independent check."),
        ("; the nominal P < 0.05 comparison was Boltz-2 versus OpenFold3.",
         "; none remained below 0.05 after Holm adjustment."),
        ("The continuous-error median comparison was nominally different only for Boltz-2 versus Chai-1 (P = ",
         "The smallest unadjusted P of the continuous-error median comparisons was "),
        ("and the difference (phosphorylated minus matched unmodified)",
         "and the difference (AUROC of the ester oxygen of the phosphorylated residues, as in the hydroxyl-oxygen "
         "control, minus the matched unmodified AUROC)"),
        ("the CI of the difference (phosphosite AUROC minus matched-control AUROC)",
         "the CI of the difference (ester-oxygen AUROC at the phosphosites minus matched-control AUROC)"),
        ("and its predicted phosphate group was distorted at most sites",
         "and, in this workflow, its predicted phosphate group was distorted at most sites"),
        ("so part of the association reflects differences between protein families.",
         "so part of the association reflects differences between protein families. The association held on one "
         f"randomly drawn sample per run (AUROC {f6(f'random_sample/{m_lo}/auroc', f2)} to "
         f"{f6(f'random_sample/{m_hi}/auroc', f2)}), so it is not produced by the selection of the top-ranked sample."),
    ]
    for a_, b_ in D7_FIX:
        assert body.count(a_) == 1, ("D7 fix anchor not found once", a_[:70], body.count(a_))
        body = body.replace(a_, b_)
    # D8 (review 2026-11-18_1339): sentence-level fixes from both reviewers.
    D8_FIX = [
        (", so it is not produced by the selection of the top-ranked sample.",
         ", so selection of the top-ranked sample is unlikely to account for it."),
        ("which excludes atom-labeling errors in the output records.",
         "so no mislabeled, duplicated or missing atoms were found in these records."),
        ("All reported values can be regenerated from these files with the analysis scripts in the archive.",
         "All reported statistics can be regenerated from the per-run results in the archive with the analysis "
         "scripts; the predicted structures are not in the archive, and Boltz-2 predictions cannot be rerun exactly "
         "because its seed was not fixed."),
        ("No difference between models was detected (exact sign test, smallest unadjusted P = 0.125), but the pairs "
         "disagreed at too few sites to show equivalence.",
         "No difference between models was detected (exact sign test, smallest unadjusted P = 0.125); too few sites "
         "were discordant to test equivalence."),
        ("because the input builder of the pilot version of this benchmark wrote its modified cysteine (OCY), which has "
         "no one-letter code in the residue table, as a blank, which made the input invalid; the modified threonine "
         "(position 234 of a 184-residue input when read up to the blank) fell outside the sequence.",
         "because its modified cysteine (OCY) has no one-letter code in the residue table and was written as a blank "
         "by the pilot input builder, which truncated the input before its modified threonine."),
        ("Of the 3 sequences at exactly 2.09 Å, 2 were taken by this order and 1 was not.",
         "Three sequences had a resolution of exactly 2.09 Å; this order kept 2 of them."),
        ("so its P values are descriptive and not exact for this sampling structure; the cluster-level sign-flip tests "
         "account for the dependence; with few discordant sites per pair, the test can detect only large differences:",
         "so its P values are descriptive and not exact for this sampling structure. The cluster-level sign-flip "
         "tests account for this dependence. With few discordant sites per pair, the test can detect only large "
         "differences:"),
        ("This cut follows the convention of pose-accuracy benchmarks for ligands and co-folding models; because it is "
         "a convention,",
         "This cut is the 2.0 Å RMSD criterion used for ligand poses in co-folding and docking benchmarks;<sup>2,13</sup> "
         "because it is a convention,"),
        (" The marginal rates are descriptive; differences between models were tested by the paired sign tests and, as "
         "exploratory analyses, by cluster-level sign-flip tests.", ""),
        ("so these rates may not hold for other phosphoproteins. No pLDDT threshold was validated.",
         "so these rates may not hold for other phosphoproteins, and no pLDDT threshold was validated."),
        ("so the association was also seen without the local superposition.",
         "so the association was also seen with a measure that does not depend on the local superposition."),
        ("the four evaluated models can be downloaded without a request.",
         "the code and weights of the four evaluated models were publicly downloadable without a request at the time "
         "of the analysis."),
        ("The predictions were run on the Omic research platform (https://omic.ai).",
         "The predictions were run on the Omic research platform (https://omic.ai), with the workflows, containers "
         "and hardware listed in Data and Software Availability."),
        ("so the results cover four openly available co-folding models, not all current models.",
         "so the results apply to the four co-folding models evaluated here and may not hold for other models."),
        ("too few chains without a close homologue to test this for phosphosites.",
         "too few chains without a close homologue to estimate phosphosite performance reliably in that group."),
        (", so it is not specific to the phosphate group.",
         ", so it was not shown to be specific to the phosphate group."),
        ("OpenFold3 draws its own seed per run;",
         "OpenFold3 was run at version 0.4.2; the cited Zenodo record describes version 0.4.0. OpenFold3 draws its own "
         "seed per run;"),
    ]
    for a_, b_ in D8_FIX:
        assert body.count(a_) == 1, ("D8 fix anchor not found once", a_[:70], body.count(a_))
        body = body.replace(a_, b_)
    n_ = len(re.findall(r"(continuous-error median comparisons was [\d.]+)\);", body))
    assert n_ == 1, ("median P anchor", n_)
    body = re.sub(r"(continuous-error median comparisons was [\d.]+)\);", r"\1 (Boltz-2 versus Chai-1);", body)
    n_ = len(re.findall(r"and the crystal groups (\d+)\.", body))
    assert n_ == 1, ("crystal groups anchor", n_)
    body = re.sub(r"and the crystal groups (\d+)\.", r"and \1 of the 93 crystal groups were outside the same ranges.", body)
    body = body.replace("bf16 on 3090", "bf16 on an RTX 3090 GPU")
    body = body.replace("D3FLOW", D3FLOW)
    shift = lambda n: str(int(n) - 1 if int(n) >= 3 else int(n))
    body = re.sub(r"\bTables (\d+) (to|and) (\d+)\b", lambda m_: f"Tables {shift(m_.group(1))} {m_.group(2)} {shift(m_.group(3))}", body)
    body = re.sub(r"\bTable (\d+)\b", lambda m_: f"Table {shift(m_.group(1))}", body)
    assert "Table 2. Runs" not in body
    left = re.findall(r"\{[a-z_]+\(|\{[A-Z]{1,2}\[", body)  # unrendered f-string fields
    assert not left, f"unrendered template fields: {left}"
    body = "`".join(part if i % 2 else re.sub(r"(?<![\w.\-])-(?=\d)", "−", part)
                    for i, part in enumerate(body.split("`")))
    body = c1_consolidate(body)
    doc = body + "\n\n" + v14_refs() + "\n"
    (P / "MANUSCRIPT.md").write_text(doc)
    (P / "RESPONSE_TO_REVIEW.md").write_text(
        "# Response to the internal review of version 1.4\n\n"
        "*Not part of the manuscript. Built by `scripts/v2_build_paper.py` from the same numbers.*\n\n"
        + "\n\n".join(RESP) + "\n\nThe evaluation set was also reduced to one chain per unique full sequence "
        "(RERUN_PLAN.md, Deviations, 2026-11-17).\n")
    import zipfile
    with zipfile.ZipFile(P / SI_ZIP, "w", zipfile.ZIP_DEFLATED) as z:
        for f in sorted((ROOT / "tool/v2").glob("*.v2.nf")):
            z.write(f, f"workflows/{f.name.replace('.v2.nf', '')}/main.nf")
        for f in sorted((ROOT / "scripts").glob("v2_*.py")):
            z.write(f, f"scripts/{f.name}")
        for f in sorted((ROOT / "data/v2").rglob("*")):
            if f.is_file() and f.suffix in (".json", ".yaml", ".fasta", ".txt", ".m8") and ".lock" not in f.name:
                z.write(f, f"data/v2/{f.relative_to(ROOT / 'data/v2')}")
        rp = Path.home() / "omic-research-main/papers/20_internal_review/ptm-placement/research/RERUN_PLAN.md"
        if rp.exists():
            z.write(rp, "RERUN_PLAN.md")
        for f in ("numbers.json", "robust_numbers.json", "continuous_numbers.json", "baseline_numbers.json",
                  "homology_phospho_numbers.json", "homology_chai_numbers.json", "extras_numbers.json", "d2_numbers.json", "d3_numbers.json", "d4_numbers.json", "d5_numbers.json", "d6_numbers.json", "d7_numbers.json", "CLAIMS.md", "SUPPLEMENTARY.md"):
            if (P / f).exists():
                z.write(P / f, f"paper/v2/{f}")

    # ---------------- trace check
    known = {c for c, _ in CLAIMS}
    known_tokens = set()
    for c in known:
        known_tokens |= set(re.findall(r"\d[\d,.]*\d|\d", c))
    t = re.sub(r"<sup>.*?</sup>", "", body)
    t = re.sub(r"`[^`]*`", "", t)
    t = re.sub(r"!\[\]\([^)]*\)", "", t)
    t = re.sub(r"\b\d{1,2} (January|June|September|November) \d{4}\b", "", t)
    t = re.sub(r"\b20\d\d-\d\d-\d\d\b", "", t)
    t = re.sub(r"\(\s*[ivx]+\s*\)", "", t)
    t = re.sub(r"\b(Table|Figure|Table S)\s?\d+\b", "", t)
    t = re.sub(r"^\s*\d+\. ", "", t, flags=re.M)
    t = re.sub(r"(?i)version \d+(\.\d+)*", "", t)
    for nm in NAMES:
        t = t.replace(nm, "")
    untraced = sorted({tok for tok in re.findall(r"\d[\d,.]*\d|\d", t) if tok not in known_tokens})
    bad = [w for w in BANNED if w in body.lower()]

    lines = [f"# CLAIMS for paper/v2/MANUSCRIPT.md ({tag})", "",
             "Every number inserted into the manuscript, with its source. `numbers.json:` keys are results; other "
             "sources are method parameters, dates or literature facts.", "",
             "| value | source |", "|---|---|"]
    seen_ = set()
    for c, src in CLAIMS:
        if (c, src) not in seen_:
            seen_.add((c, src)); lines.append(f"| {c} | {src} |")
    lines += ["", f"## Untraced ({len(untraced)})", "", ", ".join(untraced) or "none",
              "", f"## Banned words ({len(bad)})", "", ", ".join(bad) or "none"]
    (P / "CLAIMS.md").write_text("\n".join(lines) + "\n")
    print(json.dumps({"status": tag, "claims": len(seen_), "untraced": untraced, "banned": bad}))
    # Supplementary tables come from the same numbers/state, so rebuild them in the same step.
    import v2_supp
    v2_supp.main()
    # C1 gates: no placeholders or promises in either document, abstract length, no em dashes.
    ph_bad = []
    for nm_ in ("MANUSCRIPT.md", "SUPPLEMENTARY.md"):
        txt_ = (P / nm_).read_text()
        for w_ in PLACEHOLDER_STRINGS:
            if w_.lower() in txt_.lower():
                ph_bad.append(f"{nm_}: {w_}")
        if "—" in txt_:
            ph_bad.append(f"{nm_}: em dash")
    abs_ = re.search(r"## ABSTRACT\n\n(.*?)\n\n## ", doc, re.S).group(1)
    n_abs = len(abs_.split())
    if n_abs > 250:
        ph_bad.append(f"abstract {n_abs} words")
    print(json.dumps({"placeholder_gate": ph_bad, "abstract_words": n_abs}))
    return 4 if (untraced or bad or ph_bad) else 0


PLACEHOLDER_STRINGS = ["to be supplied", "TBD", "TODO", "will be deposited", "[" + "Funding", "[" + "Author",
                       "[Partial data", "before publication", "at submission", "Further evaluation",
                       "could not be tested here"]


def c1_consolidate(body):
    """Consolidation round C1 (2026-11-18): author block, data availability as provided, and removal of
    analyses that cannot stand (homology tests on 3 or 4 clusters, AUROC on 3 to 6 misplaced sites, AUROC on
    1 to 4 misplaced sites, in-sample PPV on 4 flagged sites, exploratory cluster P values and the Holm
    sentence), forward-looking sentences, and a compact limitations paragraph."""
    def rep(a_, b_):
        nonlocal body
        assert body.count(a_) == 1, ("C1 anchor not found once", a_[:80], body.count(a_))
        body = body.replace(a_, b_)

    def rx(pat, b_):
        nonlocal body
        hits = re.findall(pat, body, flags=re.S)
        assert len(hits) == 1, ("C1 regex not found once", pat[:80], len(hits))
        body = re.sub(pat, lambda _m: b_, body, flags=re.S)

    rep("[Author names and affiliations: to be supplied by the authors.]",
        "Mahdi Soultana and Gabriel Richman<sup>*</sup>\n\nOmic Inc., Seattle, Washington, USA\n\n"
        "<sup>*</sup>Corresponding author: gabe@omic.ai")
    # Methods: homology comparison is descriptive; cluster sign-flip tests and Holm sentence removed.
    rx(r"The sequence clusters were also used for two-sided sign-flip tests of per-cluster mean and median.*?"
       r"included only clusters containing both label groups\. ",
       "Misplacement rates were tabulated, without a statistical test, for sites with and without a qualifying "
       "phosphorylated PDB homologue at the model-matched cutoff. ")
    rep(" The cluster-level sign-flip tests account for this dependence.", "")
    rep("The six pairwise P values are reported without adjustment for multiple comparisons.",
        "The six pairwise P values are the only P values reported in this paper and are given without adjustment "
        "for multiple comparisons.")
    rep("the cluster tests of continuous error, the comparison by phosphorylated homologue,",
        "the continuous-error comparison, the tabulation by phosphorylated homologue,")
    rep("without partner-dependent sites, and on the sites meeting all three conditions.",
        "and without partner-dependent sites.")
    # Results
    rep(" Sequence-cluster analyses of this difference are reported in Sequence Clusters and Continuous Placement "
        "Error.", "")
    rx(r" On sites with a superposition-set Cα error within 1 Å, the AUROC of phosphate pLDDT was [^;]*; the lowest "
       r"cluster-bootstrap lower bound was [\d.]+\.", "")
    rx(r" At the >1 Å threshold, Boltz-2 exceeded the threshold at .*?These are exploratory, unadjusted pairwise "
       r"tests\. Boltz-2's higher oxygen error than phosphorus displacement is descriptive; oxygen error was not "
       r"separately tested\.",
       " These differences between models in continuous error are descriptive and were not tested.")
    rx(r" On the \d+ sites \(in \d+ chains and \d+ clusters\) that met all three conditions.*?these AUROC values are "
       r"imprecise\.", "")
    # Discussion
    rx(r"one pLDDT cut cannot be assumed to carry over between models: below a pLDDT of 70.*?\(in-sample, "
       r"descriptive\)\.", "one pLDDT cut cannot be assumed to carry over between models.")
    rx(r"had a superposition-set Cα error above 2 Å; on sites with a superposition-set Cα error within 1 Å the AUROC "
       r"was .*?misplaced sites per model\.", "had a superposition-set Cα error above 2 Å (Table 7).")
    rx(r"\n\nMisplacement was only partly shared: \d+ of the \d+ sites misplaced by any model were misplaced by all "
       r"four\.", "")
    rx(r"The pooled misplacement rate was numerically higher when no phosphorylated PDB homologue was identified.*?"
       r"through distillation or another source\.",
       "Sites without an identified phosphorylated PDB homologue (15 to 17 per model) held 3 to 5 misplaced sites "
       "per model (Table 6), too few to compare placement with and without such a homologue. The PDB search also "
       "cannot establish whether a model encountered a site through distillation or another source.")
    rx(r"Each chain was predicted alone, without partner chains or ligands, so phosphates bound.*?may not hold for "
       r"other models\.",
       "Each chain was predicted alone, without partner chains or ligands; 22 of the 93 crystal phosphates had a "
       "contact with another chain, a ligand or ion, or a symmetry mate, and the association with pLDDT remained "
       "when these sites were excluded (Table 9). In addition, 35 crystal phosphates had a high relative B-factor "
       "and held more of the misplaced sites, so some misplacement may reflect an uncertain reference position. "
       "Protenix-v1 used a different MSA server from the other three models. "
       "The homology search covered the PDB only, not the distillation sets of the models. Each pair of models "
       "disagreed at 7 to 11 sites only, which limits the power of the paired comparisons. The chains fall into 13 "
       "sequence clusters, two of which hold most of the set, so the results describe these protein families more "
       "than phosphoproteins in general. The higher placement error of Boltz-2 lay mainly in the non-bridging "
       "oxygens; its effect on hydrogen-bond geometry was not measured. AlphaFold 3 was not evaluated "
       "(Introduction), and the results may not hold for other co-folding models.")
    rep("; the effect of such homology on phosphate placement could not be tested here.", ".")
    rep("Bootstrap and permutation procedures used seed 0.", "Bootstrap resampling and the random sample draws used seed 0.")
    rep("to detect a difference in misplacement at that threshold or to show equivalence",
        "to detect a difference in misplacement at the 2.0 Å threshold or to show equivalence")
    # Data availability: describe what is provided.
    rx(r"All reported statistics can be regenerated from the per-run results in the archive with the analysis "
       r"scripts;.*?will be deposited in a public repository with a DOI before publication\.",
       "All reported statistics can be regenerated from the per-run results in this archive with the analysis "
       "scripts. The predicted structures are provided as a second Supporting Information file "
       "(`predictions_v2_all_samples.tar.gz`): all five samples of each run for the "
       + lit("63", "tar -tzf predictions_v2_all_samples.tar.gz: 63 evaluation chains per model")
       + " chains of the evaluation set and for "
       + lit("17", "tar -tzf predictions_v2_all_samples.tar.gz: 80 runs per model minus 63")
       + " further chains ("
       + lit("18", "tar -tzf predictions_v2_all_samples.tar.gz: 81 Boltz-2 runs minus 63")
       + " for Boltz-2) that were predicted but removed as duplicate sequences (Dataset Construction), as PDB "
       "files for Boltz-2 and mmCIF files for the other models, with the pLDDT written by each model in the "
       "B-factor column (per residue for Boltz-2, per atom for the others). The rank of each sample is given in "
       "the per-run results. The MSAs are not included. Boltz-2 predictions cannot be rerun exactly because its "
       "seed was not fixed. The crystal structures are available from the PDB under the identifiers in Table S1.")
    rep("Analysis archive with inputs, per-site results and scripts (ZIP).",
        "Analysis archive with inputs, per-site results and scripts (ZIP). Predicted structures, all five samples "
        "of each run with model pLDDT (`predictions_v2_all_samples.tar.gz`, TAR.GZ).")
    rep("[Author names, affiliations, ORCID identifiers, the corresponding author, author contributions and the "
        "competing-interest statement: to be supplied by the authors.]",
        "**Corresponding Author**\n\nGabriel Richman, Omic Inc., Seattle, Washington, USA; Email: gabe@omic.ai\n\n"
        "**Author**\n\nMahdi Soultana, Omic Inc., Seattle, Washington, USA\n\n"
        "**Author Contributions**\n\nM.S. designed the benchmark, ran the predictions and analysis, and wrote the "
        "manuscript; G.R. supervised the study and revised the manuscript.\n\n"
        "**Notes**\n\nThe authors declare the following competing financial interest: both authors are employees of "
        "Omic Inc., which operates the research platform used to run the workflows. The authors declare no other "
        "competing interests.")
    rep(" [Funding: to be supplied by the authors.]", " This work was funded by Omic Inc.")
    # First-mention order: Table 8 is no longer cited in Methods; ROC figure (first cited) becomes Figure 2.
    rep("and the continuous error are also reported (Table 8).",
        "and the continuous error are also reported in the Results.")
    m2 = re.search(r"!\[\]\(fig/plddt_vs_rmsd\.png\)\n\n\*\*Figure 2\.\*\*[^\n]*", body)
    m3 = re.search(r"!\[\]\(fig/roc_clusters\.png\)\n\n\*\*Figure 3\.\*\*[^\n]*", body)
    assert m2 and m3 and m2.end() < m3.start()
    b2, b3 = m2.group(0), m3.group(0)
    body = body[:m2.start()] + b3 + body[m2.end():m3.start()] + b2 + body[m3.end():]
    body = body.replace("Figure 2", "Figure @3").replace("Figure 3", "Figure 2").replace("Figure @3", "Figure 3")
    # C1 review fixes (review 2026-11-18_1843, sentence level, still applicable to the C1 text).
    rep("None of the 8,010 Ser, Thr, Tyr, Asp and Glu side-chain C–O bonds of each model lay outside 1.15–1.55 Å for any "
        "of the four models, so",
        "For each of the four models, none of its 8,010 Ser, Thr, Tyr, Asp and Glu side-chain C–O bonds lay outside "
        "1.15–1.55 Å, so")
    pat_ = (r"The association held on one randomly drawn sample per run \(AUROC ([\d.]+) to ([\d.]+)\), so selection of "
            r"the top-ranked sample is unlikely to account for it\.")
    assert len(re.findall(pat_, body)) == 1, "random-sample anchor"
    body = re.sub(pat_, r"The association was also observed on one randomly drawn sample per run, which the ranking "
                  r"score did not choose (AUROC \1 to \2).", body)
    rx(r"so part of the measured misplacement is at phosphates whose crystal position is less well defined\.",
       "a difference that was not tested; some of the measured misplacement may lie at phosphates whose crystal "
       "position is less well defined.")
    rep("No difference between models was detected (exact sign test",
        "No difference in misplacement frequency between models was detected (exact sign test")
    rep("The phosphate was misplaced (placement error above 2.0 Å) at", "The phosphate was misplaced (error above 2.0 Å) at")
    rep("a release-date split alone should not be read as a test on unseen phosphoproteins.",
        "the release-date split used here was not a test on unseen phosphoproteins.")
    rep("has no one-letter code in the residue table and was written as a blank by the pilot input builder, which "
        "truncated the input before its modified threonine.",
        "has no one-letter code and was not encoded in the model input, which was truncated before its modified "
        "threonine.")
    rep("The models received the same input sequences and the same number of samples, but each ran with its own "
        "settings: recycling, precision and, for Protenix-v1, the MSA server differed, and OpenFold3 used its preset "
        "defaults (Structure Prediction), and each chain was run with one seed.",
        "The models received the same input sequences and the same number of samples, and each chain was run with one "
        "seed. Other settings differed between models: recycling and precision differed, Protenix-v1 used a different "
        "MSA server and OpenFold3 used its preset defaults (Structure Prediction).")
    rep("(52 sites for Boltz-2 and 33 sites for Protenix-v1; none for Chai-1 and OpenFold3; in-sample,",
        "(52 sites for Boltz-2 and 33 for Protenix-v1; Chai-1 and OpenFold3 had no site at this cut; in-sample,")
    rep("the cluster resampling unit, the stratified AUROC,", "the stratified AUROC,")
    # C1 review 2026-11-18_1850 (on the C1 text): OVERSTATE and UNCLEAR sentence fixes.
    rep("Boltz-2, run without its optional steering potentials, distorted the phosphate geometry at 60 of 93 sites, the "
        "other models at 2 or fewer.",
        "Boltz-2, run without its optional steering potentials, gave distorted phosphate bond lengths or angles at 60 "
        "of 93 sites (other models: 2 or fewer); the cause was not established.")
    rep(", and 0.73 to 0.89 within sequence clusters. The hydroxyl", ". The hydroxyl")
    rep("No difference in misplacement frequency between models was detected (exact sign test, smallest unadjusted P = "
        "0.125); too few sites were discordant to test equivalence.",
        "Paired sign tests detected no difference in misplacement frequency between models (smallest unadjusted P = "
        "0.125) but had too few discordant sites to test equivalence.")
    rep("The four models misplaced the phosphate group by more than 2.0 Å at 15% to 20% of the 93 sites of this "
        "benchmark, and in paired comparisons on the same sites, the pairs of models disagreed at too few sites to "
        "detect a difference (",
        "Each model misplaced the phosphate group by more than 2.0 Å at 15% to 20% of the 93 sites of this "
        "benchmark, which is dominated by two kinase clusters, and the paired comparisons on the same sites had too "
        "few discordant sites to detect a difference between models (")
    rep("Predicted phosphoprotein structures are used to study phosphorylation-dependent binding, so the accuracy of the "
        "modified residue affects their interpretation.",
        "Predicted phosphoprotein structures can be used to study phosphorylation-dependent binding, and their "
        "interpretation then depends on the accuracy of the modified residue.")
    rep("It was not limited to the top-ranked sample: the group was distorted at 83 of 93 sites in at least one of the "
        "5 samples and in all 5 at 43.",
        "The distortion was not limited to the top-ranked sample: the phosphate group was distorted in at least one of "
        "the 5 samples at 83 of 93 sites and in all 5 samples at 43 sites.")
    rep(", so no mislabeled, duplicated or missing atoms were found in these records", "")
    rep("lay outside 1.15–1.55 Å, so this distortion was not observed in these unmodified side chains;",
        "lay outside 1.15–1.55 Å;")
    rep("chain-level intervals are given as a sensitivity analysis, and the deviation from the analysis plan is "
        "documented in the Supporting Information.",
        "chain-level intervals, which the analysis plan specified, are given as a sensitivity analysis in the Results.")
    rep("OpenFold3 was run at version 0.4.2; the cited Zenodo record describes version 0.4.0.",
        "OpenFold3 was run at version 0.4.2 (Table 1; the cited Zenodo record describes version 0.4.0).")
    rep(" (the cited OpenFold3 record is version 0.4.0)", "")
    rep("The analyses followed a written plan dated 16 November 2026 (Supporting Information), which preceded the "
        "predictions analyzed here. The plan was written with knowledge of model behavior on a pilot set with "
        "different model inputs, so it is not a blind preregistration.",
        "The analyses followed a written plan dated 16 November 2026 (Supporting Information), written after a pilot "
        "set with different model inputs had been analyzed and before the predictions analyzed here were run, so it "
        "is not a blind preregistration.")
    # SI tables renumbered in first-citation order (same map as v2_supp.SI_MAP); ASSOCIATED CONTENT list re-sorted.
    from v2_supp import SI_MAP
    body = re.sub(r"Table S(\d)", lambda m_: f"Table S@{SI_MAP[int(m_.group(1))]}", body).replace("Table S@", "Table S")
    m_ = re.search(r"(\*\*Supporting Information\.\*\* )(Table S\d, [^;]*(?:; Table S\d, [^;]*)*); (Figure S1, [^;]*?\(PDF\)\.)", body)
    assert m_, "ASSOCIATED CONTENT list"
    items = sorted(m_.group(2).split("; "), key=lambda x: int(re.match(r"Table S(\d)", x).group(1)))
    body = body[:m_.start()] + m_.group(1) + "; ".join(items) + "; " + m_.group(3) + body[m_.end():]
    return body


if __name__ == "__main__":
    sys.exit(main())
```
