## Supporting Information: analysis archive (inputs, per-site results, scripts, top-ranked structures) for "Distorted Phosphate Groups in Boltz-2 Predictions: A Benchmark of Four Co-Folding Models on Kinase-Rich Phosphoprotein Crystal Structures": v2_collect.py

```
#!/usr/bin/env python3
"""Plan stage F: download, validate and score every finished v2 run.

  v2_collect.py [model ...]   -> data/v2/<model>/results.json   (exit 3 while any run is in flight)

Top-ranked sample per model, identified from the stage-C smokes (2026-11-16):
  boltz       predictions/<case>/<case>_model_0.pdb       Boltz writes samples sorted by confidence_score (smoke: 0.9108 > ... > 0.9039)
  chai        chai_out/ranking.json[0]["cif"]              the tool sorts by aggregate_score, highest first
  protenix    max ranking_score over *_summary_confidence_sample_<i>.json
  openfold_3  max sample_ranking_score over *_sample_<i>_confidences_aggregated.json
All 5 samples are scored too (secondary: spread). Each record carries the GPU line from gpu.txt.
"""
import json, re, subprocess, sys
from pathlib import Path

ROOT = Path(__file__).resolve().parent.parent
sys.path.insert(0, str(ROOT / "scripts"))
from collect_score import get, DRS, HD, HW, WES, q  # noqa: E402
from models import list_files  # noqa: E402
from v2_batch import ACTIVE, load  # noqa: E402

V2 = ROOT / "data/v2"
OK = {"SUCCEEDED", "COMPLETE"}


def dl(p):
    return get(f"{DRS}/access/{q(p)}?download=true", HD)


def samples(model, files):
    """[(rank_score, path)] for every sample; the first is the model's own top-ranked one."""
    if model == "boltz":
        s = sorted((int(re.search(r"_model_(\d+)\.pdb$", f).group(1)), f) for f in files if re.search(r"_model_\d+\.pdb$", f))
        return [(-i, f) for i, f in s]
    if model == "chai":
        rk = next(f for f in files if f.endswith("ranking.json"))
        base = rk.rsplit("chai_out/", 1)[0]
        return [(r["aggregate_score"], base + r["cif"]) for r in json.loads(dl(rk))]
    if model == "protenix":
        out = []
        for f in files:
            m = re.search(r"_summary_confidence_sample_(\d+)\.json$", f)
            if m:
                cif = next(x for x in files if x.endswith(f"_sample_{m.group(1)}.cif") and "predictions" in x)
                out.append((json.loads(dl(f))["ranking_score"], cif))
        return sorted(out, reverse=True)
    if model == "openfold_3":
        out = []
        for f in files:
            m = re.search(r"_sample_(\d+)_confidences_aggregated\.json$", f)
            if m:
                cif = f.replace("_confidences_aggregated.json", "_model.cif")
                out.append((json.loads(dl(f))["sample_ranking_score"], cif))
        return sorted(out, reverse=True)


def main():
    runs = load()
    busy = 0
    for model in sys.argv[1:] or list(runs):
        res_f = V2 / model / "results.json"; (V2 / model).mkdir(exist_ok=True)
        res = json.loads(res_f.read_text()) if res_f.exists() else {}
        for case, v in runs.get(model, {}).items():
            if case in res and res[case].get("run") == v.get("id"):
                continue
            if v.get("unconfirmed"):
                busy += 1; continue
            d = json.loads(get(f"{WES}/experiments/{v['id']}", HW)); st = d.get("state")
            if st in ACTIVE:
                busy += 1; continue
            rec = {"run": v["id"], "state": st, "attempt": v["attempt"]}
            if st in OK:
                outdir = d["request"]["experiment_params"]["outdir"].replace("s3://omic", "/omic")
                files = list_files(outdir)
                gpu = next((f for f in files if f.endswith("gpu.txt")), None)
                rec["gpu"] = dl(gpu).decode().splitlines()[0] if gpu else None
                ss = samples(model, files) or []
                rec["samples"] = []
                local = ROOT / "out/v2" / model / case; local.mkdir(parents=True, exist_ok=True)
                for rank, (score, p) in enumerate(ss):
                    lf = local / Path(p).name; lf.write_bytes(dl(p))
                    o = subprocess.run([sys.executable, str(ROOT / "scripts/v2_validate.py"), case, str(lf)], capture_output=True, text=True)
                    try:
                        val = json.loads(o.stdout.strip().splitlines()[-1])
                    except Exception:
                        val = {"valid": False, "why": (o.stderr or o.stdout)[-200:], "sites": []}
                    rec["samples"].append({"rank": rank, "rank_score": score, "file": p, **{k: val[k] for k in ("valid", "why", "sites")}})
                rec["top_valid"] = bool(rec["samples"]) and rec["samples"][0]["valid"]
            res[case] = rec
            res_f.write_text(json.dumps(res, indent=1))
        n_ok = sum(1 for r in res.values() if r.get("top_valid"))
        print(model, f"collected {len(res)}, top-ranked valid {n_ok}, not OK {[c for c, r in res.items() if r['state'] not in OK]}")
    return 3 if busy else 0


if __name__ == "__main__":
    raise SystemExit(main())
```
