## Supporting Information: analysis archive (inputs, per-site results, scripts, top-ranked structures) for "Distorted Phosphate Groups in Boltz-2 Predictions: A Benchmark of Four Co-Folding Models on Kinase-Rich Phosphoprotein Crystal Structures": v2_continuous.py

```
#!/usr/bin/env python3
"""Addendum A2 (2026-11-18, after the multi-AI JCIM review; not in the fixed plan).

1. Sequence clusters: MMseqs2 easy-cluster of the 63 full sequences at 30% identity, 50% coverage. Clusters, not
   chains, are the resampling unit here, because related chains (e.g. kinases) are not independent.
2. Continuous placement error, every model pair: per-site difference a - b, averaged within each cluster;
   two-sided sign-flip permutation tests on the cluster means and, robust to a few large errors, on the cluster medians (exact when <= 20 clusters, else 200,000 draws,
   seed 0), and a cluster-bootstrap 95% CI of the mean site difference (10,000 resamples, seed 0).
3. Misplacement at 1.0, 1.5, 2.0 and 3.0 A per model, and the 2.0 A discordance re-tested at cluster level
   (sign-flip permutation on per-cluster (only_a - only_b)).
5. Sensitivity: misplacement rate and phosphate-pLDDT AUROC CIs with the 13 clusters as the bootstrap unit.
4. Phosphorus vs oxygen error: with RMSD r over P + 3 O and phosphorus displacement p, the RMS oxygen error is
   sqrt((4 r^2 - p^2) / 3); medians per model.
Writes paper/v2/continuous_numbers.json.
"""
import json, random, subprocess, tempfile
from itertools import combinations, product
from pathlib import Path
import numpy as np

ROOT = Path(__file__).resolve().parent.parent
V2 = ROOT / "data/v2"
MODELS = ["boltz", "chai", "protenix", "openfold_3"]
THR = [1.0, 1.5, 2.0, 3.0]
B, NPERM = 10_000, 200_000


def clusters(names):
    seqs, cur = {}, None
    for line in (V2 / "query.fasta").read_text().splitlines():
        if line.startswith(">"):
            cur = line[1:].split()[0]; seqs[cur] = ""
        else:
            seqs[cur] += line.strip()
    with tempfile.TemporaryDirectory() as t:
        fa = Path(t) / "q.fa"
        fa.write_text("".join(f">{n}\n{seqs[n]}\n" for n in names))
        subprocess.run(["mmseqs", "easy-cluster", str(fa), f"{t}/c", f"{t}/tmp", "--min-seq-id", "0.3", "-c", "0.5",
                        "--cov-mode", "0", "-s", "7.5", "--threads", "8"], check=True, capture_output=True)
        return {m: r for r, m in (l.split("\t") for l in Path(f"{t}/c_cluster.tsv").read_text().splitlines())}


def signflip_p(vals, seed=0):
    vals = np.asarray(vals, float)
    obs = abs(vals.mean())
    if len(vals) <= 20:
        means = [abs(np.mean(vals * np.array(s))) for s in product([1, -1], repeat=len(vals))]
        return float(np.mean([m >= obs - 1e-12 for m in means]))
    rng = np.random.default_rng(seed)
    signs = rng.choice([1, -1], size=(NPERM, len(vals)))
    return float((np.abs((signs * vals).mean(1)) >= obs - 1e-12).mean())


def cboot(units, seed=0):
    rng = random.Random(seed); keys = list(units); vals = []
    for _ in range(B):
        pick = [x for k in (rng.choice(keys) for _ in keys) for x in units[k]]
        vals.append(float(np.mean(pick)))
    return [round(float(np.percentile(vals, 2.5)), 3), round(float(np.percentile(vals, 97.5)), 3)]


def cboot_cluster_means(units, seed=0):
    """Bootstrap the equal-weight cluster mean, matching the cluster-level permutation test."""
    rng = random.Random(seed); vals0 = [float(np.mean(v)) for v in units.values()]; vals = []
    for _ in range(B):
        vals.append(float(np.mean([rng.choice(vals0) for _ in vals0])))
    return [round(float(np.percentile(vals, 2.5)), 3), round(float(np.percentile(vals, 97.5)), 3)]


def main():
    sites = json.loads((ROOT / "paper/v2/paired_sites.json").read_text())
    names = sorted({s["case"] for s in sites})
    cl = clusters(names)
    out = {"n_sites": len(sites), "n_chains": len(names), "n_clusters": len(set(cl.values())),
           "largest_cluster": max(list(cl.values()).count(r) for r in set(cl.values())), "pairs": {}, "threshold_pairs": {}, "models": {}}
    for m in MODELS:
        r = np.array([s[m]["place_rmsd"] for s in sites]); p = np.array([s[m]["p_dev"] for s in sites])
        ox = np.sqrt(np.clip((4 * r ** 2 - p ** 2) / 3, 0, None))
        out["models"][m] = {"n_gt": {str(t): int((r > t).sum()) for t in THR},
                            "median_p": round(float(np.median(p)), 2), "median_oxygen": round(float(np.median(ox)), 2),
                            "median_rmsd": round(float(np.median(r)), 2)}
    for a, b in combinations(MODELS, 2):
        units, disc = {}, {}
        for s in sites:
            k = cl[s["case"]]
            units.setdefault(k, []).append(s[a]["place_rmsd"] - s[b]["place_rmsd"])
            disc[k] = disc.get(k, 0) + int(s[a]["mis"] and not s[b]["mis"]) - int(s[b]["mis"] and not s[a]["mis"])
        cm = [float(np.mean(v)) for v in units.values()]
        dv = [d for d in disc.values() if d != 0]
        thresh = {}
        for t in THR:
            tu = {}
            for s in sites:
                tu.setdefault(cl[s["case"]], []).append(int(s[a]["place_rmsd"] > t) - int(s[b]["place_rmsd"] > t))
            pooled = [x for vals in tu.values() for x in vals]
            cluster_means = [float(np.mean(v)) for v in tu.values()]
            thresh[str(t)] = {"risk_difference_a_minus_b": round(float(np.mean(pooled)), 4),
                              "mean_cluster_difference": round(float(np.mean(cluster_means)), 4),
                              "ci_cluster_boot": cboot_cluster_means(tu),
                              "perm_p_cluster": round(signflip_p(cluster_means), 4)}
        out["threshold_pairs"][f"{a}_vs_{b}"] = thresh
        out["pairs"][f"{a}_vs_{b}"] = {
            "mean_site_diff": round(float(np.mean([x for v in units.values() for x in v])), 3),
            "mean_site_diff_ci": cboot(units),
            "median_site_diff": round(float(np.median([x for v in units.values() for x in v])), 3),
            "perm_p_continuous": round(signflip_p(cm), 4),
            "perm_p_cluster_median": round(signflip_p([float(np.median(v)) for v in units.values()]), 4),
            "n_sites_a_higher": sum(1 for v in units.values() for x in v if x > 0),
            "n_sites_b_higher": sum(1 for v in units.values() for x in v if x < 0),
            "n_clusters_discordant": len(dv),
            "perm_p_mis_cluster": round(signflip_p(dv), 4) if dv else None}
    # 5. sensitivity: primary misplacement rate and phosphate-pLDDT AUROC with clusters as the bootstrap unit
    def auroc(sc, lab):
        pos = [x for x, l in zip(sc, lab) if l]; neg = [x for x, l in zip(sc, lab) if not l]
        if not pos or not neg:
            return None
        return sum((a < b) + 0.5 * (a == b) for a in pos for b in neg) / (len(pos) * len(neg))
    for m in MODELS:
        units = {}
        for s_ in sites:
            units.setdefault(cl[s_["case"]], []).append(s_[m])
        rng = random.Random(0); keys = list(units); rates, aus = [], []
        for _ in range(B):
            pick = [x for k in (rng.choice(keys) for _ in keys) for x in units[k]]
            rates.append(np.mean([x["mis"] for x in pick]))
            a_ = auroc([x["plddt"] for x in pick], [x["mis"] for x in pick])
            if a_ is not None:
                aus.append(a_)
        pc = lambda v: [round(float(np.percentile(v, 2.5)), 3), round(float(np.percentile(v, 97.5)), 3)]
        out["models"][m]["rate_ci_cluster"] = pc(rates)
        out["models"][m]["auroc_ci_cluster"] = pc(aus)
    (ROOT / "paper/v2/continuous_numbers.json").write_text(json.dumps(out, indent=1))
    (V2 / "clusters_30.json").write_text(json.dumps(cl, indent=1))
    print(json.dumps(out, indent=1))


if __name__ == "__main__":
    main()
```
