## Supporting Information: analysis archive (inputs, per-site results, scripts, top-ranked structures) for "Distorted Phosphate Groups in Boltz-2 Predictions: A Benchmark of Four Co-Folding Models on Kinase-Rich Phosphoprotein Crystal Structures": v2_d2.py

```
#!/usr/bin/env python3
"""Addendum A10 (day round D2, 2026-11-18, after the multi-AI JCIM review; not in the analysis plan).

No model is rerun; everything is computed from the saved top-ranked predictions in out/v2 and the crystals in data/cif.

1. Control for specificity: the hydroxyl oxygen (OG of Ser, OG1 of Thr, OH of Tyr) of every unmodified Ser, Thr and
   Tyr in the same 63 chains, against the same oxygen (the bridging ester oxygen) of the 93 phosphorylated residues.
   For each residue: superposition on the Calpha atoms whose crystal Calpha lies within 12 A of the crystal oxygen
   (as for the phosphate; residues matched by label_seq, as in score.py), error of the oxygen after superposition, and the pLDDT of that oxygen in the prediction.
   A residue is misplaced if the oxygen error is above 2.0 A. Residues with an alternative conformation or an
   occupancy below 1 at the oxygen in the crystal are left out. Per model: misplacement rate and AUROC of the
   oxygen pLDDT, with 95% CIs from 10,000 cluster-bootstrap resamples (seed 0), and the cluster-bootstrap CI of the
   AUROC difference (phosphorylated minus unmodified).
2. Superposition sensitivity: phosphate RMSD (P, O1P, O2P, O3P, best oxygen label permutation) after superposition
   on Calpha atoms within 8, 12 and 16 A of the crystal phosphorus and on all Calpha atoms of the chain; per model the
   number of misplaced sites, the number reclassified relative to 12 A, and the AUROC of phosphate pLDDT.
3. Minimum detectable difference of the exact two-sided sign test at alpha 0.05 for each model pair: the smallest
   split of the discordant sites at the 2.0 A threshold that would reach P < 0.05.
4. Holm adjustment over all model-comparison and homology P values reported in the paper (six 2.0 A sign tests,
   cluster permutation tests on mean and median continuous error and at 1.0, 1.5, 2.0 and 3.0 A, homology tests).
Writes paper/v2/d2_numbers.json.
"""
import json, random
from itertools import combinations, permutations
from pathlib import Path
import gemmi
import numpy as np
from scipy.stats import binomtest

ROOT = Path(__file__).resolve().parents[1]
V2, P, CIF, OUT = ROOT / "data/v2", ROOT / "paper/v2", ROOT / "data/cif", ROOT / "out/v2"
MODELS = ["boltz", "chai", "protenix", "openfold_3"]
HYD = {"SER": "OG", "THR": "OG1", "TYR": "OH", "SEP": "OG", "TPO": "OG1", "PTR": "OH"}
PHOS = ("SEP", "TPO", "PTR")
OXY = ("O1P", "O2P", "O3P")
NBOOT, SEED, MIS, ENV = 10000, 0, 2.0, 12.0


def xyz(a):
    return np.array([a.pos.x, a.pos.y, a.pos.z])


def auroc(scores, labels):
    """P(score of a misplaced residue < score of a well-placed one), ties 0.5 (Mann-Whitney via midranks)."""
    from scipy.stats import rankdata
    s = -np.asarray(scores, float); l = np.asarray(labels, bool)
    npos, nneg = int(l.sum()), int((~l).sum())
    if not npos or not nneg:
        return None
    r = rankdata(s)
    return float((r[l].sum() - npos * (npos + 1) / 2) / (npos * nneg))


def pc(vals):
    vals = sorted(v for v in vals if v is not None)
    return [round(vals[int(0.025 * len(vals))], 3), round(vals[min(len(vals) - 1, int(0.975 * len(vals)))], 3)]


def fit(pairs):
    X = np.array([x for x, _ in pairs]); Pp = np.array([p for _, p in pairs])
    xc, pcen = X.mean(0), Pp.mean(0)
    U, S, Vt = np.linalg.svd((Pp - pcen).T @ (X - xc)); d = np.sign(np.linalg.det(U @ Vt))
    R = U @ np.diag([1, 1, d]) @ Vt
    return lambda v: R.T @ (v - pcen) + xc


def env_pairs(xpoly, ppoly, centre, radius):
    out = []
    for xr in xpoly:
        j = xr.label_seq - 1 if xr.label_seq else -1
        xa = xr.find_atom("CA", "*")
        pa = ppoly[j].find_atom("CA", "*") if 0 <= j < len(ppoly) else None
        if xa and pa and (radius is None or xa.pos.dist(centre) <= radius):
            out.append((xyz(xa), xyz(pa)))
    return out


def top_file(m, case):
    rec = json.loads((V2 / m / "results.json").read_text())[case]
    return OUT / m / case / Path(rec["samples"][0]["file"]).name


def main():
    sites = json.loads((P / "paired_sites.json").read_text())
    cl = json.loads((V2 / "clusters_30.json").read_text())
    siteset = {(s["case"], s["seqid"], s["comp"]) for s in sites}
    rows = []                       # hydroxyl-oxygen rows, phosphorylated and unmodified
    sup = {m: [] for m in MODELS}   # superposition sensitivity rows (phosphosites)
    skipped = {"altloc_or_occ": 0, "name_mismatch": 0, "too_few_ca": 0}
    for case in sorted({s["case"] for s in sites}):
        pdb, ch = case.split("_")
        xs_alt = gemmi.read_structure(str(CIF / f"{pdb}.cif")); xs_alt.setup_entities()
        bad = set()
        for r in xs_alt[0][ch].get_polymer():
            if r.name in HYD:
                for a in r:
                    if a.name == HYD[r.name] and (a.altloc != "\0" or a.occ < 1):
                        bad.add(r.seqid.num)
        xs = gemmi.read_structure(str(CIF / f"{pdb}.cif")); xs.setup_entities(); xs.remove_alternative_conformations()
        xpoly = xs[0][ch].get_polymer()
        preds = {}
        for m in MODELS:
            ps = gemmi.read_structure(str(top_file(m, case))); ps.setup_entities()
            preds[m] = list(ps[0][0])  # residue k of the prediction = label_seq k of the crystal entity
        for xr in xpoly:
            i = xr.label_seq - 1 if xr.label_seq else -1
            if xr.name not in HYD:
                continue
            phos = xr.name in PHOS
            if phos and (case, xr.seqid.num, xr.name) not in siteset:
                continue
            if not phos and xr.seqid.num in bad:
                skipped["altloc_or_occ"] += 1; continue
            xo = xr.find_atom(HYD[xr.name], "*")
            if xo is None:
                continue
            row = {"case": case, "seqid": xr.seqid.num, "comp": xr.name, "phos": phos, "cluster": cl[case]}
            ok = True
            for m in MODELS:
                pr = preds[m][i] if 0 <= i < len(preds[m]) else None
                if pr is None or pr.name != xr.name or pr.find_atom(HYD[xr.name], "*") is None:
                    ok = False; break
                pairs = env_pairs(xpoly, preds[m], xo.pos, ENV)
                if len(pairs) < 4:
                    ok = False; break
                mv = fit(pairs)
                po = pr.find_atom(HYD[xr.name], "*")
                err = float(np.linalg.norm(mv(xyz(po)) - xyz(xo)))
                row[m] = {"err": round(err, 3), "plddt": round(po.b_iso, 1), "mis": err > MIS}
                if phos:
                    xp = xr.find_atom("P", "*")
                    rec = {}
                    for lab, rad in (("8", 8.0), ("12", 12.0), ("16", 16.0), ("global", None)):
                        prs = env_pairs(xpoly, preds[m], xp.pos, rad)
                        if len(prs) < 4:
                            rec[lab] = None; continue
                        mv2 = fit(prs)
                        pdv = float(np.linalg.norm(mv2(xyz(pr.find_atom("P", "*"))) - xyz(xp)))
                        best = min(float(np.sqrt(np.mean(np.square([pdv] + [float(np.linalg.norm(mv2(xyz(pr.find_atom(b, "*"))) - xyz(xr.find_atom(a, "*")))) for a, b in zip(OXY, perm)]))))
                                   for perm in permutations(OXY))
                        rec[lab] = round(best, 3)
                    s = next(s for s in sites if (s["case"], s["seqid"], s["comp"]) == (case, xr.seqid.num, xr.name))
                    sup[m].append({"rmsd": rec, "plddt": s[m]["plddt"], "scored_12": s[m]["place_rmsd"], "cluster": cl[case]})
            if ok:
                rows.append(row)
            elif not phos:
                skipped["name_mismatch"] += 1
    out = {"note": "day round D2 analyses, added after the multi-AI review; not in the analysis plan",
           "bootstrap": {"resamples": NBOOT, "seed": SEED}, "skipped_unmodified": skipped, "control": {}, "superposition": {}}
    ph = [r for r in rows if r["phos"]]; un = [r for r in rows if not r["phos"]]
    out["n_phos"], out["n_unmod"] = len(ph), len(un)
    out["n_unmod_by_type"] = {k: sum(r["comp"] == k for r in un) for k in ("SER", "THR", "TYR")}
    by_cl = {}
    for r in rows:
        by_cl.setdefault(r["cluster"], []).append(r)
    keys = sorted(by_cl)
    for m in MODELS:
        rate = lambda xs, f: (lambda v: sum(x[m]["mis"] for x in v) / len(v) if v else None)([x for x in xs if f(x)])
        au = lambda xs, f: auroc([x[m]["plddt"] for x in xs if f(x)], [x[m]["mis"] for x in xs if f(x)])
        isp, isu = (lambda x: x["phos"]), (lambda x: not x["phos"])
        rng = random.Random(SEED); bs = {"rp": [], "ru": [], "ap": [], "au": [], "ad": [], "rd": []}
        for _ in range(NBOOT):
            pick = [x for k in (rng.choice(keys) for _ in keys) for x in by_cl[k]]
            rp, ru, ap, au_ = rate(pick, isp), rate(pick, isu), au(pick, isp), au(pick, isu)
            bs["rp"].append(rp); bs["ru"].append(ru); bs["ap"].append(ap); bs["au"].append(au_)
            bs["ad"].append(None if ap is None or au_ is None else ap - au_)
            bs["rd"].append(None if rp is None or ru is None else rp - ru)
        ap0, au0 = au(rows, isp), au(rows, isu)
        out["control"][m] = {
            "phos_n_mis": sum(x[m]["mis"] for x in ph), "phos_rate": round(rate(rows, isp), 4), "phos_rate_ci": pc(bs["rp"]),
            "unmod_n_mis": sum(x[m]["mis"] for x in un), "unmod_rate": round(rate(rows, isu), 4), "unmod_rate_ci": pc(bs["ru"]),
            "rate_diff": round(rate(rows, isp) - rate(rows, isu), 4), "rate_diff_ci": pc(bs["rd"]),
            "phos_auroc": round(ap0, 3), "phos_auroc_ci": pc(bs["ap"]),
            "unmod_auroc": round(au0, 3), "unmod_auroc_ci": pc(bs["au"]),
            "auroc_diff": round(ap0 - au0, 3), "auroc_diff_ci": pc(bs["ad"]),
            "phos_median_err": round(float(np.median([x[m]["err"] for x in ph])), 2),
            "unmod_median_err": round(float(np.median([x[m]["err"] for x in un])), 2),
            "phos_median_plddt": round(float(np.median([x[m]["plddt"] for x in ph])), 1),
            "unmod_median_plddt": round(float(np.median([x[m]["plddt"] for x in un])), 1)}
    for m in MODELS:
        rs = sup[m]
        o = {"n": len(rs), "max_abs_diff_12_vs_scored": round(max(abs(r["rmsd"]["12"] - r["scored_12"]) for r in rs), 3)}
        base = [r["rmsd"]["12"] > MIS for r in rs]
        for lab in ("8", "12", "16", "global"):
            mis = [r["rmsd"][lab] is not None and r["rmsd"][lab] > MIS for r in rs]
            o[lab] = {"n_mis": sum(mis), "n_reclassified_vs_12": sum(a != b for a, b in zip(mis, base)),
                      "auroc": round(auroc([r["plddt"] for r in rs], mis), 3),
                      "median_rmsd": round(float(np.median([r["rmsd"][lab] for r in rs if r["rmsd"][lab] is not None])), 2)}
        out["superposition"][m] = o
    # 3. sign-test minimum detectable split
    out["sign_test_mdd"] = {}
    for a, b in combinations(MODELS, 2):
        oa = sum(s[a]["mis"] and not s[b]["mis"] for s in sites); ob = sum(s[b]["mis"] and not s[a]["mis"] for s in sites)
        n = oa + ob
        k = next((k for k in range(n, -1, -1) if binomtest(k, n, 0.5).pvalue >= 0.05), None)
        mdd = None if n == 0 else (k + 1 if k is not None and k + 1 <= n else None)
        out["sign_test_mdd"][f"{a}_vs_{b}"] = {"only_a": oa, "only_b": ob, "n_discordant": n,
                                                "min_split_for_p05": f"{mdd}-{n - mdd}" if mdd is not None else "none"}
    # 4. Holm over the exploratory P values the paper reports
    cn = json.loads((P / "continuous_numbers.json").read_text())
    ps_ = {}
    for k, v in out["sign_test_mdd"].items():
        ps_[f"sign test 2.0 A {k}"] = float(binomtest(v["only_a"], v["n_discordant"], 0.5).pvalue) if v["n_discordant"] else 1.0
    for k, v in cn["pairs"].items():
        ps_[f"continuous mean {k}"] = v["perm_p_continuous"]
        ps_[f"continuous median {k}"] = v["perm_p_cluster_median"]
        for t, tv in cn["threshold_pairs"][k].items():
            ps_[f"threshold {t} A {k}"] = tv["perm_p_cluster"]
    hn = P / "homology_phospho_numbers.json"
    if hn.exists():
        for m, v in json.loads(hn.read_text())["models"].items():
            ps_[f"homology {m}"] = v["exact_cluster_signflip_p"]
    order = sorted(ps_, key=lambda k: ps_[k]); n = len(order); adj, run = {}, 0.0
    for i, k in enumerate(order):
        run = max(run, min(1.0, (n - i) * ps_[k])); adj[k] = round(run, 4)
    out["holm"] = {"n_tests": n, "raw": ps_, "adjusted": adj, "n_raw_lt05": sum(bool(v < 0.05) for v in ps_.values()),
                   "raw_lt05": {k: round(ps_[k], 4) for k in order if ps_[k] < 0.05},
                   "min_adjusted": min(adj.values()), "n_adj_lt05": sum(bool(v < 0.05) for v in adj.values())}
    (P / "d2_numbers.json").write_text(json.dumps(out, indent=1))
    (V2 / "d2_rows.json").write_text(json.dumps({"hydroxyl": rows, "superposition": sup}, indent=0))
    print(json.dumps({k: v for k, v in out.items() if k != "holm"} | {"holm_summary": {k: out["holm"][k] for k in ("n_tests", "n_raw_lt05", "n_adj_lt05")}}, indent=1))


if __name__ == "__main__":
    main()
```
