## Supporting Information: analysis archive (inputs, per-site results, scripts, top-ranked structures) for "Distorted Phosphate Groups in Boltz-2 Predictions: A Benchmark of Four Co-Folding Models on Kinase-Rich Phosphoprotein Crystal Structures": v2_d3.py

```
#!/usr/bin/env python3
"""Addendum A11 (day round D3, 2026-11-18, after the multi-AI JCIM review of 11:40; not in the analysis plan).

No model is rerun; everything is computed from saved files (data/meta.json, data/selected.json, data/cases.json,
data/v2/*.json, the crystals in data/cif and the top-ranked predictions in out/v2).

1. Dataset flow: the number of entries, protein entities, unique sequences and chains at each selection step from
   the 504 entries returned by the PDB query to the 63 chains analysed.
2. Error decomposition at the 93 phosphosites: phosphate RMSD (P, O1P, O2P, O3P, best permutation of the three
   terminal oxygens; P fixed) after superposition on the backbone atoms N, CA and C of the phosphorylated residue and
   its two sequence neighbours (residue frame). A site misplaced at the scored 12 A superposition is called
   side-chain-driven if its residue-frame RMSD is also above 2.0 A and backbone-driven otherwise.
3. Geometry of the predicted phosphate: the three terminal P-O bond lengths, the ester P-O bond length and the
   six O-P-O angles of each predicted group, against the crystal groups.
4. Matched control: the hydroxyl-oxygen rows of A10 (d2_rows.json) stratified by residue type (Ser, Thr, Tyr) and
   by local backbone error (Calpha RMSD of residues i-2..i+2 after the 12 A superposition, at most 1.0 A or above).
   Per model the AUROC of the unmodified residues reweighted to the stratum distribution of the phosphosites
   (pooled, pair-weighted AUROC), compared with the phosphosite AUROC of the same oxygen; 95% CIs from 10,000 cluster-bootstrap resamples
   (seed 0).
Writes paper/v2/d3_numbers.json.
"""
import json, random
from itertools import permutations, combinations
from pathlib import Path
import gemmi
import numpy as np

import v2_d2 as d2

ROOT = Path(__file__).resolve().parents[1]
DATA, V2, P, CIF = ROOT / "data", ROOT / "data/v2", ROOT / "paper/v2", ROOT / "data/cif"
MODELS, OXY, MIS = d2.MODELS, d2.OXY, d2.MIS
ESTER = {"SEP": "OG", "TPO": "OG1", "PTR": "OH"}
NBOOT, SEED = 10000, 0


def flow():
    meta = json.loads((DATA / "meta.json").read_text())
    ents = []
    for e in meta:
        for pe in e.get("polymer_entities") or []:
            ep = pe.get("entity_poly") or {}
            seq = (ep.get("pdbx_seq_one_letter_code_can") or "").replace("\n", "")
            if ep.get("type") == "polypeptide(L)" and seq:
                ents.append((e["rcsb_id"], seq, (e["rcsb_entry_info"].get("resolution_combined") or [None])[0]))
    inlen = [x for x in ents if 50 <= len(x[1]) <= 600]
    sel = json.loads((DATA / "selected.json").read_text())
    cases = json.loads((DATA / "cases.json").read_text())
    all110 = json.loads((V2 / "cases_all110.json").read_text())
    final = json.loads((V2 / "clusters_30.json").read_text())
    unique = {}
    for x in sorted(inlen, key=lambda x: (x[2] if x[2] is not None else 99, len(x[1]))):
        unique.setdefault(x[1], x)
    sel_res = sorted(s["resolution"] for s in sel)
    not_sel = [x[2] for s, x in unique.items() if s not in {q["seq"] for q in sel}]
    return {"entries": len(meta), "protein_entities": len(ents), "entities_50_600": len(inlen),
            "entries_50_600": len({x[0] for x in inlen}), "unique_seqs_50_600": len(unique),
            "selected_seqs": len(sel), "selected_entries": len({s["pdb_id"] for s in sel}),
            "selected_max_res": max(sel_res), "not_selected_seqs": len(not_sel),
            "not_selected_min_res": min(r for r in not_sel if r is not None),
            "chains_with_site": len(cases), "entries_with_site": len({c["pdb_id"] for c in cases}),
            "chains_after_exclusion": len(all110), "chains_final": len(final)}


def pos(a):
    return np.array([a.pos.x, a.pos.y, a.pos.z])


def frame_pairs(xpoly, ppoly, i):
    out = []
    for j in (i - 1, i, i + 1):
        if not (0 <= j < len(ppoly)):
            continue
        xr = next((r for r in xpoly if r.label_seq == j + 1), None)
        if xr is None:
            continue
        for an in ("N", "CA", "C"):
            xa, pa = xr.find_atom(an, "*"), ppoly[j].find_atom(an, "*")
            if xa and pa:
                out.append((pos(xa), pos(pa)))
    return out


def best_rmsd(mv, xr, pr):
    pdv = float(np.linalg.norm(mv(pos(pr.find_atom("P", "*"))) - pos(xr.find_atom("P", "*"))))
    return min(float(np.sqrt(np.mean(np.square([pdv] + [float(np.linalg.norm(mv(pos(pr.find_atom(b, "*"))) - pos(xr.find_atom(a, "*"))))
                                                        for a, b in zip(OXY, perm)]))))
               for perm in permutations(OXY))


def geom(r):
    p = pos(r.find_atom("P", "*"))
    term = [float(np.linalg.norm(pos(r.find_atom(o, "*")) - p)) for o in OXY]
    est = float(np.linalg.norm(pos(r.find_atom(ESTER[r.name], "*")) - p))
    vec = [pos(r.find_atom(o, "*")) - p for o in OXY + (ESTER[r.name],)]
    ang = [float(np.degrees(np.arccos(np.clip(np.dot(a, b) / np.linalg.norm(a) / np.linalg.norm(b), -1, 1))))
           for a, b in combinations(vec, 2)]
    return term, est, ang


def badg(t, e, a):
    """1 if any terminal P-O bond is outside 1.40-1.65 A, the ester P-O outside 1.50-1.75 A or an O-P-O angle outside 95-125 degrees."""
    return int(any(not (1.40 <= x <= 1.65) for x in t) or not (1.50 <= e <= 1.75) or any(not (95 <= x <= 125) for x in a))


def wauroc(scores, labels, w):
    """Weighted AUROC: P(score of a misplaced residue < score of a well-placed one), pairs weighted by w_i * w_j, ties 0.5."""
    s = np.asarray(scores, float); l = np.asarray(labels, bool); w = np.asarray(w, float)
    if not l.any() or l.all():
        return None
    sn, wn = s[~l], w[~l]; o = np.argsort(sn); sn, wn = sn[o], wn[o]
    cw = np.concatenate([[0.0], np.cumsum(wn)]); tot = cw[-1]
    lo = np.searchsorted(sn, s[l], "left"); hi = np.searchsorted(sn, s[l], "right")
    above = tot - cw[hi]; ties = cw[hi] - cw[lo]
    return float(np.sum(w[l] * (above + 0.5 * ties)) / (np.sum(w[l]) * tot))


def local_ca(xpoly, ppoly, i, centre):
    pairs = d2.env_pairs(xpoly, ppoly, centre, d2.ENV)
    mv = d2.fit(pairs)
    dev = []
    for j in range(i - 2, i + 3):
        xr = next((r for r in xpoly if r.label_seq == j + 1), None)
        if xr is None or not (0 <= j < len(ppoly)):
            continue
        xa, pa = xr.find_atom("CA", "*"), ppoly[j].find_atom("CA", "*")
        if xa and pa:
            dev.append(float(np.sum(np.square(mv(pos(pa)) - pos(xa)))))
    return float(np.sqrt(np.mean(dev))) if dev else None


def main():
    sites = json.loads((P / "paired_sites.json").read_text())
    cl = json.loads((V2 / "clusters_30.json").read_text())
    rows = json.loads((V2 / "d2_rows.json").read_text())["hydroxyl"]
    out = {"note": "day round D3 analyses (A11), added after the multi-AI review; not in the analysis plan",
           "bootstrap": {"resamples": NBOOT, "seed": SEED}, "flow": flow()}
    dec = {m: [] for m in MODELS}
    gx = {"term": [], "ester": [], "ang": [], "bad": 0}
    gp = {m: {"term": [], "ester": [], "ang": [], "bad": 0} for m in MODELS}
    lca = {}
    by_case = {}
    for r in rows:
        by_case.setdefault(r["case"], []).append(r)
    for case in sorted(by_case):
        pdb, ch = case.split("_")
        xs = gemmi.read_structure(str(CIF / f"{pdb}.cif")); xs.setup_entities(); xs.remove_alternative_conformations()
        xpoly = xs[0][ch].get_polymer()
        lab = {r.seqid.num: r for r in xpoly}
        preds = {}
        for m in MODELS:
            ps = gemmi.read_structure(str(d2.top_file(m, case))); ps.setup_entities()
            preds[m] = list(ps[0][0])
        for row in by_case[case]:
            xr = lab[row["seqid"]]; i = xr.label_seq - 1
            centre = xr.find_atom(d2.HYD[xr.name], "*").pos
            for m in MODELS:
                lca[(case, row["seqid"], m)] = local_ca(xpoly, preds[m], i, centre)
            if not row["phos"]:
                continue
            s = next(s for s in sites if (s["case"], s["seqid"], s["comp"]) == (case, row["seqid"], row["comp"]))
            t, e, a = geom(xr); gx["term"] += t; gx["ester"].append(e); gx["ang"] += a; gx["bad"] += badg(t, e, a)
            for m in MODELS:
                pr = preds[m][i]
                fr = best_rmsd(d2.fit(frame_pairs(xpoly, preds[m], i)), xr, pr)
                dec[m].append({"scored": s[m]["place_rmsd"], "frame": round(fr, 3), "plddt": s[m]["plddt"],
                               "local_ca": lca[(case, row["seqid"], m)]})
                t, e, a = geom(pr); gp[m]["term"] += t; gp[m]["ester"].append(e); gp[m]["ang"] += a; gp[m]["bad"] += badg(t, e, a)
                dec[m][-1]["badgeom"] = badg(t, e, a)
    # 2. decomposition
    out["decomposition"] = {}
    for m in MODELS:
        rs = dec[m]; mis = [r for r in rs if r["scored"] > MIS]
        out["decomposition"][m] = {
            "n": len(rs), "n_mis": len(mis),
            "n_mis_sidechain": sum(r["frame"] > MIS for r in mis), "n_mis_backbone": sum(r["frame"] <= MIS for r in mis),
            "n_frame_mis": sum(r["frame"] > MIS for r in rs),
            "n_frame_mis_not_scored_mis": sum(r["frame"] > MIS and r["scored"] <= MIS for r in rs),
            "median_frame": round(float(np.median([r["frame"] for r in rs])), 2),
            "median_frame_mis": round(float(np.median([r["frame"] for r in mis])), 2) if mis else None,
            "auroc_frame": round(d2.auroc([r["plddt"] for r in rs], [r["frame"] > MIS for r in rs]), 3),
            "n_badgeom": sum(r["badgeom"] for r in rs), "n_badgeom_mis": sum(r["badgeom"] for r in mis),
            "n_badgeom_wellplaced": sum(r["badgeom"] for r in rs if r["scored"] <= MIS)}
    # 3. geometry
    def summ(d):
        return {"term_median": round(float(np.median(d["term"])), 3), "term_min": round(min(d["term"]), 3),
                "term_max": round(max(d["term"]), 3), "ester_median": round(float(np.median(d["ester"])), 3),
                "ester_min": round(min(d["ester"]), 3), "ester_max": round(max(d["ester"]), 3),
                "ang_median": round(float(np.median(d["ang"])), 1), "ang_min": round(min(d["ang"]), 1),
                "ang_max": round(max(d["ang"]), 1),
                "n_term_out_1_40_1_65": sum(not (1.40 <= x <= 1.65) for x in d["term"]),
                "n_ester_out_1_50_1_75": sum(not (1.50 <= x <= 1.75) for x in d["ester"]),
                "n_ang_out_95_125": sum(not (95 <= x <= 125) for x in d["ang"]), "n_groups": len(d["ester"]),
                "n_groups_any_out": d["bad"]}
    out["geometry"] = {"crystal": summ(gx)} | {m: summ(gp[m]) for m in MODELS}
    # 4. matched control
    def stratum(r, m):
        typ = r["comp"] if not r["phos"] else {"SEP": "SER", "TPO": "THR", "PTR": "TYR"}[r["comp"]]
        v = lca[(r["case"], r["seqid"], m)]
        return typ, (v is not None and v > 1.0)

    def rew_auc(rs, m):
        """Unmodified residues reweighted so that their distribution over strata (residue type x local backbone error
        <= 1 or > 1 A) matches that of the phosphosites in rs; pooled weighted AUROC."""
        ph = [r for r in rs if r["phos"]]; un = [r for r in rs if not r["phos"]]
        cp, cu = {}, {}
        for r in ph:
            cp[stratum(r, m)] = cp.get(stratum(r, m), 0) + 1
        for r in un:
            cu[stratum(r, m)] = cu.get(stratum(r, m), 0) + 1
        keep = [r for r in un if stratum(r, m) in cp]
        if not keep or not ph:
            return None
        w = [cp[stratum(r, m)] / cu[stratum(r, m)] for r in keep]
        return wauroc([r[m]["plddt"] for r in keep], [r[m]["mis"] for r in keep], w)

    by_cl = {}
    for r in rows:
        by_cl.setdefault(r["cluster"], []).append(r)
    keys = sorted(by_cl)
    out["matched_control"] = {}
    for m in MODELS:
        ph = [r for r in rows if r["phos"]]
        w = {}
        for r in ph:
            w[stratum(r, m)] = w.get(stratum(r, m), 0) + 1
        base_un = rew_auc(rows, m)
        base_ph = d2.auroc([r[m]["plddt"] for r in ph], [r[m]["mis"] for r in ph])
        per_type = {}
        for t in ("SER", "THR", "TYR"):
            u = [r for r in rows if not r["phos"] and r["comp"] == t]
            p_ = [r for r in ph if stratum(r, m)[0] == t]
            per_type[t] = {"n_unmod": len(u), "n_phos": len(p_),
                           "unmod_auroc": round(d2.auroc([r[m]["plddt"] for r in u], [r[m]["mis"] for r in u]), 3),
                           "phos_n_mis": sum(r[m]["mis"] for r in p_)}
        rng = random.Random(SEED); bd, bu = [], []
        for _ in range(NBOOT):
            pick = [x for k in (rng.choice(keys) for _ in keys) for x in by_cl[k]]
            pp = [r for r in pick if r["phos"]]
            a = d2.auroc([r[m]["plddt"] for r in pp], [r[m]["mis"] for r in pp])
            u = rew_auc(pick, m)
            bu.append(u); bd.append(None if a is None or u is None else a - u)
        out["matched_control"][m] = {"strata_weights": {f"{k[0]}_{'bb_gt1' if k[1] else 'bb_le1'}": v for k, v in w.items()},
                                     "phos_auroc": round(base_ph, 3), "unmod_reweighted_auroc": round(base_un, 3),
                                     "unmod_reweighted_auroc_ci": d2.pc(bu),
                                     "diff": round(base_ph - base_un, 3), "diff_ci": d2.pc(bd), "per_type": per_type}
    (P / "d3_numbers.json").write_text(json.dumps(out, indent=1))
    print(json.dumps(out, indent=1))


if __name__ == "__main__":
    main()
```
