## Supporting Information: analysis archive (inputs, per-site results, scripts, top-ranked structures) for "Distorted Phosphate Groups in Boltz-2 Predictions: A Benchmark of Four Co-Folding Models on Kinase-Rich Phosphoprotein Crystal Structures": v2_d4.py

```
#!/usr/bin/env python3
"""Addendum A12 (day round D4, 2026-11-18, after the multi-AI JCIM review of 12:05; not in the analysis plan).

No model is rerun; everything is computed from saved files.
1. Dataset flow detail: the selection order (resolution, then shorter sequence) at the 2.09 A boundary, and the
   step from the 109 entries of the 120 selected sequences to the 111 chains in 63 entries that carry a SEP/TPO/PTR
   with all phosphate atoms modeled (sites are taken from every protein chain of a selected entry).
2. Boltz-2 phosphate geometry: pLDDT and placement error at distorted and intact groups, misplacement judged on the
   P atom alone (unaffected by the terminal oxygens), and the distribution of terminal P-O bond lengths (Figure S1).
3. Cross-tabulation of the two decompositions of misplaced sites (residue-frame RMSD > 2.0 A; local Calpha RMSD of
   residues i-2..i+2 > 1.0 A).
4. Superposition-free measure: lDDT of the P atom over the Calpha atoms within 15 A in the crystal (thresholds
   0.5, 1, 2, 4 A), its Spearman correlation with the scored placement error, and the Spearman correlation of pLDDT
   with the placement error and with the P-atom lDDT; 95% CIs from 10,000 cluster-bootstrap resamples (seed 0).
5. Control sample: chains and clusters contributing unmodified Ser/Thr/Tyr residues.
Writes paper/v2/d4_numbers.json and paper/v2/fig/figS1_po_bonds.png.
"""
import json, random
from pathlib import Path
import gemmi
import numpy as np
from scipy.stats import spearmanr

import v2_d2 as d2
import v2_d3 as d3

ROOT = Path(__file__).resolve().parents[1]
DATA, V2, P, CIF = ROOT / "data", ROOT / "data/v2", ROOT / "paper/v2", ROOT / "data/cif"
MODELS, MIS = d2.MODELS, d2.MIS
NBOOT, SEED, R0 = 10000, 0, 15.0
PH = {"SEP", "TPO", "PTR"}


def flow2():
    sel = json.loads((DATA / "selected.json").read_text())
    cases = json.loads((DATA / "cases.json").read_text())
    meta = json.loads((DATA / "meta.json").read_text())
    seqs = {}
    for e in meta:
        res = (e["rcsb_entry_info"].get("resolution_combined") or [None])[0]
        for pe in e.get("polymer_entities") or []:
            ep = pe.get("entity_poly") or {}
            s = (ep.get("pdbx_seq_one_letter_code_can") or "").replace("\n", "")
            if ep.get("type") == "polypeptide(L)" and s and 50 <= len(s) <= 600:
                seqs.setdefault(s, []).append(res)
    selset = {s["seq"] for s in sel}
    best = {s: min(r if r is not None else 99 for r in v) for s, v in seqs.items()}
    at = [s for s, r in best.items() if abs(r - 2.09) < 1e-6]
    entries = sorted({s["pdb_id"] for s in sel}); with_site = {c["pdb_id"] for c in cases}
    sites_all = json.loads((DATA / "sites.json").read_text())
    kinds = []
    for pid in entries:
        if pid in with_site:
            continue
        st = gemmi.read_structure(str(CIF / f"{pid}.cif")); st.setup_entities()
        lens = [len(st[0][c].get_polymer()) for c in {x["chain"] for x in sites_all if x["pdb_id"] == pid}]
        kinds.append("none" if not lens else "short" if max(lens) < 50 else "long" if min(lens) > 600 else "other")
    return {"order": "resolution, then shorter sequence", "n_seq_at_2_09": len(at),
            "n_seq_at_2_09_selected": sum(s in selset for s in at),
            "n_seq_at_2_09_not_selected": sum(s not in selset for s in at),
            "selected_entries": len(entries), "entries_with_site": len(with_site & set(entries)),
            "entries_with_resolved_site": len({x["pdb_id"] for x in sites_all} & set(entries)),
            "entries_without_site": len(kinds), "lost_site_chain_short": kinds.count("short"),
            "lost_site_chain_long": kinds.count("long"), "lost_no_site": kinds.count("none"), "lost_other": kinds.count("other"), "chains_with_site": len(cases)}


def lddt_p(xpoly, ppoly, xP, pP, skip):
    """lDDT of the P atom over crystal Calpha atoms within R0 of the crystal P (excluding residue skip)."""
    sc = []
    for xr in xpoly:
        j = xr.label_seq - 1
        if j == skip or not (0 <= j < len(ppoly)):
            continue
        xa, pa = xr.find_atom("CA", "*"), ppoly[j].find_atom("CA", "*")
        if not (xa and pa):
            continue
        dx = float(np.linalg.norm(d3.pos(xa) - xP))
        if dx > R0:
            continue
        dp = float(np.linalg.norm(d3.pos(pa) - pP))
        sc.append(np.mean([abs(dx - dp) < t for t in (0.5, 1.0, 2.0, 4.0)]))
    return float(np.mean(sc)) if sc else None


def main():
    sites = json.loads((P / "paired_sites.json").read_text())
    cl = json.loads((V2 / "clusters_30.json").read_text())
    rows = json.loads((V2 / "d2_rows.json").read_text())["hydroxyl"]
    out = {"note": "day round D4 analyses (A12), added after the multi-AI review; not in the analysis plan",
           "bootstrap": {"resamples": NBOOT, "seed": SEED}, "flow": flow2()}
    per = {m: [] for m in MODELS}; terms = {"crystal": []} | {m: [] for m in MODELS}
    for case in sorted({s["case"] for s in sites}):
        pdb, ch = case.split("_")
        xs = gemmi.read_structure(str(CIF / f"{pdb}.cif")); xs.setup_entities(); xs.remove_alternative_conformations()
        xpoly = xs[0][ch].get_polymer(); lab = {r.seqid.num: r for r in xpoly}
        preds = {}
        for m in MODELS:
            ps = gemmi.read_structure(str(d2.top_file(m, case))); ps.setup_entities(); preds[m] = list(ps[0][0])
        for s in [s for s in sites if s["case"] == case]:
            xr = lab[s["seqid"]]; i = xr.label_seq - 1
            t, _, _ = d3.geom(xr); terms["crystal"] += t
            centre = xr.find_atom(d2.HYD[xr.name], "*").pos
            for m in MODELS:
                pr = preds[m][i]
                t, e, a = d3.geom(pr); terms[m] += t
                fr = d3.best_rmsd(d2.fit(d3.frame_pairs(xpoly, preds[m], i)), xr, pr)
                per[m].append({"cluster": cl[case], "scored": s[m]["place_rmsd"], "p_dev": s[m]["p_dev"],
                               "plddt": s[m]["plddt"], "bad": d3.badg(t, e, a), "frame": fr,
                               "local_ca": d3.local_ca(xpoly, preds[m], i, centre),
                               "lddt_p": lddt_p(xpoly, preds[m], d3.pos(xr.find_atom("P", "*")), d3.pos(pr.find_atom("P", "*")), i)})
    med = lambda v: round(float(np.median(v)), 2) if v else None
    out["geometry_detail"] = {}
    for m in MODELS:
        rs = per[m]; bad = [r for r in rs if r["bad"]]; ok = [r for r in rs if not r["bad"]]
        out["geometry_detail"][m] = {
            "n_bad": len(bad), "n_ok": len(ok), "plddt_median_bad": med([r["plddt"] for r in bad]),
            "plddt_median_ok": med([r["plddt"] for r in ok]), "rmsd_median_bad": med([r["scored"] for r in bad]),
            "rmsd_median_ok": med([r["scored"] for r in ok]),
            "n_mis_rmsd": sum(r["scored"] > MIS for r in rs), "n_mis_p_atom": sum(r["p_dev"] > MIS for r in rs),
            "n_mis_both": sum(r["scored"] > MIS and r["p_dev"] > MIS for r in rs),
            "auroc_p_atom": round(d2.auroc([r["plddt"] for r in rs], [r["p_dev"] > MIS for r in rs]), 3),
            "auroc_ok_only": (round(d2.auroc([r["plddt"] for r in ok], [r["scored"] > MIS for r in ok]), 3)
                              if ok and 0 < sum(r["scored"] > MIS for r in ok) < len(ok) else None),
            "n_term_bonds_lt_1_0": sum(x < 1.0 for x in terms[m])}
    out["crosstab"] = {}
    for m in MODELS:
        mis = [r for r in per[m] if r["scored"] > MIS]
        f = lambda a, b: sum((r["frame"] > MIS) == a and ((r["local_ca"] or 0) > 1.0) == b for r in mis)
        out["crosstab"][m] = {"n_mis": len(mis), "frame_hi_ca_hi": f(True, True), "frame_hi_ca_lo": f(True, False),
                              "frame_lo_ca_hi": f(False, True), "frame_lo_ca_lo": f(False, False)}
    keys = sorted({r["cluster"] for r in per[MODELS[0]]})
    out["superposition_free"] = {}
    for m in MODELS:
        rs = [r for r in per[m] if r["lddt_p"] is not None]
        by = {}
        for r in rs:
            by.setdefault(r["cluster"], []).append(r)
        def rho(x, y):
            v = spearmanr(x, y).statistic
            return None if v != v else float(v)
        st = lambda rr: (rho([r["lddt_p"] for r in rr], [r["scored"] for r in rr]),
                         rho([r["plddt"] for r in rr], [r["scored"] for r in rr]),
                         rho([r["plddt"] for r in rr], [r["lddt_p"] for r in rr]))
        base = st(rs); rng = random.Random(SEED); bs = [[], [], []]
        for _ in range(NBOOT):
            pick = [x for k in (rng.choice(keys) for _ in keys) for x in by.get(k, [])]
            for j, val in enumerate(st(pick)):
                bs[j].append(val)
        out["superposition_free"][m] = {
            "n": len(rs), "lddt_p_median": med([r["lddt_p"] for r in rs]),
            "lddt_p_median_mis": med([r["lddt_p"] for r in rs if r["scored"] > MIS]),
            "lddt_p_median_ok": med([r["lddt_p"] for r in rs if r["scored"] <= MIS]),
            "rho_lddt_rmsd": round(base[0], 3), "rho_lddt_rmsd_ci": d2.pc(bs[0]),
            "rho_plddt_rmsd": round(base[1], 3), "rho_plddt_rmsd_ci": d2.pc(bs[1]),
            "rho_plddt_lddt": round(base[2], 3), "rho_plddt_lddt_ci": d2.pc(bs[2])}
    un = [r for r in rows if not r["phos"]]
    out["control_sample"] = {"n_unmod": len(un), "n_chains": len({r["case"] for r in un}),
                             "n_clusters": len({r["cluster"] for r in un})}
    import matplotlib; matplotlib.use("Agg"); import matplotlib.pyplot as plt
    fig, axs = plt.subplots(1, 5, figsize=(13, 2.8), sharey=False)
    lab = {"crystal": "Crystal", "boltz": "Boltz-2", "chai": "Chai-1", "protenix": "Protenix-v1", "openfold_3": "OpenFold3"}
    for ax, k in zip(axs, ["crystal"] + MODELS):
        ax.hist(terms[k], bins=np.arange(0.0, 1.95, 0.05), color="0.35")
        ax.axvspan(1.40, 1.65, color="tab:blue", alpha=0.15, lw=0)
        ax.set_title(lab[k], fontsize=10); ax.set_xlabel("terminal P–O bond (Å)", fontsize=9); ax.tick_params(labelsize=8)
    axs[0].set_ylabel("bonds (of 279)", fontsize=9)
    fig.tight_layout(); fig.savefig(P / "fig" / "figS1_po_bonds.png", dpi=200)
    (P / "d4_numbers.json").write_text(json.dumps(out, indent=1))
    print(json.dumps(out, indent=1))


if __name__ == "__main__":
    main()
```
