## Supporting Information: analysis archive (inputs, per-site results, scripts, top-ranked structures) for "Distorted Phosphate Groups in Boltz-2 Predictions: A Benchmark of Four Co-Folding Models on Kinase-Rich Phosphoprotein Crystal Structures": v2_d5.py

```
#!/usr/bin/env python3
"""Addendum A13 (day round D5, 2026-11-18, after the multi-AI JCIM review of 12:27; not in the analysis plan).

No model is rerun; everything is computed from saved files.
1. Boltz-2 output check: for every phosphosite, the atom names, atom count and duplicate names of the SEP/TPO/PTR
   record in all five Boltz-2 samples, and whether the phosphate group is distorted (same rule as A11) in each sample.
2. Distortion in unmodified side chains of the same top-ranked predictions, for all four models: the bonds
   CB-OG (Ser), CB-OG1 (Thr), CZ-OH (Tyr), CG-OD1/OD2 (Asp), CD-OE1/OE2 (Glu) outside 1.15-1.55 A.
3. Positive predictive value and sensitivity of the residue pLDDT at cuts 70 and 80 (site level, descriptive).
Writes paper/v2/d5_numbers.json.
"""
import json
from collections import Counter
from pathlib import Path
import gemmi
import numpy as np

import v2_d2 as d2
import v2_d3 as d3

ROOT = Path(__file__).resolve().parents[1]
V2, P, OUT = ROOT / "data/v2", ROOT / "paper/v2", ROOT / "out/v2"
MODELS = d2.MODELS
PH = {"SEP", "TPO", "PTR"}
BONDS = {"SER": [("CB", "OG")], "THR": [("CB", "OG1")], "TYR": [("CZ", "OH")],
         "ASP": [("CG", "OD1"), ("CG", "OD2")], "GLU": [("CD", "OE1"), ("CD", "OE2")]}


def files(m, case):
    rec = json.loads((V2 / m / "results.json").read_text())[case]
    return [OUT / m / case / Path(s["file"]).name for s in rec["samples"]]


def main():
    sites = json.loads((P / "paired_sites.json").read_text())
    cases = sorted({s["case"] for s in sites})
    # 1. Boltz-2 records in all samples
    names, counts, dups, bad_by_sample, n_samples = Counter(), Counter(), 0, [], 0
    per_site_bad = []
    for case in cases:
        fs = files("boltz", case)
        sts = [gemmi.read_structure(str(f)) for f in fs]
        pdb, chn = case.split("_")
        xs = gemmi.read_structure(str(d3.CIF / f"{pdb}.cif")); xs.setup_entities(); xs.remove_alternative_conformations()
        lab = {r.seqid.num: r.label_seq for r in xs[0][chn].get_polymer()}
        for s in [s for s in sites if s["case"] == case]:
            flags = []
            for k, st in enumerate(sts):
                r = list(st[0][0])[lab[s["seqid"]] - 1]
                assert r.name == s["comp"], (case, s["seqid"], r.name)
                an = [a.name for a in r]
                names[(r.name, tuple(sorted(an)))] += 1
                counts[len(an)] += 1
                dups += len(an) - len(set(an))
                t, e, a = d3.geom(r)
                flags.append(d3.badg(t, e, a))
            n_samples = max(n_samples, len(sts))
            per_site_bad.append(flags)
    nb = [sum(f) for f in per_site_bad]
    out = {"note": "day round D5 analyses (A13), added after the multi-AI review; not in the analysis plan",
           "boltz_records": {
               "n_sites": len(per_site_bad), "n_samples": n_samples,
               "atom_name_sets": sorted({f"{k[0]}: {' '.join(k[1])}" for k in names}),
               "n_duplicate_atom_names": dups,
               "atom_counts": dict(sorted(counts.items())),
               "distorted_top_sample": sum(f[0] for f in per_site_bad),
               "distorted_any_sample": sum(x > 0 for x in nb),
               "distorted_all_samples": sum(x == n_samples for x in nb),
               "distorted_none": sum(x == 0 for x in nb),
               "distorted_sample_fraction": round(sum(nb) / (len(nb) * n_samples), 3)}}
    # 2. unmodified side chains
    sc = {}
    for m in MODELS:
        nbond, nout, nres, nres_bad, mn = 0, 0, 0, 0, 9.0
        for case in cases:
            st = gemmi.read_structure(str(d2.top_file(m, case)))
            for r in st[0][0]:
                if r.name not in BONDS:
                    continue
                ok = True; seen = False
                for a1, a2 in BONDS[r.name]:
                    x, y = r.find_atom(a1, "*"), r.find_atom(a2, "*")
                    if not (x and y):
                        continue
                    seen = True
                    dd = x.pos.dist(y.pos); nbond += 1; mn = min(mn, dd)
                    if not (1.15 <= dd <= 1.55):
                        nout += 1; ok = False
                if seen:
                    nres += 1; nres_bad += (not ok)
        sc[m] = {"n_bonds": nbond, "n_bonds_out": nout, "n_res": nres, "n_res_bad": nres_bad, "min_bond": round(mn, 3)}
    out["unmodified_sidechains"] = sc
    # 3. PPV at cuts
    ppv = {}
    for m in MODELS:
        ppv[m] = {}
        mis = [s[m]["mis"] for s in sites]; pl = [s[m]["plddt"] for s in sites]
        for cut in (70, 80):
            flag = [p < cut for p in pl]
            tp = sum(f and y for f, y in zip(flag, mis))
            ppv[m][str(cut)] = {"n_flag": sum(flag), "tp": tp, "n_mis": sum(mis),
                                "ppv": round(tp / sum(flag), 2) if sum(flag) else None,
                                "sens": round(tp / sum(mis), 2) if sum(mis) else None}
    out["ppv"] = ppv
    (P / "d5_numbers.json").write_text(json.dumps(out, indent=1))
    print(json.dumps(out, indent=1))


if __name__ == "__main__":
    main()
```
