## Supporting Information: analysis archive (inputs, per-site results, scripts, top-ranked structures) for "Distorted Phosphate Groups in Boltz-2 Predictions: A Benchmark of Four Co-Folding Models on Kinase-Rich Phosphoprotein Crystal Structures": v2_d6.py

```
#!/usr/bin/env python3
"""Addendum A14 (day round D6, 2026-11-18, after the multi-AI JCIM review of 12:49; not in the analysis plan).

No model is rerun; everything is computed from saved files.
1. Selection-independent AUROC: for each run, one valid sample drawn at random (seed 0) instead of the top-ranked one;
   AUROC of phosphate pLDDT for misplacement (> 2.0 A) with 95% cluster-bootstrap CI; and the spread of that AUROC
   over 1,000 independent random draws (median, 2.5th and 97.5th percentiles).
2. How strongly each ranking score follows the site pLDDT: fraction of runs whose top-ranked sample also has the
   highest phosphate pLDDT among its valid samples (1 in 5 expected by chance with 5 samples), and the median
   within-run Spearman correlation between rank order and phosphate pLDDT.
3. Leave-one-cluster-out: AUROC of phosphate pLDDT on the top-ranked samples with each sequence cluster removed in
   turn (range), and the number of clusters that contain at least one misplaced site.
Writes paper/v2/d6_numbers.json.
"""
import json, random
from pathlib import Path
import numpy as np
from scipy.stats import spearmanr

import v2_robust as rb

ROOT = Path(__file__).resolve().parents[1]
V2, P = ROOT / "data/v2", ROOT / "paper/v2"
MODELS, MIS = rb.MODELS, rb.MIS
NDRAW = 1000


def main():
    sites = json.loads((P / "paired_sites.json").read_text())
    cl = json.loads((V2 / "clusters_30.json").read_text())
    key = {(s["case"], s["seqid"], s["comp"]) for s in sites}
    cases = sorted({s["case"] for s in sites})
    fa = lambda xs: rb.auroc([-x["plddt"] for x in xs], [x["mis"] for x in xs])
    out = {"note": "day round D6 analyses (A14), added after the multi-AI review; not in the analysis plan",
           "seed": 0, "n_draws": NDRAW, "random_sample": {}, "ranking": {}, "loco": {}}
    for m in MODELS:
        res = json.loads((V2 / m / "results.json").read_text())
        valid = {c: sorted([x for x in res[c]["samples"] if x.get("valid")], key=lambda x: x["rank"]) for c in cases}
        def recs(sample, case):
            return [{"plddt": st["plddt"], "mis": st["place_rmsd"] > MIS} for st in sample["sites"]
                    if (case, st["seqid"], st["comp"]) in key]
        # 1. random sample per run
        rng = random.Random(0)
        units = {}
        for c in cases:
            units.setdefault(cl[c], []).extend(recs(rng.choice(valid[c]), c))
        allr = [x for v in units.values() for x in v]
        draws = []
        for d in range(NDRAW):
            r2 = random.Random(1000 + d)
            xs = [x for c in cases for x in recs(r2.choice(valid[c]), c)]
            draws.append(fa(xs))
        out["random_sample"][m] = {"n": len(allr), "n_mis": sum(x["mis"] for x in allr), "auroc": round(fa(allr), 3),
                                   "auroc_ci_cluster": rb.cluster_boot(units, fa),
                                   "draws_median": round(float(np.median(draws)), 3),
                                   "draws_p2_5": round(float(np.percentile(draws, 2.5)), 3),
                                   "draws_p97_5": round(float(np.percentile(draws, 97.5)), 3)}
        # 2. ranking vs site pLDDT
        top_is_max, rhos, nruns = 0, [], 0
        for c in cases:
            v = valid[c]
            if len(v) < 2:
                continue
            ps = [float(np.mean([st["plddt"] for st in x["sites"] if (c, st["seqid"], st["comp"]) in key])) for x in v]
            nruns += 1
            top_is_max += ps[0] >= max(ps)
            if len(set(ps)) > 1:
                rhos.append(spearmanr([-x["rank"] for x in v], ps).statistic)
        out["ranking"][m] = {"n_runs": nruns, "top_is_max_plddt": top_is_max,
                             "frac_top_is_max": round(top_is_max / nruns, 3),
                             "median_rho_rank_plddt": round(float(np.median(rhos)), 2)}
        # 3. leave one cluster out on top-ranked samples
        by = {}
        for s in sites:
            by.setdefault(cl[s["case"]], []).append({"plddt": s[m]["plddt"], "mis": s[m]["mis"]})
        loco = [fa([x for k, v in by.items() if k != drop for x in v]) for drop in by]
        loco = [a for a in loco if a is not None]
        out["loco"][m] = {"min": round(min(loco), 3), "max": round(max(loco), 3),
                          "n_clusters_with_mis": sum(any(x["mis"] for x in v) for v in by.values()),
                          "n_clusters": len(by)}
    (P / "d6_numbers.json").write_text(json.dumps(out, indent=1))
    print(json.dumps(out, indent=1))


if __name__ == "__main__":
    main()
```
