## Supporting Information: analysis archive (inputs, per-site results, scripts, top-ranked structures) for "Distorted Phosphate Groups in Boltz-2 Predictions: A Benchmark of Four Co-Folding Models on Kinase-Rich Phosphoprotein Crystal Structures": v2_d7.py

```
#!/usr/bin/env python3
"""Addendum A15 (day round D7, 2026-11-18, after the multi-AI JCIM review of 13:13; not in the analysis plan).

No model is rerun; everything is read from saved files.
1. Cause of the 9UJ2_B exclusion. The first-version input builder (scripts/make_inputs.py) wrote each crystal
   residue as gemmi's one-letter code. For the modified cysteine OCY that code is a blank, so the sequence string in
   data/inputs/9UJ2_B.yaml contains a space. Readers that split on whitespace (scripts/chai_inputs.py) then read only
   the residues before the space, which put the modified Thr outside the sequence. This script records where the
   blank is, the length read before it, the modified position, the residue that caused it, and whether the excluded
   chain's entity has the same parent sequence as 9UJ2_A (which is in the set).
2. Whether any other first-version input has a blank or non-letter character in its sequence, and whether any v2
   input (data/v2/inputs) does. v2_inputs.py raises on residues with no parent letter, so the expected v2 count is 0.
Writes paper/v2/d7_numbers.json.
"""
import json, re
from pathlib import Path
import gemmi

ROOT = Path(__file__).resolve().parents[1]
P = ROOT / "paper/v2"


def yaml_seq(path):
    txt = path.read_text()
    return txt.split("sequence: ")[1].split("\n")[0]


def main():
    out = {"note": "day round D7 (A15), read from saved files; no model rerun"}
    # 1. 9UJ2_B
    cases = {c["name"]: c for c in json.loads((ROOT / "data/cases.json").read_text())}
    seq = yaml_seq(ROOT / "data/inputs/9UJ2_B.yaml")
    blank = seq.index(" ") + 1
    doc = gemmi.cif.read(str(ROOT / "data/cif/9UJ2.cif")).sole_block()
    ent = {}
    for e, mon in zip(doc.find_values("_entity_poly_seq.entity_id"), doc.find_values("_entity_poly_seq.mon_id")):
        ent.setdefault(e, []).append(mon)
    blanks = sorted({m for s in ent.values() for m in s
                     if (gemmi.find_tabulated_residue(m).one_letter_code or " ").strip() == ""})
    parent = lambda m: gemmi.find_tabulated_residue(m).one_letter_code.upper() if m not in ("OCY", "CME") else "C"
    par = {e: "".join(parent(m) for m in s) for e, s in ent.items()}
    out["uj2b"] = {"input_len_written": len(seq), "blank_position": blank, "len_read_before_blank": blank - 1,
                   "mod_position": cases["9UJ2_B"]["mods"][0]["position"], "mod_ccd": cases["9UJ2_B"]["mods"][0]["ccd"],
                   "blank_residue": blanks, "entities": len(ent),
                   "entity_modified_cys": {e: [m for m in s if m in ("OCY", "CME")] for e, s in ent.items()},
                   "same_parent_sequence": len(set(par.values())) == 1}
    # 2. other inputs
    bad_v1 = sorted(p.stem for p in (ROOT / "data/inputs").glob("*.yaml") if not re.fullmatch(r"[A-Z]+", yaml_seq(p)))
    v2b = ROOT / "data/v2/inputs/boltz"
    bad_v2 = sorted(p.stem for p in v2b.glob("*.yaml") if not re.fullmatch(r"[A-Z]+", yaml_seq(p)))
    out["inputs_check"] = {"v1_n": len(list((ROOT / "data/inputs").glob("*.yaml"))), "v1_bad": bad_v1,
                           "v2_n": len(list(v2b.glob("*.yaml"))), "v2_bad": bad_v2}
    (P / "d7_numbers.json").write_text(json.dumps(out, indent=1) + "\n")
    print(json.dumps(out, indent=1))


if __name__ == "__main__":
    main()
```
