## Supporting Information: analysis archive (inputs, per-site results, scripts, top-ranked structures) for "Distorted Phosphate Groups in Boltz-2 Predictions: A Benchmark of Four Co-Folding Models on Kinase-Rich Phosphoprotein Crystal Structures": v2_extras.py

```
#!/usr/bin/env python3
"""Day-round D1 exploratory additions (not in the analysis plan; logged in RERUN_PLAN.md Deviations).

Reads paper/v2/paired_sites.json and paper/v2/robust_numbers.json (per_site quality and environment) and writes
paper/v2/extras_numbers.json and paper/v2/fig/roc_clusters.png:
  - number of cluster-bootstrap resamples in which the AUROC was undefined (no misplaced or no well-placed site),
    replaying the same resampling as scripts/v2_robust.py (seed 0, 10,000 resamples, sorted cluster keys);
  - the joint high-quality subset: occupancy 1, no alternative conformation, relative B-factor <= 2 and no partner
    contact, with misplaced counts and AUROC per model;
  - per-cluster mean phosphate pLDDT and misplacement rate (Figure 3B) and ROC curves (Figure 3A).
"""
import json
import random
from pathlib import Path

import matplotlib
matplotlib.use("Agg")
import matplotlib.pyplot as plt

ROOT = Path(__file__).resolve().parent.parent
P = ROOT / "paper/v2"
MODELS = ["boltz", "chai", "protenix", "openfold_3"]
LABEL = {"boltz": "Boltz-2", "chai": "Chai-1", "protenix": "Protenix-v1", "openfold_3": "OpenFold3"}
NBOOT, SEED = 10000, 0


def auroc(scores, labels):
    pos = [s for s, l in zip(scores, labels) if l]; neg = [s for s, l in zip(scores, labels) if not l]
    if not pos or not neg:
        return None
    return sum((p > n) + 0.5 * (p == n) for p in pos for n in neg) / (len(pos) * len(neg))


def roc(scores, labels):
    pts = sorted(zip(scores, labels), key=lambda x: -x[0])
    npos = sum(labels); nneg = len(labels) - npos
    fpr, tpr, tp, fp, i = [0.0], [0.0], 0, 0, 0
    while i < len(pts):
        j = i
        while j < len(pts) and pts[j][0] == pts[i][0]:
            tp += pts[j][1]; fp += 1 - pts[j][1]; j += 1
        fpr.append(fp / nneg); tpr.append(tp / npos); i = j
    return fpr, tpr


def main():
    sites = json.loads((P / "paired_sites.json").read_text())
    RN = json.loads((P / "robust_numbers.json").read_text())
    rs = {(x["case"], x["seqid"]): x for x in RN["per_site"]}
    for s in sites:
        r = rs[(s["case"], s["seqid"])]
        s["cluster"], s["q"], s["partner"] = r["cluster"], r["quality"], r["partner"]
    by_cl = {}
    for s in sites:
        by_cl.setdefault(s["cluster"], []).append(s)
    keys = sorted(by_cl)
    out = {"note": "day round D1 exploratory additions; not in the analysis plan", "models": {}}
    # degenerate resamples: same draws as v2_robust.cluster_boot (one Random(0) per call, sorted keys)
    for m in MODELS:
        rng = random.Random(SEED); nd = 0
        for _ in range(NBOOT):
            xs = [x for k in (rng.choice(keys) for _ in keys) for x in by_cl[k]]
            if auroc([-x[m]["plddt"] for x in xs], [x[m]["mis"] for x in xs]) is None:
                nd += 1
        out["models"][m] = {"n_boot_auroc_undefined": nd}
    out["n_boot"] = NBOOT
    # joint high-quality subset
    hq = [s for s in sites if s["q"]["min_occ"] >= 1 and not s["q"]["altloc"] and not s["q"]["high_b"] and not s["partner"]]
    out["hq_sites"] = len(hq); out["hq_chains"] = len({s["case"] for s in hq}); out["hq_clusters"] = len({s["cluster"] for s in hq})
    for m in MODELS:
        a = auroc([-x[m]["plddt"] for x in hq], [x[m]["mis"] for x in hq])
        out["models"][m].update({"hq_mis": sum(x[m]["mis"] for x in hq), "hq_auroc": None if a is None else round(a, 3)})
    # per-cluster summary
    out["clusters"] = {}
    for k in keys:
        xs = by_cl[k]
        out["clusters"][k] = {"n_sites": len(xs), "n_chains": len({x["case"] for x in xs}),
                              **{m: {"mean_plddt": round(sum(x[m]["plddt"] for x in xs) / len(xs), 1),
                                     "rate": round(sum(x[m]["mis"] for x in xs) / len(xs), 3)} for m in MODELS}}
    (P / "extras_numbers.json").write_text(json.dumps(out, indent=1))
    # Figure 3
    col = {"boltz": "#1b9e77", "chai": "#d95f02", "protenix": "#7570b3", "openfold_3": "#e7298a"}
    fig, ax = plt.subplots(1, 2, figsize=(10, 4.4))
    for m in MODELS:
        f, t = roc([-x[m]["plddt"] for x in sites], [int(x[m]["mis"]) for x in sites])
        ax[0].step(f, t, where="post", color=col[m], label=f"{LABEL[m]} ({RN['models'][m]['auroc']:.2f})")
    ax[0].plot([0, 1], [0, 1], ls=":", color="grey")
    ax[0].set_xlabel("false positive rate"); ax[0].set_ylabel("true positive rate")
    ax[0].set_title("A  ROC, low phosphate pLDDT for misplacement", loc="left", fontsize=10)
    ax[0].legend(fontsize=8, loc="lower right", title="model (AUROC)", title_fontsize=8)
    for i, m in enumerate(MODELS):
        xs = [out["clusters"][k][m]["mean_plddt"] for k in keys]
        ys = [out["clusters"][k][m]["rate"] for k in keys]
        sz = [12 + 4 * out["clusters"][k]["n_sites"] for k in keys]
        ax[1].scatter(xs, ys, s=sz, color=col[m], alpha=0.55, edgecolor="k", linewidth=0.4, label=LABEL[m])
    ax[1].set_xlabel("cluster mean phosphate pLDDT"); ax[1].set_ylabel("fraction of cluster sites misplaced (> 2 Å)")
    ax[1].set_title("B  Sequence clusters", loc="left", fontsize=10)
    ax[1].legend(fontsize=8)
    fig.tight_layout()
    fig.savefig(P / "fig/roc_clusters.png", dpi=200)
    print(json.dumps({k: v for k, v in out.items() if k != "clusters"}, indent=1))


if __name__ == "__main__":
    main()
```
