## Supporting Information: analysis archive (inputs, per-site results, scripts, top-ranked structures) for "Distorted Phosphate Groups in Boltz-2 Predictions: A Benchmark of Four Co-Folding Models on Kinase-Rich Phosphoprotein Crystal Structures": v2_homology.py

```
#!/usr/bin/env python3
"""Plan stage G: homology of the v2 (full-sequence) cases to the training data, at both cutoffs.

  2023-06-01  Boltz-2                     ids: data/homology/pre_cutoff_ids.txt (v1.4)
  2021-09-30  Chai-1, Protenix, OpenFold3 ids: RCSB search, initial_release_date <= 2021-09-30 (cached)

Same metric as v1.4 homology.py: best mmseqs hit, score = identity x min(1, qcov / 0.5).
Writes data/v2/homology.json {case: {cutoff: {max_id, cov, hit, score}}}.
"""
import gzip, json, subprocess, tempfile, urllib.request
from pathlib import Path

ROOT = Path(__file__).resolve().parent.parent
H, V2 = ROOT / "data/homology", ROOT / "data/v2"


def ids_2021():
    f = H / "pre_2021-09-30_ids.txt"
    if not f.exists():
        q = {"query": {"type": "terminal", "service": "text", "parameters": {
            "attribute": "rcsb_accession_info.initial_release_date", "operator": "less_or_equal", "value": "2021-09-30"}},
             "return_type": "entry", "request_options": {"return_all_hits": True, "results_content_type": ["experimental"]}}
        req = urllib.request.Request("https://search.rcsb.org/rcsbsearch/v2/query", json.dumps(q).encode(), {"Content-Type": "application/json"})
        d = json.load(urllib.request.urlopen(req, timeout=300))
        f.write_text("\n".join(sorted(x["identifier"].lower() for x in d["result_set"])) + "\n")
    return set(f.read_text().split())


def db(name, ids):
    p = H / f"{name}.fasta"
    if not p.exists():
        with gzip.open(H / "pdb_seqres.txt.gz", "rt") as f, open(p, "w") as out:
            head = None
            for line in f:
                if line.startswith(">"):
                    head = line
                elif head[1:5] in ids and "mol:protein" in head and len(line.strip()) >= 30:
                    out.write(head.split()[0] + "\n" + line)
    return p


def search(q, target):
    with tempfile.TemporaryDirectory() as tmp:
        out = Path(tmp) / "hits.m8"
        subprocess.run(["mmseqs", "easy-search", str(q), str(target), str(out), tmp + "/t", "--threads", "8", "-s", "7.5",
                        "--max-seqs", "500", "--format-output", "query,target,fident,qcov,evalue"], check=True, capture_output=True)
        best = {}
        for line in out.read_text().splitlines():
            qn, t, fid, cov, _ = line.split("\t")
            fid, cov = float(fid), float(cov)
            s = fid * min(1.0, cov / 0.5)
            if qn not in best or s > best[qn]["score"]:
                best[qn] = {"max_id": fid, "cov": cov, "hit": t, "score": round(s, 3)}
        return best


def main():
    cases = json.loads((V2 / "cases.json").read_text())
    q = V2 / "query.fasta"
    q.write_text("".join(f">{c['name']}\n" + (V2 / "inputs/boltz" / f"{c['name']}.yaml").read_text().split("sequence: ")[1].split()[0] + "\n" for c in cases))
    dbs = {"2023-06-01": db("pre_cutoff", set((H / "pre_cutoff_ids.txt").read_text().split())),
           "2021-09-30": db("pre_2021-09-30", ids_2021())}
    res = {c["name"]: {} for c in cases}
    for cut, p in dbs.items():
        best = search(q, p)
        bins = {"<=30%": 0, "30-90%": 0, ">90%": 0}
        for c in cases:
            v = best.get(c["name"], {"max_id": 0.0, "cov": 0.0, "hit": None, "score": 0.0})
            res[c["name"]][cut] = v
            bins["<=30%" if v["score"] <= 0.3 else "30-90%" if v["score"] <= 0.9 else ">90%"] += 1
        print(cut, "cases by score:", bins)
    (V2 / "homology.json").write_text(json.dumps(res, indent=1))


if __name__ == "__main__":
    main()
```
