## Supporting Information: analysis archive (inputs, per-site results, scripts, top-ranked structures) for "Distorted Phosphate Groups in Boltz-2 Predictions: A Benchmark of Four Co-Folding Models on Kinase-Rich Phosphoprotein Crystal Structures": v2_homology_chai.py

```
#!/usr/bin/env python3
"""Exploratory (overnight round 2, 2026-11-18): training-period homology at Chai-1's own cutoff, 12 January 2021.

Same search and score as v2_homology.py (MMseqs2 easy-search -s 7.5 --max-seqs 500; score = identity x
min(1, qcov / 0.5)) against PDB protein chains of entries with initial release date <= 2021-01-12 (RCSB search,
cached in data/homology/pre_2021-01-12_ids.txt). The phosphorylated-homologue labels are not recomputed.
Writes paper/v2/homology_chai_numbers.json.
"""
import json, urllib.request
from pathlib import Path
import sys

ROOT = Path(__file__).resolve().parent.parent
H, V2, P = ROOT / "data/homology", ROOT / "data/v2", ROOT / "paper/v2"
sys.path.insert(0, str(ROOT / "scripts"))
import v2_homology  # noqa: E402

CUT = "2021-01-12"


def ids():
    f = H / f"pre_{CUT}_ids.txt"
    if not f.exists():
        q = {"query": {"type": "terminal", "service": "text", "parameters": {
            "attribute": "rcsb_accession_info.initial_release_date", "operator": "less_or_equal", "value": CUT}},
             "return_type": "entry", "request_options": {"return_all_hits": True, "results_content_type": ["experimental"]}}
        req = urllib.request.Request("https://search.rcsb.org/rcsbsearch/v2/query", json.dumps(q).encode(),
                                     {"Content-Type": "application/json"})
        d = json.load(urllib.request.urlopen(req, timeout=300))
        f.write_text("\n".join(sorted(x["identifier"].lower() for x in d["result_set"])) + "\n")
    return set(f.read_text().split())


def main():
    cases = json.loads((V2 / "cases.json").read_text())
    sites = json.loads((P / "paired_sites.json").read_text())
    best = v2_homology.search(V2 / "query.fasta", v2_homology.db(f"pre_{CUT}", ids()))
    score = {c["name"]: best.get(c["name"], {"score": 0.0})["score"] for c in cases}
    b = lambda x: "le30" if x <= 0.3 else "30to90" if x <= 0.9 else "gt90"
    out = {"cutoff": CUT, "n_ids": len(ids()), "chains": {k: 0 for k in ("le30", "30to90", "gt90")},
           "sites": {k: 0 for k in ("le30", "30to90", "gt90")}, "chai_misplaced": {k: 0 for k in ("le30", "30to90", "gt90")},
           "n_changed_bin_vs_2021_09_30": 0, "per_chain": score}
    hom = json.loads((V2 / "homology.json").read_text())
    for c in cases:
        out["chains"][b(score[c["name"]])] += 1
        out["n_changed_bin_vs_2021_09_30"] += b(score[c["name"]]) != b(hom[c["name"]]["2021-09-30"]["score"])
    for s in sites:
        out["sites"][b(score[s["case"]])] += 1
        out["chai_misplaced"][b(score[s["case"]])] += s["chai"]["mis"]
    (P / "homology_chai_numbers.json").write_text(json.dumps(out, indent=1))
    print(json.dumps({k: v for k, v in out.items() if k != "per_chain"}, indent=1))


if __name__ == "__main__":
    main()
```
