## Supporting Information: analysis archive (inputs, per-site results, scripts, top-ranked structures) for "Distorted Phosphate Groups in Boltz-2 Predictions: A Benchmark of Four Co-Folding Models on Kinase-Rich Phosphoprotein Crystal Structures": v2_inputs.py

```
#!/usr/bin/env python3
"""v2 inputs: the full deposited entity sequence (entity_poly_seq) for every case, for all 4 models.

v1.4 gave the models only the crystal's modelled residues, with gaps fused. v2 gives the whole entity
sequence. A site's position is its label_seq_id (1-based index in the entity sequence), so the
prediction index of crystal residue r is r.label_seq - 1. score.py --map label uses the same rule.

Writes data/v2/cases.json and data/v2/inputs/{boltz,protenix,chai,openfold_3}/<case>.<ext>.
The case set is v1.4's 110 chains (9UJ2_B stays out). Only the scored sites are given as
modifications, as in v1.4; any other phospho residue in the entity is given as its parent amino acid.
"""
import json
from pathlib import Path
import gemmi

ROOT = Path(__file__).resolve().parent.parent
V2 = ROOT / "data/v2"
PARENT = {"SEP": "S", "TPO": "T", "PTR": "Y"}


def parent_letter(name):
    name = name.split(",")[0]  # microheterogeneity: first alternative, as gemmi does
    info = gemmi.find_tabulated_residue(name)
    if info is None or not info.is_amino_acid():
        raise ValueError(f"non-amino-acid residue {name} in entity sequence")
    letter = (info.one_letter_code or "x").upper()
    if letter in ("X", " ", ""):
        raise ValueError(f"no parent amino acid for {name}")
    return letter


def main():
    v1 = [c for c in json.loads((ROOT / "data/cases.json").read_text()) if c["name"] != "9UJ2_B"]
    sites = json.loads((ROOT / "data/sites.json").read_text())
    out = {m: V2 / "inputs" / m for m in ("boltz", "protenix", "chai", "openfold_3")}
    for d in out.values():
        d.mkdir(parents=True, exist_ok=True)
    cases, skipped = [], []
    for c in v1:
        n = c["name"]
        st = gemmi.read_structure(str(ROOT / "data/cif" / f"{c['pdb_id']}.cif")); st.setup_entities()
        poly = st[0][c["chain"]].get_polymer()
        ent = st.get_entity_of(poly)
        try:
            seq = "".join(parent_letter(r) for r in ent.full_sequence)
        except ValueError as ex:
            skipped.append((n, str(ex))); continue
        by_auth = {r.seqid.num: r for r in poly}
        mods = []
        for s in (x for x in sites if x["pdb_id"] == c["pdb_id"] and x["chain"] == c["chain"]):
            r = by_auth.get(s["seqid"])
            if r is None or r.label_seq is None or seq[r.label_seq - 1] != PARENT[s["comp"]]:
                skipped.append((n, f"site {s['seqid']} does not map onto the entity sequence")); mods = None; break
            mods.append({"position": r.label_seq, "ccd": s["comp"], "auth_seqid": s["seqid"]})
        if not mods:
            continue
        mods.sort(key=lambda m: m["position"])
        y = ["version: 1", "sequences:", "  - protein:", "      id: A", f"      sequence: {seq}", "      modifications:"]
        for m in mods:
            y += [f"        - position: {m['position']}", f"          ccd: {m['ccd']}"]
        y = "\n".join(y) + "\n"
        (out["boltz"] / f"{n}.yaml").write_text(y)
        (out["protenix"] / f"{n}.yaml").write_text(y)  # the protenix tool converts a Boltz YAML itself
        s = list(seq)
        for m in mods:
            s[m["position"] - 1] = f"({m['ccd']})"
        (out["chai"] / f"{n}.fasta").write_text(f">protein|name={n}\n{''.join(s)}\n")
        q = {"queries": {n: {"chains": [{"molecule_type": "protein", "chain_ids": ["A"], "sequence": seq,
                                          "non_canonical_residues": {str(m["position"]): m["ccd"] for m in mods}}]}}}
        (out["openfold_3"] / f"{n}.json").write_text(json.dumps(q))
        cases.append({"name": n, "pdb_id": c["pdb_id"], "chain": c["chain"], "len": len(seq),
                      "len_modelled": len(poly), "n_mods": len(mods), "mods": mods, "resolution": c["resolution"]})
    (V2 / "cases.json").write_text(json.dumps(cases, indent=1))
    print(f"v2 cases: {len(cases)} of {len(v1)}; sites: {sum(c['n_mods'] for c in cases)}")
    for s in skipped:
        print("skipped", *s)


if __name__ == "__main__":
    main()
```
