## Supporting Information: analysis archive (inputs, per-site results, scripts, top-ranked structures) for "Distorted Phosphate Groups in Boltz-2 Predictions: A Benchmark of Four Co-Folding Models on Kinase-Rich Phosphoprotein Crystal Structures": v2_make_share_pdf.py

```
#!/usr/bin/env python3
"""Render paper/v2/MANUSCRIPT.md (+ SUPPLEMENTARY.md) to a PDF for internal sharing.

Markdown -> standalone HTML (figures embedded as data URIs) -> PDF with headless Chrome.
Usage: v2_make_share_pdf.py <out.pdf> [main|si|both]
"""
import base64, re, subprocess, sys, tempfile
from pathlib import Path
import markdown

ROOT = Path(__file__).resolve().parent.parent
P = ROOT / "paper/v2"
sys.path.insert(0, str(ROOT / "scripts"))
from make_pdf import CSS, unwrap  # noqa: E402

CSS2 = CSS + """
table { font-size: 8.5pt; } th, td { padding: 2pt 5pt; }
.pagebreak { page-break-before: always; }
"""


def embed(html):
    def sub(m):
        f = P / m.group(1)
        return f'src="data:image/png;base64,{base64.b64encode(f.read_bytes()).decode()}"' if f.exists() else m.group(0)
    return re.sub(r'src="([^"]+\.png)"', sub, html)


def main():
    out = Path(sys.argv[1])
    md_main = unwrap((P / "MANUSCRIPT.md").read_text())
    md_si = unwrap((P / "SUPPLEMENTARY.md").read_text())
    conv = lambda t: markdown.markdown(t, extensions=["tables", "sane_lists"])
    part = sys.argv[2] if len(sys.argv) > 2 else "both"  # main | si | both
    body = {"main": embed(conv(md_main)),
            "si": "<h1>Supporting Information</h1>" + embed(conv(md_si)),
            "both": embed(conv(md_main)) + "<div class='pagebreak'></div><h1>Supporting Information</h1>" + embed(conv(md_si))}[part]
    html = f"<html><head><meta charset='utf-8'><style>{CSS2}</style></head><body>" + body + "</body></html>"
    out.parent.mkdir(parents=True, exist_ok=True)
    with tempfile.TemporaryDirectory() as t:
        h = Path(t) / "paper.html"
        h.write_text(html)
        subprocess.run(["google-chrome", "--headless=new", "--no-sandbox", "--disable-gpu", "--no-pdf-header-footer",
                        f"--print-to-pdf={out}", h.as_uri()], check=True, capture_output=True, timeout=180)
    print(out, out.stat().st_size)


if __name__ == "__main__":
    main()
```
