## Supporting Information: analysis archive (inputs, per-site results, scripts, top-ranked structures) for "Distorted Phosphate Groups in Boltz-2 Predictions: A Benchmark of Four Co-Folding Models on Kinase-Rich Phosphoprotein Crystal Structures": v2_patch_tools.py

```
#!/usr/bin/env python3
"""Plan stage B: add the v2 placement controls to the 4 tool main.nf files (tool/v2/<tool>.main.nf).

Adds, with defaults that change nothing for other callers:
  params.node_hosts   comma-separated kubernetes.io/hostname values -> required pod node affinity
  params.require_gpu  substring the nvidia-smi GPU name must contain, else exit 75 before any compute
  errorStrategy       retry only exit 75 (wrong card), up to 3 times; everything else terminates
  gpu.txt / versions.txt  card name+UUID+compute cap, host, attempt, tool commit, container, package versions
Writes tool/v2/<tool>.v2.nf; the originals stay for diffing.
"""
from pathlib import Path

D = Path(__file__).resolve().parent.parent / "tool/v2"

PARAMS = """// v2 placement controls (default off). node_hosts: comma-separated kubernetes.io/hostname values the
// task must run on (required node affinity). require_gpu: text the nvidia-smi GPU name must contain;
// any other card exits 75 before compute and the task is rescheduled.
params.node_hosts = ''
params.require_gpu = ''
"""
DIRECTIVES = """    pod( params.node_hosts ? [affinity: [nodeAffinity: [requiredDuringSchedulingIgnoredDuringExecution: [nodeSelectorTerms: [[matchExpressions: [[key: 'kubernetes.io/hostname', operator: 'In', values: params.node_hosts.tokenize(',')*.trim()]]]]]]]] : [annotation: 'omic.ai/node-pin', value: 'none'] )
    errorStrategy { task.exitStatus == 75 && task.attempt <= 3 ? 'retry' : 'terminate' }
    maxRetries 3
"""
GUARD = """    # Record the card, host, tool commit and image (results can differ by GPU architecture), and refuse
    # any card other than params.require_gpu before compute (exit 75 = rescheduled by errorStrategy).
    nvidia-smi --query-gpu=name,uuid,compute_cap,memory.total --format=csv,noheader | head -1 | tee gpu.txt
    echo "host=\\$(hostname) attempt=${task.attempt} commit=${workflow.commitId ?: 'NA'} revision=${workflow.revision ?: 'NA'} container=${task.container}" | tee -a gpu.txt
    if [ -n "${params.require_gpu}" ] && ! head -1 gpu.txt | grep -qF "${params.require_gpu}"; then echo "GPU is not ${params.require_gpu}; rescheduling" >&2; exit 75; fi
    { pip list 2>/dev/null || python -m pip list 2>/dev/null; } | grep -iE 'torch|chai|boltz|protenix|openfold|numpy|gemmi' > versions.txt || true
"""
OUT = """    path "gpu.txt", emit: gpu
    path "versions.txt", emit: versions
"""


def sub(s, old, new, count=1):
    assert s.count(old) >= 1, f"anchor not found: {old[:60]!r}"
    return s.replace(old, new, count)


def common(s, guard_anchor):
    s = sub(s, "params.outdir = null\n", "params.outdir = null\n" + PARAMS)
    s = sub(s, "    accelerator 1\n", "    accelerator 1\n" + DIRECTIVES)
    s = sub(s, guard_anchor, guard_anchor + GUARD)
    return s


def boltz(s):
    s = sub(s, "    errorStrategy { task.exitStatus in [1, 75, 137] && task.attempt <= 3 ? 'retry' : 'terminate' }\n    maxRetries 3\n", "")
    s = sub(s, """    nvidia-smi --query-gpu=name,memory.total,compute_cap --format=csv,noheader | tee gpu.txt
    cap=\\$(nvidia-smi --query-gpu=compute_cap --format=csv,noheader | head -1 | tr -d ' ')
    if [ "\\$cap" = "12.0" ]; then echo "GPU compute capability 12.0 not supported by this image; rescheduling" >&2; exit 75; fi
    echo "attempt ${task.attempt} on \\$(hostname)" >> gpu.txt
""", "")
    s = common(s, "    set -euo pipefail\n")
    s = sub(s, "    # Record the GPU (bf16 results can differ by architecture) and refuse cards the image cannot run on.\n", "")
    s = sub(s, "gemmi' > versions.txt || true\n", """gemmi' > versions.txt || true
    cap=\\$(head -1 gpu.txt | cut -d, -f3 | tr -d ' ')
    if [ "\\$cap" = "12.0" ]; then echo "GPU compute capability 12.0 not supported by this image; rescheduling" >&2; exit 75; fi
""")
    s = sub(s, '    path "gpu.txt", emit: gpu\n', OUT)
    return s


def chai(s):
    s = common(s, "    set -euo pipefail\n")
    s = sub(s, "    nvidia-smi -L || true\n", "")
    s = sub(s, '    path "run.log", emit: log\n', '    path "run.log", emit: log\n' + OUT)
    return s


def protenix(s):
    s = common(s, "    set -euo pipefail\n")
    s = sub(s, 'echo "GPU: \\$GPU_INFO" | tee gpu.txt', 'echo "GPU: \\$GPU_INFO" | tee -a gpu.txt')
    s = sub(s, '    path "run.log", emit: log\n', '    path "run.log", emit: log\n' + OUT)
    return s


def openfold(s):
    s = common(s, "    command -v run_openfold >/dev/null\n")
    s = sub(s, '    path "run.log", emit: log\n', '    path "run.log", emit: log\n' + OUT)
    return s


for name, fn in (("boltz2_yaml", boltz), ("chai_lab_fasta", chai), ("protenix", protenix), ("openfold_3", openfold)):
    src = (D / f"{name}.main.nf").read_text()
    out = fn(src)
    (D / f"{name}.v2.nf").write_text(out)
    print(name, len(src), "->", len(out))
```
