## Supporting Information: analysis archive (inputs, per-site results, scripts, top-ranked structures) for "Distorted Phosphate Groups in Boltz-2 Predictions: A Benchmark of Four Co-Folding Models on Kinase-Rich Phosphoprotein Crystal Structures": v2_phospho_homology_test.py

```
#!/usr/bin/env python3
"""Post-review A3 analysis: phosphosite placement vs prior phosphorylation evidence.

For each model, label a paired site as prior-phosphorylated when any >=90%-identity,
>=50%-coverage PDB homologue available by that model's cutoff has SEP/TPO/PTR at the aligned
residue. A negative label means no qualifying phosphorylated homologue was identified, not
that the site is known to be unphosphorylated in all training data. Labels come from
scripts/v2_seen_full.py, which searches all qualifying phospho-containing PDB hits rather
than only the eight top hits used by the original exploratory flag.

Reports descriptive site rates and a cluster bootstrap CI for the pooled risk difference
(no identified phospho homologue minus identified phospho homologue), plus an exact two-sided
sign-flip test of within-sequence-cluster rate differences among clusters containing both
labels. Post hoc, exploratory; no multiplicity correction. Writes paper/v2/homology_phospho_numbers.json.
"""
import itertools, json, random
from pathlib import Path
import numpy as np

ROOT = Path(__file__).resolve().parent.parent
MODELS = ["boltz", "chai", "protenix", "openfold_3"]
CUT = {"boltz": "2023-06-01", "chai": "2021-01-12", "protenix": "2021-09-30", "openfold_3": "2021-09-30"}
B = 10_000


def exact_signflip(values):
    vals = np.asarray(values, dtype=float)
    if not len(vals):
        return None
    obs = abs(float(vals.mean()))
    stats = [abs(float(np.mean(vals * np.asarray(signs)))) for signs in itertools.product((1.0, -1.0), repeat=len(vals))]
    return sum(x >= obs - 1e-12 for x in stats) / len(stats)


def main():
    sites = json.loads((ROOT / "paper/v2/paired_sites.json").read_text())
    seen = json.loads((ROOT / "data/v2/seen_full.json").read_text())
    clusters = json.loads((ROOT / "data/v2/clusters_30.json").read_text())
    out = {"n_sites": len(sites), "n_clusters": len(set(clusters.values())), "source": "data/v2/seen_full.json", "models": {}}
    for m in MODELS:
        cut = CUT[m]
        rows = []
        for s in sites:
            label = seen[cut][s["case"]][str(s["seqid"])]["seen_phospho"]
            rows.append({"cluster": clusters[s["case"]], "seen": bool(label), "mis": bool(s[m]["mis"])})
        groups = {}
        for name, flag in (("phospho_homologue_found", True), ("none_identified", False)):
            xs = [x for x in rows if x["seen"] is flag]
            groups[name] = {"n_sites": len(xs), "n_misplaced": sum(x["mis"] for x in xs),
                            "rate": round(sum(x["mis"] for x in xs) / len(xs), 4) if xs else None}
        rd = groups["none_identified"]["rate"] - groups["phospho_homologue_found"]["rate"]
        # Pooled risk difference with whole sequence clusters resampled as units.
        by_cluster = {}
        for x in rows:
            by_cluster.setdefault(x["cluster"], []).append(x)
        rng = random.Random(0); keys = list(by_cluster); boots = []
        for _ in range(B):
            pick = [x for k in (rng.choice(keys) for _ in keys) for x in by_cluster[k]]
            yes = [x for x in pick if x["seen"]]; no = [x for x in pick if not x["seen"]]
            if yes and no:
                boots.append(sum(x["mis"] for x in no) / len(no) - sum(x["mis"] for x in yes) / len(yes))
        diffs = []
        for k, xs in by_cluster.items():
            yes = [x for x in xs if x["seen"]]; no = [x for x in xs if not x["seen"]]
            if yes and no:
                diffs.append(sum(x["mis"] for x in no) / len(no) - sum(x["mis"] for x in yes) / len(yes))
        out["models"][m] = {"cutoff": cut, "groups": groups,
            "risk_difference_none_minus_found": round(rd, 4),
            "risk_difference_cluster_boot_ci": [round(float(np.percentile(boots, 2.5)), 4), round(float(np.percentile(boots, 97.5)), 4)] if boots else None,
            "n_mixed_clusters": len(diffs), "cluster_rate_differences": [round(x, 4) for x in diffs],
            "mean_cluster_rate_difference": round(float(np.mean(diffs)), 4) if diffs else None,
            "exact_cluster_signflip_p": round(exact_signflip(diffs), 4) if diffs else None,
            "positive_cluster_differences": sum(x > 0 for x in diffs), "negative_cluster_differences": sum(x < 0 for x in diffs)}
    p = ROOT / "paper/v2/homology_phospho_numbers.json"
    p.write_text(json.dumps(out, indent=1))
    print(json.dumps(out, indent=1))


if __name__ == "__main__":
    main()
```
