## Supporting Information: analysis archive (inputs, per-site results, scripts, top-ranked structures) for "Distorted Phosphate Groups in Boltz-2 Predictions: A Benchmark of Four Co-Folding Models on Kinase-Rich Phosphoprotein Crystal Structures": v2_retry_held.py

```
#!/usr/bin/env python3
"""Send the held retries (failures.json status awaiting_retry_after_auth_fix) one by one, never above cap 4
in flight, then record each retry. Written 2026-11-17 after the Gitea 500/auth outage (~16:09-16:18Z)."""
import json, subprocess, sys, time, fcntl
from pathlib import Path

ROOT = Path(__file__).resolve().parent.parent
V2 = ROOT / "data/v2"
sys.path.insert(0, str(ROOT / "scripts"))
import v2_batch  # noqa: E402

CAP = 4
PY = str(ROOT / ".venv/bin/python")


def pending():
    f = json.loads((V2 / "failures.json").read_text())
    return [(m, c) for m, v in f.items() for c, d in v.items() if d.get("status") == "awaiting_retry_after_auth_fix"]


def flight():
    with open(V2 / ".batch.lock", "w") as lk:
        fcntl.flock(lk, fcntl.LOCK_EX)
        return v2_batch.in_flight(v2_batch.load())


for m, c in pending():
    while flight() >= CAP:
        time.sleep(60)
    out = subprocess.run([PY, str(ROOT / "scripts/v2_batch.py"), "retry", m, c], capture_output=True, text=True)
    print(time.strftime("%H:%M:%S"), m, c, out.stdout.strip(), out.stderr.strip()[-300:], flush=True)
    f = json.loads((V2 / "failures.json").read_text())
    d = f[m][c]
    if out.returncode == 0 and "retry" in out.stdout:
        d["status"] = "retried"
        d.setdefault("run_ids", []).append(out.stdout.split()[-1])
        d["short"] = "a Gitea outage that blocked the workflow download"
    (V2 / "failures.json").write_text(json.dumps(f, indent=1))
    time.sleep(20)

print(time.strftime("%H:%M:%S"), "held retries sent; starting topup", flush=True)
subprocess.run(["systemd-run", "--user", "--collect", "--unit=ptm-v2-topup", "--property=KillMode=process",
                str(ROOT / "scripts/v2_topup_loop.sh")])
```
