## Supporting Information: analysis archive (inputs, per-site results, scripts, top-ranked structures) for "Distorted Phosphate Groups in Boltz-2 Predictions: A Benchmark of Four Co-Folding Models on Kinase-Rich Phosphoprotein Crystal Structures": v2_robust.py

```
#!/usr/bin/env python3
"""Post-review analyses (added after the multi-AI JCIM review of 2026-11-18, not in the analysis plan).

Writes paper/v2/robust_numbers.json. Reads paper/v2/paired_sites.json, data/v2/clusters_30.json,
data/v2/<model>/results.json, the crystal files in data/cif and the saved top-ranked predictions in out/v2.
No model is rerun.

1. Cluster-level inference: the 13 sequence clusters (30% identity) are the resampling unit for the
   misplacement rate, the AUROC of phosphate pLDDT, the median placement error and the median strict contact
   recovery (10,000 resamples, seed 0, percentile intervals). Equal-weight cluster mean rates are also given.
2. Zero-event bound: for sites with phosphate pLDDT >= 90 and none misplaced, the exact one-sided 95% upper bound
   1 - 0.05^(1/n) with n sites and, as the conservative version, with n = number of clusters among those sites.
3. Reference quality of the crystal phosphate: occupancy, alternative conformations and B-factor of P, O1P, O2P,
   O3P relative to the median Calpha B-factor of the chain. A site is flagged if any phosphate atom has occupancy
   below 1 or an alternative conformation; separately, a site has high relative B if the mean phosphate B is more
   than twice the chain median Calpha B. Misplacement is reported without each group of sites.
4. Crystal environment: N or O atoms within 3.5 A of a non-bridging phosphate oxygen (residue itself excluded),
   classified as same chain, other polymer chain, non-water ligand or ion, water, or symmetry mate. Metal ions within
   3.0 A of an oxygen count as ligand contacts. A site is partner-dependent if any contact comes from another chain,
   a ligand or ion, or a symmetry mate. Misplacement is reported for partner-dependent and other sites.
6. Table 8 with clusters as the resampling unit: AUROC of phosphate, Calpha, backbone, local-environment and chain
   pLDDT (data/v2/baseline.json, written by v2_baseline.py) and paired differences, cluster-bootstrap 95% CIs; AUROC
   on sites with local backbone error <= 1 A with its cluster CI.
7. Protein family of each cluster (entity description and UniProt accession from the crystal mmCIF) and per-cluster
   counts of misplaced sites, for Table S3. Exact ties in placement error for each Boltz-2 pair.
5. Strict contact recovery: only same-chain polymer contacts of the crystal; a contact is retained if the
   prediction has the same atom name in the residue with the same label_seq within 3.5 A of any non-bridging
   phosphate oxygen of the predicted site.
"""
import json, random, statistics
from pathlib import Path
import gemmi
import numpy as np

ROOT = Path(__file__).resolve().parents[1]
V2, P, CIF, OUT = ROOT / "data/v2", ROOT / "paper/v2", ROOT / "data/cif", ROOT / "out/v2"
MODELS = ["boltz", "chai", "protenix", "openfold_3"]
OXY = ("O1P", "O2P", "O3P")
PATOMS = ("P",) + OXY
METALS = {"MG", "MN", "ZN", "CA", "NA", "K", "FE", "CO", "NI", "CU", "CD"}
NBOOT, SEED, MIS = 10000, 0, 2.0
# protein kinases whose entity description lacks the word "kinase" (UniProt P22607 FGFR3, Q13177 PAK2)
KINASE_EXTRA = {"Fibroblast growth factor receptor 3", "PAK-2p34"}
is_kinase = lambda d: "kinase" in d.lower() or d in KINASE_EXTRA


def auroc(scores, labels):
    pos = [s for s, l in zip(scores, labels) if l]; neg = [s for s, l in zip(scores, labels) if not l]
    if not pos or not neg:
        return None
    return sum((p > n) + 0.5 * (p == n) for p in pos for n in neg) / (len(pos) * len(neg))


def pc(vals):
    vals = sorted(v for v in vals if v is not None)
    return [round(vals[int(0.025 * len(vals))], 3), round(vals[min(len(vals) - 1, int(0.975 * len(vals)))], 3)]


def cluster_boot(units, fn):
    rng = random.Random(SEED); keys = sorted(units); out = []
    for _ in range(NBOOT):
        out.append(fn([x for k in (rng.choice(keys) for _ in keys) for x in units[k]]))
    return pc(out)


def chain_boot(units, fn):
    return cluster_boot(units, fn)


def read_xtal(case):
    pdb, ch = case.split("_")
    st = gemmi.read_structure(str(CIF / f"{pdb}.cif")); st.setup_entities()
    return st, ch


def find(st, ch, seqid, comp):
    for c in st[0]:
        if c.name != ch:
            continue
        for r in c:
            if r.seqid.num == seqid and r.name == comp:
                return c, r
    return None, None


def quality(case, seqid, comp):
    st, ch = read_xtal(case)
    c, r = find(st, ch, seqid, comp)
    atoms = [a for a in r if a.name in PATOMS]
    occ = min(a.occ for a in atoms)
    alt = any(a.altloc != "\0" for a in atoms)
    ca_b = statistics.median(a.b_iso for rr in c for a in rr if a.name == "CA")
    b = float(np.mean([a.b_iso for a in atoms]))
    return {"min_occ": round(occ, 2), "altloc": alt, "b_phos": round(b, 1), "rel_b": round(b / ca_b, 2),
            "flag": bool(occ < 1 or alt), "high_b": bool(b / ca_b > 2.0)}


def environment(case, seqid, comp):
    st, ch = read_xtal(case); st.remove_alternative_conformations()
    c, r = find(st, ch, seqid, comp)
    ns = gemmi.NeighborSearch(st[0], st.cell, 5).populate()
    kinds, intra = set(), {}
    for an in OXY:
        a = r.find_atom(an, "*")
        if a is None:
            continue
        for m in ns.find_atoms(a.pos, "\0", radius=3.5):
            cra = m.to_cra(st[0])
            el = cra.atom.element.name.upper()
            same = cra.chain.name == ch and cra.residue.seqid == r.seqid
            if same:
                continue
            is_metal = cra.residue.name.upper() in METALS
            d = a.pos.dist(cra.atom.pos)
            if el not in ("N", "O") and not (is_metal and d <= 3.0):
                continue
            if m.image_idx != 0:
                kinds.add("symmetry"); continue
            if cra.residue.is_water():
                kinds.add("water"); continue
            ent = cra.residue.entity_type
            if ent != gemmi.EntityType.Polymer or is_metal:
                kinds.add("ligand"); continue
            if cra.chain.name != ch:
                kinds.add("other_chain"); continue
            kinds.add("same_chain")
            intra[(cra.residue.label_seq, cra.atom.name)] = round(d, 2)
    return sorted(kinds), intra


def top_file(m, case):
    rec = json.loads((V2 / m / "results.json").read_text())[case]
    s = rec["samples"][0]
    return OUT / m / case / Path(s["file"]).name


def strict_kept(m, case, seqid, comp, intra):
    if not intra:
        return None
    ps = gemmi.read_structure(str(top_file(m, case))); ps.setup_entities()
    poly = ps[0][0].get_polymer()
    st, ch = read_xtal(case)
    xc, xr = find(st, ch, seqid, comp)
    pres = poly[xr.label_seq - 1]
    assert pres.name == comp, (m, case, seqid, pres.name)
    pox = [a.pos for a in pres if a.name in OXY]
    kept = 0
    for (ls, an) in intra:
        if ls is None or not (1 <= ls <= len(poly)):
            continue
        pa = poly[ls - 1].find_atom(an, "*")
        if pa is not None and min(pa.pos.dist(o) for o in pox) <= 3.5:
            kept += 1
    return round(kept / len(intra), 3)


def rate(xs, m):
    return sum(x[m]["mis"] for x in xs) / len(xs) if xs else None


def main():
    sites = json.loads((P / "paired_sites.json").read_text())
    cl = json.loads((V2 / "clusters_30.json").read_text())
    out = {"note": "post-review analyses, added after the 2026-11-18 multi-AI review; not in the analysis plan",
           "n_sites": len(sites), "n_chains": len({s["case"] for s in sites}), "n_clusters": len(set(cl.values())),
           "bootstrap": {"resamples": NBOOT, "seed": SEED}, "models": {}, "quality": {}, "environment": {}}
    for s in sites:
        s["q"] = quality(s["case"], s["seqid"], s["comp"])
        s["env"], s["intra"] = environment(s["case"], s["seqid"], s["comp"])
        s["partner"] = any(k in ("other_chain", "ligand", "symmetry") for k in s["env"])
        for m in MODELS:
            s[m]["strict_kept"] = strict_kept(m, s["case"], s["seqid"], s["comp"], s["intra"])
    by_cl, by_ch = {}, {}
    for s in sites:
        by_cl.setdefault(cl[s["case"]], []).append(s); by_ch.setdefault(s["case"], []).append(s)
    sizes = sorted((len({x["case"] for x in v}), len(v)) for v in by_cl.values())
    out["cluster_sizes_chains_sites"] = sizes[::-1]
    for m in MODELS:
        f_rate = lambda xs: rate(xs, m)
        f_au = lambda xs: auroc([-x[m]["plddt"] for x in xs], [x[m]["mis"] for x in xs])
        f_med = lambda xs: statistics.median(x[m]["place_rmsd"] for x in xs)
        f_ck = lambda xs: (statistics.median(v) if (v := [x[m]["strict_kept"] for x in xs if x[m]["strict_kept"] is not None]) else None)
        hi = [s for s in sites if s[m]["plddt"] >= 90]
        hi_mis = sum(s[m]["mis"] for s in hi); hi_cl = len({cl[s["case"]] for s in hi})
        ck = [s[m]["strict_kept"] for s in sites if s[m]["strict_kept"] is not None]
        good = [s for s in sites if not s["q"]["flag"]]
        nopart = [s for s in sites if not s["partner"]]
        part = [s for s in sites if s["partner"]]
        mis = [s for s in sites if s[m]["mis"]]
        out["models"][m] = {
            "n_mis": sum(s[m]["mis"] for s in sites), "rate": round(rate(sites, m), 4),
            "rate_ci_cluster": cluster_boot(by_cl, f_rate), "rate_ci_chain": chain_boot(by_ch, f_rate),
            "rate_cluster_weighted": round(float(np.mean([rate(v, m) for v in by_cl.values()])), 4),
            "auroc": round(f_au(sites), 3), "auroc_ci_cluster": cluster_boot(by_cl, f_au), "auroc_ci_chain": chain_boot(by_ch, f_au),
            "median_rmsd": f_med(sites), "median_rmsd_ci_cluster": cluster_boot(by_cl, f_med),
            "strict_contacts_median": round(statistics.median(ck), 3), "strict_contacts_ci_cluster": cluster_boot(by_cl, f_ck),
            "n_sites_with_intra_contacts": len(ck),
            "hi90_sites": len(hi), "hi90_mis": hi_mis, "hi90_clusters": hi_cl,
            "hi90_upper_site": round(1 - 0.05 ** (1 / len(hi)), 4) if hi and not hi_mis else None,
            "hi90_upper_cluster": round(1 - 0.05 ** (1 / hi_cl), 4) if hi and not hi_mis else None,
            "quality_ok_sites": len(good), "quality_ok_mis": sum(s[m]["mis"] for s in good),
            "auroc_quality_ok": round(f_au(good), 3),
            "lowb_sites": len(lowb := [s for s in sites if not s["q"]["high_b"]]), "lowb_mis": sum(s[m]["mis"] for s in lowb),
            "auroc_lowb": round(f_au(lowb), 3),
            "nopartner_sites": len(nopart), "nopartner_mis": sum(s[m]["mis"] for s in nopart),
            "partner_sites": len(part), "partner_mis": sum(s[m]["mis"] for s in part),
            "mis_partner": sum(s["partner"] for s in mis), "mis_total": len(mis),
            "auroc_nopartner": round(f_au(nopart), 3),
        }
    out["quality"] = {"n_flagged": sum(s["q"]["flag"] for s in sites),
                      "n_occ_lt1": sum(s["q"]["min_occ"] < 1 for s in sites),
                      "n_altloc": sum(s["q"]["altloc"] for s in sites),
                      "n_high_b": sum(s["q"]["high_b"] for s in sites),
                      "median_rel_b": statistics.median(s["q"]["rel_b"] for s in sites),
                      "median_b": statistics.median(s["q"]["b_phos"] for s in sites)}
    kinds = ["same_chain", "other_chain", "ligand", "water", "symmetry"]
    out["environment"] = {"n_partner": sum(s["partner"] for s in sites),
                          **{f"n_{k}": sum(k in s["env"] for s in sites) for k in kinds},
                          "n_no_contacts": sum(not s["env"] for s in sites),
                          "n_no_intra": sum(not s["intra"] for s in sites)}
    out["per_site"] = [{"case": s["case"], "seqid": s["seqid"], "comp": s["comp"], "cluster": cl[s["case"]],
                        "quality": s["q"], "env": s["env"], "partner": s["partner"], "n_intra_contacts": len(s["intra"]),
                        **{m: {"mis": s[m]["mis"], "strict_kept": s[m]["strict_kept"]} for m in MODELS}} for s in sites]
    # 8. within-cluster (stratified) AUROC: only pairs of a misplaced and a well-placed site from the same cluster
    def strat_auroc(units_, m):
        num = den = 0.0
        for v in units_.values():
            pos = [-x[m]["plddt"] for x in v if x[m]["mis"]]; neg = [-x[m]["plddt"] for x in v if not x[m]["mis"]]
            num += sum((p > n) + 0.5 * (p == n) for p in pos for n in neg); den += len(pos) * len(neg)
        return num / den if den else None
    out["within_cluster"] = {}
    for m in MODELS:
        big = [by_cl[k] for k in sorted(by_cl, key=lambda k: -len(by_cl[k]))[:2]]
        rng = random.Random(SEED); keys = sorted(by_cl); bs = []
        for _ in range(NBOOT):
            pick = [rng.choice(keys) for _ in keys]
            bs.append(strat_auroc({i: by_cl[k] for i, k in enumerate(pick)}, m))
        out["within_cluster"][m] = {
            "stratified_auroc": round(strat_auroc(by_cl, m), 3), "stratified_auroc_ci_cluster": pc(bs),
            "n_clusters_informative": sum(1 for v in by_cl.values() if 0 < sum(x[m]["mis"] for x in v) < len(v)),
            "auroc_cluster1": round(auroc([-x[m]["plddt"] for x in big[0]], [x[m]["mis"] for x in big[0]]) or float("nan"), 3),
            "mis_cluster1": sum(x[m]["mis"] for x in big[0]),
            "auroc_cluster2": round(auroc([-x[m]["plddt"] for x in big[1]], [x[m]["mis"] for x in big[1]]) or float("nan"), 3),
            "mis_cluster2": sum(x[m]["mis"] for x in big[1]),
            "auroc_cluster_mean_plddt_between": None}
        # between-family component: misplacement rate of each cluster against its mean phosphate pLDDT
        cm = [(float(np.mean([x[m]["plddt"] for x in v])), rate(v, m)) for v in by_cl.values()]
        from scipy.stats import spearmanr
        rho = spearmanr([a for a, _ in cm], [b for _, b in cm])
        out["within_cluster"][m]["cluster_rho_plddt_rate"] = round(float(rho.statistic), 3)
        out["within_cluster"][m]["cluster_rho_p"] = round(float(rho.pvalue), 3)
        out["within_cluster"][m].pop("auroc_cluster_mean_plddt_between")
    # 9. selection by the model's own ranking: AUROC over all valid samples, and on the lowest-ranked valid sample only
    out["samples"] = {}
    key = {(s["case"], s["seqid"], s["comp"]) for s in sites}
    for m in MODELS:
        res_ = json.loads((V2 / m / "results.json").read_text())
        allu, lowu = {}, {}
        for case in sorted({s["case"] for s in sites}):
            smp = [x for x in res_[case]["samples"] if x.get("valid")]
            for x in smp:
                for st_ in x["sites"]:
                    if (case, st_["seqid"], st_["comp"]) in key:
                        allu.setdefault(cl[case], []).append({"plddt": st_["plddt"], "mis": st_["place_rmsd"] > MIS})
            low = max(smp, key=lambda x: x["rank"])
            for st_ in low["sites"]:
                if (case, st_["seqid"], st_["comp"]) in key:
                    lowu.setdefault(cl[case], []).append({"plddt": st_["plddt"], "mis": st_["place_rmsd"] > MIS})
        fa = lambda xs: auroc([-x["plddt"] for x in xs], [x["mis"] for x in xs])
        A = [x for v in allu.values() for x in v]; L = [x for v in lowu.values() for x in v]
        out["samples"][m] = {"n_all": len(A), "n_mis_all": sum(x["mis"] for x in A), "auroc_all": round(fa(A), 3),
                             "auroc_all_ci_cluster": cluster_boot(allu, fa),
                             "n_low": len(L), "n_mis_low": sum(x["mis"] for x in L), "auroc_low": round(fa(L), 3),
                             "auroc_low_ci_cluster": cluster_boot(lowu, fa)}
    # 10. deduplication: groups of identical full sequences whose chains differ in modified positions
    allc = {c["name"]: c for c in json.loads((V2 / "cases_all110.json").read_text())}
    groups = json.loads((V2 / "dedup.json").read_text())["groups"]
    multi = {k: g for k, g in groups.items() if len(g) > 1}
    modset = lambda n: tuple(sorted((x["position"], x["ccd"]) for x in allc[n]["mods"]))
    out["dedup"] = {"n_groups": len(groups), "n_groups_multi": len(multi),
                    "n_groups_diff_mods": sum(len({modset(n) for n in g}) > 1 for g in multi.values()),
                    "n_diff_kept_superset": sum(len({modset(n) for n in g}) > 1 and all(set(modset(n)) <= set(modset(k)) for n in g)
                                                for k, g in multi.items())}
    # 6. Table 8 at cluster level
    bl = {(r["case"], r["seqid"], r["comp"]): r for r in json.loads((V2 / "baseline.json").read_text())}
    au_low = lambda xs, k: auroc([-x[k] for x in xs], [x["mis"] for x in xs])
    out["baseline_cluster"] = {}
    for m in MODELS:
        units = {}
        for s in sites:
            units.setdefault(cl[s["case"]], []).append(bl[(s["case"], s["seqid"], s["comp"])][m])
        allr = [x for v in units.values() for x in v]
        mo = {"auroc": {k: round(au_low(allr, k), 3) for k in ("phos", "ca", "bb", "env", "chain")}, "diff": {}, "diff_ci_cluster": {}}
        for k in ("ca", "bb", "env", "chain"):
            fn = lambda xs, k=k: (None if au_low(xs, "phos") is None or au_low(xs, k) is None else au_low(xs, "phos") - au_low(xs, k))
            mo["diff"][k] = round(fn(allr), 3)
            mo["diff_ci_cluster"][k] = cluster_boot(units, fn)
        gu = {c: [x for x in v if x["env_rmsd"] <= 1.0] for c, v in units.items()}
        gu = {c: v for c, v in gu.items() if v}
        mo["auroc_env_le1_ci_cluster"] = cluster_boot(gu, lambda xs: au_low(xs, "phos"))
        out["baseline_cluster"][m] = mo
    # 7. families and ties
    fam = {}
    for case in sorted({s["case"] for s in sites}):
        pdb, ch = case.split("_")
        doc = gemmi.cif.read(str(CIF / f"{pdb}.cif")).sole_block()
        st = gemmi.read_structure(str(CIF / f"{pdb}.cif")); st.setup_entities()
        sub = st[0][ch].get_polymer().subchain_id()
        ent = next(e for e in st.entities if sub in e.subchains)
        desc = dict(zip(doc.find_values("_entity.id"), doc.find_values("_entity.pdbx_description")))
        acc = dict(zip(doc.find_values("_struct_ref.entity_id"), doc.find_values("_struct_ref.pdbx_db_accession")))
        fam[case] = {"description": gemmi.cif.as_string(desc.get(ent.name, "?")), "uniprot": gemmi.cif.as_string(acc.get(ent.name, "?"))}
    out["clusters"] = []
    for rep_, v in sorted(by_cl.items(), key=lambda kv: -len(kv[1])):
        cases_ = sorted({x["case"] for x in v})
        descs = sorted({fam[c]["description"] for c in cases_}); accs = sorted({fam[c]["uniprot"] for c in cases_})
        out["clusters"].append({"representative": rep_, "n_chains": len(cases_), "n_sites": len(v), "chains": cases_,
                                "descriptions": descs, "uniprot": accs,
                                "n_mis": {m: sum(x[m]["mis"] for x in v) for m in MODELS}})
    out["ties"] = {f"boltz_vs_{m}": sum(s["boltz"]["place_rmsd"] == s[m]["place_rmsd"] for s in sites) for m in MODELS if m != "boltz"}
    envp = []
    for m in MODELS:
        res_ = json.loads((V2 / m / "results.json").read_text())
        for s in sites:
            top = res_[s["case"]]["samples"][0]
            envp += [x["env_pairs"] for x in top["sites"] if x["seqid"] == s["seqid"] and x["comp"] == s["comp"]]
    out["env_pairs_min"], out["env_pairs_median"] = min(envp), statistics.median(envp)
    out["n_distinct_uniprot"] = len({fam[c]["uniprot"] for c in fam})
    out["n_kinase_chains"] = sum(is_kinase(fam[c]["description"]) for c in fam)
    big2 = out["clusters"][:2]
    out["n_kinase_chains_two_largest"] = sum(is_kinase(fam[c]["description"]) for x in big2 for c in x["chains"])
    out["family"] = fam
    (P / "robust_numbers.json").write_text(json.dumps(out, indent=1))
    print(json.dumps({k: v for k, v in out.items() if k != "per_site"}, indent=1))


if __name__ == "__main__":
    main()
```
