## Supporting Information: analysis archive (inputs, per-site results, scripts, top-ranked structures) for "Distorted Phosphate Groups in Boltz-2 Predictions: A Benchmark of Four Co-Folding Models on Kinase-Rich Phosphoprotein Crystal Structures": v2_seen.py

```
#!/usr/bin/env python3
"""Plan stage G (memorization control) on the v2 full-entity sequences, at both training cutoffs.

For each site: is there a >=90%-identity, >=50%-coverage homologue chain in the PDB released on or
before the model's training cutoff that is itself phosphorylated (SEP/TPO/PTR) at the aligned
position? Same method as v1.4 scripts/seen_phospho.py, but:
  - queries are data/v2/query.fasta (full entity sequences, positions = data/v2/cases.json "position")
  - run once per cutoff: 2023-06-01 (Boltz-2, data/homology/pre_cutoff.fasta) and
    2021-09-30 (Chai-1, Protenix, OpenFold3, data/homology/pre_2021-09-30.fasta, built by v2_homology.py)
  - output keyed by auth_seqid, the site key used in results.json / v2_analyze.py

Writes data/v2/seen.json {cutoff: {case: {auth_seqid: {seen_phospho, n_homologues, position}}}}.
"""
import json, subprocess, tempfile, urllib.request
from pathlib import Path
import gemmi

ROOT = Path(__file__).resolve().parent.parent
D, H, V2 = ROOT / "data", ROOT / "data/homology", ROOT / "data/v2"
CACHE = D / "cif_pre"; CACHE.mkdir(exist_ok=True)
PHOS = {"SEP", "TPO", "PTR"}
MAX_HOM = 8
DBS = {"2023-06-01": H / "pre_cutoff.fasta", "2021-09-30": H / "pre_2021-09-30.fasta"}


def search(db, m8):
    with tempfile.TemporaryDirectory() as tmp:
        subprocess.run(["mmseqs", "easy-search", str(V2 / "query.fasta"), str(db), str(m8), tmp,
                        "--threads", "8", "-s", "7.5", "--max-seqs", "2000", "--min-seq-id", "0.9", "-c", "0.5",
                        "--format-output", "query,target,fident,qstart,qend,tstart,tend,qaln,taln"],
                       check=True, capture_output=True)
    hits = {}
    for line in m8.read_text().splitlines():
        q, tg, _fid, qs, _qe, ts, _te, qa, ta = line.split("\t")
        hits.setdefault(q, []).append((tg, int(qs), int(ts), qa, ta))
    return hits


def structure(pid):
    f = CACHE / f"{pid}.cif"
    if not f.exists():
        try:
            f.write_bytes(urllib.request.urlopen(f"https://files.rcsb.org/download/{pid.upper()}.cif", timeout=120).read())
        except Exception:
            return None
    try:
        st = gemmi.read_structure(str(f)); st.setup_entities()
        return st
    except Exception:
        return None


def site_status(case, hits):
    res = {str(m["auth_seqid"]): {"seen_phospho": False, "n_homologues": 0, "position": m["position"]}
           for m in case["mods"]}
    for tg, qs, ts, qa, ta in hits[:MAX_HOM]:
        pid, ch = tg.split("_", 1)
        st = structure(pid)
        if st is None:
            continue
        qmap, qi, ti = {}, qs, ts
        for a, b in zip(qa, ta):
            if a != "-" and b != "-":
                qmap[qi] = ti
            if a != "-": qi += 1
            if b != "-": ti += 1
        chain = next((x for x in st[0] if x.name == ch), None)
        if chain is None:
            continue
        ent = st.get_entity_of(chain.get_polymer())
        full = ent.full_sequence if ent else [r.name for r in chain.get_polymer()]
        for v in res.values():
            tpos = qmap.get(v["position"])
            if tpos is None or tpos - 1 >= len(full):
                continue
            v["n_homologues"] += 1
            if gemmi.Entity.first_mon(full[tpos - 1]) in PHOS:
                v["seen_phospho"] = True
    return res


def main():
    cases = json.loads((V2 / "cases.json").read_text())
    out = {}
    for cut, db in DBS.items():
        hits = search(db, V2 / f"seen_hits_{cut}.m8")
        out[cut] = {c["name"]: site_status(c, hits.get(c["name"], [])) for c in cases}
        flat = [v for r in out[cut].values() for v in r.values()]
        print(f"{cut}: sites {len(flat)} | with >=90% homologue {sum(v['n_homologues'] > 0 for v in flat)} | "
              f"homologue phosphorylated at same site {sum(v['seen_phospho'] for v in flat)}")
    monotone(out)
    (V2 / "seen.json").write_text(json.dumps(out, indent=1))


def monotone(out):
    """Every chain released by 2021-09-30 was also released by 2023-06-01, so a site seen at the earlier cutoff is
    seen at the later one. Only the top MAX_HOM hits are opened per cutoff, and the larger 2023 database can push
    the phosphorylated hit out of that window; this keeps the flag consistent across cutoffs."""
    for case, sites in out["2021-09-30"].items():
        for k, v in sites.items():
            w = out["2023-06-01"][case][k]
            if v["seen_phospho"]:
                w["seen_phospho"] = True
            w["n_homologues"] = max(w["n_homologues"], v["n_homologues"])


if __name__ == "__main__":
    import sys
    if "--monotone-only" in sys.argv:
        o = json.loads((V2 / "seen.json").read_text()); monotone(o); (V2 / "seen.json").write_text(json.dumps(o, indent=1))
    else:
        main()
```
