## Supporting Information: analysis archive (inputs, per-site results, scripts, top-ranked structures) for "Distorted Phosphate Groups in Boltz-2 Predictions: A Benchmark of Four Co-Folding Models on Kinase-Rich Phosphoprotein Crystal Structures": v2_seen_full.py

```
#!/usr/bin/env python3
"""Addendum A3a (2026-11-18): the seen-phosphorylated flag without the eight-hit cap.

v2_seen.py opens only the eight best >=90%-identity hits per chain, so a phosphorylated homologue further down the
list is missed. Here every hit (same MMseqs2 hits, data/v2/seen_hits_<cutoff>.m8) is examined whose PDB entry
contains SEP, TPO or PTR anywhere, per an RCSB search; hits in other entries cannot be phosphorylated.
Writes data/v2/seen_full.json in the format of seen.json (monotone across cutoffs, as in v2_seen.py).
"""
import json, sys, urllib.request
from pathlib import Path

ROOT = Path(__file__).resolve().parent.parent
V2 = ROOT / "data/v2"
sys.path.insert(0, str(ROOT / "scripts"))
import v2_seen  # noqa: E402

URL = "https://search.rcsb.org/rcsbsearch/v2/query"


def phospho_entries():
    nodes = [{"type": "terminal", "service": "text_chem",
              "parameters": {"attribute": "rcsb_chem_comp_container_identifiers.comp_id", "operator": "exact_match",
                             "value": c}} for c in ("SEP", "TPO", "PTR")]
    ids, start = set(), 0
    while True:
        body = {"query": {"type": "group", "logical_operator": "or", "nodes": nodes}, "return_type": "entry",
                "request_options": {"paginate": {"start": start, "rows": 10000},
                                    "results_content_type": ["experimental"]}}
        d = json.loads(urllib.request.urlopen(urllib.request.Request(URL, json.dumps(body).encode(),
                                              {"Content-Type": "application/json"}), timeout=180).read())
        got = [h["identifier"].upper() for h in d.get("result_set", [])]
        ids |= set(got); start += len(got)
        if not got or start >= d.get("total_count", 0):
            return ids, d.get("total_count", 0)


def main():
    ph, total = phospho_entries()
    print("phospho entries", len(ph), "of", total)
    cases = json.loads((V2 / "cases.json").read_text())
    v2_seen.MAX_HOM = 10 ** 6
    out, stats = {}, {}
    for cut in ("2023-06-01", "2021-09-30"):
        hits = {}
        for line in (V2 / f"seen_hits_{cut}.m8").read_text().splitlines():
            q, tg, _f, qs, _qe, ts, _te, qa, ta = line.split("\t")
            if tg.split("_", 1)[0].upper() in ph:
                hits.setdefault(q, []).append((tg, int(qs), int(ts), qa, ta))
        stats[cut] = sum(len(v) for v in hits.values())
        out[cut] = {c["name"]: v2_seen.site_status(c, hits.get(c["name"], [])) for c in cases}
    v2_seen.monotone(out)
    # Chai-1's own cutoff (exploratory, overnight round 4): the 2021-09-30 hits restricted to entries released on or
    # before 2021-01-12 (data/homology/pre_2021-01-12_ids.txt, written by v2_homology_chai.py). Every such entry is in
    # the 2021-09-30 search, and all hits are examined, so no new search is needed.
    early = set((ROOT / "data/homology/pre_2021-01-12_ids.txt").read_text().upper().split())
    hits = {}
    for line in (V2 / "seen_hits_2021-09-30.m8").read_text().splitlines():
        q, tg, _f, qs, _qe, ts, _te, qa, ta = line.split("\t")
        pid = tg.split("_", 1)[0].upper()
        if pid in ph and pid in early:
            hits.setdefault(q, []).append((tg, int(qs), int(ts), qa, ta))
    stats["2021-01-12"] = sum(len(v) for v in hits.values())
    out["2021-01-12"] = {c["name"]: v2_seen.site_status(c, hits.get(c["name"], [])) for c in cases}
    out["_meta"] = {"phospho_entries": len(ph), "rcsb_total": total, "hits_examined": stats}
    (V2 / "seen_full.json").write_text(json.dumps(out, indent=1))
    old = json.loads((V2 / "seen.json").read_text())
    for cut in ("2023-06-01", "2021-09-30"):
        a = [v["seen_phospho"] for c in out[cut] for v in out[cut][c].values()]
        matched_old = [old[cut][c][k]["seen_phospho"] for c in out[cut] for k in out[cut][c]
                       if k in old[cut].get(c, {})]
        print(cut, "seen (8-hit screen, matched sites):", sum(matched_old),
              "seen (all phospho-containing PDB hits):", sum(a), "of", len(a),
              "qualifying hits examined", stats[cut])


if __name__ == "__main__":
    main()
```
