## Supporting Information: analysis archive (inputs, per-site results, scripts, top-ranked structures) for "Distorted Phosphate Groups in Boltz-2 Predictions: A Benchmark of Four Co-Folding Models on Kinase-Rich Phosphoprotein Crystal Structures": v2_supp.py

```
"""Write paper/v2/SUPPLEMENTARY.md: Table S1 (planned set) and Table S2 (per-site paired results).

Table S1 comes from data/v2/cases.json, homology.json and seen_full.json (or seen.json as a fallback).
Table S2 comes from paper/v2/paired_sites.json (written by v2_analyze.py) and is PARTIAL until
the batch is complete.
"""
import json
import re
from pathlib import Path

ROOT = Path(__file__).resolve().parent.parent
D = ROOT / "data/v2"
P = ROOT / "paper/v2"
MODELS = ["boltz", "chai", "protenix", "openfold_3"]
NAMES = {"boltz": "Boltz-2", "chai": "Chai-1", "protenix": "Protenix-v1", "openfold_3": "OpenFold3"}
CUTS = ["2023-06-01", "2021-09-30"]


SI_MAP = {1: 1, 3: 2, 4: 3, 5: 4, 2: 5, 6: 6}  # old SI table number -> number in first-citation order


def yn(x):
    return "–" if x is None else ("yes" if x else "no")


def main():
    cases = json.load(open(D / "cases.json"))
    hom = json.load(open(D / "homology.json"))
    seen_path = D / "seen_full.json" if (D / "seen_full.json").exists() else D / "seen.json"
    seen = json.load(open(seen_path))
    paired = json.load(open(P / "paired_sites.json"))
    numbers = json.load(open(P / "numbers.json"))

    out = ["# Supplementary Tables", ""]
    n_sites = sum(len(c["mods"]) for c in cases)
    out += [f"## Table S1. Planned evaluation set ({len(cases)} chains, {n_sites} phosphosites)", "",
            "Max identity is the highest sequence identity to any PDB chain released before each cutoff. "
            "Phospho-PDB hit means at least one hit with ≥90% identity and ≥50% coverage from a PDB entry containing SEP, TPO or PTR has the modified residue at the aligned site. No hit identified does not establish that the model had no training or distillation exposure.", "",
            "| Chain | Resolution (Å) | Length | Residue | CCD | Max identity 2023-06-01 | Max identity 2021-09-30 "
            "| Phospho-PDB hit 2023-06-01 | Phospho-PDB hit 2021-09-30 |",
            "|---|---|---|---|---|---|---|---|---|"]
    for c in sorted(cases, key=lambda c: c["name"]):
        h = hom.get(c["name"], {})
        for m in c["mods"]:
            k = str(m["auth_seqid"])
            ids = [h.get(cut, {}).get("max_id") for cut in CUTS]
            sp = [seen.get(cut, {}).get(c["name"], {}).get(k, {}).get("seen_phospho") for cut in CUTS]
            out.append(f"| {c['name']} | {c['resolution']:.2f} | {c['len']} | {k} | {m['ccd']} | "
                       + " | ".join("–" if i is None else f"{i:.3f}" for i in ids) + " | "
                       + " | ".join(yn(s) for s in sp) + " |")

    n_ch = numbers.get("n_paired_chains")
    status = numbers.get("status", "PARTIAL")
    tag = f" — {status}" if status.startswith("PARTIAL") else ""
    out += ["", f"## Table S2. Per-site results of the top-ranked prediction ({len(paired)} sites){tag}", "",
            "RMSD: phosphate placement RMSD (Å), as defined in Methods; * marks misplacement "
            "(> 2 Å). pLDDT: phosphate pLDDT, as defined in Methods. Only sites where all four models have a valid "
            "top-ranked prediction are listed.", "",
            "| Site | CCD | " + " | ".join(f"{NAMES[m]} RMSD | {NAMES[m]} pLDDT" for m in MODELS) + " |",
            "|---|---|" + "---|---|" * len(MODELS)]
    for s in sorted(paired, key=lambda s: (s["case"], s["seqid"])):
        cells = []
        for m in MODELS:
            r = s[m]
            cells += [f"{r['place_rmsd']:.2f}{'*' if r['mis'] else ''}", f"{r['plddt']:.1f}"]
        out.append(f"| {s['case']}:{s['seqid']} | {s['comp']} | " + " | ".join(cells) + " |")

    rn_f = P / "robust_numbers.json"
    if rn_f.exists():
        rn = json.loads(rn_f.read_text())
        out += ["", f"## Table S3. Sequence clusters at 30% identity ({len(rn['clusters'])} clusters), protein families and misplaced sites", "",
                "Families are the entity descriptions and UniProt accessions of the crystal mmCIF files. Misplaced: sites "
                "above 2 Å for the top-ranked prediction. Exploratory (scripts/v2_robust.py).", "",
                "| Cluster | Chains | Sites | Chains in cluster | Families | UniProt | " + " | ".join(f"{NAMES[m]} misplaced" for m in MODELS) + " |",
                "|---|---|---|---|---|---|" + "---|" * len(MODELS)]
        for i, c in enumerate(rn["clusters"], 1):
            out.append(f"| {i} | {c['n_chains']} | {c['n_sites']} | {', '.join(c['chains'])} | {'; '.join(c['descriptions'])} | "
                       f"{', '.join(c['uniprot'])} | " + " | ".join(str(c['n_mis'][m]) for m in MODELS) + " |")
        out += ["", "## Table S4. Crystal reference quality and environment per site", "",
                "Occupancy: lowest over P, O1P, O2P, O3P. Relative B: mean phosphate B-factor over the chain median Cα "
                "B-factor. Contacts: classes of N or O atoms within 3.5 Å of a non-bridging oxygen. Same-chain contacts "
                "retained: fraction for the top-ranked prediction.", "",
                "| Site | CCD | Occupancy | Alt. conf. | Relative B | Contact classes | Same-chain contacts | "
                + " | ".join(f"{NAMES[m]} retained" for m in MODELS) + " |",
                "|---|---|---|---|---|---|---|" + "---|" * len(MODELS)]
        for x in sorted(rn["per_site"], key=lambda x: (x["case"], x["seqid"])):
            q = x["quality"]
            out.append(f"| {x['case']}:{x['seqid']} | {x['comp']} | {q['min_occ']:.2f} | {yn(q['altloc'])} | {q['rel_b']:.2f} | "
                       f"{', '.join(x['env']) or 'none'} | {x['n_intra_contacts']} | "
                       + " | ".join("–" if x[m]['strict_kept'] is None else f"{x[m]['strict_kept']:.2f}" for m in MODELS) + " |")
    tr_f = P / "table_runs.json"
    if tr_f.exists():
        tr = json.loads(tr_f.read_text())
        out += ["", "## Table S5. Runs per model", "",
                "Runs stopped by an infrastructure error before the model started were resubmitted once with identical "
                f"inputs ({tr['resubmitted']} runs); a second failure, or any model error, was final.", "",
                "| " + " | ".join(tr["header"]) + " |", "|" + "---|" * len(tr["header"])]
        out += ["| " + " | ".join(r) + " |" for r in tr["rows"]]
    nf, rf = P / "numbers.json", P / "robust_numbers.json"
    if nf.exists() and rf.exists():
        nn, rr = json.loads(nf.read_text()), json.loads(rf.read_text())
        pct = lambda x: "–" if x is None else f"{100 * x:.0f}%"
        out += ["", "## Table S6. Sites with a mean phosphate pLDDT of 90 or higher (in-sample; exploratory)", "",
                "The cut of 90 was not in the analysis plan. Upper bounds are one-sided 95% bounds for a count of zero, "
                "1 − 0.05^(1/n), with n the number of clusters (probability that a cluster contains a misplaced site) "
                "or the number of sites (site-level rate if sites are treated as independent).", "",
                "| Model | Sites ≥ 90 | Misplaced | Clusters | Upper bound, clusters | Upper bound, sites |",
                "|---|---|---|---|---|---|"]
        for m in MODELS:
            pm, rm = nn["paired"][m], rr["models"][m]
            hi = pm["n_plddt_ge90"]
            out.append(f"| {NAMES[m]} | {hi} | {pm['n_mis_plddt_ge90']} | {rm['hi90_clusters'] if hi else '–'} | "
                       f"{pct(rm['hi90_upper_cluster']) if hi else '–'} | {pct(rm['hi90_upper_site']) if hi else '–'} |")
    if (P / "fig" / "figS1_po_bonds.png").exists():
        out += ["", "## Figure S1. Terminal P–O bond lengths of the crystal and predicted phosphate groups (exploratory)", "",
                "![](fig/figS1_po_bonds.png)", "",
                "Histograms of the three terminal P–O bond lengths of each of the 93 phosphate groups (279 bonds per panel) "
                "in the crystal structures and in the top-ranked prediction of each model, as written in the output files. "
                "The shaded band (1.40–1.65 Å) is the range used to call a group distorted (scripts/v2_d3.py, v2_d4.py)."]
    txt = "\n".join(out) + "\n"
    # C1: renumber SI tables in order of first citation in the main text and reorder the sections to match.
    head, *secs = re.split(r"(?m)^(?=## (?:Table|Figure) S\d)", txt)
    def key(sec):
        m_ = re.match(r"## (Table|Figure) S(\d)", sec)
        return (m_.group(1) == "Figure", SI_MAP.get(int(m_.group(2)), int(m_.group(2))) if m_.group(1) == "Table" else 0)
    secs = sorted(secs, key=key)
    secs = [re.sub(r"^## Table S(\d)", lambda m_: f"## Table S{SI_MAP[int(m_.group(1))]}", sec) for sec in secs]
    txt = head + "".join(sec if sec.endswith("\n") else sec + "\n" for sec in secs)
    txt = re.sub(r"\n{3,}", "\n\n", txt)
    (P / "SUPPLEMENTARY.md").write_text(txt)
    print(f"S1 {len(cases)} chains {n_sites} sites; S2 {len(paired)} sites{tag}")


if __name__ == "__main__":
    main()
```
