## Supporting Information: analysis archive (inputs, per-site results, scripts, top-ranked structures) for "Distorted Phosphate Groups in Boltz-2 Predictions: A Benchmark of Four Co-Folding Models on Kinase-Rich Phosphoprotein Crystal Structures": v2_test_scorer.py

```
#!/usr/bin/env python3
"""Regression test for score.py --map (plan stage A).

1. --map index on the v1.4 Boltz-2 predictions must reproduce data/results.json for every site.
2. --map label on the same predictions must give identical numbers on cases where the modelled
   polymer is the whole entity sequence (no gaps, no unmodelled termini), because there the two
   mappings coincide. On gapped cases label mapping must differ or fail, which shows the test can fail.
"""
import json, subprocess, sys
from pathlib import Path
import gemmi

ROOT = Path(__file__).resolve().parent.parent
KEYS = ("place_rmsd", "p_dev", "env_pairs", "n_contacts_xtal", "contacts_kept", "plddt")


def run(pred, pid, ch, seqid, comp, mode):
    o = subprocess.run([sys.executable, str(ROOT / "scripts/score.py"), str(pred), str(ROOT / "data/cif" / f"{pid}.cif"),
                        ch, str(seqid), comp, "--map", mode], capture_output=True, text=True)
    try:
        return json.loads(o.stdout.strip().splitlines()[-1])
    except Exception:
        return {"error": (o.stderr or o.stdout)[-200:]}


def gap_free(pid, ch):
    st = gemmi.read_structure(str(ROOT / "data/cif" / f"{pid}.cif")); st.setup_entities()
    poly = st[0][ch].get_polymer()
    return [r.label_seq for r in poly] == list(range(1, len(st.get_entity_of(poly).full_sequence) + 1))


def main():
    old = [r for r in json.loads((ROOT / "data/results.json").read_text())["results"] if "place_rmsd" in r]
    bad_idx, same_lab, diff_lab, n_free = [], 0, 0, 0
    free = {}
    for r in old:
        pred = ROOT / "out/preds" / f"{r['case']}.pdb"
        a = run(pred, r["pdb_id"], r["chain"], r["seqid"], r["comp"], "index")
        if any(a.get(k) != r.get(k) for k in KEYS):
            bad_idx.append((r["case"], r["seqid"], a))
        key = (r["pdb_id"], r["chain"])
        if key not in free:
            free[key] = gap_free(*key)
        b = run(pred, r["pdb_id"], r["chain"], r["seqid"], r["comp"], "label")
        match = all(b.get(k) == r.get(k) for k in KEYS)
        if free[key]:
            n_free += 1
            if not match:
                bad_idx.append((r["case"], r["seqid"], "label differs on gap-free case", b))
            else:
                same_lab += 1
        elif not match:
            diff_lab += 1
    print(f"sites {len(old)}; index-mode mismatches {len([x for x in bad_idx if len(x) == 3])}")
    print(f"gap-free sites {n_free}: label == v1.4 on {same_lab}; gapped sites where label differs: {diff_lab}")
    for x in bad_idx[:10]:
        print("FAIL", x)
    return 1 if bad_idx or diff_lab == 0 else 0


if __name__ == "__main__":
    raise SystemExit(main())
```
