## Supporting Information: analysis archive (inputs, per-site results, scripts, top-ranked structures) for "Distorted Phosphate Groups in Boltz-2 Predictions: A Benchmark of Four Co-Folding Models on Kinase-Rich Phosphoprotein Crystal Structures": v2_toc.py

```
"""TOC graphic for the v2 manuscript (3.25 x 1.75 in, 300 dpi, sans-serif 7 pt).

Left: cumulative fraction of the 93 paired sites by phosphate placement error for the four models.
Right: AUROC of low phosphate pLDDT for misplacement (> 2.0 A), from numbers.json.
Reads paper/v2/paired_sites.json and paper/v2/numbers.json; writes paper/v2/fig/toc_graphic_v2.png.
"""
import json
from pathlib import Path

import matplotlib
matplotlib.use("Agg")
import matplotlib.pyplot as plt
import numpy as np

ROOT = Path(__file__).resolve().parent.parent
P = ROOT / "paper/v2"
MODELS = ["boltz", "chai", "protenix", "openfold_3"]
LABEL = {"boltz": "Boltz-2", "chai": "Chai-1", "protenix": "Protenix-v1", "openfold_3": "OpenFold3"}
COL = {"boltz": "#1b6ca8", "chai": "#d1495b", "protenix": "#2e8b57", "openfold_3": "#e09f3e"}


def main():
    sites = json.loads((P / "paired_sites.json").read_text())
    N = json.loads((P / "numbers.json").read_text())
    plt.rcParams.update({"font.family": "DejaVu Sans", "font.size": 7})
    fig, (a, b) = plt.subplots(1, 2, figsize=(3.25, 1.75), dpi=300, gridspec_kw={"width_ratios": [1.6, 1]})
    for m in MODELS:
        x = np.sort([s[m]["place_rmsd"] for s in sites])
        a.step(x, np.arange(1, len(x) + 1) / len(x), where="post", color=COL[m], lw=1, label=LABEL[m])
    a.axvline(2.0, ls="--", color="grey", lw=0.7)
    a.set_xlim(0, 6); a.set_ylim(0, 1)
    a.set_xlabel("phosphate placement error (Å)"); a.set_ylabel("fraction of 93 sites")
    a.legend(frameon=False, fontsize=6, loc="lower right", handlelength=1)
    au = [N["paired"][m]["auroc_plddt_misplaced"] for m in MODELS]
    b.barh(range(4), au, color=[COL[m] for m in MODELS])
    b.set_yticks(range(4)); b.set_yticklabels([LABEL[m] for m in MODELS]); b.invert_yaxis()
    b.set_xlim(0.5, 1.0); b.set_xlabel("AUROC, low pLDDT")
    for s_ in ("top", "right"):
        a.spines[s_].set_visible(False); b.spines[s_].set_visible(False)
    fig.tight_layout(pad=0.3)
    out = P / "fig/toc_graphic_v2.png"
    fig.savefig(out, dpi=300)
    print(out, [round(x, 2) for x in au])


if __name__ == "__main__":
    main()
```
