## Supporting Information: analysis archive (inputs, per-site results, scripts, top-ranked structures) for "Distorted Phosphate Groups in Boltz-2 Predictions: A Benchmark of Four Co-Folding Models on Kinase-Rich Phosphoprotein Crystal Structures": v2_trs_push.py

```
#!/usr/bin/env python3
"""Plan stage B: write tool/v2/<tool>.v2.nf to each TRS tool as main.nf, then read it back.

TRS file write = POST multipart (field `file`) to /tools/{id}/versions/{vid}/files/%2Fmain.nf.
A read-back that is empty or differs is retried once, then reported as a failure.
Usage: v2_trs_push.py [tool ...]   (default: all four)
"""
import json, sys, time, urllib.parse, urllib.request
from pathlib import Path

sys.path.insert(0, str(Path.home() / "zika-openbind/scripts"))
import trs  # noqa: E402

D = Path(__file__).resolve().parent.parent / "tool/v2"
TOOLS = {
    "boltz2_yaml": ("a3d8c1d6-d4a6-4c3b-b85d-2c805811eb5b", "6b5b9570-6aca-4f37-b292-f02217d4306e"),
    "chai_lab_fasta": ("3fe80b37-99ae-4cec-8d46-4bfecf133004", "86585a6f-8c55-4e96-b2e5-596a826adb0a"),
    "protenix": ("33e899ac-6ce1-45a0-9549-e0adfaf02360", "02670b0c-3afb-4981-9bf7-6e86a154a07f"),
    "openfold_3": ("c66a5ff1-f21d-4131-b44c-8d3abd0bf8c9", "34aa7e12-3a65-4fd4-a5ac-fa27b43e132b"),
}
P = urllib.parse.quote("/main.nf", safe="")


def push(tid, vid, body):
    bnd = "----ptmv2"
    payload = (f"--{bnd}\r\nContent-Disposition: form-data; name=\"file\"; filename=\"main.nf\"\r\n"
               f"Content-Type: text/plain\r\n\r\n").encode() + body + f"\r\n--{bnd}--\r\n".encode()
    req = urllib.request.Request(f"{trs.BASE}/tools/{tid}/versions/{vid}/files/{P}", payload,
                                 {**trs.HDR, "Content-Type": f"multipart/form-data; boundary={bnd}"}, method="POST")
    return urllib.request.urlopen(req, timeout=120).status


def readback(tid, vid):
    return trs.get(f"/tools/{tid}/versions/{vid}/files/{P}?download=true", raw=True)


ok = True
for name in sys.argv[1:] or TOOLS:
    tid, vid = TOOLS[name]
    body = (D / f"{name}.v2.nf").read_bytes()
    for attempt in (1, 2):
        st = push(tid, vid, body)
        time.sleep(3)
        back = readback(tid, vid)
        if isinstance(back, str) and back.encode() == body:
            print(name, "written, read-back matches", len(body), "bytes (HTTP", st, ")"); break
        print(name, "read-back mismatch on attempt", attempt, (back if isinstance(back, dict) else len(back)))
    else:
        ok = False
raise SystemExit(0 if ok else 1)
```
