## Supporting Information: analysis archive (inputs, per-site results, scripts, top-ranked structures) for "Distorted Phosphate Groups in Boltz-2 Predictions: A Benchmark of Four Co-Folding Models on Kinase-Rich Phosphoprotein Crystal Structures": v2_upload.py

```
#!/usr/bin/env python3
"""Upload data/v2/inputs/<model>/* to DRS at /omic/mahdi/ptm-valid-v2/<model>/inputs/ (PRIVATE).
Usage: v2_upload.py [case ...]   (default: every case)"""
import sys, urllib.request
from pathlib import Path

ROOT = Path(__file__).resolve().parent.parent
sys.path.insert(0, str(ROOT / "scripts"))
from collect_score import DRS, HD, q  # noqa: E402

only = set(sys.argv[1:])
n = 0
for d in sorted((ROOT / "data/v2/inputs").iterdir()):
    for f in sorted(d.iterdir()):
        if only and f.stem not in only:
            continue
        url = f"{DRS}/objects/{q(f'/omic/mahdi/ptm-valid-v2/{d.name}/inputs/{f.name}')}"
        bnd = "----ptmv2"
        payload = (f"--{bnd}\r\nContent-Disposition: form-data; name=\"visibility\"\r\n\r\nPRIVATE\r\n"
                   f"--{bnd}\r\nContent-Disposition: form-data; name=\"file\"; filename=\"{f.name}\"\r\n"
                   f"Content-Type: application/octet-stream\r\n\r\n").encode() + f.read_bytes() + f"\r\n--{bnd}--\r\n".encode()
        for attempt in (1, 2):
            try:
                urllib.request.urlopen(urllib.request.Request(url, payload, {**HD, "Content-Type": f"multipart/form-data; boundary={bnd}"}), timeout=90).read()
                n += 1; break
            except Exception as ex:
                if attempt == 2:
                    print("UPLOAD FAILED", d.name, f.name, repr(ex)[:120])
print("uploaded", n)
```
