## Supporting Information: analysis archive (inputs, per-site results, scripts, top-ranked structures) for "Distorted Phosphate Groups in Boltz-2 Predictions: A Benchmark of Four Co-Folding Models on Kinase-Rich Phosphoprotein Crystal Structures": v2_validate.py

```
#!/usr/bin/env python3
"""Validate one v2 prediction and score its sites with score.py --map label.

  v2_validate.py <case> <pred.(pdb|cif)>  -> JSON line {"case", "valid", "why", "sites": [...]}

Valid = the predicted first chain has exactly the v2 input sequence (full entity sequence) and every
modified position carries the right CCD residue with P, O1P, O2P, O3P. pLDDT on a 0-1 scale is
rescaled to 0-100 before scoring (written to <pred>.scored.pdb).
"""
import json, subprocess, sys
from pathlib import Path
import gemmi

ROOT = Path(__file__).resolve().parent.parent
CASES = {c["name"]: c for c in json.loads((ROOT / "data/v2/cases.json").read_text())}


def seq_of(n):
    return (ROOT / "data/v2/inputs/boltz" / f"{n}.yaml").read_text().split("sequence: ")[1].split()[0]


def check(n, f):
    c = CASES[n]
    st = gemmi.read_structure(str(f)); st.setup_entities()
    rr = list(st[0][0])
    let = "".join((gemmi.find_tabulated_residue(r.name).one_letter_code if gemmi.find_tabulated_residue(r.name) else "x").upper() for r in rr)
    if let != seq_of(n):
        return f"sequence mismatch ({len(let)} vs {len(seq_of(n))})", None
    for m in c["mods"]:
        r = rr[m["position"] - 1]
        if r.name != m["ccd"] or not all(r.find_atom(a, "*") for a in ("P", "O1P", "O2P", "O3P")):
            return f"position {m['position']} is {r.name} / phosphate atoms missing", None
    if max(a.b_iso for r in rr for a in r) <= 1.0:
        for r in rr:
            for a in r:
                a.b_iso *= 100
    sc = Path(str(f) + ".scored.pdb"); st.write_pdb(str(sc))
    return None, sc


def main():
    n, f = sys.argv[1], Path(sys.argv[2])
    c = CASES[n]
    why, sc = check(n, f)
    out = {"case": n, "valid": why is None, "why": why, "sites": []}
    if sc:
        for m in c["mods"]:
            o = subprocess.run([sys.executable, str(ROOT / "scripts/score.py"), str(sc), str(ROOT / "data/cif" / f"{c['pdb_id']}.cif"),
                                c["chain"], str(m["auth_seqid"]), m["ccd"], "--map", "label"], capture_output=True, text=True)
            try:
                r = json.loads(o.stdout.strip().splitlines()[-1])
            except Exception:
                r = {"error": (o.stderr or o.stdout)[-200:]}
            r.update({"case": n, "pdb_id": c["pdb_id"]}); out["sites"].append(r)
    print(json.dumps(out))


if __name__ == "__main__":
    main()
```
