## Supporting Information: analysis archive (inputs, per-site results, scripts, top-ranked structures) for "Distorted Phosphate Groups in Boltz-2 Predictions: A Benchmark of Four Co-Folding Models on Kinase-Rich Phosphoprotein Crystal Structures": v3_analyze.py

```
#!/usr/bin/env python3
"""v3 phase C: run the frozen A16 plan (RERUN_PLAN.md, omic-research-main 3ddc554) on the B1/B2 arms.

Inputs: data/v3/<arm>/results.json (v3_collect.py), paper/v2/paired_sites.json (the 93 sites),
data/v2/clusters_30.json (13 clusters at 30%), crystals in data/cif, v2 top-ranked predictions in out/v2.
Distortion = A11 rule (v2_d3.badg, unchanged). Unit = site. Primary label = top-ranked sample (model_0).
Primary test: exact McNemar (two-sided binomial on discordant pairs), B1 boltz_seed vs B2 boltz_steer, with the
cluster-bootstrap 95% CI of the paired difference in distorted fraction (10,000 resamples, seed 0).
Decision: repeats if B1 >= 30 distorted of the paired sites; steering removes it if B2 <= 10 and P < 0.05.
Secondary (no P values): any-/all-sample counts, per residue type, placement RMSD per arm, pLDDT AUROC for
distortion per arm, B1 vs v2 unseeded agreement, geometry summaries (crystal, v2 models, both arms), clash check.
Writes paper/v3/v3_numbers.json.
"""
import json, random
from pathlib import Path
import gemmi
import numpy as np
from scipy.stats import binomtest

import v2_d2 as d2
import v2_d3 as d3

ROOT = Path(__file__).resolve().parents[1]
V2, V3, CIF, OUT = ROOT / "data/v2", ROOT / "data/v3", ROOT / "data/cif", ROOT / "paper/v3"
ARMS = ("boltz_seed", "boltz_steer")
NBOOT, SEED, CLASH = 10000, 0, 2.2
PO = ("P",) + d3.OXY


def residue(path, i):
    s = gemmi.read_structure(str(path)); s.setup_entities()
    return list(s[0][0])[i], s


def clash(st, r):
    """Shortest distance from a phosphate atom (P, O1P-O3P) to a heavy atom of another residue."""
    ns = gemmi.NeighborSearch(st[0], st.cell, 5).populate()
    best = 99.0
    for an in PO:
        a = r.find_atom(an, "*")
        for m in ns.find_atoms(a.pos, "\0", radius=4.0):
            cra = m.to_cra(st[0])
            if cra.residue.seqid == r.seqid and cra.chain.name == st[0][0].name:
                continue
            if cra.atom.element.name == "H":
                continue
            best = min(best, a.pos.dist(cra.atom.pos))
    return round(best, 3)


def score_file(path, i):
    r, st = residue(path, i)
    t, e, a = d3.geom(r)
    return {"bad": d3.badg(t, e, a), "term": t, "ester": e, "ang": a, "clash": clash(st, r)}


def summ(rows):
    t = [x for r in rows for x in r["term"]]; e = [r["ester"] for r in rows]; a = [x for r in rows for x in r["ang"]]
    return {"n_groups": len(rows), "n_groups_any_out": sum(r["bad"] for r in rows),
            "term_median": round(float(np.median(t)), 3), "term_min": round(min(t), 3), "term_max": round(max(t), 3),
            "ester_median": round(float(np.median(e)), 3), "ester_min": round(min(e), 3), "ester_max": round(max(e), 3),
            "ang_median": round(float(np.median(a)), 1), "ang_min": round(min(a), 1), "ang_max": round(max(a), 1),
            "n_term_out": sum(not (1.40 <= x <= 1.65) for x in t), "n_ester_out": sum(not (1.50 <= x <= 1.75) for x in e),
            "n_ang_out": sum(not (95 <= x <= 125) for x in a),
            "n_clash_lt_2_2": sum(r["clash"] < CLASH for r in rows if "clash" in r)}


def main():
    sites = json.loads((ROOT / "paper/v2/paired_sites.json").read_text())
    cl = json.loads((V2 / "clusters_30.json").read_text())
    res = {a: json.loads((V3 / a / "results.json").read_text()) for a in ARMS}
    xtal = {}
    rows = []
    for s in sites:
        case, seqid = s["case"], s["seqid"]
        pdb, ch = case.split("_", 1)
        if pdb not in xtal:
            xs = gemmi.read_structure(str(CIF / f"{pdb}.cif")); xs.setup_entities(); xs.remove_alternative_conformations()
            xtal[pdb] = xs
        xpoly = xtal[pdb][0][ch].get_polymer()
        xr = next(r for r in xpoly if r.seqid.num == seqid)
        i = xr.label_seq - 1
        t, e, a = d3.geom(xr)
        row = {"case": case, "seqid": seqid, "comp": s["comp"], "cluster": cl[case],
               "xtal": {"bad": d3.badg(t, e, a), "term": t, "ester": e, "ang": a}, "v2": {}}
        for m in d2.MODELS:
            row["v2"][m] = score_file(d2.top_file(m, case), i)
        row["v2_boltz_all"] = [score_file(ROOT / "out/v2/boltz" / case / f"{case}_model_{k}.pdb", i)["bad"] for k in range(5)]
        for arm in ARMS:
            rec = res[arm].get(case) or {}
            ss = []
            for smp in rec.get("samples", []):
                site = next((x for x in smp["sites"] if x["seqid"] == seqid), None) if smp["valid"] else None
                if site is None:
                    ss.append(None); continue
                g = score_file(ROOT / smp["local"], i)
                ss.append({**g, "rank": smp["rank"], "place_rmsd": site["place_rmsd"], "plddt": site["plddt"]})
            row[arm] = ss
        rows.append(row)

    def top(r, arm):
        return r[arm][0] if r[arm] and r[arm][0] else None

    paired = [r for r in rows if top(r, "boltz_seed") and top(r, "boltz_steer")]
    unpaired = [{"case": r["case"], "seqid": r["seqid"], "seed_ok": bool(top(r, "boltz_seed")), "steer_ok": bool(top(r, "boltz_steer"))}
                for r in rows if r not in paired]
    b1 = [top(r, "boltz_seed")["bad"] for r in paired]; b2 = [top(r, "boltz_steer")["bad"] for r in paired]
    only1 = sum(x and not y for x, y in zip(b1, b2)); only2 = sum(y and not x for x, y in zip(b1, b2))
    p = binomtest(only1, only1 + only2).pvalue if only1 + only2 else 1.0
    n = len(paired)
    by_cl = {}
    for k, r in enumerate(paired):
        by_cl.setdefault(r["cluster"], []).append(k)
    keys = sorted(by_cl); rng = random.Random(SEED); bd = []
    for _ in range(NBOOT):
        pick = [k for c in (rng.choice(keys) for _ in keys) for k in by_cl[c]]
        bd.append((sum(b1[k] for k in pick) - sum(b2[k] for k in pick)) / len(pick))
    diff = (sum(b1) - sum(b2)) / n
    repeats = sum(b1) >= 30
    removed = sum(b2) <= 10 and p < 0.05
    headline = 1 if repeats and removed else (2 if repeats else 3)

    def counts(arm):
        valid = [r for r in rows if r[arm] and any(r[arm])]
        anyb = sum(any(x and x["bad"] for x in r[arm]) for r in valid)
        allb = sum(all(x and x["bad"] for x in r[arm]) and all(r[arm]) for r in valid)
        tops = [top(r, arm) for r in paired]
        mis = [x["place_rmsd"] > d2.MIS for x in tops]
        bad = [x["bad"] for x in tops]
        per = {}
        for c in ("SEP", "TPO", "PTR"):
            sub = [(r, top(r, arm)) for r in paired if r["comp"] == c]
            per[c] = {"n": len(sub), "n_distorted": sum(x["bad"] for _, x in sub)}
        au = d2.auroc([x["plddt"] for x in tops], bad)
        return {"n_sites_with_any_valid": len(valid), "top_distorted": sum(bad), "any_sample_distorted": anyb,
                "all_samples_distorted": allb, "per_residue_type": per,
                "place_rmsd_median": round(float(np.median([x["place_rmsd"] for x in tops])), 2),
                "place_rmsd_iqr": [round(float(np.percentile([x["place_rmsd"] for x in tops], q)), 2) for q in (25, 75)],
                "n_misplaced_gt_2A": sum(mis), "n_distorted_misplaced": sum(b and m for b, m in zip(bad, mis)),
                "n_distorted_wellplaced": sum(b and not m for b, m in zip(bad, mis)),
                "plddt_auroc_distortion": None if au is None else round(au, 3),
                "geometry_top": summ(tops)}

    v2b = [r["v2"]["boltz"]["bad"] for r in paired]
    out = {"plan": "RERUN_PLAN.md A16 (omic-research-main 3ddc554), frozen before any B run",
           "n_sites": len(rows), "n_paired": n, "unpaired": unpaired, "n_clusters": len(keys),
           "bootstrap": {"resamples": NBOOT, "seed": SEED},
           "primary": {"b1_distorted": sum(b1), "b2_distorted": sum(b2), "discordant_b1_only": only1,
                       "discordant_b2_only": only2, "both": sum(x and y for x, y in zip(b1, b2)),
                       "neither": sum(not x and not y for x, y in zip(b1, b2)),
                       "mcnemar_exact_p": float(f"{p:.3g}"), "diff_fraction": round(diff, 3),
                       "diff_ci95": d2.pc(bd)},
           "decision": {"repeats_rule": "B1 >= 30 distorted", "repeats": repeats,
                        "removed_rule": "B2 <= 10 distorted and McNemar P < 0.05", "removed": removed,
                        "headline": headline,
                        "b3_seed_check_needed": 20 <= sum(b1) <= 40},
           "arms": {a: counts(a) for a in ARMS},
           "b1_vs_v2_unseeded": {"v2_top_distorted": sum(v2b), "agree": sum(x == y for x, y in zip(b1, v2b)),
                                 "both": sum(x and y for x, y in zip(b1, v2b)), "v2_only": sum(y and not x for x, y in zip(b1, v2b)),
                                 "b1_only": sum(x and not y for x, y in zip(b1, v2b)),
                                 "v2_any_sample_distorted": sum(any(r["v2_boltz_all"]) for r in paired)},
           "geometry": {"crystal": summ([r["xtal"] | {"clash": 99} for r in paired])} |
                       {m: summ([r["v2"][m] for r in paired]) for m in d2.MODELS} |
                       {a: summ([top(r, a) for r in paired]) for a in ARMS},
           "clash_rule": f"shortest distance from P/O1P/O2P/O3P to a heavy atom of another residue < {CLASH} A"}
    OUT.mkdir(parents=True, exist_ok=True)
    (OUT / "v3_numbers.json").write_text(json.dumps(out, indent=1))
    (OUT / "v3_site_rows.json").write_text(json.dumps(rows, indent=1, default=float))
    print(json.dumps({k: out[k] for k in ("n_paired", "primary", "decision")}, indent=1))
    print(json.dumps({a: {k: out["arms"][a][k] for k in ("top_distorted", "any_sample_distorted", "all_samples_distorted", "place_rmsd_median", "plddt_auroc_distortion")} for a in ARMS}, indent=1))
    print(json.dumps(out["b1_vs_v2_unseeded"]))


if __name__ == "__main__":
    main()
```
