## Supporting Information: analysis archive (inputs, per-site results, scripts, top-ranked structures) for "Distorted Phosphate Groups in Boltz-2 Predictions: A Benchmark of Four Co-Folding Models on Kinase-Rich Phosphoprotein Crystal Structures": v3_atom_check.py

```
#!/usr/bin/env python3
"""Preprint P5b: is the Boltz-2 distortion a labelling artefact or collapsed atoms? For the top-ranked seeded-run
structure of every site: the residue's C-O ester-side bond (SEP CB-OG, TPO CB-OG1, PTR CZ-OH), the shortest distance
between the three terminal oxygens, and whether atom names P, O1P, O2P, O3P are unique. Writes paper/v3/v3_atom_check.json."""
import json, itertools
from pathlib import Path
import gemmi
ROOT = Path(__file__).resolve().parent.parent
ROWS = json.loads((ROOT / "paper/v3/v3_site_rows.json").read_text())
CO = {"SEP": ("CB", "OG"), "TPO": ("CB", "OG1"), "PTR": ("CZ", "OH")}
OE = {"SEP": "OG", "TPO": "OG1", "PTR": "OH"}
out = []
XT = {}
for r in ROWS:
    f = ROOT / f"out/v3/boltz_seed/{r['case']}/{r['case']}_model_0.pdb"
    pdb, ch = r["case"].split("_", 1)
    xs = XT.get(pdb)
    if xs is None:
        xs = gemmi.read_structure(str(ROOT / "data/cif" / f"{pdb}.cif")); xs.setup_entities(); XT[pdb] = xs
    i = next(x for x in xs[0][ch].get_polymer() if x.seqid.num == r["seqid"]).label_seq - 1
    st = gemmi.read_structure(str(f))
    res = list(st[0][0])[i]
    assert res.name == r["comp"], (r["case"], res.name)
    names = [a.name for a in res]
    at = {a.name: a.pos for a in res}
    a1, a2 = CO[r["comp"]]
    oo = min(at[x].dist(at[y]) for x, y in itertools.combinations(("O1P", "O2P", "O3P"), 2))
    g = next(x for x in r["boltz_seed"] if x["rank"] == 0)
    out.append({"case": r["case"], "seqid": r["seqid"], "comp": r["comp"], "distorted": g["bad"],
                "c_o": round(at[a1].dist(at[a2]), 3), "min_oo": round(oo, 3),
                "dup_names": len(names) != len(set(names)), "n_atoms": len(names)})
d = [x for x in out if x["distorted"]]; ok = [x for x in out if not x["distorted"]]
summ = {"n": len(out), "n_distorted": len(d),
        "c_o_range_distorted": [min(x["c_o"] for x in d), max(x["c_o"] for x in d)],
        "c_o_out_1_30_1_50_distorted": sum(not 1.30 <= x["c_o"] <= 1.50 for x in d),
        "min_oo_lt_2_0_distorted": sum(x["min_oo"] < 2.0 for x in d),
        "min_oo_lt_1_0_distorted": sum(x["min_oo"] < 1.0 for x in d),
        "min_oo_range_intact": [min(x["min_oo"] for x in ok), max(x["min_oo"] for x in ok)],
        "dup_names": sum(x["dup_names"] for x in out)}
(ROOT / "paper/v3/v3_atom_check.json").write_text(json.dumps({"summary": summ, "sites": out}, indent=1))
print(json.dumps(summ))
```
