## Supporting Information: analysis archive (inputs, per-site results, scripts, top-ranked structures) for "Distorted Phosphate Groups in Boltz-2 Predictions: A Benchmark of Four Co-Folding Models on Kinase-Rich Phosphoprotein Crystal Structures": v3_b1_batch.py

```
#!/usr/bin/env python3
"""v3 Boltz-1 control arm (boltz1_seed): same 63 cases, inputs and settings as boltz_seed, model=boltz1.

Runs TRS boltz2_yaml version change-1 at commit B1_COMMIT (smoke run af540d2b, validated 2026-11-23).
Own runs file data/v3/runs_b1.json; same global lock as v2/v3 batches. Commands as below.

  v3_batch.py status                 in-flight / terminal counts per arm (exit 3 while anything is in flight)
  v3_batch.py submit [--cap 4]       top up to `cap` runs in flight across both arms, interleaved by case
  v3_batch.py retry <arm> <case>     resubmit one case once (failure rules in RERUN_PLAN.md); old id kept

Copy of v2_batch.py: same global lock (data/v2/.batch.lock), same PIN, same v2 input YAMLs. Revision = the
smoke commit (data/v3/STATE.json "boltz_commit", frozen in RERUN_PLAN.md A16). Run ids go to data/v3/runs.json:
  {arm: {case: {"id": ..., "attempt": n, "old": [...]}}}
A submit whose answer is lost is recorded as {"id": null, "unconfirmed": true} and never re-sent by this
script: find the run by name (wes_list_runs search) and fill the id in by hand.
"""
import fcntl, json, sys, time, urllib.request
from pathlib import Path

ROOT = Path(__file__).resolve().parent.parent
sys.path.insert(0, str(ROOT / "scripts"))
from collect_score import get, HW, WES  # noqa: E402

OWNER, WS = "96c29762-3094-4ce9-8856-84f422e113f9", "0ac83caa-b9bf-4587-b34a-ba30691e960f"
V2, V3 = ROOT / "data/v2", ROOT / "data/v3"
S3_IN = "s3://omic/mahdi/ptm-valid-v2/boltz/inputs"
S3_OUT = "s3://omic/mahdi/ptm-valid-v3"
# 2026-11-25: pin dropped for the Boltz-1 control (both 3090 nodes saturated; 12h scheduling timeouts).
# The task still refuses unsupported sm_120 cards (exit 75) and records the GPU in gpu.txt.
PIN = {}
PIN_OLD = {"node_hosts": "k8s-node25,k8s-node34", "require_gpu": "RTX 3090"}
BASE = {"use_msa_server": True, "diffusion_samples": 5, "recycling_steps": 3, "sampling_steps": 200}
ARMS = {"boltz1_seed": {"seed": "42", "use_potentials": False, "model": "boltz1"}}
N_CASES = 20
B1_COMMIT = "4ee622e792dc92d510360bb2c44d01d6a98a1962"
ACTIVE = {"QUEUED", "INITIALIZING", "RUNNING", "UNKNOWN", "PAUSED", "CANCELING"}
RUNS = V3 / "runs_b1.json"


def load():
    return json.loads(RUNS.read_text()) if RUNS.exists() else {a: {} for a in ARMS}


def save(r):
    RUNS.write_text(json.dumps(r, indent=1))


# 2026-11-30: WES now answers GA4GH state names; map them to the names runs_b1.json already uses.
GA4GH = {"COMPLETE": "SUCCEEDED", "EXECUTOR_ERROR": "FAILED", "SYSTEM_ERROR": "FAILED", "CANCELED": "CANCELLED"}


def state(eid):
    s = json.loads(get(f"{WES}/experiments/{eid}", HW)).get("state")
    return GA4GH.get(s, s)


def revision():
    return B1_COMMIT


def post(arm, case, outdir, rev, tag, pin=None):
    name = f"ptm-valid-v3-{tag}{arm}-{case.lower()}".replace("_", "-")
    params = {"input": f"{S3_IN}/{case}.yaml", "outdir": outdir, **BASE, **ARMS[arm], **(PIN if pin is None else pin)}
    body = {"workspace_id": WS, "user_id": OWNER, "repository_url": "https://trs-gitea.cluster.omic.ai/mahdi.org/boltz2_yaml.git",
            "experiment_type_version": "24.10.0",
            "engine_params": {"name": name, "script_name": "main.nf", "version": rev, "profile": "k8s,gpu", "gpu": True},
            "experiment_params": params, "tags": ["ptm-valid-v3", arm]}
    req = urllib.request.Request(f"{WES}/experiments/", json.dumps(body).encode(), {**HW, "Content-Type": "application/json"})
    try:
        return json.load(urllib.request.urlopen(req, timeout=120))["experiment_id"]
    except Exception as ex:
        print(arm, case, "SUBMIT ANSWER LOST", repr(ex)[:120], "- find run", name, "by name before anything else")
        return None


def cases():
    # Subset (user decision 2026-11-24): first N cases in the frozen v2 case order, no selection by result.
    return [c["name"] for c in json.loads((V2 / "cases.json").read_text())][:N_CASES]


def in_flight(r):
    n = 0
    for m in r.values():
        for v in m.values():
            if v.get("done"):
                continue
            if v.get("unconfirmed"):
                n += 1; continue
            s = state(v["id"])
            if s in ACTIVE:
                n += 1
            else:
                v["done"] = s
    save(r)
    return n


def main():
    cmd = sys.argv[1]
    if cmd in ("submit", "retry"):
        lock = open(V2 / ".batch.lock", "w")
        fcntl.flock(lock, fcntl.LOCK_EX)
    r = load()
    if cmd == "status":
        busy = 0
        for a in ARMS:
            cnt = {}
            for v in r.get(a, {}).values():
                s = "UNCONFIRMED" if v.get("unconfirmed") else (v.get("done") or state(v["id"]))
                cnt[s] = cnt.get(s, 0) + 1
                busy += s in ACTIVE or s == "UNCONFIRMED"
            print(a, f"{len(r.get(a, {}))}/{len(cases())}", dict(sorted(cnt.items())))
        return 3 if busy else 0
    rev = revision()
    if cmd == "submit":
        cap = int(sys.argv[sys.argv.index("--cap") + 1]) if "--cap" in sys.argv else 4
        slots = cap - in_flight(r)
        todo = [(a, c) for c in cases() for a in ARMS if c not in r.setdefault(a, {})]
        print(f"in flight {cap - slots}, cap {cap}, remaining {len(todo)}, submitting {max(0, slots)}")
        for a, c in todo[:max(0, slots)]:
            eid = post(a, c, f"{S3_OUT}/{a}/{c}/", rev, "")
            r[a][c] = {"id": eid, "attempt": 1, "old": []} if eid else {"id": None, "unconfirmed": True, "attempt": 1, "old": []}
            save(r); print(a, c, eid); time.sleep(1.5)
        return 0
    if cmd == "retry":
        a, c = sys.argv[2], sys.argv[3]
        v = r[a][c]
        if v["attempt"] >= 2:
            print("already retried once: final failure"); return 1
        # 2026-11-30: unpinned attempts landed on RTX 5060 Ti (sm_120, refused) and GTX 1070 (8 GB, OOM); retries go
        # back to the 3090 pin (PIN_OLD), now that the 3090 nodes are no longer saturated.
        eid = post(a, c, f"{S3_OUT}/{a}/{c}-r2/", rev, "r2-", pin=PIN_OLD)
        r[a][c] = {"id": eid, "attempt": 2, "old": v["old"] + [v["id"]], "unconfirmed": eid is None, "pinned_retry": True}
        save(r); print(a, c, "retry", eid)
        return 0


def rerun_unpinned(a, c):
    """Attempt 3 for a case whose pinned attempts both timed out unscheduled (never computed)."""
    r = load(); v = r[a][c]
    assert v.get("done") == "FAILED" and v["attempt"] == 2, "only for a twice-failed case"
    eid = post(a, c, f"{S3_OUT}/{a}/{c}-r3/", revision(), "r3-")
    r[a][c] = {"id": eid, "attempt": 3, "old": v["old"] + [v["id"]], "unconfirmed": eid is None, "unpinned": True}
    save(r); print(a, c, "rerun unpinned", eid)


if len(sys.argv) > 1 and sys.argv[1] == "rerun_unpinned":
    lock = open(V2 / ".batch.lock", "w"); fcntl.flock(lock, fcntl.LOCK_EX)
    rerun_unpinned(sys.argv[2], sys.argv[3]); raise SystemExit(0)

if __name__ == "__main__":
    raise SystemExit(main())
```
