## Supporting Information: analysis archive (inputs, per-site results, scripts, top-ranked structures) for "Distorted Phosphate Groups in Boltz-2 Predictions: A Benchmark of Four Co-Folding Models on Kinase-Rich Phosphoprotein Crystal Structures": v3_b1_collect.py

```
#!/usr/bin/env python3
"""v3 Boltz-1 control arm: download, validate and score every finished boltz1_seed run (copy of v3_collect.py).

  v3_collect.py [arm ...]   -> data/v3/<arm>/results.json   (exit 3 while any run is in flight)

Same as v2_collect.py for model "boltz": Boltz writes samples sorted by confidence_score, so
<case>_model_0.pdb is the top-ranked sample (v2 ranking, frozen in A16). All 5 samples are validated with
v2_validate.py. Local copies in out/v3/<arm>/<case>/.
"""
import json, subprocess, sys
from pathlib import Path

ROOT = Path(__file__).resolve().parent.parent
sys.path.insert(0, str(ROOT / "scripts"))
from collect_score import get, HW, WES  # noqa: E402
from models import list_files  # noqa: E402
from v2_collect import dl, samples, OK  # noqa: E402
from v3_b1_batch import ACTIVE, load  # noqa: E402

V3 = ROOT / "data/v3"


def main():
    runs = load()
    busy = 0
    for arm in sys.argv[1:] or list(runs):
        res_f = V3 / arm / "results.json"; (V3 / arm).mkdir(exist_ok=True)
        res = json.loads(res_f.read_text()) if res_f.exists() else {}
        for case, v in runs.get(arm, {}).items():
            if case in res and res[case].get("run") == v.get("id"):
                continue
            if v.get("unconfirmed"):
                busy += 1; continue
            d = json.loads(get(f"{WES}/experiments/{v['id']}", HW)); st = d.get("state")
            if st in ACTIVE:
                busy += 1; continue
            rec = {"run": v["id"], "state": st, "attempt": v["attempt"]}
            if st in OK:
                outdir = d["request"]["experiment_params"]["outdir"].replace("s3://omic", "/omic")
                files = list_files(outdir)
                gpu = next((f for f in files if f.endswith("gpu.txt")), None)
                rec["gpu"] = dl(gpu).decode().splitlines()[0] if gpu else None
                rec["samples"] = []
                local = ROOT / "out/v3" / arm / case; local.mkdir(parents=True, exist_ok=True)
                for rank, (score, p) in enumerate(samples("boltz", files) or []):
                    lf = local / Path(p).name
                    if not lf.exists():
                        lf.write_bytes(dl(p))
                    o = subprocess.run([sys.executable, str(ROOT / "scripts/v2_validate.py"), case, str(lf)], capture_output=True, text=True)
                    try:
                        val = json.loads(o.stdout.strip().splitlines()[-1])
                    except Exception:
                        val = {"valid": False, "why": (o.stderr or o.stdout)[-200:], "sites": []}
                    rec["samples"].append({"rank": rank, "rank_score": score, "file": p, "local": str(lf.relative_to(ROOT)),
                                           **{k: val[k] for k in ("valid", "why", "sites")}})
                rec["top_valid"] = bool(rec["samples"]) and rec["samples"][0]["valid"]
            res[case] = rec
            res_f.write_text(json.dumps(res, indent=1))
        n_ok = sum(1 for r in res.values() if r.get("top_valid"))
        print(arm, f"collected {len(res)}, top-ranked valid {n_ok}, not OK {[c for c, r in res.items() if r['state'] not in OK]}")
    return 3 if busy else 0


if __name__ == "__main__":
    raise SystemExit(main())
```
