## Supporting Information: analysis archive (inputs, per-site results, scripts, top-ranked structures) for "Distorted Phosphate Groups in Boltz-2 Predictions: A Benchmark of Four Co-Folding Models on Kinase-Rich Phosphoprotein Crystal Structures": v3_b1_compare.py

```
#!/usr/bin/env python3
"""Boltz-1 control vs Boltz-2 on the same cases (preprint P2).

For every boltz1_seed case whose top-ranked sample is valid: phosphate geometry of the top-ranked Boltz-1 sample
(same rule as every other arm: v2_d3.badg, ranges terminal P-O 1.40-1.65 A, ester 1.50-1.75 A, O-P-O 95-125 deg) at
each phosphosite, against the seeded Boltz-2 run (same seed 42, same inputs, same workflow and container; only
params.model differs) and the unseeded Boltz-2 run, both from paper/v3/v3_site_rows.json. Also the GPU of each run
and the final failures. Writes data/v3/boltz1_subset_compare.json.
"""
import json, sys
from pathlib import Path

ROOT = Path(__file__).resolve().parent.parent
sys.path.insert(0, str(ROOT / "scripts"))
from v3_analyze import score_file  # noqa: E402
import gemmi  # noqa: E402

RES = json.loads((ROOT / "data/v3/boltz1_seed/results.json").read_text())
ROWS = json.loads((ROOT / "paper/v3/v3_site_rows.json").read_text())
CASES = [c["name"] for c in json.loads((ROOT / "data/v2/cases.json").read_text())][:20]


def main():
    xt, sites = {}, []
    for r in ROWS:
        if r["case"] not in CASES:
            continue
        rec = RES.get(r["case"]) or {}
        if not rec.get("top_valid"):
            sites.append({"case": r["case"], "seqid": r["seqid"], "comp": r["comp"], "boltz1": None})
            continue
        pdb, ch = r["case"].split("_", 1)
        if pdb not in xt:
            s = gemmi.read_structure(str(ROOT / "data/cif" / f"{pdb}.cif")); s.setup_entities(); xt[pdb] = s
        i = next(x for x in xt[pdb][0][ch].get_polymer() if x.seqid.num == r["seqid"]).label_seq - 1
        g = score_file(ROOT / rec["samples"][0]["local"], i)
        b2s = next(x for x in r["boltz_seed"] if x["rank"] == 0)
        sites.append({"case": r["case"], "seqid": r["seqid"], "comp": r["comp"], "cluster": r["cluster"],
                      "boltz1": {"bad": int(g["bad"]), "term": g["term"], "ester": g["ester"], "ang": g["ang"]},
                      "boltz2_seeded_bad": int(b2s["bad"]), "boltz2_unseeded_bad": int(r["v2"]["boltz"]["bad"]),
                      "crystal_bad": int(r["xtal"]["bad"])})
    sc = [s for s in sites if s["boltz1"]]
    by = {}
    for k in ("SEP", "TPO", "PTR"):
        ss = [s for s in sc if s["comp"] == k]
        by[k] = {"n": len(ss), "boltz1": sum(s["boltz1"]["bad"] for s in ss),
                 "boltz2_seeded": sum(s["boltz2_seeded_bad"] for s in ss)}
    allterm = [x for s in sc for x in s["boltz1"]["term"]]
    allang = [x for s in sc for x in s["boltz1"]["ang"]]
    gpus = {c: (v.get("gpu") or "").split(",")[0] for c, v in RES.items() if c in CASES}
    out = {"cases_planned": len(CASES), "cases_scored": len({s["case"] for s in sc}),
           "final_failures": sorted(c for c in CASES if not (RES.get(c) or {}).get("top_valid")),
           "sites_scored": len(sc),
           "distorted": {"boltz1": sum(s["boltz1"]["bad"] for s in sc),
                         "boltz2_seeded": sum(s["boltz2_seeded_bad"] for s in sc),
                         "boltz2_unseeded": sum(s["boltz2_unseeded_bad"] for s in sc),
                         "crystal": sum(s["crystal_bad"] for s in sc)},
           "both_boltz1_and_boltz2_seeded": sum(s["boltz1"]["bad"] and s["boltz2_seeded_bad"] for s in sc),
           "boltz1_only": sum(s["boltz1"]["bad"] and not s["boltz2_seeded_bad"] for s in sc),
           "by_residue": by,
           "boltz1_term_range": [round(min(allterm), 3), round(max(allterm), 3)],
           "boltz1_ang_range": [round(min(allang), 1), round(max(allang), 1)],
           "clusters": len({s["cluster"] for s in sc}),
           "gpu_by_case": gpus, "gpu_counts": {g: list(gpus.values()).count(g) for g in set(gpus.values())},
           "attempts": {c: v.get("attempt") for c, v in RES.items() if c in CASES},
           "sites": sites}
    (ROOT / "data/v3/boltz1_subset_compare.json").write_text(json.dumps(out, indent=1))
    print(json.dumps({k: v for k, v in out.items() if k not in ("sites", "gpu_by_case", "attempts")}, indent=1))


if __name__ == "__main__":
    main()
```
