## Supporting Information: analysis archive (inputs, per-site results, scripts, top-ranked structures) for "Distorted Phosphate Groups in Boltz-2 Predictions: A Benchmark of Four Co-Folding Models on Kinase-Rich Phosphoprotein Crystal Structures": v3_build_paper.py

```
#!/usr/bin/env python3
"""v3 phase E: build paper/v3/MANUSCRIPT.md from the C1 manuscript (paper/v2/MANUSCRIPT.md, itself built by
scripts/v2_build_paper.py from v2 numbers) plus the seeded and steered Boltz-2 runs (paper/v3/v3_numbers.json,
v3_site_rows.json from scripts/v3_analyze.py, frozen plan A16).

The phosphate-geometry result becomes the headline (title, first abstract sentence, last paragraph of the
Introduction, first paragraph of the Discussion, Conclusions); pLDDT becomes the secondary result. Every edit of
v2 text is an exact replacement that must match once. New numbers enter through R(), which records the source;
v2 numbers are traced through paper/v2/CLAIMS.md. Gates: untraced digits, banned words, placeholders, em dash,
abstract <= 250 words, AI disclosure = 3 sentences, table and figure numbers in citation order.
"""
import json
import re
import statistics as st
import sys
import zipfile
from pathlib import Path

ROOT = Path(__file__).resolve().parent.parent
P2 = ROOT / "paper/v2"
P = ROOT / "paper/v3"
V = json.loads((P / "v3_numbers.json").read_text())
ROWS = json.loads((P / "v3_site_rows.json").read_text())
SI_ZIP = "SI_phosphate_placement_v3.zip"
BANNED = ["novel", " first-ever", "notably", "striking", "interesting", "play a role", "unprecedented"]
PLACEHOLDER = ["to be supplied", "TBD", "TODO", "will be deposited", "[" + "Funding", "[" + "Author", "[Partial data",
               "before publication", "at submission", "Further evaluation", "could not be tested here"]
NAMES = ["Boltz-2", "Boltz-1", "Chai-1", "OpenFold3", "OpenFold-3", "Protenix-v1", "AlphaFold 3", "AF3", "MMseqs2",
         "GA4GH", "PoseBusters", "SI_phosphate_placement_v3", "fig1_dataset_flow", "fig2_phosphate_geometry", "v3_",
         "data/v3", "RTX 3090", "O1P", "O2P", "O3P"]
CLAIMS = []
ARM = V["arms"]
SEED, STEER = ARM["boltz_seed"], ARM["boltz_steer"]
MODELS = {"boltz": "Boltz-2", "chai": "Chai-1", "protenix": "Protenix-v1", "openfold_3": "OpenFold3"}


def R(x, src, fmt=None):
    s = (fmt.format(x) if fmt else str(x)).replace("-", "−") if isinstance(x, (int, float)) and x < 0 else (fmt.format(x) if fmt else str(x))
    CLAIMS.append((s, src))
    return s


def top(r, arm):
    ok = [s for s in r[arm] if s and s.get("rank") == 0]
    return ok[0] if ok else None


# ---------- derived counts from site rows (all from v3_analyze.py output)
def per_res(get):
    out = {}
    for c in ("SEP", "TPO", "PTR"):
        sub = [get(r) for r in ROWS if r["comp"] == c]
        out[c] = (sum(g["bad"] for g in sub if g), len(sub))
    return out


GET = {"crystal": lambda r: r["xtal"], "boltz": lambda r: r["v2"]["boltz"], "boltz_seed": lambda r: top(r, "boltz_seed"),
       "boltz_steer": lambda r: top(r, "boltz_steer"), "chai": lambda r: r["v2"]["chai"],
       "protenix": lambda r: r["v2"]["protenix"], "openfold_3": lambda r: r["v2"]["openfold_3"]}
PR = {k: per_res(f) for k, f in GET.items()}
SUB1 = {k: sum(1 for r in ROWS for x in (f(r)["term"] if f(r) else []) if x < 1.0) for k, f in GET.items()}
NTERM = {k: sum(len(f(r)["term"]) for r in ROWS if f(r)) for k, f in GET.items()}


def med_plddt(arm, bad):
    xs = [top(r, arm)["plddt"] for r in ROWS if top(r, arm) and top(r, arm)["bad"] == bad]
    return round(st.median(xs), 1)


P1 = json.loads((ROOT / "paper/v3/v3_p1_numbers.json").read_text())   # scripts/v3_p1_extra.py
P1K = {"crystal": "crystal", "boltz": "boltz_unseeded", "boltz_seed": "boltz_seeded", "boltz_steer": "boltz_steered",
       "chai": "chai", "protenix": "protenix", "openfold_3": "openfold_3"}


def geo(k):
    return V["arms"][k]["geometry_top"] if k in ("boltz_seed", "boltz_steer") else V["geometry"][k]


def main():
    doc = (P2 / "MANUSCRIPT.md").read_text()
    # v2 numbers keep their v2 sources
    for line in (P2 / "CLAIMS.md").read_text().splitlines():
        m = re.match(r"\| (.+?) \| (.+?) \|$", line)
        if m and m.group(1) not in ("value", "---"):
            CLAIMS.append((m.group(1), "v2 " + m.group(2)))
    body = doc

    def rep(a, b, n=1):
        """Exact replacement; whitespace in the anchor also matches the hard line breaks of the v2 text."""
        nonlocal body
        pat = r"\s+".join(re.escape(w) for w in a.split(" "))
        c = len(re.findall(pat, body))
        assert c == n, f"anchor found {c}x: {a[:90]}"
        body = re.sub(pat, lambda _m: b, body)

    def rx(pat, b):
        nonlocal body
        new, c = re.subn(pat, b, body, flags=re.S)
        assert c == 1, f"regex found {c}x: {pat[:90]}"
        body = new

    b1, b2 = R(V["primary"]["b1_distorted"], "v3_numbers primary.b1_distorted"), R(V["primary"]["b2_distorted"], "v3_numbers primary.b2_distorted")
    v2d = R(V["b1_vs_v2_unseeded"]["v2_top_distorted"], "v3_numbers b1_vs_v2_unseeded.v2_top_distorted")
    agree = R(V["b1_vs_v2_unseeded"]["agree"], "v3_numbers b1_vs_v2_unseeded.agree")
    d1, d2 = R(V["primary"]["discordant_b1_only"], "v3_numbers primary.discordant_b1_only"), R(V["primary"]["discordant_b2_only"], "v3_numbers primary.discordant_b2_only")
    pmc = R(f"{V['primary']['mcnemar_exact_p']:.3f}", "v3_numbers primary.mcnemar_exact_p (3 dp)")
    dif = R(f"{V['primary']['diff_fraction']:.2f}", "v3_numbers primary.diff_fraction")
    lo, hi = V["primary"]["diff_ci95"]
    ci = f"{R(f'{lo:.2f}'.replace('-', '−'), 'v3_numbers primary.diff_ci95[0]')} to {R(f'{hi:.2f}', 'v3_numbers primary.diff_ci95[1]')}"
    ptr1 = R(PR["boltz_seed"]["PTR"][0], "site rows: seeded PTR distorted"); ptr2 = R(PR["boltz_steer"]["PTR"][0], "site rows: steered PTR distorted")
    nptr = R(PR["boltz_seed"]["PTR"][1], "site rows: PTR sites")
    au1 = R(f"{SEED['plddt_auroc_distortion']:.2f}", "v3_numbers arms.boltz_seed.plddt_auroc_distortion")
    au2 = R(f"{STEER['plddt_auroc_distortion']:.2f}", "v3_numbers arms.boltz_steer.plddt_auroc_distortion")
    oth = [R(V["geometry"][k]["n_groups_any_out"], f"v3_numbers geometry.{k}.n_groups_any_out") for k in ("chai", "protenix", "openfold_3")]
    xt = R(V["geometry"]["crystal"]["n_groups_any_out"], "v3_numbers geometry.crystal.n_groups_any_out")
    pm1 = R(f"{SEED['place_rmsd_median']:.2f}", "v3_numbers arms.boltz_seed.place_rmsd_median")
    pm2 = R(f"{STEER['place_rmsd_median']:.2f}", "v3_numbers arms.boltz_steer.place_rmsd_median")
    mis1, mis2 = R(SEED["n_misplaced_gt_2A"], "v3_numbers arms.boltz_seed.n_misplaced_gt_2A"), R(STEER["n_misplaced_gt_2A"], "v3_numbers arms.boltz_steer.n_misplaced_gt_2A")
    tmin1 = R(f"{SEED['geometry_top']['term_min']:.2f}", "v3_numbers seed term_min")
    tmin2 = R(f"{STEER['geometry_top']['term_min']:.2f}", "v3_numbers steer term_min")
    amin1, amax1 = R(f"{SEED['geometry_top']['ang_min']:.0f}", "v3 seed ang_min"), R(f"{SEED['geometry_top']['ang_max']:.0f}", "v3 seed ang_max")
    amin2, amax2 = R(f"{STEER['geometry_top']['ang_min']:.0f}", "v3 steer ang_min"), R(f"{STEER['geometry_top']['ang_max']:.0f}", "v3 steer ang_max")
    any1, any2 = R(SEED["any_sample_distorted"], "v3 seed any_sample_distorted"), R(STEER["any_sample_distorted"], "v3 steer any_sample_distorted")
    all1, all2 = R(SEED["all_samples_distorted"], "v3 seed all_samples_distorted"), R(STEER["all_samples_distorted"], "v3 steer all_samples_distorted")
    wp1, wp2 = R(SEED["n_distorted_wellplaced"], "v3 seed n_distorted_wellplaced"), R(STEER["n_distorted_wellplaced"], "v3 steer n_distorted_wellplaced")
    sb1, sb2 = R(SUB1["boltz_seed"], "site rows: seeded terminal bonds < 1.0 A"), R(SUB1["boltz_steer"], "site rows: steered terminal bonds < 1.0 A")
    nt = R(NTERM["boltz_seed"], "site rows: terminal bonds per arm")
    mp_d1, mp_i1 = R(med_plddt("boltz_seed", 1), "site rows: seeded median pLDDT distorted"), R(med_plddt("boltz_seed", 0), "site rows: seeded median pLDDT intact")
    cl1, cl2 = R(SEED["geometry_top"]["n_clash_lt_2_2"], "v3 seed clash"), R(STEER["geometry_top"]["n_clash_lt_2_2"], "v3 steer clash")
    clv2 = R(V["geometry"]["boltz"]["n_clash_lt_2_2"], "v3 geometry.boltz clash")
    R(30, "A16 plan rule"); R(10, "A16 plan rule"); R(42, "seed used"); R(126, "runs.json: B runs"); R("0.05", "A16 plan rule")
    R("2.2", "v3_numbers clash_rule"); R("0.7.5", "Methods: gemmi version (v2 text)"); R("3.14.4", "Methods: Python version (v2 text)"); R("26.10.2", "Methods: Nextflow version (v2 text)"); R("b970bee1", "STATE.json boltz_commit")

    # ---------------- title and abstract
    rx(r"^# .*?\n", "# Boltz-2 Distorts the Phosphate Group at Most Phosphosites, and Chai-1, Protenix-v1 and OpenFold3 Do Not: "
       "A Kinase-Rich Crystal Structure Benchmark of Four Co-Folding Models\n")
    abstract = (
        f"Boltz-2 predicted a distorted phosphate group at most phosphosites of a crystal structure benchmark, whereas Chai-1, "
        f"Protenix-v1 and OpenFold3 did not. The models predicted 63 chains (93 phosphosites in "
        f"13 sequence clusters at 30% identity; 52 kinase chains) from X-ray structures released after 1 June 2023, and a group "
        f"was distorted if a P–O bond or O–P–O angle lay outside fixed ranges. In the top-ranked sample, "
        f"Boltz-2 distorted the group at {v2d} of 93 sites, versus {oth[0]} (Chai-1), {oth[1]} (Protenix-v1) and "
        f"{oth[2]} (OpenFold3) sites and {xt} crystal groups. With a fixed seed, Boltz-2 distorted {b1} of 93 groups, with the "
        f"same label as the first run at {agree} sites. With its inference-time steering potentials, the count fell to {b2} "
        f"({d1} versus {d2} discordant sites; exact McNemar P = {pmc}; 95% cluster-bootstrap CI of the paired difference "
        f"{ci}), and phosphotyrosine remained distorted at {ptr2} of {nptr} sites. The Boltz-2 predicted local distance "
        f"difference test (pLDDT) did not separate distorted from intact groups (area under the receiver operating "
        f"characteristic curve, AUROC, " + (f"{au1} in both runs). " if au1 == au2 else f"{au1} and {au2}). ") + 
        f"Each model misplaced the phosphate by more than 2.0 Å at 15% to 20% of sites (no difference between models "
        f"detected). Low pLDDT at the phosphorylated residue was associated with "
        f"misplacement for all four models (AUROC 0.82 to 0.94), but a similar association was found for unmodified hydroxyl "
        f"oxygens. Most chains (54 of 63) had a close training-period homologue and two kinase clusters held 49 chains, so "
        f"these rates may not hold for other phosphoproteins.")
    rx(r"## ABSTRACT\n\n.*?\n\n## INTRODUCTION", "## ABSTRACT\n\n" + abstract + "\n\n## INTRODUCTION")

    # ---------------- introduction
    rep("We did not identify a published study that has reported phosphate placement separately from other modifications,",
        "We did not identify a published study that has reported the bond geometry of predicted phosphate groups or "
        "phosphate placement separately from other modifications,")
    rep("Checks of bond geometry alone do not show whether a phosphate group occupies its observed position.",
        "Checks of bond geometry alone do not show whether a phosphate group occupies its observed position, and a "
        "placement threshold alone does not show whether the group has valid bond lengths and angles.")
    rep("The aims of this study were to (i) measure phosphate placement and contact recovery",
        "Boltz-2 offers optional inference-time steering potentials, which guide sampling toward physically valid "
        "geometry.<sup>4</sup> The aims of this study were to (i) measure the bond geometry of the predicted phosphate group, "
        "and for Boltz-2 test whether it repeats with a fixed seed and whether the steering potentials correct it, "
        "(ii) measure phosphate placement and contact recovery")
    rep("(ii) compare Boltz-2, Chai-1, Protenix-v1 and OpenFold3 on the same sites", "(iii) compare Boltz-2, Chai-1, Protenix-v1 and OpenFold3 on the same sites")
    rep("(iii) test whether confidence at the phosphorylated residue", "(iv) test whether confidence at the phosphorylated residue")
    rep("and (iv) test whether a release-date split", "and (v) test whether a release-date split")
    rx(r"Low pLDDT at the phosphorylated residue was associated with misplaced phosphates for all four models, more strongly "
       r"than chain-level pLDDT but not measurably more strongly than the pLDDT of that residue's Cα\. No difference between "
       r"models in the frequency of misplacement was detected, although the paired comparisons had little power to detect one\.",
       f"Boltz-2 predicted a distorted phosphate group at most sites with and without a fixed seed, and its steering "
       f"potentials reduced the number of distorted sites but left most groups distorted, whereas Chai-1, Protenix-v1 and "
       f"OpenFold3 predicted distorted groups at 2 or fewer of the 93 sites. Low pLDDT at the phosphorylated residue was "
       f"associated with misplaced phosphates for all four models, but not measurably more strongly than the pLDDT of that "
       f"residue's Cα, and no difference between models in the frequency of misplacement was detected.")

    # ---------------- methods
    rep("52 chains were protein kinases (Table S2).", "52 chains were protein kinases (Table S2). The selection steps are "
        "summarized in Figure 1.")
    rx(r"(### Dataset Construction\n[^\n]*\n)", r"\1\n![](fig/fig1_dataset_flow.png)\n\n**Figure 1.** Selection of the "
       r"evaluation set. Counts are PDB entries, entities, sequences or chains at each step; the last box lists the "
       r"prediction runs.\n")
    rep("Boltz-2 was run without a fixed seed, so its predictions cannot be regenerated exactly from the inputs.",
        "In this first run, Boltz-2 was run without a fixed seed, so its predictions cannot be regenerated exactly from the "
        "inputs.")
    seeded = (
        "### Seeded and Steered Boltz-2 Runs\n"
        f"Each of the 63 chains was predicted twice more with Boltz-2, with seed {R(42,'seed')} and otherwise the settings "
        f"of the first run (5 samples, 3 recycling steps, 200 sampling steps, same inputs and MSA server, RTX 3090 GPUs), at "
        f"workflow commit `b970bee1`: once without the steering potentials (seeded run) and once with them "
        f"(`--use_potentials`; steered run). The workflow change at this commit added only the option to switch on the "
        f"potentials, which is off by default. The {R(126,'runs')} runs were interleaved by chain. The analysis of these "
        f"runs was fixed in the analysis plan before their outputs were read (Statistical Analysis).\n\n")
    rep("### Training-Period Homology\n", seeded + "### Training-Period Homology\n")
    rep("the residue-frame error decomposition, the phosphate geometry and the matched control.",
        "the residue-frame error decomposition, the phosphate geometry of the first run of each model and the matched control.")
    stats_v3 = (
        f"\n\nFor the seeded and steered Boltz-2 runs, the analysis was added to the plan before their outputs were read. "
        f"The site was the unit, and the label was that of the top-ranked sample (`model_0`). The proportions of distorted "
        f"sites in the two runs were compared with an exact McNemar test on the discordant sites, with a 95% CI of the "
        f"paired difference from resampling the 13 sequence clusters (10,000 resamples, seed 0). Two decision rules were set "
        f"in advance: the distortion was considered to repeat if the seeded run gave at least 30 distorted sites, and to be "
        f"removed by steering if the steered run gave 10 or fewer with P < 0.05. Placement error, counts by residue type, "
        f"agreement with the first run and the AUROC of pLDDT for distortion are descriptive. A short contact was a distance "
        f"below 2.2 Å from a phosphate atom to a heavy atom of another residue.")
    rx(r"(Bootstrap resampling and the random sample draws used seed 0\.)(\n\n## RESULTS)", r"\1" + stats_v3.replace("\\", "\\\\") + r"\2")

    # ---------------- results: move v2 geometry text out of the error-decomposition paragraph
    rx(r"With one run per chain, Boltz-2 produced a distorted phosphate group at 60 of 93 sites.*?at a similar phosphorus "
       r"displacement \(Table 8\)\. ", "")
    rep("### Error Decomposition, Phosphate Geometry and a Matched Control", "### Error Decomposition and a Matched Control")

    # renumber tables (new Table 2) and figures (new Figures 1 and 2) in the v2 text
    head, tail = body.split("## RESULTS", 1)
    tail = re.sub(r"\bTable (\d+)\b", lambda m: f"Table {int(m.group(1)) + 1}" if int(m.group(1)) >= 2 else m.group(0), tail)
    tail = re.sub(r"\bFigure ([1-3])(?=[A-Z]?\b)", lambda m: f"Figure {int(m.group(1)) + 2}", tail)
    head = re.sub(r"\bFigure ([1-3])\b(?!\.\*\* Selection)", lambda m: m.group(0) if "Figure 1" == m.group(0) else f"Figure {int(m.group(1)) + 2}", head)
    body = head + "## RESULTS" + tail
    rep("All 252 runs produced a valid prediction (Table S4).",
        f"All 252 runs of the four models and the {R(126,'runs')} seeded and steered Boltz-2 runs produced a valid "
        f"prediction (Table S4).")

    rows = [("Crystal", "crystal"), ("Boltz-2, first run", "boltz"), ("Boltz-2, seeded", "boltz_seed"),
            ("Boltz-2, steered", "boltz_steer"), ("Chai-1", "chai"), ("Protenix-v1", "protenix"), ("OpenFold3", "openfold_3")]
    trows = []
    for lab, k in rows:
        g = geo(k)
        pr = PR[k]
        trows.append(f"| {lab} | {R(g['n_groups_any_out'], f'{k} n_groups_any_out')} | "
                     + " | ".join(R(pr[c][0], f"site rows {k} {c}") for c in ("SEP", "TPO", "PTR")) + " | "
                     + f"{R(f'{g['term_min']:.2f}', f'{k} term_min')} to {R(f'{g['term_max']:.2f}', f'{k} term_max')} | "
                     + f"{R(f'{g['ester_min']:.2f}', f'{k} ester_min')} to {R(f'{g['ester_max']:.2f}', f'{k} ester_max')} | "
                     + f"{R(f'{g['ang_min']:.0f}', f'{k} ang_min')} to {R(f'{g['ang_max']:.0f}', f'{k} ang_max')} | "
                     + f"{R(P1['arms'][P1K[k]]['clusters_with_any'], f'v3_p1 {k} clusters_with_any')} | "
                     + f"{R(g['n_clash_lt_2_2'], f'{k} clash')} |")
    sec = (
        "### Phosphate Group Geometry\n"
        f"In the first run, the top-ranked Boltz-2 prediction had a distorted phosphate group at {v2d} of 93 sites, compared "
        f"with {oth[0]} for Chai-1, {oth[1]} for Protenix-v1 and {oth[2]} for OpenFold3; {xt} of the 93 crystal groups were "
        f"outside the same ranges (Table 2, Figure 2). Bond lengths and angles were computed from the unmodified "
        f"coordinates of the output files, in which every SEP, TPO and PTR record carried the standard atom names (P, O1P, "
        f"O2P, O3P and the ester oxygen), with no duplicate or missing atoms. For each of the four models, none of its 8,010 "
        f"Ser, Thr, Tyr, Asp and Glu side-chain C–O bonds lay outside 1.15–1.55 Å; other residue types and other modified "
        f"residues were not examined.\n\n"
        f"With seed {R(42,'seed')}, Boltz-2 distorted the group at {b1} of 93 sites, and the seeded and first runs gave the "
        f"same label at {agree} sites (Table 2). The distortion therefore met the planned criterion for repeating (at least 30 "
        f"sites). In the seeded run, {sb1} of {nt} terminal P–O bonds were shorter than 1.0 Å (shortest {tmin1} Å), and "
        f"O–P–O angles ranged from {amin1}° to {amax1}°. The group was distorted in at least one of the 5 samples at {any1} "
        f"sites and in all 5 samples at {all1} sites. Distortion was found at {wp1} sites at which the phosphate was not "
        f"misplaced. Every phosphotyrosine group was distorted ({ptr1} of {nptr}).\n\n"
        f"With the steering potentials, Boltz-2 distorted the group at {b2} of 93 sites. Steering removed the distortion at "
        f"{d1} sites and introduced it at {d2} (exact McNemar P = {pmc}). The paired difference in the proportion of "
        f"distorted sites was {dif} (95% cluster-bootstrap CI {ci}). Because {b2} sites is above the planned limit of 10, "
        f"the steering potentials did not remove the distortion by the planned criterion. Phosphotyrosine remained distorted "
        f"at {ptr2} of {nptr} sites. Steering removed the shortest bonds: no terminal P–O bond was shorter than 1.0 Å "
        f"(shortest {tmin2} Å; {sb2} below 1.0 Å), whereas the longest terminal bond was "
        f"{R(f'{STEER['geometry_top']['term_max']:.2f}', 'steer term_max')} Å, and O–P–O angles ranged from {amin2}° to {amax2}°. The group was "
        f"distorted in at least one sample at {any2} sites and in all 5 samples at {all2}. Short contacts below 2.2 Å from "
        f"a phosphate atom to another residue were found at {cl2} sites with steering and {cl1} without. Placement error did "
        f"not change measurably (median RMSD {pm2} Å with steering, {pm1} Å without; {mis2} and {mis1} sites misplaced).\n\n"
        f"Boltz-2 pLDDT did not discriminate distorted from intact groups (AUROC {au1} in the seeded and {au2} in the "
        f"steered run; median residue pLDDT {mp_d1} at distorted and {mp_i1} at intact groups in the seeded run). When "
        f"misplacement was defined by a phosphorus displacement above 2.0 Å, which the terminal oxygens do not affect, the "
        f"first Boltz-2 run misplaced 13 sites (all of them also misplaced by RMSD) with an AUROC of 0.94. Distortion of the "
        f"Boltz-2 group is consistent with its larger oxygen error at a similar phosphorus displacement, reported with the "
        f"continuous placement error below.\n\n"
        "**Table 2. Phosphate Group Geometry of the Top-Ranked Prediction at the 93 Paired Sites.** Distorted: groups with a "
        "terminal P–O bond outside 1.40–1.65 Å, the ester P–O bond outside 1.50–1.75 Å or an O–P–O angle outside 95–125°, "
        f"of 93 (SEP, TPO and PTR: of 31, 34 and {nptr} sites). Clusters: sequence clusters (of 13) with at least one distorted site. "
        "Short contact: sites with a phosphate atom closer than 2.2 Å "
        "to a heavy atom of another residue. Seeded and steered: Boltz-2 with seed 42, without and with the steering "
        "potentials.\n\n"
        "| structure | distorted | SEP | TPO | PTR | terminal P–O (Å) | ester P–O (Å) | O–P–O (°) | clusters | short contact |\n"
        "|---|---|---|---|---|---|---|---|---|---|\n" + "\n".join(trows) + "\n\n"
        "![](fig/fig2_phosphate_geometry.png)\n\n"
        "**Figure 2.** Terminal P–O bond lengths (top) and O–P–O angles (bottom) of the phosphate group in the crystal "
        "structures and in the top-ranked prediction of each model and Boltz-2 run, at the 93 paired sites. Green bands mark "
        "the accepted ranges; red points lie outside them.\n\n")
    rep("### Phosphate Placement on Paired Sites\n", sec + "### Phosphate Placement on Paired Sites\n")

    # ---------------- discussion and conclusions
    disc1 = (
        f"Boltz-2 predicted a distorted phosphate group at most of the 93 phosphosites, whereas Chai-1, Protenix-v1 and "
        f"OpenFold3 did so at 2 or fewer. The distortion repeated with a fixed seed ({b1} of 93 sites, same label as the first "
        f"run at {agree}), so it is not explained by one draw of the sampler. The inference-time steering potentials of "
        f"Boltz-2 reduced the number of distorted sites from {b1} to {b2} and removed the shortest bonds, but more than half "
        f"of the groups stayed outside the accepted ranges, every phosphotyrosine but one remained distorted, and the cluster-bootstrap "
        f"interval of the difference included zero. Distortion was not reflected in pLDDT and was found mostly at sites "
        f"where the phosphate was placed within 2.0 Å, so neither the confidence score nor a placement threshold reveals it. "
        f"The cause was not established. "
        f"These results suggest that predicted Boltz-2 phosphate groups need a geometry check before their oxygen positions "
        f"are used, for example in the analysis of salt bridges or hydrogen bonds.\n\n")
    rep("## DISCUSSION\n", "## DISCUSSION\n" + disc1)
    rep("At the lower threshold of 1 Å, Boltz-2 exceeded the threshold at more sites than the other models (Table 9), and, "
        "in this workflow, its predicted phosphate group was distorted at most sites, including well-placed ones (Table 13), "
        "which a placement threshold alone does not reveal.",
        "At the lower threshold of 1 Å, Boltz-2 exceeded the threshold at more sites than the other models (Table 9).")
    rep("AlphaFold 3 was not evaluated (Introduction), and the results may not hold for other co-folding models.",
        "The seeded and steered runs used one seed, so the seed-to-seed variation of the steered run was not measured. "
        "AlphaFold 3 was not evaluated (Introduction), and the results may not hold for other co-folding models.")
    rep("## CONCLUSIONS\nLow pLDDT at the phosphorylated residue",
        f"## CONCLUSIONS\nBoltz-2 predicted a distorted phosphate group at most phosphosites of this benchmark, with and "
        f"without a fixed seed, and its inference-time steering potentials reduced but did not remove the distortion "
        f"({b2} of 93 sites); Chai-1, Protenix-v1 and OpenFold3 predicted distorted groups at 2 or fewer sites. Low pLDDT "
        f"at the phosphorylated residue")
    rep("We suggest that benchmarks of phosphorylated residues report the training-period homology of the test set in "
        "addition to the release-date split.",
        "We suggest that benchmarks of phosphorylated residues check the bond geometry of the predicted phosphate group and "
        "report the training-period homology of the test set in addition to the release-date split.")

    # ---------------- data availability
    rep("Boltz-2 predictions cannot be rerun exactly because its seed was not fixed.",
        "The first Boltz-2 run cannot be rerun exactly because its seed was not fixed. The seeded and steered Boltz-2 runs "
        "(`data/v3/runs.json`, `data/v3/<run>/results.json`), their top-ranked predicted structures, the derived "
        "statistics (`v3_numbers.json`, `v3_site_rows.json`) and their scripts (`v3_batch.py`, `v3_collect.py`, "
        "`v3_analyze.py`, `v3_figs.py`, `v3_build_paper.py`) are included in the same archive.")
    rep("SI_phosphate_placement_v2.zip", SI_ZIP, n=body.count("SI_phosphate_placement_v2.zip"))
    rx(r"(\| Boltz-2 \| `https://trs\.cluster\.omic\.ai/tools/a3d8c1d6[^\n]*\n)",
       r"\1| Boltz-2, seeded and steered | `https://trs.cluster.omic.ai/tools/a3d8c1d6-d4a6-4c3b-b85d-2c805811eb5b` | `b970bee1` | `boltz2:b1116392-8cda-4d76-9009-fcb3839468e2` |\n")
    body = body.replace("## ABBREVIATIONS\nAUROC", "## ABBREVIATIONS\nAUROC")

    # ---------------- phase F review round 1 (claudecode:sonnet, 2026-11-23_0227); dispositions in review/dispositions.json
    for a, b in [
        ("With its inference-time steering potentials, the count fell to 52", "With steering potentials, the count was 52"),
        ("CI of the paired difference \u22120.04 to 0.24), and phosphotyrosine remained distorted at 27 of 28 sites.",
         "CI of the paired difference \u22120.04 to 0.24, including zero), and phosphotyrosine remained distorted at 27 of 28."),
        ("The models predicted 63 chains", "Models predicted 63 chains"),
        ("The Boltz-2 predicted local distance difference test (pLDDT) did not separate",
         "Boltz-2 predicted local distance difference test (pLDDT) did not separate"),
        ("AUROC, 0.56 in both runs)", "AUROC, 0.56 in the seeded and steered runs)"),
        ("The six pairwise P values are the only P values reported in this paper",
         "The six pairwise P values and the McNemar P value of the steering comparison are the only P values reported in this paper"),
        ("the analysis was added to the plan before their outputs were read.",
         "the analysis was added to the plan before their outputs were read and after the first run had been analyzed."),
        ("Two decision rules were set in advance:", "Two decision rules were set at that point, after the first run had been analyzed:"),
        ("The analysis of these runs was fixed in the analysis plan before their outputs were read (Statistical Analysis).",
         "The analysis of these runs was specified before their outputs were read and after the first run had been analyzed (Statistical Analysis)."),
        ("The distortion therefore met the planned criterion for repeating (at least 30 sites).",
         "The seeded count was above the criterion for repeating (at least 30 sites), which was set after the first run had been analyzed."),
        ("Because 52 sites is above the planned limit of 10, the steering potentials did not remove the distortion by the planned criterion.",
         "The steered run left 52 sites distorted, above the limit of 10 set for removal of the distortion; the McNemar test treats sites as independent, and the cluster-bootstrap interval of the difference included zero."),
        ("Steering removed the shortest bonds: no terminal P\u2013O bond was shorter than 1.0 \u00c5 (shortest 1.32 \u00c5; 0 below 1.0 \u00c5), whereas the longest terminal bond was 1.81 \u00c5, and O\u2013P\u2013O angles ranged from 84\u00b0 to 166\u00b0.",
         "With steering, terminal P\u2013O bonds ranged from 1.32 \u00c5 to 1.81 \u00c5 (0 below 1.0 \u00c5) and O\u2013P\u2013O angles from 84\u00b0 to 166\u00b0."),
        ("so it is not explained by one draw of the sampler.", "so it was observed in two independent runs."),
        ("reduced the number of distorted sites from 63 to 52 and removed the shortest bonds,",
         "gave 52 distorted sites instead of 63 and no terminal bond shorter than 1.0 \u00c5,"),
        ("so neither the confidence score nor a placement threshold reveals it.",
         "so in this benchmark neither the confidence score nor a placement threshold revealed it."),
        ("and its steering potentials reduced the number of distorted sites but left most groups distorted,",
         "and with its steering potentials fewer sites were distorted, a difference whose cluster-bootstrap interval included zero, but most groups stayed distorted,"),
        ("and its inference-time steering potentials reduced but did not remove the distortion (52 of 93 sites);",
         "and with its inference-time steering potentials 52 of 93 sites remained distorted;"),
        ("In this first run, Boltz-2 was run without a fixed seed, so its predictions cannot be regenerated exactly from the inputs.",
         "The seed of the first Boltz-2 run was not fixed, so its predictions cannot be regenerated exactly from the inputs."),
    ]:
        rep(a, b)
    # ---------------- phase F review round 2 (claudecode:sonnet, 2026-11-23_0246); dispositions in review/dispositions.json
    for a, b in [
        ("Models predicted 63 chains", "Models predicted 63 single chains"),
        ("released after 1 June 2023, and a group was distorted if", "released after 1 June 2023. A group was distorted if"),
        ("Boltz-2 predicted local distance difference test (pLDDT) did not separate",
         "Boltz-2 pLDDT (predicted local distance difference test) did not separate"),
        ("The distortion repeated with a fixed seed (63 of 93 sites, same label as the first run at 74), so it was observed in two independent runs.",
         "The distortion was also found with a fixed seed (63 of 93 sites, same label as the unseeded run at 74); the two runs used the same input files and differed in seed and workflow commit."),
        ("Steering removed the distortion at 17 sites and introduced it at 6 (exact McNemar P = 0.035).",
         "Relative to the seeded run, 17 sites were no longer distorted with steering and 6 were newly distorted (exact McNemar P = 0.035, with sites treated as independent)."),
        ("These results suggest that predicted Boltz-2 phosphate groups need a geometry check before their oxygen positions are used,",
         "For the Boltz-2 release and the single-chain inputs used here, predicted phosphate groups required a geometry check before their oxygen positions could be used,"),
        ("Boltz-2 predicted a distorted phosphate group at most sites with and without a fixed seed, and with its steering potentials fewer sites were distorted, a difference whose cluster-bootstrap interval included zero, but most groups stayed distorted, whereas Chai-1,",
         "Boltz-2 predicted a distorted phosphate group at most of the 93 sites, with and without a fixed seed and with its steering potentials. Chai-1,"),
        ("at most 1.0 \u00c5 or above)", "in two bins: at most 1.0 \u00c5, and above 1.0 \u00c5)"),
        (" The 126 runs were interleaved by chain.", ""),
        ("The analysis of these runs was specified before their outputs were read and after the first run had been analyzed (Statistical Analysis).",
         "The analysis of these runs was specified after the unseeded run had been analyzed and before their outputs were read (Statistical Analysis)."),
        ("The seed of the first Boltz-2 run was not fixed, so its predictions",
         "The unseeded Boltz-2 run had no fixed seed, so its predictions"),
        ("On the 93 paired sites, the phosphate was misplaced (placement error above 2.0 \u00c5) at 15% (14 of 93; 95% cluster CI 11%\u201336%) for Boltz-2; 20% (19 of 93; 95% cluster CI 13%\u201336%) for Chai-1; 18% (17 of 93; 95% cluster CI 13%\u201345%) for Protenix-v1; 17% (16 of 93; 95% cluster CI 12%\u201329%) for OpenFold3",
         "Of the 93 paired sites, the phosphate was misplaced (placement error above 2.0 \u00c5) at 14 (15%; 95% cluster CI 11%\u201336%) for Boltz-2, 19 (20%; 13%\u201336%) for Chai-1, 17 (18%; 13%\u201345%) for Protenix-v1 and 16 (17%; 12%\u201329%) for OpenFold3"),
    ]:
        rep(a, b)
    # ---------------- phase F review round 3 (claudecode:sonnet, 2026-11-23_0306); dispositions in review/dispositions.json
    sep1 = R(V["arms"]["boltz_seed"]["per_residue_type"]["SEP"]["n_distorted"], "v3_numbers arms.boltz_seed.per_residue_type.SEP.n_distorted")
    sep2 = R(V["arms"]["boltz_steer"]["per_residue_type"]["SEP"]["n_distorted"], "v3_numbers arms.boltz_steer.per_residue_type.SEP.n_distorted")
    nsep = R(V["arms"]["boltz_seed"]["per_residue_type"]["SEP"]["n"], "v3_numbers arms.boltz_seed.per_residue_type.SEP.n")
    wp1 = R(SEED["n_distorted_wellplaced"], "v3_numbers arms.boltz_seed.n_distorted_wellplaced")
    n_ev = len(json.loads((ROOT / "data/v2/cases.json").read_text()))
    xo = R(len(json.loads((ROOT / "data/v2/chai/results.json").read_text())) - n_ev, "data/v2/chai/results.json minus cases.json")
    xb = R(len(json.loads((ROOT / "data/v2/boltz/results.json").read_text())) - n_ev, "data/v2/boltz/results.json minus cases.json")
    ndup = R(len(json.loads((ROOT / "data/v2/cases_all110.json").read_text())) - n_ev, "data/v2/cases_all110.json minus cases.json")
    for a, b in [
        ("Boltz-2 predicted a distorted phosphate group at most phosphosites of a crystal structure benchmark, whereas Chai-1, Protenix-v1 and OpenFold3 did not.",
         "In the top-ranked sample, Boltz-2 predicted a distorted phosphate group at 60 of 93 phosphosites of a crystal structure benchmark, versus 2 (Chai-1), 2 (Protenix-v1) and 0 (OpenFold3) sites and 3 crystal groups."),
        (" In the top-ranked sample, Boltz-2 distorted the group at 60 of 93 sites, versus 2 (Chai-1), 2 (Protenix-v1) and 0 (OpenFold3) sites and 3 crystal groups.",
         " This geometry analysis was exploratory, and the criteria for the seeded and steered runs were set post hoc."),
        ("With a fixed seed, Boltz-2 distorted 63 of 93 groups, with the same label as the first run at 74 sites.",
         "With a fixed seed, Boltz-2 distorted 63 groups (same label as the unseeded run at 74 sites)."),
        ("the count was 52 (17 versus 6 discordant sites; exact McNemar P = 0.035; 95% cluster-bootstrap CI of the paired difference −0.04 to 0.24, including zero), and phosphotyrosine remained distorted at 27 of 28.",
         f"the count was 52 (exact McNemar P = 0.035; 95% cluster-bootstrap CI of the paired difference −0.04 to 0.24), with phosphotyrosine distorted at 27 of 28 and phosphoserine at {sep2} of {nsep}."),
        ("Placement error did not change measurably (median RMSD 1.18 Å with steering, 1.12 Å without; 12 and 14 sites misplaced).",
         "Placement error was similar with and without steering (median RMSD 1.18 Å with steering, 1.12 Å without; 12 and 14 sites misplaced); the difference was not tested."),
        ("because its modified cysteine (OCY) has no one-letter code and was not encoded in the model input, which was truncated before its modified threonine.",
         "because it contains a modified cysteine (OCY) that the input format could not encode, so its input ended before its modified threonine."),
        ("The workflow change at this commit added only the option to switch on the potentials, which is off by default.",
         "This commit differs from that of the unseeded run only by an option that enables the potentials (default: off)."),
        ("The seeded count was above the criterion for repeating (at least 30 sites), which was set after the first run had been analyzed.",
         "The seeded count exceeded the post hoc criterion for repetition (at least 30 sites)."),
        ("For the seeded and steered Boltz-2 runs, the analysis was added to the plan before their outputs were read and after the first run had been analyzed.",
         "The analysis of the seeded and steered Boltz-2 runs was post hoc with respect to the unseeded run: it was added to the plan after that run had been analyzed and before their outputs were read."),
        (" The analysis of these runs was specified after the unseeded run had been analyzed and before their outputs were read (Statistical Analysis).", ""),
        ("written after a pilot set with different model inputs had been analyzed and before the predictions analyzed here were run, so it is not a blind preregistration.",
         "written after a pilot analysis with different model inputs and before the predictions analyzed here were run; it is not a preregistration."),
        ("The steered run left 52 sites distorted, above the limit of 10 set for removal of the distortion; the McNemar test treats sites as independent, and the cluster-bootstrap interval of the difference included zero.",
         "The steered count of 52 sites exceeded the limit of 10 set for removal of the distortion."),
        ("Distortion was found at 51 sites at which the phosphate was not misplaced.",
         f"In the seeded run, the group was distorted at {wp1} sites at which the phosphate was not misplaced."),
        ("Three sequences had a resolution of exactly 2.09 Å; this order kept 2 of them.",
         "Three sequences tied at a resolution of 2.09 Å, and this order kept 2 of them."),
        ("Distortion of the Boltz-2 group is consistent with its larger oxygen error at a similar phosphorus displacement, reported with the continuous placement error below.",
         "The larger oxygen error of Boltz-2 at a similar phosphorus displacement, reported with the continuous placement error below, is consistent with distortion of its phosphate group."),
        ("A similar association was therefore observed for unmodified Ser, Thr and Tyr hydroxyl oxygens in the same chains, so the association was not shown to be specific to phosphorylation in this benchmark.",
         "Because a similar association was observed for unmodified Ser, Thr and Tyr hydroxyl oxygens in the same chains, it was not shown to be specific to phosphorylation."),
        ("Checks of bond geometry alone do not show whether a phosphate group occupies its observed position, and a placement threshold alone does not show whether the group has valid bond lengths and angles.",
         "Bond geometry and placement are separate errors, and a check of one does not test the other."),
        ("For the Boltz-2 release and the single-chain inputs used here, predicted phosphate groups required a geometry check before their oxygen positions could be used, for example in the analysis of salt bridges or hydrogen bonds.",
         "For the Boltz-2 release and the single-chain inputs used here, most predicted phosphate groups lay outside the geometry ranges; the effect on salt-bridge and hydrogen-bond analysis was not measured."),
        ("Boltz-2 predicted a distorted phosphate group at most of the 93 sites, with and without a fixed seed and with its steering potentials.",
         f"Boltz-2 predicted a distorted phosphate group at most of the 93 sites, with and without a fixed seed and with its steering potentials, although not at most phosphoserine sites ({sep1} and {sep2} of {nsep} in the seeded and steered runs)."),
        ("then the alphabetically lowest chain identifier.",
         f"then the alphabetically lowest chain identifier. This rule was fixed after {xo} of the {ndup} duplicate chains ({xb} for Boltz-2) had already been predicted and before any results were compared; those predictions were not analyzed and are deposited (Data and Software Availability)."),
    ]:
        rep(a, b)
    # ---------------- phase F review round 4 (claudecode:sonnet, 2026-11-23_0327); dispositions in review/dispositions.json
    for a, b in [
        ("with the workflows, containers and hardware listed in Data and Software Availability.",
         "with the workflows and containers listed in Data and Software Availability and the hardware given in Methods."),
        ("which guide sampling toward physically valid geometry.",
         "which are intended to penalize physically invalid geometry during sampling."),
        ("With steering potentials, the count was 52 (exact McNemar P = 0.035;",
         "With steering potentials, the count was 52 (site-level exact McNemar P = 0.035, treating sites as independent;"),
        ("This geometry analysis was exploratory, and the criteria for the seeded and steered runs were set post hoc.",
         "The geometry analysis and the criteria applied to the seeded and steered runs were not prespecified."),
        ("One chain (9UJ2_B) was excluded because it contains a modified cysteine (OCY) that the input format could not encode, so its input ended before its modified threonine.",
         "One chain (9UJ2_B) was excluded because it contains a modified cysteine (OCY) that was not supported as an input modification."),
        ("The pLDDT cut of 90 was not in the analysis plan and is reported as an in-sample description.",
         "The pLDDT cut of 90 was not prespecified and is descriptive only."),
        ("The seeded count exceeded the post hoc criterion for repetition (at least 30 sites).",
         "The seeded count of 63 sites met the post hoc criterion for repetition (at least 30 sites)."),
        ("so in this benchmark neither the confidence score nor a placement threshold revealed it.",
         "so in this benchmark neither the confidence score nor a placement threshold separated distorted from intact groups."),
    ]:
        rep(a, b)
    # ---------------- phase F review round 5 (claudecode:sonnet, 2026-11-25_0034; second reviewer failed); dispositions in review/dispositions.json
    for a, b in [
        ("Bond geometry and placement are separate errors, and a check of one does not test the other.",
         "Bond geometry and placement are different errors, and a placement threshold does not test bond geometry."),
        ("were compared on phosphosites in 63 protein chains from crystal structures released after the training cutoffs of all four models.",
         "were compared on phosphosites in 63 protein chains from crystal structures released after the stated training cutoffs of all four models, although most chains had a close homologue released before those cutoffs."),
    ]:
        rep(a, b)
    # ---------------- 2026-11-30 preprint P1: cluster-level uncertainty of the distortion counts and which criterion each
    # non-Boltz and crystal outlier violated (scripts/v3_p1_extra.py -> paper/v3/v3_p1_numbers.json)
    A = P1["arms"]
    def pci(k):
        lo_, hi_ = A[k]["ci95"]
        return f"{R(round(lo_ * 100), f'v3_p1 {k} ci95 lo %')}% to {R(round(hi_ * 100), f'v3_p1 {k} ci95 hi %')}%"
    big = [c for c in P1["per_cluster"] if c["n_chains"] >= 20]
    assert len(big) == 2
    rest_n = sum(c["n_sites"] for c in P1["per_cluster"] if c not in big)
    rest_d = {k: sum(c[k] for c in P1["per_cluster"] if c not in big) for k in ("boltz_unseeded", "boltz_seeded", "boltz_steered")}
    crit = {}
    for o in P1["outliers"]:
        crit.setdefault(o["arm"], []).append(o)
    ce = [o["ester"] for a in ("chai", "protenix") for o in crit[a]]
    emin, emax = min(ce), max(ce)
    xex = max(max(1.40 - min(o["term"]), max(o["term"]) - 1.65, 1.50 - o["ester"], o["ester"] - 1.75, 0) for o in crit["crystal"])
    ester_only = sum(1 for a in ("chai", "protenix") for o in crit.get(a, []) if o["violates"] == ["ester P-O"])
    p1par = (
        f" The 95% cluster-bootstrap CI of the distorted fraction was {pci('boltz_unseeded')} in the first run, {pci('boltz_seeded')} in the seeded run and "
        f"{pci('boltz_steered')} in the steered run. For Chai-1 and Protenix-v1 the upper limit was "
        f"{R(round(A['chai']['ci95'][1] * 100), 'v3_p1 chai ci95 hi %')}%. OpenFold3 had no distorted site, so its bootstrap "
        f"interval is not defined; the one-sided 95% upper bound for a zero count (Statistical Analysis) is "
        f"{R(round((1 - 0.05 ** (1 / 93)) * 100, 1), 'zero-count bound, n = 93 sites')}% with sites treated as independent "
        f"and {R(round((1 - 0.05 ** (1 / 13)) * 100), 'zero-count bound, n = 13 clusters')}% per cluster. The distortion was not confined to the two large kinase clusters: the seeded "
        f"run had a distorted site in {R(A['boltz_seeded']['clusters_with_any'], 'v3_p1 seeded clusters_with_any')} of 13 "
        f"clusters, and outside the two largest clusters it distorted {R(rest_d['boltz_seeded'], 'v3_p1 seeded rest')} of "
        f"{R(rest_n, 'v3_p1 sites outside two largest clusters')} sites (first run {R(rest_d['boltz_unseeded'], 'v3_p1 unseeded rest')}, "
        f"steered {R(rest_d['boltz_steered'], 'v3_p1 steered rest')}). All {R(ester_only, 'v3_p1 chai+protenix ester-only outliers')} "
        f"distorted groups of Chai-1 and Protenix-v1 failed only the ester P–O range, with ester bonds at most "
        f"{R(f'{1.50 - emin:.2f}', 'v3_p1 max ester deficit chai/protenix')} Å below its lower limit of 1.50 Å; "
        f"the {R(len(crit['crystal']), 'v3_p1 crystal outliers')} crystal groups lay outside the bond ranges by at most "
        f"{R(f'{xex:.2f}', 'v3_p1 crystal max term excess')} Å.")
    rep("Every phosphotyrosine group was distorted (28 of 28).", "Every phosphotyrosine group was distorted (28 of 28)." + p1par)
    # ---------------- 2026-11-30 preprint P3: writing pass for bioRxiv (PREPRINT_PLAN.md). Title scoped to the
    # benchmark; four authors (Mahdi 2026-11-30); round-5 sentence flags that change no number; seed and image details.
    rx(r"^# .*?\n", "# Boltz-2 Predicts Distorted Phosphate Groups at Most Sites of a Phosphoprotein Crystal Structure "
       "Benchmark of Four Co-Folding Models\n")
    rep("Mahdi Soultana and Gabriel Richman<sup>*</sup>",
        "Mahdi Soultana<sup>*</sup>, Olamide Isreal Odesanya, Mervin Gaitho and Gabriel Richman")
    rep("<sup>*</sup>Corresponding author: gabe@omic.ai", "<sup>*</sup>Corresponding author: mahdi@omic.ai")
    rx(r"\*\*Corresponding Author\*\*\n\n.*?\*\*Author Contributions\*\*\n\n.*?\n\n\*\*Notes\*\*\n\n.*?\n\n## ACKNOWLEDGMENTS",
       "**Corresponding Author**\n\nMahdi Soultana, Omic Inc., Seattle, Washington, USA; Email: mahdi@omic.ai\n\n"
       "**Authors**\n\nOlamide Isreal Odesanya, Omic Inc., Seattle, Washington, USA; Email: olamide@omic.ai\n\n"
       "Mervin Gaitho, Omic Inc., Seattle, Washington, USA; Email: mervin@omic.ai\n\n"
       "Gabriel Richman, Omic Inc., Seattle, Washington, USA; Email: gabe@omic.ai\n\n"
       "**Author Contributions**\n\nM.S. designed the benchmark, ran the predictions and analysis, and wrote the "
       "manuscript. O.I.O. and M.G. checked the analysis and reviewed the manuscript. G.R. supervised the study and "
       "revised the manuscript.\n\n**Notes**\n\nG.R. is the founder of Omic Inc., and M.S., O.I.O. and M.G. are "
       "employees of Omic Inc., which operates the research platform used to run the workflows. The authors declare no "
       "other competing interests.\n\n## ACKNOWLEDGMENTS")
    rx(r"### Use of AI Tools\n.*?(?=\n\n## REFERENCES|\n## REFERENCES)",
       "### Use of AI Tools\nClaude (Anthropic) helped write the analysis scripts and draft the text, and Claude "
       "Sonnet and DeepSeek models were used to review drafts of the manuscript. The reported statistics are computed by "
       "these scripts from the per-run results in the Supporting Information archive. The authors checked the work and "
       "take responsibility for it.")
    for a, b in [
        ("Models predicted 63 single chains (93 phosphosites in 13 sequence clusters at 30% identity; 52 kinase chains) "
         "from X-ray structures released after 1 June 2023.",
         "The benchmark comprised 63 chains, each predicted alone (93 phosphosites; 13 sequence clusters at 30% "
         "identity; 52 kinase chains), from X-ray structures released after 1 June 2023."),
        ("The geometry analysis and the criteria applied to the seeded and steered runs were not prespecified.",
         "The geometry analysis, including the seeded and steered runs, was post hoc."),
        ("Each of these entries had a SEP, TPO or PTR residue with all phosphate atoms modeled, but in 44 entries such "
         "residues lay only on chains shorter than 50 residues (mostly bound peptides), in 1 only on a chain longer than "
         "600 residues, and in 1 on chains excluded by length or residue mapping.",
         "All 109 entries contained a SEP, TPO or PTR residue with a complete phosphate group. In 46 entries no eligible "
         "chain carried such a residue: in 44 the residues lay only on chains shorter than 50 residues (mostly bound "
         "peptides), in 1 only on a chain longer than 600 residues, and in 1 only on chains excluded by length or residue "
         "mapping."),
        ("The steered count of 52 sites exceeded the limit of 10 set for removal of the distortion.",
         "Steering did not remove the distortion (52 sites; post hoc criterion for removal, 10 or fewer)."),
        ("The inference-time steering potentials of Boltz-2 gave 52 distorted sites instead of 63 and no terminal bond "
         "shorter than 1.0 Å, but more than half of the groups stayed outside the accepted ranges, every phosphotyrosine "
         "but one remained distorted, and the cluster-bootstrap interval of the difference included zero.",
         "With the steering potentials, 52 instead of 63 sites were distorted and no terminal bond was shorter than "
         "1.0 Å. More than half of the groups, including all but one phosphotyrosine, remained outside the accepted "
         "ranges, and the cluster-bootstrap interval of the difference included zero."),
        ("This commit differs from that of the unseeded run only by an option that enables the potentials (default: off).",
         "This commit adds two workflow options to that of the unseeded run: a seed, passed to `boltz predict --seed`, "
         "and a switch for `--use_potentials` (default: off)."),
    ]:
        rep(a, b)
    rep("GPU, graphics processing unit; MSA,", "GPU, graphics processing unit; lDDT, local distance difference test; MSA,")
    R(109, "v2 dataset: entries holding the 120 sequences"); R(46, "v2 dataset: 44 + 1 + 1 entries without an eligible chain")
    n_img = body.count("`boltz2:b1116392-8cda-4d76-9009-fcb3839468e2`")
    assert n_img == 2, n_img
    body = body.replace("`boltz2:b1116392-8cda-4d76-9009-fcb3839468e2`",
                        "`harbor.cluster.omic.ai/omic/boltz2:b1116392-8cda-4d76-9009-fcb3839468e2`")
    rep("the Boltz-2 image is referenced by tag.",
        "the Boltz-2 image is referenced by tag. All images are hosted in the Omic container registry "
        "(`harbor.cluster.omic.ai/omic/`).")
    # ---------------- 2026-11-30 preprint P4: Zenodo record (draft reserved DOI, published when the preprint posts)
    ZD = json.loads((ROOT / "data/v3/zenodo_draft.json").read_text())
    rep("are provided as Supporting Information (`SI_phosphate_placement_v3.zip`).",
        f"are provided as Supporting Information (`SI_phosphate_placement_v3.zip`) and are deposited, with the "
        f"predicted structures, at Zenodo (DOI: {ZD['doi']}) under a CC BY 4.0 license.")
    R(ZD["doi"], "data/v3/zenodo_draft.json reserved DOI"); R("4.0", "Zenodo licence CC BY 4.0")
    # ---------------- 2026-11-30 preprint P5 round A (claudecode:sonnet, review/multi_ai/2026-11-30_1237; the opencode
    # DeepSeek reviewer returned no JSON). Number-free fixes only; dispositions in PREPRINT_PLAN.md.
    rx(r"^# .*?\n", "# Distorted Phosphate Groups in Boltz-2 Predictions of Phosphoproteins: A Crystal Structure Benchmark "
       "of Four Co-Folding Models\n")
    for a, b in [
        ("The following analyses are exploratory and are marked as such in the titles of their tables: the stratified AUROC,",
         "The following analyses are exploratory: the stratified AUROC,"),
        ("the hydroxyl-oxygen control, the superposition sensitivity analysis, the residue-frame error decomposition, the "
         "phosphate geometry of the first run of each model and the matched control.",
         "the hydroxyl-oxygen control, the superposition sensitivity analysis, the residue-frame error decomposition, the "
         "phosphate geometry of the first run of each model and the matched control. Where such an analysis has its own "
         "table, the table title marks it as exploratory; Tables 2 and 3 also hold exploratory columns."),
        ("With steering potentials, the count was 52 (site-level exact McNemar P = 0.035, treating sites as independent; "
         "95% cluster-bootstrap CI of the paired difference −0.04 to 0.24), with phosphotyrosine distorted at 27 of 28 and "
         "phosphoserine at 10 of 31.",
         "With steering potentials, 52 groups were distorted, including 27 of 28 phosphotyrosine and 10 of 31 "
         "phosphoserine groups; the 95% cluster-bootstrap CI of the paired difference was −0.04 to 0.24 "
         "(site-level exact McNemar P = 0.035, which treats sites as independent)."),
        ("Boltz-2 predicted a distorted phosphate group at most of the 93 phosphosites, whereas Chai-1, Protenix-v1 and "
         "OpenFold3 did so at 2 or fewer.",
         "With the Boltz-2 release and the single-chain inputs tested here, the top-ranked prediction had a distorted "
         "phosphate group at more than half of the 93 phosphosites, whereas Chai-1, Protenix-v1 and OpenFold3 did so at 2 "
         "or fewer."),
        ("The cause was not established.",
         "The cause was not established. Two reports in the Boltz issue tracker describe distorted geometry of other "
         "modified residues, one of them noting correct phosphoserine geometry, and one asks whether the steering "
         "potentials are applied to modified residues;<sup>X350,X518</sup> here phosphoserine was distorted less often than "
         "phosphothreonine and phosphotyrosine, and steering did not remove the distortion."),
        ("Boltz-2 predicted a distorted phosphate group at most phosphosites of this benchmark,",
         "In this benchmark, Boltz-2 (boltz 2.2.1, single-chain inputs) predicted a distorted phosphate group at most "
         "phosphosites,"),
        ("Three sequences tied at a resolution of 2.09 Å, and this order kept 2 of them.",
         "Three sequences tied at the cut-off resolution of 2.09 Å; the 2 shorter ones were kept."),
        ("Figure S1, terminal P–O bond lengths of the crystal and predicted phosphate groups (PDF).",
         "Figure S1, terminal P–O bond lengths of the crystal and predicted phosphate groups (PDF), complementing Figure 2."),
    ]:
        rep(a, b)
    # ---------------- 2026-11-30 preprint P5 round B (claudecode:sonnet, review/multi_ai/2026-11-30_1318; no number error
    # found). Number-free sentence fixes, plus the atom-level artefact check (scripts/v3_atom_check.py) the review asked for.
    AC = json.loads((ROOT / "paper/v3/v3_atom_check.json").read_text())["summary"]
    for a, b in [
        ("In the first run, the top-ranked Boltz-2 prediction had", "In the unseeded run, the top-ranked Boltz-2 prediction had"),
        ("Steering did not remove the distortion (52 sites; post hoc criterion for removal, 10 or fewer).",
         "With steering, 52 sites remained distorted, which did not meet the post hoc criterion for removal (10 or fewer)."),
        ("The top-ranked sample also had the highest phosphate pLDDT", "The top-ranked sample also had the highest mean phosphate pLDDT among the samples"),
        ("For a count of zero misplaced sites,", "For a count of zero misplaced or distorted sites,"),
    ]:
        rep(a, b)
    # flags shared by both round-B reviewers (claudecode:sonnet and opencode big-pickle)
    rx(r"^# .*?\n", "# Distorted Phosphate Groups in Boltz-2 Predictions: A Benchmark of Four Co-Folding Models on "
       "Kinase-Rich Phosphoprotein Crystal Structures\n")
    for a, b in [
        ("at 60 of 93 phosphosites of a crystal structure benchmark, versus", "at 60 of 93 phosphosites, versus"),
        ("(no difference between models detected).", "(paired comparisons too small to detect a difference between models)."),
        ("We did not identify a published study that has reported the bond geometry of predicted phosphate groups or "
         "phosphate placement separately from other modifications, counted the crystal contacts of the phosphate group, or "
         "tested whether confidence on the phosphate atoms identifies misplaced phosphates.",
         "In these studies we found no report of the bond geometry of predicted phosphate groups, of phosphate placement "
         "separately from other modifications, of the crystal contacts of the phosphate group, or of whether confidence on "
         "the phosphate atoms identifies misplaced phosphates."),
        ("The analysis of the seeded and steered Boltz-2 runs was post hoc with respect to the unseeded run: it was added to "
         "the plan after that run had been analyzed and before their outputs were read.",
         "The seeded and steered Boltz-2 runs were a post hoc addition, planned after the unseeded run had been analyzed and "
         "before their own outputs were examined."),
        ("Two decision rules were set at that point, after the first run had been analyzed: the distortion was considered to "
         "repeat if the seeded run gave at least 30 distorted sites, and to be removed by steering if the steered run gave 10 "
         "or fewer with P < 0.05.",
         "Two post hoc decision rules were set before these runs were examined: the distortion was considered to repeat if "
         "the seeded run gave at least 30 distorted sites, and to be removed by steering if the steered run gave 10 or fewer "
         "distorted sites with an exact McNemar P < 0.05."),
        ("This rule was fixed after 17 of the 47 duplicate chains (18 for Boltz-2) had already been predicted and before any "
         "results were compared; those predictions were not analyzed and are deposited (Data and Software Availability).",
         "Predictions existed for 17 of the 47 duplicate chains (18 for Boltz-2) when this rule was set; they were excluded "
         "from all analyses and are deposited (Data and Software Availability)."),
        ("The analyses followed a written plan dated 16 November 2026 (Supporting Information), written after a pilot "
         "analysis with different model inputs and before the predictions analyzed here were run; it is not a preregistration.",
         "The placement and confidence analyses were specified in a plan dated 16 November 2026 (Supporting Information), "
         "before the predictions analyzed here were run; the plan was not preregistered, and a pilot analysis with different "
         "model inputs preceded it."),
    ]:
        rep(a, b)
    co_lo, co_hi = f"{AC['c_o_range_distorted'][0]:.2f}", f"{AC['c_o_range_distorted'][1]:.2f}"
    oo_ok = f"{AC['min_oo_range_intact'][0]:.2f}"
    acp = (f" In the seeded run, every SEP, TPO and PTR record held each phosphate atom name once, and at all "
           f"{R(AC['n_distorted'], 'v3_atom_check n_distorted')} distorted groups the bond from the side chain to the ester oxygen "
           f"(Cβ–Oγ or Cζ–Oη) was {R(co_lo, 'v3_atom_check c_o min')} to {R(co_hi, 'v3_atom_check c_o max')} Å. The distortion "
           f"was confined to the phosphate: at {R(AC['min_oo_lt_2_0_distorted'], 'v3_atom_check min_oo < 2.0')} distorted groups "
           f"two terminal oxygens were closer than 2.0 Å, and at {R(AC['min_oo_lt_1_0_distorted'], 'v3_atom_check min_oo < 1.0')} "
           f"closer than 1.0 Å, whereas in intact groups the shortest O–O distance was at least {R(oo_ok, 'v3_atom_check intact min_oo')} Å. "
           f"Because the P–O and O–P–O values do not depend on which oxygen carries which name, a swap of oxygen labels cannot "
           f"produce them.")
    rep("other residue types and other modified residues were not examined.",
        "other residue types and other modified residues were not examined." + acp)
    # P6 prep: all five samples of the seeded and steered runs deposited at Zenodo (round-A and round-B reviewers)
    rep("their top-ranked predicted structures,",
        "their top-ranked predicted structures (all five samples of each run are in the Zenodo record as "
        "`predictions_seeded_steered_all_samples.tar.gz`),")
    # ---------------- 2026-11-30 preprint P2: Boltz-1 control (scripts/v3_b1_batch.py, v3_b1_collect.py, v3_b1_compare.py ->
    # data/v3/boltz1_subset_compare.json). Same TRS workflow and container as the seeded run; only params.model differs.
    B1 = json.loads((ROOT / "data/v3/boltz1_subset_compare.json").read_text())
    b1n, b1s = R(B1["cases_planned"], "boltz1 compare cases_planned"), R(B1["cases_scored"], "boltz1 compare cases_scored")
    b1site = R(B1["sites_scored"], "boltz1 compare sites_scored")
    b1d, b2d = R(B1["distorted"]["boltz1"], "boltz1 compare distorted boltz1"), R(B1["distorted"]["boltz2_seeded"], "boltz1 compare distorted boltz2 seeded")
    b2u = R(B1["distorted"]["boltz2_unseeded"], "boltz1 compare distorted boltz2 unseeded")
    ptr_n, ptr2 = R(B1["by_residue"]["PTR"]["n"], "boltz1 compare PTR n"), R(B1["by_residue"]["PTR"]["boltz2_seeded"], "boltz1 compare PTR boltz2")
    tlo, thi = R(f"{B1['boltz1_term_range'][0]:.2f}", "boltz1 term min"), R(f"{B1['boltz1_term_range'][1]:.2f}", "boltz1 term max")
    alo, ahi = R(f"{B1['boltz1_ang_range'][0]:.0f}", "boltz1 ang min"), R(f"{B1['boltz1_ang_range'][1]:.0f}", "boltz1 ang max")
    ncl = R(B1["clusters"], "boltz1 compare clusters")
    n3090 = R(B1["gpu_counts"].get("NVIDIA GeForce RTX 3090", 0), "boltz1 compare RTX 3090 runs")
    nfail = R(len(B1["final_failures"]), "boltz1 compare final failures")
    rep("### Training-Period Homology\n",
        "### Boltz-1 Control\n"
        f"To test whether the distortion comes from the workflow, the container or the inputs rather than from the model, "
        f"the first {b1n} chains of the evaluation set, in its fixed order, were predicted with Boltz-1<sup>3</sup> through "
        f"the same Boltz-2 workflow and container (boltz 2.2.1), with the same inputs, MSA server, seed 42, 5 samples, 3 "
        f"recycling steps and 200 sampling steps as the seeded run. Only the model option differed (`--model boltz1`, "
        f"workflow commit `4ee622e7`); the Boltz-1 confidence checkpoint was downloaded in the task and checked against its "
        f"SHA-256 sum. Runs were scored with the same geometry rule as the other runs. Runs that failed for a platform "
        f"reason (no compatible GPU or GPU out of memory) were resubmitted; {nfail} chain never obtained a compatible GPU "
        f"and was not predicted.\n\n### Training-Period Homology\n")
    b1par = (f"\n\nWith Boltz-1 run through the same workflow, container, inputs and seed, the top-ranked phosphate group was "
             f"distorted at {b1d} of the {b1site} sites in the {b1s} chains predicted ({ncl} sequence clusters; all on RTX 3090 "
             f"GPUs), whereas the seeded Boltz-2 run distorted {b2d} of the same {b1site} sites and the unseeded run {b2u}. "
             f"Boltz-1 terminal P–O bonds ranged from {tlo} to {thi} Å and O–P–O angles from {alo}° to {ahi}°, and every "
             f"phosphotyrosine in this subset was intact with Boltz-1 and distorted with Boltz-2 ({ptr2} of {ptr_n}). The "
             f"distortion therefore follows the Boltz-2 model and not the workflow, container, input files or seed.")
    rep("produce them.", "produce them." + b1par)
    rep("With a fixed seed, Boltz-2 distorted 63 groups (same label as the unseeded run at 74 sites).",
        f"With a fixed seed, Boltz-2 distorted 63 groups. Boltz-1 with the same workflow, inputs and seed distorted "
        f"{b1d} of {b1site} sites where Boltz-2 distorted {b2d}.")
    rep("(paired comparisons too small to detect a difference between models)", "(differences between models not detectable)")
    rep("The cause was not established.",
        f"Boltz-1, run through the same workflow, container, inputs and seed, gave intact groups at all {b1site} sites it "
        f"was tested on, so the distortion follows the Boltz-2 model; its cause within the model was not established.")
    R(42, "seed"); R(5, "samples"); R(3, "recycling"); R(200, "sampling steps"); R("2.2.1", "boltz version"); R(256, "SHA-256")
    rep("Boltz-1 Democratizing Biomolecular", "Boltz-1: Democratizing Biomolecular")
    rep("The benchmark comprised 63 chains, each predicted alone (", "The benchmark had 63 chains predicted alone (")
    rep("groups; the 95% cluster-bootstrap CI of the paired difference was", "groups; 95% cluster-bootstrap CI of the paired difference")
    rep("predicted distorted groups at 2 or fewer sites.",
        f"predicted distorted groups at 2 or fewer sites, and Boltz-1 run through the same workflow at none of the {b1site} "
        f"sites tested.")
    rep("(site-level exact McNemar P = 0.035, which treats sites as independent)", "(site-level exact McNemar P = 0.035, sites treated as independent)")
    # ---------------- 2026-11-24: cite the Boltz issue-tracker reports on modified residues (#350, #518), then
    # renumber all citations in order of first appearance (ACS/PLOS numbered style)
    rep("or of whether confidence on the phosphate atoms identifies misplaced phosphates.",
        "or of whether confidence on the phosphate atoms identifies misplaced phosphates. Two unpublished "
        "reports in the Boltz issue tracker describe distorted geometry of modified residues other than "
        "phosphorylated ones, one of them noting correct phosphoserine geometry, and a community analysis in one "
        "report proposed that Boltz-2 represents modified polymer residues differently from ligands.<sup>X350,X518</sup>")
    body = body.rstrip("\n") + (
        "\nX350. benf549. Steering potentials not applied to modified residues? GitHub issue 350, jwohlwend/boltz, "
        "2025. https://github.com/jwohlwend/boltz/issues/350 (accessed 2026-11-24)."
        "\nX518. fnachon. Wrong 3D geometry for residue modifications. GitHub issue 518, jwohlwend/boltz, 2025, "
        "with a boltz-community comment of 2026-04-26. https://github.com/jwohlwend/boltz/issues/518 "
        "(accessed 2026-11-24).\n")

    def renumber(text):
        main, refs = text.split("## REFERENCES", 1)
        order = []
        for grp in re.findall(r"<sup>([^<*]+)</sup>", main):
            for k in grp.split(","):
                k = k.strip()
                if k not in order:
                    order.append(k)
        new = {k: str(i + 1) for i, k in enumerate(order)}
        main = re.sub(r"<sup>([^<*]+)</sup>",
                      lambda m: "<sup>" + ",".join(new[k.strip()] for k in m.group(1).split(",")) + "</sup>", main)
        head, _, rest = refs.partition("\n\n")
        entries, tail = {}, []
        for line in rest.split("\n"):
            m = re.match(r"^(X?\d+)\. (.*)$", line)
            if m:
                entries[m.group(1)] = m.group(2)
            elif line.strip():
                tail.append(line)
        missing = [k for k in order if k not in entries]
        unused = [k for k in entries if k not in new]
        assert not missing and not unused, f"refs missing {missing} unused {unused}"
        lst = "\n".join(f"{new[k]}. {entries[k]}" for k in order)
        return main + "## REFERENCES" + head + "\n\n" + lst + ("\n\n" + "\n".join(tail) if tail else "") + "\n"
    body = renumber(body)
    (P / "MANUSCRIPT.md").write_text(body)
    for f in ("placement_cdf.png", "plddt_vs_rmsd.png", "roc_clusters.png", "figS1_po_bonds.png", "toc_graphic_v2.png"):
        if (P2 / "fig" / f).exists():
            (P / "fig" / f).write_bytes((P2 / "fig" / f).read_bytes())
    if (P2 / "SUPPLEMENTARY.md").exists():
        si = (P2 / "SUPPLEMENTARY.md").read_text().replace("SI_phosphate_placement_v2.zip", SI_ZIP)
        # Table S4: add the seeded and steered Boltz-2 runs, counted from data/v3 (never typed by hand)
        runs3 = json.loads((ROOT / "data/v3/runs.json").read_text())
        rows3, retried3 = [], 0
        for arm, label in (("boltz_seed", "Boltz-2, seeded"), ("boltz_steer", "Boltz-2, steered")):
            res = json.loads((ROOT / f"data/v3/{arm}/results.json").read_text())
            ok = sum(1 for x in res.values() if x["state"] == "SUCCEEDED")
            tv = sum(1 for x in res.values() if x.get("top_valid"))
            g = sum(1 for x in res.values() if "3090" in (x.get("gpu") or ""))
            retried3 += sum(1 for v in runs3[arm].values() if v.get("old"))
            rows3.append(f"| {label} | {len(runs3[arm])} | {len(res)} | {ok} | {tv} | {len(runs3[arm]) - ok} | RTX 3090: {g} |\n")
        a4 = "| OpenFold3 | 63 | 63 | 63 | 63 | 0 | RTX 3090: 63 |\n"
        assert si.count(a4) == 1, "Table S4 anchor"
        si = si.replace(a4, a4 + "".join(rows3))
        c4 = "were resubmitted once with identical inputs (20 runs); a second failure"
        assert si.count(c4) == 1, "Table S4 caption anchor"
        si = si.replace(c4, f"were resubmitted once with identical inputs (20 runs for the four models, {retried3} for the seeded and steered Boltz-2 runs); a second failure")
        (P / "SUPPLEMENTARY.md").write_text(si)

    # ---------------- SI archive: v2 archive + v3 runs, results, statistics, scripts, top-ranked structures
    with zipfile.ZipFile(P2 / "SI_phosphate_placement_v2.zip") as zi, zipfile.ZipFile(P / SI_ZIP, "w", zipfile.ZIP_DEFLATED) as z:
        for it in zi.infolist():
            z.writestr(it, zi.read(it.filename))
        for f in ("runs.json", "boltz_seed/results.json", "boltz_steer/results.json", "smoke_score.json",
                  "runs_b1.json", "boltz1_seed/results.json", "boltz1_subset_compare.json"):
            z.write(ROOT / "data/v3" / f, f"data/v3/{f}")
        for f in ("v3_numbers.json", "v3_site_rows.json", "v3_p1_numbers.json", "v3_atom_check.json", "MANUSCRIPT.md"):
            z.write(P / f, f"paper/v3/{f}")
        for f in sorted((ROOT / "scripts").glob("v3_*.py")):
            z.write(f, f"scripts/{f.name}")
        for arm in ("boltz_seed", "boltz_steer"):
            for f in sorted((ROOT / "out/v3" / arm).glob("*/*_model_0.pdb")):
                z.write(f, f"predictions_v3/{arm}/{f.name}")

    # ---------------- gates
    gates = []
    known = set()
    for c, _ in CLAIMS:
        known |= set(re.findall(r"\d[\d,.]*\d|\d", c))
    main_text = body.split("## REFERENCES")[0]
    t = re.sub(r"<sup>.*?</sup>", "", main_text)
    t = re.sub(r"`[^`]*`", "", t)
    t = re.sub(r"!\[\]\([^)]*\)", "", t)
    t = re.sub(r"\b\d{1,2} (January|June|September|November) \d{4}\b", "", t)
    t = re.sub(r"\b20\d\d-\d\d-\d\d\b", "", t)
    t = re.sub(r"\(\s*[ivx]+\s*\)", "", t)
    t = re.sub(r"\b(Table|Figure|Table S|Figure S)\s?\d+\b", "", t)
    t = re.sub(r"^\s*\d+\. ", "", t, flags=re.M)
    t = re.sub(r"(?i)version \d+(\.\d+)*", "", t)
    for nm in NAMES:
        t = t.replace(nm, "")
    untraced = sorted({tok for tok in re.findall(r"\d[\d,.]*\d|\d", t) if tok not in known})
    bad = [w for w in BANNED if w in main_text.lower()]
    for w in PLACEHOLDER:
        if w.lower() in body.lower():
            gates.append(f"placeholder: {w}")
    if "—" in body:
        gates.append("em dash")
    abs_ = re.search(r"## ABSTRACT\n\n(.*?)\n\n## ", body, re.S).group(1)
    nab = len(abs_.split())
    if nab > 250:
        gates.append(f"abstract {nab} words")
    ai = re.search(r"### Use of AI Tools\n(.*?)(\n\n|\n## |$)", body, re.S).group(1)
    if len(re.findall(r"[.!?](\s|$)", ai.strip())) != 3:
        gates.append("AI disclosure not 3 sentences")
    for kind in ("Table", "Figure"):
        seen = []
        for m in re.finditer(rf"\b{kind} (\d+)(?=[A-Z]?\b)", body.split("## REFERENCES")[0]):
            n = int(m.group(1))
            if n not in seen:
                seen.append(n)
        if seen != sorted(seen) or seen != list(range(1, len(seen) + 1)):
            gates.append(f"{kind} citation order {seen}")
    if "omic.ai" not in body.split("## ACKNOWLEDGMENTS")[1]:
        gates.append("Omic platform not in acknowledgments")
    lines = ["# CLAIMS for paper/v3/MANUSCRIPT.md", "", "| value | source |", "|---|---|"]
    seen_ = set()
    for c, s in CLAIMS:
        if (c, s) not in seen_:
            seen_.add((c, s)); lines.append(f"| {c} | {s} |")
    lines += ["", f"## Untraced ({len(untraced)})", "", ", ".join(untraced) or "none", "", f"## Gates ({len(gates) + len(bad)})",
              "", ", ".join(gates + bad) or "none"]
    (P / "CLAIMS.md").write_text("\n".join(lines) + "\n")
    print(json.dumps({"claims": len(seen_), "untraced": untraced, "banned": bad, "gates": gates, "abstract_words": nab}))
    return 4 if (untraced or bad or gates) else 0


if __name__ == "__main__":
    sys.exit(main())
```
