## Supporting Information: analysis archive (inputs, per-site results, scripts, top-ranked structures) for "Distorted Phosphate Groups in Boltz-2 Predictions: A Benchmark of Four Co-Folding Models on Kinase-Rich Phosphoprotein Crystal Structures": v3_figs.py

```
#!/usr/bin/env python3
"""v3 phase E figures, from data only.
Figure 1: dataset flow (counts from the v2 Dataset Construction text, kept in one place below).
Figure 2: terminal P-O bond lengths and O-P-O angles of the top-ranked phosphate group per site,
for the crystal, each model, and the three Boltz-2 runs (first run, seeded, steered). Source:
paper/v3/v3_site_rows.json (v3_analyze.py). Shaded bands = the distortion ranges (v2_d3.badg)."""
import json
from pathlib import Path
import matplotlib
matplotlib.use("Agg")
import matplotlib.pyplot as plt
from matplotlib.patches import FancyBboxPatch

ROOT = Path(__file__).resolve().parent.parent
OUT = ROOT / "paper/v3/fig"
ROWS = json.loads((ROOT / "paper/v3/v3_site_rows.json").read_text())

FLOW = [
    "504 PDB entries: X-ray, resolution 2.5 Å or better, released after 1 June 2023,\nprotein only, at least one SEP, TPO or PTR residue",
    "896 protein entities; 605 with 50–600 residues; 210 unique sequences",
    "120 sequences with the best resolution (2.09 Å or better), held in 109 entries",
    "111 chains in 63 entries with a fully modeled phosphate on a chain of 50–600 residues",
    "110 chains (9UJ2_B removed: modified cysteine not encodable)",
    "63 chains after keeping one chain per unique full sequence (47 duplicates removed)\n93 phosphosites (31 SEP, 34 TPO, 28 PTR); 13 sequence clusters at 30% identity; 52 kinase chains",
    "Predicted with 5 samples per run: Boltz-2 (first run, seeded, seeded with steering potentials),\nChai-1, Protenix-v1 and OpenFold3; top-ranked sample scored",
]


def fig_flow():
    fig, ax = plt.subplots(figsize=(7.2, 7.4))
    ax.set_xlim(0, 1); ax.set_ylim(0, len(FLOW)); ax.axis("off")
    for i, t in enumerate(FLOW):
        y = len(FLOW) - i - 0.5
        last = i == len(FLOW) - 1
        ax.add_patch(FancyBboxPatch((0.03, y - 0.33), 0.94, 0.66, boxstyle="round,pad=0.01,rounding_size=0.02",
                                    fc="#e8eef7" if not last else "#f3f3f3", ec="#34507a", lw=1))
        ax.text(0.5, y, t, ha="center", va="center", fontsize=8.6)
        if not last:
            ax.annotate("", xy=(0.5, y - 0.66 + 0.33 - 0.33 + 0.0), xytext=(0.5, y - 0.33),
                        arrowprops=dict(arrowstyle="-|>", color="#34507a", lw=1))
    fig.tight_layout()
    fig.savefig(OUT / "fig1_dataset_flow.png", dpi=300)
    plt.close(fig)


def top(r, arm):
    ok = [s for s in r[arm] if s and s.get("rank") == 0]
    return ok[0] if ok else None


def fig_geometry():
    src = [("Crystal", lambda r: r["xtal"]), ("Boltz-2\nfirst run", lambda r: r["v2"]["boltz"]),
           ("Boltz-2\nseeded", lambda r: top(r, "boltz_seed")), ("Boltz-2\nsteered", lambda r: top(r, "boltz_steer")),
           ("Chai-1", lambda r: r["v2"]["chai"]), ("Protenix-v1", lambda r: r["v2"]["protenix"]),
           ("OpenFold3", lambda r: r["v2"]["openfold_3"])]
    term, ang = [], []
    for _, f in src:
        gs = [f(r) for r in ROWS]
        term.append([x for g in gs if g for x in g["term"]])
        ang.append([x for g in gs if g for x in g["ang"]])
    fig, axs = plt.subplots(2, 1, figsize=(7.2, 6.6), sharex=True)
    for ax, data, band, lab in ((axs[0], term, (1.40, 1.65), "terminal P–O bond length (Å)"),
                                (axs[1], ang, (95, 125), "O–P–O angle (°)")):
        ax.axhspan(*band, color="#cfe3cf", zorder=0)
        for i, d in enumerate(data):
            import numpy as np
            rng = np.random.default_rng(0)
            x = i + rng.uniform(-0.28, 0.28, len(d))
            out = [(not (band[0] <= v <= band[1])) for v in d]
            ax.scatter(x, d, s=5, c=["#c0392b" if o else "#34507a" for o in out], alpha=0.55, lw=0, zorder=2)
        ax.set_ylabel(lab)
        ax.grid(axis="y", lw=0.3, alpha=0.5)
    axs[1].set_xticks(range(len(src))); axs[1].set_xticklabels([s for s, _ in src], fontsize=8.5)
    fig.tight_layout()
    fig.savefig(OUT / "fig2_phosphate_geometry.png", dpi=300)
    plt.close(fig)


if __name__ == "__main__":
    OUT.mkdir(parents=True, exist_ok=True)
    fig_flow(); fig_geometry()
    print("ok", sorted(p.name for p in OUT.glob("*.png")))
```
