## Supporting Information: analysis archive (inputs, per-site results, scripts, top-ranked structures) for "Distorted Phosphate Groups in Boltz-2 Predictions: A Benchmark of Four Co-Folding Models on Kinase-Rich Phosphoprotein Crystal Structures": v3_p1_extra.py

```
#!/usr/bin/env python3
"""P1 of PREPRINT_PLAN.md: extra geometry statistics from existing v3 site rows (no new runs).

- cluster-bootstrap 95% CI (13 clusters at 30%, 10,000 resamples, seed 0, percentile) of the distorted
  fraction for each run: unseeded Boltz-2 (v2), seeded (boltz_seed rank 0), steered (boltz_steer rank 0),
  Chai-1, Protenix-v1, OpenFold3 and the crystal;
- per-cluster table of distorted sites by residue type (SEP, TPO, PTR) and the number of clusters with
  at least one distorted site; cluster-weighted rate (mean over clusters of the within-cluster fraction);
- which criterion (terminal P-O, ester P-O, O-P-O) each distorted non-Boltz and crystal group violates.
Writes paper/v3/v3_p1_numbers.json.
"""
import json, random
from pathlib import Path

ROOT = Path(__file__).resolve().parent.parent
ROWS = json.loads((ROOT / "paper/v3/v3_site_rows.json").read_text())
TERM, ESTER, ANG = (1.40, 1.65), (1.50, 1.75), (95.0, 125.0)
NBOOT, SEED = 10000, 0


def why(g):
    out = []
    if any(not TERM[0] <= x <= TERM[1] for x in g["term"]): out.append("terminal P-O")
    if not ESTER[0] <= g["ester"] <= ESTER[1]: out.append("ester P-O")
    if any(not ANG[0] <= x <= ANG[1] for x in g["ang"]): out.append("O-P-O")
    return out


def rank0(lst):
    return next(g for g in lst if g["rank"] == 0)


ARMS = {
    "crystal": lambda r: r["xtal"],
    "boltz_unseeded": lambda r: r["v2"]["boltz"],
    "boltz_seeded": lambda r: rank0(r["boltz_seed"]),
    "boltz_steered": lambda r: rank0(r["boltz_steer"]),
    "chai": lambda r: r["v2"]["chai"],
    "protenix": lambda r: r["v2"]["protenix"],
    "openfold_3": lambda r: r["v2"]["openfold_3"],
}


def main():
    flags = {a: [bool(why(f(r))) for r in ROWS] for a, f in ARMS.items()}
    # consistency with the stored labels
    for a, f in ARMS.items():
        stored = [f(r)["bad"] for r in ROWS]
        assert [int(x) for x in flags[a]] == stored, f"label mismatch {a}"
    clusters = sorted({r["cluster"] for r in ROWS})
    idx = {c: [i for i, r in enumerate(ROWS) if r["cluster"] == c] for c in clusters}
    rng = random.Random(SEED)
    draws = [[rng.choice(clusters) for _ in clusters] for _ in range(NBOOT)]
    out = {"ranges": {"terminal": TERM, "ester": ESTER, "angle": ANG}, "n_sites": len(ROWS),
           "n_clusters": len(clusters), "bootstrap": {"resamples": NBOOT, "seed": SEED, "unit": "30% cluster"},
           "arms": {}, "per_cluster": [], "outliers": []}
    for a, fl in flags.items():
        fr = []
        for d in draws:
            ii = [i for c in d for i in idx[c]]
            fr.append(sum(fl[i] for i in ii) / len(ii))
        fr.sort()
        per_cl = [sum(fl[i] for i in idx[c]) / len(idx[c]) for c in clusters]
        by_res = {}
        for comp in ("SEP", "TPO", "PTR"):
            ii = [i for i, r in enumerate(ROWS) if r["comp"] == comp]
            by_res[comp] = [sum(fl[i] for i in ii), len(ii)]
        out["arms"][a] = {"n_distorted": sum(fl), "fraction": round(sum(fl) / len(fl), 3),
                          "ci95": [round(fr[int(0.025 * NBOOT)], 3), round(fr[int(0.975 * NBOOT) - 1], 3)],
                          "clusters_with_any": sum(any(fl[i] for i in idx[c]) for c in clusters),
                          "cluster_weighted_rate": round(sum(per_cl) / len(per_cl), 3), "by_residue": by_res}
    for c in clusters:
        row = {"cluster": c, "n_chains": len({ROWS[i]["case"] for i in idx[c]}), "n_sites": len(idx[c]),
               "residues": {k: sum(ROWS[i]["comp"] == k for i in idx[c]) for k in ("SEP", "TPO", "PTR")}}
        for a in ("boltz_unseeded", "boltz_seeded", "boltz_steered"):
            row[a] = sum(flags[a][i] for i in idx[c])
        out["per_cluster"].append(row)
    for a in ("crystal", "chai", "protenix", "openfold_3"):
        for i, r in enumerate(ROWS):
            g = ARMS[a](r)
            w = why(g)
            if w:
                out["outliers"].append({"arm": a, "case": r["case"], "seqid": r["seqid"], "comp": r["comp"],
                                        "violates": w, "term": [round(x, 3) for x in g["term"]],
                                        "ester": round(g["ester"], 3),
                                        "ang_min_max": [round(min(g["ang"]), 1), round(max(g["ang"]), 1)]})
    (ROOT / "paper/v3/v3_p1_numbers.json").write_text(json.dumps(out, indent=1))
    for a, v in out["arms"].items():
        print(a, v["n_distorted"], v["ci95"], "clusters", v["clusters_with_any"], "cw", v["cluster_weighted_rate"], v["by_residue"])
    for o in out["outliers"]:
        print(o["arm"], o["case"], o["seqid"], o["comp"], o["violates"], o["term"], o["ester"], o["ang_min_max"])


if __name__ == "__main__":
    main()
```
