## Supporting Information: analysis archive (inputs, per-site results, scripts, top-ranked structures) for "Distorted Phosphate Groups in Boltz-2 Predictions: A Benchmark of Four Co-Folding Models on Kinase-Rich Phosphoprotein Crystal Structures": v3_smoke_score.py

```
#!/usr/bin/env python3
"""v3 phase A smoke gate: score 11GV_A from the two smoke runs (boltz_seed, boltz_steer) and the v2 unseeded run.

For each of the 5 samples: v2_validate.py (placement RMSD, pLDDT) and the A11 geometry rule (v2_d3.badg).
Also reports whether the steer and seed coordinates differ. Writes data/v3/smoke_score.json.
"""
import json, subprocess, sys
from pathlib import Path
import gemmi
import numpy as np

ROOT = Path(__file__).resolve().parent.parent
sys.path.insert(0, str(ROOT / "scripts"))
from v2_collect import dl  # noqa: E402
import v2_d3 as d3  # noqa: E402

CASE = "11GV_A"
SMOKE = {"boltz_seed": "/omic/mahdi/ptm-valid-v3/smoke/boltz_seed/11GV_A",
         "boltz_steer": "/omic/mahdi/ptm-valid-v3/smoke/boltz_steer/11GV_A"}
SUB = "boltz_out/boltz_results_11GV_A/predictions/11GV_A"


def site_geom(f, pos):
    st = gemmi.read_structure(str(f))
    r = list(st[0][0])[pos - 1]
    t, e, a = d3.geom(r)
    return {"resname": r.name, "term_PO": [round(x, 3) for x in t], "ester_PO": round(e, 3),
            "OPO": [round(x, 1) for x in a], "distorted": d3.badg(t, e, a)}


def coords(f):
    st = gemmi.read_structure(str(f))
    return np.array([[a.pos.x, a.pos.y, a.pos.z] for r in st[0][0] for a in r])


def main():
    case = next(c for c in json.loads((ROOT / "data/v2/cases.json").read_text()) if c["name"] == CASE)
    pos = case["mods"][0]["position"]
    out = {"case": CASE, "site_position": pos, "arms": {}}
    files = {}
    for arm, base in SMOKE.items():
        local = ROOT / "out/v3/smoke" / arm / CASE; local.mkdir(parents=True, exist_ok=True)
        rows = []
        for i in range(5):
            name = f"{CASE}_model_{i}.pdb"
            lf = local / name
            if not lf.exists():
                lf.write_bytes(dl(f"{base}/{SUB}/{name}"))
            files.setdefault(arm, []).append(lf)
            o = subprocess.run([sys.executable, str(ROOT / "scripts/v2_validate.py"), CASE, str(lf)], capture_output=True, text=True)
            val = json.loads(o.stdout.strip().splitlines()[-1])
            s = (val.get("sites") or [{}])[0]
            rows.append({"rank": i, "valid": val["valid"], "why": val["why"], "place_rmsd": s.get("place_rmsd"),
                         "plddt": s.get("plddt"), **site_geom(lf, pos)})
        out["arms"][arm] = rows
    v2 = []
    for i in range(5):
        lf = ROOT / "out/v2/boltz" / CASE / f"{CASE}_model_{i}.pdb"
        v2.append({"rank": i, **site_geom(lf, pos)})
    out["arms"]["boltz_v2_unseeded"] = v2
    diff = []
    for a, b in zip(files["boltz_seed"], files["boltz_steer"]):
        ca, cb = coords(a), coords(b)
        diff.append(round(float(np.sqrt(np.mean(np.sum((ca - cb) ** 2, 1)))), 3) if ca.shape == cb.shape else None)
    out["seed_vs_steer_raw_coord_rms"] = diff
    out["potentials_active_evidence"] = "outputs differ" if any(d and d > 0.01 for d in diff) else "outputs identical"
    (ROOT / "data/v3/smoke_score.json").write_text(json.dumps(out, indent=1))
    print(json.dumps(out, indent=1))


if __name__ == "__main__":
    main()
```
