## Supporting Information: analysis archive (inputs, per-site results, scripts, top-ranked structures) for "Distorted Phosphate Groups in Boltz-2 Predictions: A Benchmark of Four Co-Folding Models on Kinase-Rich Phosphoprotein Crystal Structures": main.nf

```
nextflow.enable.dsl=2

// Boltz-2 on a raw Boltz input YAML: the YAML is passed to `boltz predict` unchanged, so residue
// modifications, multiple chains, ligands and constraints pass through as written.
params.input = null
params.outdir = null
// v2 placement controls (default off). node_hosts: comma-separated kubernetes.io/hostname values the
// task must run on (required node affinity). require_gpu: text the nvidia-smi GPU name must contain;
// any other card exits 75 before compute and the task is rescheduled.
params.node_hosts = ''
params.require_gpu = ''
params.use_msa_server = true
params.diffusion_samples = 1
params.recycling_steps = 3
params.sampling_steps = 200
params.threads = 8

process BOLTZ2_YAML {
    container 'harbor.cluster.omic.ai/omic/boltz2:b1116392-8cda-4d76-9009-fcb3839468e2'
    cpus params.threads
    memory '48 GB'
    accelerator 1
    pod( params.node_hosts ? [affinity: [nodeAffinity: [requiredDuringSchedulingIgnoredDuringExecution: [nodeSelectorTerms: [[matchExpressions: [[key: 'kubernetes.io/hostname', operator: 'In', values: params.node_hosts.tokenize(',')*.trim()]]]]]]]] : [annotation: 'omic.ai/node-pin', value: 'none'] )
    errorStrategy { task.exitStatus == 75 && task.attempt <= 3 ? 'retry' : 'terminate' }
    maxRetries 3
    // The gpu pool mixes 16 GB RTX 5060 Ti (sm_120, unsupported by this image) with 24-48 GB cards.
    // A GPU-placement failure is retried so the task is rescheduled; exit 75 = refused an unsupported GPU.
    publishDir params.outdir, mode: 'copy'

    input:
    path yaml_in

    output:
    path "boltz_out/**/*.pdb", emit: structures
    path "boltz_out/**/confidence_*.json", emit: confidence
    path "boltz_out/**/plddt_*.npz", emit: plddt
    path "run.log", emit: log
    path "gpu.txt", emit: gpu
    path "versions.txt", emit: versions
    path "resources.txt", emit: resources

    script:
    """
    set -euo pipefail
    # Record the card, host, tool commit and image (results can differ by GPU architecture), and refuse
    # any card other than params.require_gpu before compute (exit 75 = rescheduled by errorStrategy).
    nvidia-smi --query-gpu=name,uuid,compute_cap,memory.total --format=csv,noheader | head -1 | tee gpu.txt
    echo "host=\$(hostname) attempt=${task.attempt} commit=${workflow.commitId ?: 'NA'} revision=${workflow.revision ?: 'NA'} container=${task.container}" | tee -a gpu.txt
    if [ -n "${params.require_gpu}" ] && ! head -1 gpu.txt | grep -qF "${params.require_gpu}"; then echo "GPU is not ${params.require_gpu}; rescheduling" >&2; exit 75; fi
    { pip list 2>/dev/null || python -m pip list 2>/dev/null; } | grep -iE 'torch|chai|boltz|protenix|openfold|numpy|gemmi' > versions.txt || true
    cap=\$(head -1 gpu.txt | cut -d, -f3 | tr -d ' ')
    if [ "\$cap" = "12.0" ]; then echo "GPU compute capability 12.0 not supported by this image; rescheduling" >&2; exit 75; fi
    # Model weights, CCD and mols are baked into the image under /home/omic/.boltz.
    # Platform-injected caches (/model_cache) are not writable in the task; keep them local.
    export HOME=\$PWD TORCH_HOME=\$PWD/.torch HF_HOME=\$PWD/.hf NUMBA_CACHE_DIR=\$PWD/.numba
    unset HF_HUB_CACHE TRANSFORMERS_CACHE || true

    python - "${yaml_in}" "${params.use_msa_server}" <<'PY'
import sys, yaml
doc = yaml.safe_load(open(sys.argv[1]))
seqs = doc.get("sequences") if isinstance(doc, dict) else None
if not seqs:
    sys.exit("Input YAML has no 'sequences' list; not a Boltz input")
# Without the MSA server Boltz refuses a protein that has no msa key; nothing else is touched.
if sys.argv[2] != "true":
    missing = [e["protein"].get("id") for e in seqs if "protein" in e and "msa" not in e["protein"]]
    if missing:
        sys.exit(f"use_msa_server=false but protein chain(s) {missing} carry no 'msa:' key; add 'msa: empty' or a path")
print("input YAML ok:", len(seqs), "entities")
PY

    # Measure real use so the memory request can be right-sized (WES does not record peak RSS).
    ( while true; do nvidia-smi --query-gpu=memory.used --format=csv,noheader,nounits | head -1 >> .gpu_mem.log; sleep 5; done ) &
    SAMPLER=\$!
    # --no_kernels: cuequivariance .so not importable in this image; --num_workers 0: worker death (boltz2 notes).
    boltz predict "${yaml_in}" \\
        --out_dir boltz_out \\
        --cache /home/omic/.boltz \\
        --output_format pdb \\
        --num_workers 0 \\
        --no_kernels \\
        --diffusion_samples ${params.diffusion_samples} \\
        --recycling_steps ${params.recycling_steps} \\
        --sampling_steps ${params.sampling_steps} \\
        ${params.use_msa_server ? '--use_msa_server' : ''} \\
        2>&1 | tee run.log || { tail -n 40 run.log >&2; exit 1; }

    kill \$SAMPLER 2>/dev/null || true
    peak_ram=\$(cat /sys/fs/cgroup/memory.peak 2>/dev/null || cat /sys/fs/cgroup/memory/memory.max_usage_in_bytes 2>/dev/null || echo NA)
    peak_gpu=\$(sort -n .gpu_mem.log 2>/dev/null | tail -1)
    n_res=\$(python -c "import yaml,sys;d=yaml.safe_load(open('${yaml_in}'));print(sum(len(e.get('protein',{}).get('sequence','')) for e in d['sequences']))" 2>/dev/null || echo NA)
    printf 'peak_ram_bytes=%s\npeak_gpu_mem_mib=%s\nresidues=%s\nrequested_memory=${task.memory}\n' "\$peak_ram" "\$peak_gpu" "\$n_res" | tee resources.txt
    # Fail loudly when boltz exits 0 but wrote nothing.
    n_pdb=\$(find -L boltz_out -type f -name '*.pdb' | wc -l)
    n_conf=\$(find -L boltz_out -type f -name 'confidence_*.json' -size +2c | wc -l)
    echo "pdb=\$n_pdb confidence=\$n_conf" | tee -a run.log
    test "\$n_pdb" -ge 1
    test "\$n_conf" -ge 1
    """
}

workflow {
    if (!params.input) error "Must provide --input (a Boltz YAML, s3:// URI)"
    if (!params.outdir) error "Must provide --outdir (s3:// URI)"
    BOLTZ2_YAML(Channel.fromPath(params.input, checkIfExists: true))
}
```
