## Supporting Information: analysis archive (inputs, per-site results, scripts, top-ranked structures) for "Distorted Phosphate Groups in Boltz-2 Predictions: A Benchmark of Four Co-Folding Models on Kinase-Rich Phosphoprotein Crystal Structures": main.nf

```
nextflow.enable.dsl=2

// Chai-1 on a raw Chai FASTA: the FASTA is passed to `chai-lab fold` unchanged, so modified residues
// written in parenthesised CCD form (e.g. VRTY(TPO)HEV), multiple chains and ligands reach Chai as written.
// All weights (6 Chai-1 modules, conformer library, traced ESM2-3B) are baked into the image.
params.input = null
params.outdir = null
// v2 placement controls (default off). node_hosts: comma-separated kubernetes.io/hostname values the
// task must run on (required node affinity). require_gpu: text the nvidia-smi GPU name must contain;
// any other card exits 75 before compute and the task is rescheduled.
params.node_hosts = ''
params.require_gpu = ''
params.use_msa_server = true
params.msa_server_url = 'https://api.colabfold.com'
params.num_diffn_samples = 5
params.num_trunk_recycles = 3
params.num_diffn_timesteps = 200
params.seed = 42
params.threads = 8

process CHAI1_FASTA {
    container 'harbor.cluster.omic.ai/omic/chai_lab_fasta:86585a6f-8c55-4e96-b2e5-596a826adb0a@sha256:6cf132c295364f9764004a586b36847fc98687e178c3482db08ca3aa111262bc'
    cpus params.threads
    memory '48 GB'
    accelerator 1
    pod( params.node_hosts ? [affinity: [nodeAffinity: [requiredDuringSchedulingIgnoredDuringExecution: [nodeSelectorTerms: [[matchExpressions: [[key: 'kubernetes.io/hostname', operator: 'In', values: params.node_hosts.tokenize(',')*.trim()]]]]]]]] : [annotation: 'omic.ai/node-pin', value: 'none'] )
    errorStrategy { task.exitStatus == 75 && task.attempt <= 3 ? 'retry' : 'terminate' }
    maxRetries 3
    publishDir params.outdir, mode: 'copy'

    input:
    path fasta

    output:
    path "chai_out/**", emit: results
    path "run.log", emit: log
    path "gpu.txt", emit: gpu
    path "versions.txt", emit: versions

    script:
    """
    set -euo pipefail
    # Record the card, host, tool commit and image (results can differ by GPU architecture), and refuse
    # any card other than params.require_gpu before compute (exit 75 = rescheduled by errorStrategy).
    nvidia-smi --query-gpu=name,uuid,compute_cap,memory.total --format=csv,noheader | head -1 | tee gpu.txt
    echo "host=\$(hostname) attempt=${task.attempt} commit=${workflow.commitId ?: 'NA'} revision=${workflow.revision ?: 'NA'} container=${task.container}" | tee -a gpu.txt
    if [ -n "${params.require_gpu}" ] && ! head -1 gpu.txt | grep -qF "${params.require_gpu}"; then echo "GPU is not ${params.require_gpu}; rescheduling" >&2; exit 75; fi
    { pip list 2>/dev/null || python -m pip list 2>/dev/null; } | grep -iE 'torch|chai|boltz|protenix|openfold|numpy|gemmi' > versions.txt || true
    # Weights live in the image at CHAI_DOWNLOADS_DIR=/opt/chai_downloads. WES injects a /model_cache
    # TORCH_HOME/HF_* that is not writable in the task; point caches at the work dir instead.
    export CHAI_DOWNLOADS_DIR=/opt/chai_downloads
    export HOME=\$PWD TORCH_HOME=\$PWD/.torch HF_HOME=\$PWD/.hf MPLCONFIGDIR=\$PWD/.mpl NUMBA_CACHE_DIR=\$PWD/.numba
    unset HF_HUB_CACHE TRANSFORMERS_CACHE || true
    # Bound native thread pools (Arrow, OpenBLAS, OpenMP) to the task's CPUs; unbounded they size to the node.
    export OMP_NUM_THREADS=${task.cpus} OPENBLAS_NUM_THREADS=${task.cpus} MKL_NUM_THREADS=${task.cpus} ARROW_IO_THREADS=${task.cpus}
    sha256sum -c --quiet /opt/chai_downloads/SHA256SUMS
    grep -q '^>' "${fasta}" || { echo "FATAL: ${fasta} has no FASTA header" >&2; exit 1; }

    chai-lab fold \\
        ${params.use_msa_server ? "--use-msa-server --msa-server-url ${params.msa_server_url}" : ''} \\
        --num-diffn-samples ${params.num_diffn_samples} \\
        --num-trunk-recycles ${params.num_trunk_recycles} \\
        --num-diffn-timesteps ${params.num_diffn_timesteps} \\
        --seed ${params.seed} \\
        "${fasta}" chai_out 2>&1 | tee run.log

    # Confidence as JSON (the npz is kept too); fail loudly if chai exited 0 but wrote nothing.
    python - <<'PY' 2>&1 | tee -a run.log
import glob, json, numpy as np, sys
cifs = sorted(glob.glob("chai_out/pred.model_idx_*.cif"))
npzs = sorted(glob.glob("chai_out/scores.model_idx_*.npz"))
if not cifs or len(cifs) != len(npzs):
    sys.exit(f"FATAL: cif={len(cifs)} scores={len(npzs)}")
rank = []
for p in npzs:
    d = {k: np.asarray(v).tolist() for k, v in np.load(p).items()}
    d["confidence_score"] = float(np.asarray(d["aggregate_score"]).ravel()[0])
    json.dump(d, open(p[:-4] + ".json", "w"), indent=1)
    rank.append((d["confidence_score"], p.replace("scores.", "pred.")[:-4] + ".cif"))
rank.sort(reverse=True)
json.dump([{"cif": c, "aggregate_score": s} for s, c in rank], open("chai_out/ranking.json", "w"), indent=1)
print(f"cif={len(cifs)} scores={len(npzs)} best={rank[0][1]} aggregate_score={rank[0][0]:.4f}")
PY
    """
}

workflow {
    if (!params.input) error "Must provide --input (one Chai FASTA, s3:// URI)"
    if (!params.outdir) error "Must provide --outdir (s3:// URI)"
    CHAI1_FASTA(Channel.fromPath(params.input, checkIfExists: true))
}
```
