## Supporting Information: analysis archive (inputs, per-site results, scripts, top-ranked structures) for "Distorted Phosphate Groups in Boltz-2 Predictions: A Benchmark of Four Co-Folding Models on Kinase-Rich Phosphoprotein Crystal Structures": main.nf

```
#!/usr/bin/env nextflow
nextflow.enable.dsl=2

// OpenFold3 (0.4.x, openfold3-p2-155k weights, PDB cutoff 2021) on ONE OpenFold3/AF3-style
// query JSON. The JSON is handed to run_openfold unchanged, so non_canonical_residues
// (e.g. {"160": "TPO"}), multiple chains and ligands pass through as written.
params.query_json = null
params.outdir = null
// v2 placement controls (default off). node_hosts: comma-separated kubernetes.io/hostname values the
// task must run on (required node affinity). require_gpu: text the nvidia-smi GPU name must contain;
// any other card exits 75 before compute and the task is rescheduled.
params.node_hosts = ''
params.require_gpu = ''
params.use_msa_server = true
params.num_diffusion_samples = 1
params.num_model_seeds = 1
params.structure_format = 'cif'

process OPENFOLD3_PREDICT {
    container 'harbor.cluster.omic.ai/omic/openfold_3@sha256:8417e338eeb0931224455b743a367e8a5af4003b76d6bd877bee4832732a2a74'
    cpus 8
    memory '48 GB'
    accelerator 1
    pod( params.node_hosts ? [affinity: [nodeAffinity: [requiredDuringSchedulingIgnoredDuringExecution: [nodeSelectorTerms: [[matchExpressions: [[key: 'kubernetes.io/hostname', operator: 'In', values: params.node_hosts.tokenize(',')*.trim()]]]]]]]] : [annotation: 'omic.ai/node-pin', value: 'none'] )
    errorStrategy { task.exitStatus == 75 && task.attempt <= 3 ? 'retry' : 'terminate' }
    maxRetries 3
    publishDir params.outdir, mode: 'copy'

    input:
    path query_json

    output:
    path "of3_out/**", emit: results
    path "run.log", emit: log
    path "gpu.txt", emit: gpu
    path "versions.txt", emit: versions

    script:
    """
    set -euo pipefail
    # pixi's activation sources bash-completion scripts that read unset vars (\$ZSH_VERSION)
    # and may return non-zero: source it with -e/-u off (run 1 b1bba79e died exactly here).
    set +eu
    source /opt/activate.sh
    set -eu
    command -v run_openfold >/dev/null
    # Record the card, host, tool commit and image (results can differ by GPU architecture), and refuse
    # any card other than params.require_gpu before compute (exit 75 = rescheduled by errorStrategy).
    nvidia-smi --query-gpu=name,uuid,compute_cap,memory.total --format=csv,noheader | head -1 | tee gpu.txt
    echo "host=\$(hostname) attempt=${task.attempt} commit=${workflow.commitId ?: 'NA'} revision=${workflow.revision ?: 'NA'} container=${task.container}" | tee -a gpu.txt
    if [ -n "${params.require_gpu}" ] && ! head -1 gpu.txt | grep -qF "${params.require_gpu}"; then echo "GPU is not ${params.require_gpu}; rescheduling" >&2; exit 75; fi
    { pip list 2>/dev/null || python -m pip list 2>/dev/null; } | grep -iE 'torch|chai|boltz|protenix|openfold|numpy|gemmi' > versions.txt || true
    # Weights are baked at \$OF3_CKPT_PATH. Platform-injected caches (/model_cache) are not
    # writable in the task; keep every cache in the task dir.
    export HOME=\$PWD OPENFOLD_CACHE=\$PWD/.openfold3 TORCH_HOME=\$PWD/.torch HF_HOME=\$PWD/.hf \\
           TRITON_CACHE_DIR=\$PWD/.triton TORCH_EXTENSIONS_DIR=\$PWD/.torch_ext
    unset HF_HUB_CACHE TRANSFORMERS_CACHE || true
    # The k8s task runs as a uid with no /etc/passwd entry: getpass.getuser() (torch inductor
    # cache path, imported via deepspeed) raises unless USER/LOGNAME are set (run 2 331e18ff).
    export USER=\${USER:-openfold} LOGNAME=\${LOGNAME:-openfold} \\
           TORCHINDUCTOR_CACHE_DIR=\$PWD/.inductor XDG_CACHE_HOME=\$PWD/.cache \\
           NUMBA_CACHE_DIR=\$PWD/.numba MPLCONFIGDIR=\$PWD/.mpl
    test -s "\$OF3_CKPT_PATH"

    python - "${query_json}" <<'PY'
import json, sys
q = json.load(open(sys.argv[1]))
qs = q.get("queries") if isinstance(q, dict) else None
if not qs:
    sys.exit("query JSON has no 'queries' object; not an OpenFold3 query")
for name, body in qs.items():
    for c in body.get("chains", []):
        print("query", name, "chains", c.get("chain_ids"), c.get("molecule_type"),
              "len", len(c.get("sequence") or ""), "non_canonical_residues", c.get("non_canonical_residues"))
PY

    # DeepSpeed evo-attention is JIT-compiled for TORCH_CUDA_ARCH_LIST (no sm_120) at first
    # use; turn it off so the run is portable across the cluster's 3090 / 5060 Ti nodes.
    cat > runner.yml <<'YML'
model_update:
  presets:
    - predict
  custom:
    settings:
      memory:
        eval:
          use_deepspeed_evo_attention: false
          use_cueq_triangle_kernels: false
data_module_args:
  # 0 = load in the main process; worker processes need /dev/shm, which k8s pods cap at 64 MB.
  num_workers: 0
output_writer_settings:
  structure_format: ${params.structure_format}
YML

    nvidia-smi --query-gpu=name,memory.total,driver_version --format=csv 2>&1 | tee run.log || true
    run_openfold predict \\
        --query-json "${query_json}" \\
        --inference-ckpt-path "\$OF3_CKPT_PATH" \\
        --use-msa-server=${params.use_msa_server} \\
        --num-diffusion-samples ${params.num_diffusion_samples} \\
        --num-model-seeds ${params.num_model_seeds} \\
        --runner-yaml runner.yml \\
        --output-dir of3_out \\
        2>&1 | tee -a run.log || { tail -n 60 run.log >&2; exit 1; }

    # Fail loudly when run_openfold exits 0 but wrote nothing.
    n_model=\$(find -L of3_out -type f -name '*_model.${params.structure_format}' | wc -l)
    n_conf=\$(find -L of3_out -type f -name '*_confidences_aggregated.json' -size +2c | wc -l)
    echo "models=\$n_model confidences_aggregated=\$n_conf" | tee -a run.log
    test "\$n_model" -ge 1
    test "\$n_conf" -ge 1
    """
}

workflow {
    if (!params.query_json) error "Must provide --query_json (an OpenFold3 query JSON, s3:// URI)"
    if (!params.outdir) error "Must provide --outdir (s3:// URI)"
    OPENFOLD3_PREDICT(Channel.fromPath(params.query_json, checkIfExists: true))
}
```
