## Supporting Information: analysis archive (inputs, per-site results, scripts, top-ranked structures) for "Distorted Phosphate Groups in Boltz-2 Predictions: A Benchmark of Four Co-Folding Models on Kinase-Rich Phosphoprotein Crystal Structures": main.nf

```
nextflow.enable.dsl=2

// Protenix (protenix==2.0.0) structure prediction with the protenix_base_default_v1.0.0 checkpoint
// (README model table: training data cutoff 2021-09-30), baked into the image under /opt/protenix.
// params.input is ONE Protenix JSON, passed to `protenix pred -i` unchanged: modified residues come in as
// proteinChain.modifications[{ptmType: "CCD_TPO", ptmPosition: 160}] (docs/infer_json_format.md).
// params.boltz_yaml is an optional alternative: a Boltz YAML converted to Protenix JSON inside the task.
params.input = null
params.boltz_yaml = null
params.outdir = null
// v2 placement controls (default off). node_hosts: comma-separated kubernetes.io/hostname values the
// task must run on (required node affinity). require_gpu: text the nvidia-smi GPU name must contain;
// any other card exits 75 before compute and the task is rescheduled.
params.node_hosts = ''
params.require_gpu = ''
params.seeds = '101'
params.samples = 5
params.cycle = 10
params.step = 200
params.dtype = 'auto'
params.use_msa = true
params.msa_server_mode = 'protenix'
params.trimul_kernel = 'torch'
params.triatt_kernel = 'torch'
params.enable_fusion = false
params.threads = 8

process PROTENIX {
    container 'harbor.cluster.omic.ai/omic/protenix@sha256:225daf78f75a724f9e3cd704102ef206946f097c9d3f17047d551afd72f2f0b2'
    cpus params.threads
    memory '48 GB'
    accelerator 1
    pod( params.node_hosts ? [affinity: [nodeAffinity: [requiredDuringSchedulingIgnoredDuringExecution: [nodeSelectorTerms: [[matchExpressions: [[key: 'kubernetes.io/hostname', operator: 'In', values: params.node_hosts.tokenize(',')*.trim()]]]]]]]] : [annotation: 'omic.ai/node-pin', value: 'none'] )
    errorStrategy { task.exitStatus == 75 && task.attempt <= 3 ? 'retry' : 'terminate' }
    maxRetries 3
    publishDir params.outdir, mode: 'copy'

    input:
    tuple val(kind), path(in_file)

    output:
    path "protenix_out", emit: results
    path "protenix_input.json", emit: input_json
    path "run.log", emit: log
    path "gpu.txt", emit: gpu
    path "versions.txt", emit: versions

    script:
    """
    set -euo pipefail
    # Record the card, host, tool commit and image (results can differ by GPU architecture), and refuse
    # any card other than params.require_gpu before compute (exit 75 = rescheduled by errorStrategy).
    nvidia-smi --query-gpu=name,uuid,compute_cap,memory.total --format=csv,noheader | head -1 | tee gpu.txt
    echo "host=\$(hostname) attempt=${task.attempt} commit=${workflow.commitId ?: 'NA'} revision=${workflow.revision ?: 'NA'} container=${task.container}" | tee -a gpu.txt
    if [ -n "${params.require_gpu}" ] && ! head -1 gpu.txt | grep -qF "${params.require_gpu}"; then echo "GPU is not ${params.require_gpu}; rescheduling" >&2; exit 75; fi
    { pip list 2>/dev/null || python -m pip list 2>/dev/null; } | grep -iE 'torch|chai|boltz|protenix|openfold|numpy|gemmi' > versions.txt || true
    # Weights + CCD are baked under /opt/protenix. WES injects a /model_cache that is not writable: keep caches local.
    export HOME=\$PWD TORCH_HOME=\$PWD/.torch HF_HOME=\$PWD/.hf XDG_CACHE_HOME=\$PWD/.cache TRITON_CACHE_DIR=\$PWD/.triton
    unset HF_HUB_CACHE TRANSFORMERS_CACHE || true
    export PROTENIX_ROOT_DIR=/opt/protenix LAYERNORM_TYPE=torch
    test -s /opt/protenix/checkpoint/protenix_base_default_v1.0.0.pt
    # dtype auto: bf16 only where the GPU has native bf16 (compute capability >= 8.0); fp32 on Pascal/Turing.
    DTYPE="${params.dtype}"
    GPU_INFO=\$(python -c "import torch; p=torch.cuda.get_device_properties(0); print(p.name.replace(' ','_'), str(p.major)+'.'+str(p.minor), p.total_memory//2**20)")
    echo "GPU: \$GPU_INFO" | tee -a gpu.txt
    if [ "\$DTYPE" = "auto" ]; then
        if [ "\$(echo \$GPU_INFO | awk '{split(\$2,v,"."); print (v[1]>=8)?"bf16":"fp32"}')" = "bf16" ]; then DTYPE=bf16; else DTYPE=fp32; fi
    fi
    echo "dtype: \$DTYPE" | tee -a gpu.txt
    cp gpu.txt run.log

    if [ "${kind}" = "yaml" ]; then
        python - "${in_file}" protenix_input.json <<'PY'
#!/usr/bin/env python3
# Convert a Boltz input YAML (version 1) to a Protenix inference JSON (docs/infer_json_format.md).
# usage: boltz_yaml_to_protenix.py <in.yaml> <out.json>
# protein -> proteinChain {sequence, count, id, modifications[{ptmType: CCD_<ccd>, ptmPosition}]}
# dna/rna -> dnaSequence/rnaSequence {sequence, count, id, modifications[{modificationType, basePosition}]}
# ligand  -> ligand {ligand: CCD_<ccd> | <smiles>, count}
# Boltz 'msa' keys are dropped (Protenix runs its own MSA search); constraints/templates are refused, not silently dropped.
import json, os, sys
import yaml

src, dst = sys.argv[1], sys.argv[2]
doc = yaml.safe_load(open(src))
if not isinstance(doc, dict) or not doc.get("sequences"):
    sys.exit("Boltz YAML has no 'sequences' list")
for k in ("constraints", "templates"):
    if doc.get(k):
        sys.exit(f"Boltz YAML carries '{k}', which this converter does not map; write a Protenix JSON directly")
seqs = []
for ent in doc["sequences"]:
    (etype, e), = ent.items()
    ids = e.get("id")
    ids = [ids] if isinstance(ids, str) else list(ids or [])
    count = max(1, len(ids))
    if etype == "protein":
        out = {"sequence": e["sequence"], "count": count}
        mods = [{"ptmType": f"CCD_{m['ccd']}", "ptmPosition": int(m["position"])} for m in e.get("modifications") or []]
        for m in mods:
            if not 1 <= m["ptmPosition"] <= len(e["sequence"]):
                sys.exit(f"modification position {m['ptmPosition']} outside chain of length {len(e['sequence'])}")
        if mods:
            out["modifications"] = mods
        if ids:
            out["id"] = ids
        seqs.append({"proteinChain": out})
    elif etype in ("dna", "rna"):
        out = {"sequence": e["sequence"], "count": count}
        mods = [{"modificationType": f"CCD_{m['ccd']}", "basePosition": int(m["position"])} for m in e.get("modifications") or []]
        if mods:
            out["modifications"] = mods
        if ids:
            out["id"] = ids
        seqs.append({f"{etype}Sequence": out})
    elif etype == "ligand":
        if e.get("ccd"):
            lig = e["ccd"] if isinstance(e["ccd"], str) else "_".join(e["ccd"])
            lig = "CCD_" + lig
        elif e.get("smiles"):
            lig = e["smiles"]
        else:
            sys.exit("ligand without ccd or smiles")
        seqs.append({"ligand": {"ligand": lig, "count": count}})
    else:
        sys.exit(f"unsupported Boltz entity type: {etype}")
name = os.path.splitext(os.path.basename(src))[0]
json.dump([{"name": name, "sequences": seqs}], open(dst, "w"), indent=2)
print(f"converted {src} -> {dst}: {len(seqs)} entities")
PY
    else
        # Pass-through: the user's JSON is used byte-for-byte; the copy is only published as a record.
        cp "${in_file}" protenix_input.json
    fi

    python - protenix_input.json <<'PY'
import json, sys
d = json.load(open(sys.argv[1]))
if not isinstance(d, list) or not d or not all(isinstance(j, dict) and "sequences" in j and "name" in j for j in d):
    sys.exit("input is not a Protenix JSON (a list of jobs, each with name + sequences)")
for j in d:
    for e in j["sequences"]:
        k, v = next(iter(e.items()))
        print(j["name"], k, len(v.get("sequence", "")) if isinstance(v, dict) else "", "modifications:", v.get("modifications") if isinstance(v, dict) else None)
PY

    protenix pred -i protenix_input.json -o protenix_out \\
        -n protenix_base_default_v1.0.0 \\
        -s ${params.seeds} -e ${params.samples} -c ${params.cycle} -p ${params.step} -d \$DTYPE \\
        --use_msa ${params.use_msa} --msa_server_mode ${params.msa_server_mode} \\
        --trimul_kernel ${params.trimul_kernel} --triatt_kernel ${params.triatt_kernel} \\
        --enable_fusion ${params.enable_fusion} \\
        2>&1 | tee -a run.log || { tail -n 60 run.log >&2; exit 1; }

    # Fail loudly when protenix exits 0 but wrote nothing (it logs per-sample failures into ERR/).
    n_cif=\$(find -L protenix_out -type f -path '*predictions*' -name '*.cif' | wc -l)
    n_conf=\$(find -L protenix_out -type f -name '*summary_confidence*.json' -size +2c | wc -l)
    echo "cif=\$n_cif summary_confidence=\$n_conf" | tee -a run.log
    if [ -d protenix_out/ERR ] && [ -n "\$(ls -A protenix_out/ERR)" ]; then cat protenix_out/ERR/* >&2 || true; exit 1; fi
    test "\$n_cif" -ge 1
    test "\$n_conf" -ge 1
    """
}

workflow {
    if (!params.outdir) error "Must provide --outdir (s3:// URI)"
    if (params.input && params.boltz_yaml) error "Give either --input (Protenix JSON) or --boltz_yaml, not both"
    if (!params.input && !params.boltz_yaml) error "Must provide --input (a Protenix JSON, s3:// URI) or --boltz_yaml"
    def ch = params.input ?
        Channel.fromPath(params.input, checkIfExists: true).map { f -> tuple('json', f) } :
        Channel.fromPath(params.boltz_yaml, checkIfExists: true).map { f -> tuple('yaml', f) }
    PROTENIX(ch)
}
```
